# Threat-Evoked Prefrontal Activity Is Associated With a More Favorable Course of Transdiagnostic Internalizing Symptoms

**DOI:** 10.64898/2026.12.08.771444

**Authors:** Kalina N. Kalinova, Shannon E. Grogans, Paige R. Didier, Juyoen Hur, Allegra S. Anderson, Samiha Islam, Hyung Cho Kim, Jazmine Wedlock, Logan E. Craig, Rachael M. Tillman, Manuel Kuhn, Andrew S. Fox, Kathryn A. DeYoung, Jason F. Smith, Alexander J. Shackman

## Abstract

Anxiety, depression, and related internalizing illnesses are common and challenging to treat, underscoring the need to understand the factors that confer risk and resilience. Recent work has begun to reveal the neural circuits governing the expression and regulation of fear, anxiety, and other negative emotions, but their relevance to the course of internalizing symptoms is unclear. Here we combined a well-established threat-anticipation paradigm and longitudinal assessments of symptoms and negative life events (NLEs) to identify key neural circuits in a risk-enriched sample of 220 emerging adults followed for 2.5 years. Individuals with stronger dorsolateral prefrontal cortex/frontal pole (dlPFC/FP) responses to certain-and-imminent threat showed a more favorable course of transdiagnostic internalizing symptoms. This association remained credible when controlling for NLE exposure and dispositional risk, underscoring the predictive value of prefrontal threat reactivity. These observations provide a neurobiological framework for transdiagnostic internalizing risk and lay the groundwork for mechanistic and therapeutics research.

## INTRODUCTION

Fear and anxiety are evolutionarily conserved features of mammalian life that help protect us from harm (Grogans et al., 2023). But when expressed too strongly or pervasively, they can be crippling (Salomon et al., 2015). Anxiety, depression, and other ‘internalizing’ disorders are a leading cause of human misery, morbidity, and mortality (GBD2023, 2025). Existing treatments are far from curative for many, highlighting the need to better understand the underlying neurobiology (Harrer et al., 2025; Simon et al., 2024).

Temporal dynamics play a central role in most models of fear and anxiety. Many theorists and clinicians conceptualize *“fear”* as a phasic response to certain-and-imminent danger and *“anxiety”* as a sustained response to uncertain-or-distal harm (reviewed in Didier et al., 2026; for contrarian perspectives, see Grogans et al., 2023; Shackman & Fox, 2016). Converging lines of mechanistic and neuroimaging research have begun to reveal the neural systems governing the dynamic expression and regulation of fear and anxiety (Avery et al., 2016; Chavanne & Robinson, 2021; Didier et al., 2026; Fox & Shackman, 2019, 2024; Moscarello & Penzo, 2022; Okhan et al., 2026; Radua et al., 2025; Shackman & Fox, 2021; Shackman et al., 2024). This work underscores the importance of subcortical regions, including the dorsal amygdala in the region of the central nucleus (Ce), bed nucleus of the stria terminalis (BST), and periaqueductal gray (PAG). But it also highlights frontocortical regions that are particularly well developed in humans, including the anterior insula/frontal operculum (AI/FrO), dorsolateral prefrontal cortex/frontal pole (dlPFC/FP), and midcingulate cortex (MCC). Recent work demonstrates that this distributed cortico-subcortical circuit shows context-dependent dynamics, manifesting as sustained levels of heightened activation when threat is uncertain and distal and phasic surges in activation when threat is certain and imminent (Cornwell et al., 2025). As yet, the relevance of these neural dynamics to the longitudinal course of internalizing illness remains unknown.

To date, subcortical systems have received the most empirical scrutiny. BST reactivity to uncertain threat and dorsal amygdala (Ce) reactivity to certain threat have been associated with differences in neuroticism/negative emotionality (N/NE), a key dispositional risk factor for internalizing illness (Conway et al., 2024; Grogans et al., 2024; Hur et al., 2019; Shackman et al., 2016; Sjouwerman et al., 2020). Among nonhuman primates, elevated reactivity to uncertain threat in the Ce, BST, and PAG is associated with differences in trait anxiety and behavioral inhibition, core facets of N/NE (Fox et al., 2015; Shackman et al., 2017). Meta-analyses indicate that individuals with anxiety disorders show hyper-reactivity to aversive challenges in the dorsal amygdala, BST, and PAG (Chavanne & Robinson, 2021). Amygdala hyper-reactivity is also evident in mixed internalizing samples (Grogans et al., 2022). Yet prospective-longitudinal evidence remains scarce, leaving open the possibility of reverse correlation (e.g., differential neural reactivity reflects a symptom or scar of illness; Klein et al., 2011).

Negative life events (NLEs) precipitate, maintain, and exacerbate internalizing illness, but the brain circuits that serve as diatheses for stress-induced symptom progression remain rarely explored and largely unknown (Cohen et al., 2019; Hammen, 2005; Kendler & Gardner, 2014; Mineka et al., 2020). In a pioneering study, Swartz and colleagues showed that greater amygdala reactivity to ‘threat-related’ faces is selectively associated with worsening internalizing symptoms among individuals who reported elevated NLE exposure (Swartz et al., 2015). Whether this interactive pattern extends to other threat-sensitive regions and to shock or other genuinely distressing threats (e.g., unpleasant photographs) is unclear.

Here we used a combination of tools—including a well-established threat fMRI paradigm and 30-month longitudinal assessments of internalizing symptoms and NLEs—to identify the neural circuits associated with internalizing symptoms in a racially diverse sample of 220 emerging adults carefully screened to be free from acute internalizing illness at baseline (**Figure 1a-b**). To ensure a broad spectrum of risk, participants were selectively recruited from a pool of 6,594 individuals screened for N/NE, oversampling those with high levels of dispositional risk. We focused on ‘emerging adulthood’ (∼18-29 years) because it is a time of profound, often stressful transitions (Alloy & Abramson, 1999; Arnett, 2000; Hicks & Heastie, 2008; Turner et al., 2023). Indeed, more than half of undergraduate students report moderate-to-severe internalizing symptoms, with many experiencing the first emergence or recurrence of frank internalizing illness during this developmental chapter (ACHA, 2024; SAMHSA, 2024; Solmi et al., 2022).

**Figure 1.**
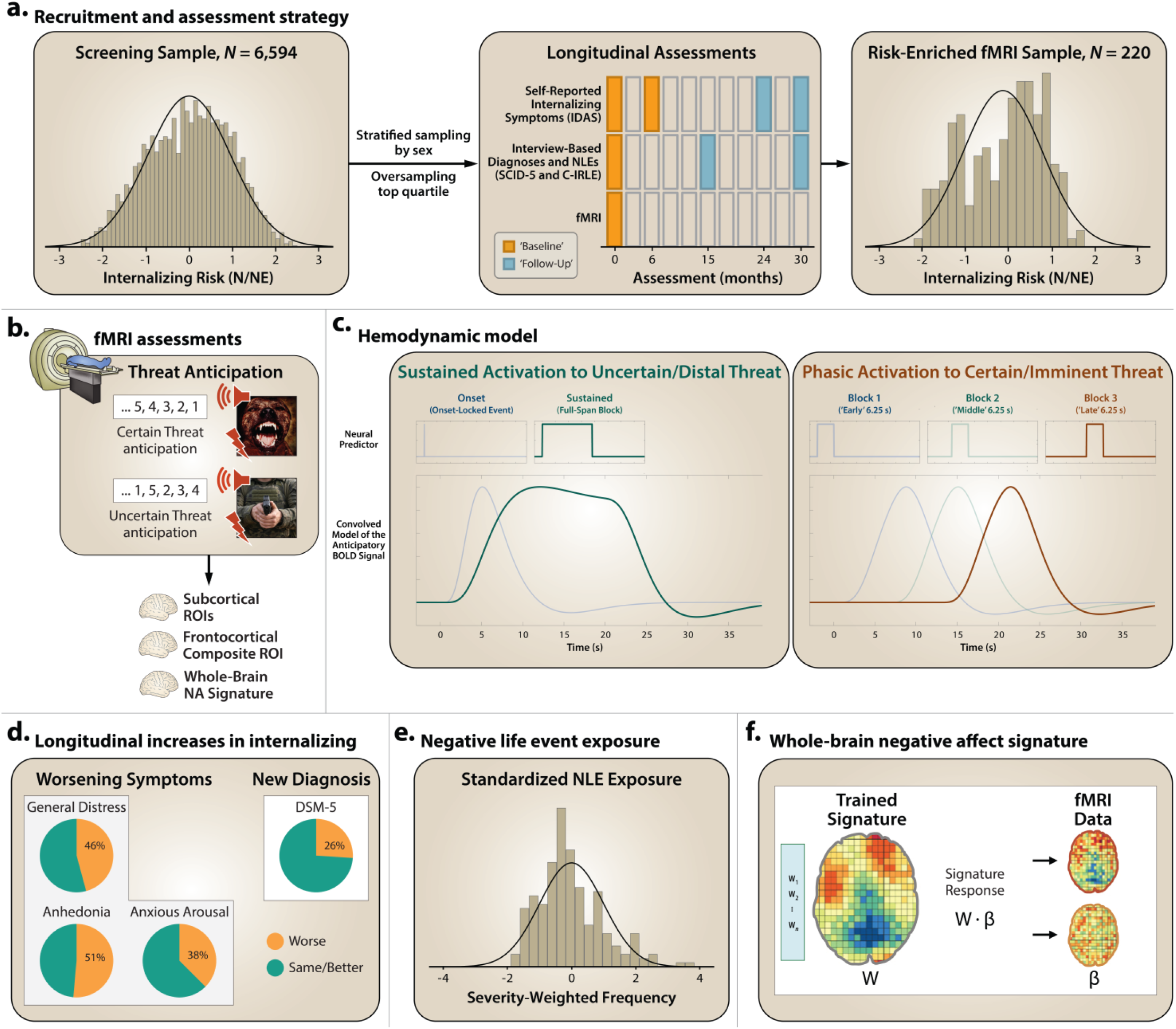
Study Overview. a. *Recruitment and assessment strategy*. To ensure a broad spectrum of risk, participants were selectively recruited from a pool of 6,594 individuals screened for individual differences in N/NE, oversampling individuals with high levels of this risk-conferring trait. Top panels indicate the distribution (histogram) of N/NE in the screening (*left*) and fMRI samples (*right*). Middle panel shows the timing of each assessment across the 30-month longitudinal follow-up. Self-reported internalizing symptoms (IDAS) were assessed at 0, 6, 24, and 30 months. The 0- and 6-month assessments were averaged to form a “baseline” composite and the 24- and 30-month assessments were averaged to form a “follow-up” composite, as in prior work by our group. Internalizing diagnoses (SCID-5) and NLEs (C-IRLE) were assessed at 0, 15, and 30 months. fMRI was assessed at 0 months. **b. *fMRI assessments.*** At baseline, participants completed the Maryland Threat Countdown, a well-established threat-anticipation fMRI paradigm. The task takes the form of a 2 (Valence: Threat, Safety) × 2 (Temporal Certainty: Certain, Uncertain) event-related design. On certain-threat trials, participants saw a descending stream of integers (“count-down”). To ensure robust anxiety, this anticipation epoch always terminated with the presentation of a noxious electric shock, unpleasant photograph, and thematically related audio clip. Uncertain-threat trials were similar, but the integer stream was randomized and presented for an uncertain and variable duration. Safety trials terminated with the delivery of benign reinforcers. Hypothesis testing focused on sustained and phasic activation in subcortical ROIs (BST, Ce, and PAG), a frontocortical composite ROI (dlPFC/FP, rostral AI/FrO, caudal AI/FrO, and MCC), and a whole-brain NA signature. ***c. Hemodynamic model.*** We used a novel hemodynamic model to capture sustained responses to uncertain-and-distal threat and phasic responses to certain-and-imminent threat. Sustained responses were quantified using a variable-duration rectangular function spanning the entire anticipation epoch. Phasic responses were quantified using a short rectangular function (‘block’) that onset just before certain threat encounters. ***d. Longitudinal increases in internalizing.*** Nearly half of the sample showed numeric worsening of key internalizing symptoms (38-51%) and more than a quarter presented with a new or recurrent internalizing diagnosis, reinforcing clinical significance. ***e. Negative life event exposure.*** Distribution (histogram) of NLE exposure. Histogram depicts the distribution of severity-weighted frequency of NLE exposure across the 30-month follow-up. ***f. Whole-brain negative affect signature.*** We used an independently trained and validated ‘signature’ to covertly quantify the intensity of sustained distress elicited by uncertain-and-distal threat and phasic distress elicited by certain-and-imminent threat (Čeko et al., 2022). The signature treats each voxel as a weighted source of information and the overall pattern as a collective ‘best guess.’ Computing the dot-product (⦁) between the signature weights (*W*) and voxelwise activation (*β*) derived for the present sample produces a signature response, a probabilistic estimate of distress intensity. Abbreviations—AI, anterior insula; BST, bed nucleus of the stria terminalis; Ce, central nucleus of the amygdala; C-IRLE, Cambridge Interview for Recent Life Events; dlPFC, dorsolateral prefrontal cortex; *DSM-5,* Diagnostic and Statistical Manual of Mental Disorders, 5^th^ Edition; fMRI, functional magnetic resonance imaging; FP, frontal pole; FrO, frontal operculum; IDAS, Inventory of Depression and Anxiety Symptoms; NA, negative affect; N/NE, neuroticism/negative emotionality; NLEs, negative life events; PAG, periaqueductal gray; ROI, region of interest; SCID-5, Structured Clinical Interview for *DSM-5*. *Note.* The image of the gunman was generated using artificial intelligence and does not depict any specific person, living or deceased.

A series of MM-robust general linear models (GLMs) enabled us to test associations between threat-related neural dynamics, internalizing symptoms, and NLE exposure. MM estimation is less sensitive to outliers than traditional approaches, better fits the bulk of the data, and sacrifices minimal power when conventional assumptions are met (Maechler et al., 2024; Yohai, 1987). Building on the tripartite/trilevel model of internalizing illness, we adopted an explicitly hierarchical-dimensional approach and examined associations with broad (general distress) and narrow (anxious arousal and anhedonia) internalizing symptoms (Conway et al., 2019; Conway et al., 2024; Watson & O’Hara, 2017; Zinbarg et al., 2025). Unlike diagnosis-centered research, this made it possible to tease apart **(a)** circuits associated with cross-cutting general-distress symptoms from **(b)** those associated with the narrower symptoms that differentiate internalizing illnesses from one another (e.g., anxious arousal). More broadly, it enabled us to test whether increased recruitment of canonical threat circuits is associated with concurrent and future internalizing symptoms, whether these associations are more evident for sustained responses to uncertain-and-distal threat or phasic responses to certain-and-imminent threat, and whether prospective associations are conditional on NLE exposure (**Figure 1b-e**). Follow-up analyses enabled us to gauge the added predictive value (i.e., incremental validity) of brain metrics relative to conventional questionnaire measures of internalizing risk (Shackman & Fox, 2018). Exploratory analyses of other narrow internalizing symptoms (e.g., traumatic intrusions) are described in the **Supplement.**

This approach also afforded the opportunity to clarify the functional contributions of frontocortical regions to internalizing illness. On one hand, these regions (e.g., dlPFC/FP) are consistently recruited in threat-anticipation tasks and have been cross-sectionally linked with anxiety disorders, suggesting an illness-promoting role (Chavanne & Robinson, 2021; Cornwell et al., 2025; Didier et al., 2026; Okhan et al., 2026; Radua et al., 2025; Shackman & Fox, 2021). On the other hand, an overlapping set of regions is also consistently engaged by emotion-regulation paradigms (Bo et al., 2024; Morawetz et al., 2020), raising the possibility that frontocortical activation actually reflects spontaneous efforts to dampen, rather than promote, distress. Indeed, heightened frontocortical responses to shock-threat have been associated with dampened stressor reactivity in daily life (Hur et al., 2022). Here we tested whether threat-related frontocortical activity is associated with a more or less favorable course of internalizing symptoms.

We performed parallel analyses using an independently trained and validated multivoxel pattern (‘signature’) of subjective negative affect (Čeko et al., 2022) (**Figure 1f**). It is widely believed that heightened internalizing risk reflects a tendency to overreact to stressors and threats, manifesting as more intense or pervasive negative affect (Barlow et al., 2014; Grogans et al., 2024; Shackman et al., 2016). Yet standard fMRI analyses do not license strong inferences about conscious emotional feelings (Poldrack, 2011; Woo et al., 2017). Here we used the signature to unobtrusively decode the intensity of sustained and phasic distress (“anxiety” and “fear”) and test their relevance to internalizing symptoms.

## METHOD

### Overview, Recruitment, and General Procedures

The present project leverages archival data from the Maryland iRisk Study (R01-MH107444), a 30-month prospective-longitudinal study of emerging adults. The general study design was inspired by Alloy and Abramson’s (1999) seminal 30-month Temple–Wisconsin study of depression in university students (Alloy & Abramson, 1999) and reflected a compromise between the scientific goal of tracking the participants for as long as possible—to enable greater opportunity for meaningful change in the severity of internalizing symptoms—and practical considerations, including the need to screen, enroll, and perform multiple waves of follow-up assessments within the constraints of a 5-year grant and 4-year baccalaureate degree program (**Figure 1a**). We used an established multiscale composite measure of N/NE (see below)—a key risk factor for the development of internalizing illness—to screen 6,594 first-year university students (57.1% female; 59.0% White, 19.0% Asian, 9.9% African American, 6.3% Hispanic, 5.8% Multiracial/Other; *M*=19.2 years, *SD*=1.1 years) (Grogans et al., 2024). Aside from the logistical benefits, our focus on first-year students was aimed at minimizing age-related heterogeneity. Screening data were stratified into quartiles (top quartile, middle quartiles, bottom quartile), separately for males and females. Individuals who met preliminary inclusion criteria were independently and randomly recruited via email from each of the resulting six strata. Given our focus on internalizing risk, approximately half the participants were recruited from the top quartile, with the remainder split between the middle and bottom quartiles (i.e., 50% high, 25% medium, and 25% low). This enabled us to sample a broad spectrum of risk without gaps or discontinuities, while balancing the inclusion of men and women. Simulation work suggests that this ‘enrichment’ approach does not bias statistical tests to a degree that would compromise their validity (Hauner et al., 2014).

All participants had normal or corrected-to-normal color vision, and reported the absence of lifetime neurological symptoms, pervasive developmental disorder, very premature birth, medical conditions that would contraindicate MRI, and prior experience with noxious electrical stimulation. All participants were free from a lifetime history of psychotic and bipolar disorders; a current diagnosis of an anxiety, depressive, or trauma disorder (past 2 months); severe substance misuse; active suicidality; and ongoing psychiatric treatment as determined by an experienced, masters-level diagnostician using the Structured Clinical Interview for *DSM-5* (SCID-5; First et al., 2015). To maximize the range of risk, subjects with a lifetime history of internalizing disorders were *not* excluded, nor were individuals who met criteria for adjustment disorder or ‘other-specified’ internalizing diagnoses (Alloy & Abramson, 1999; Alloy et al., 2006). Likewise, individuals who met criteria for persistent depressive disorder who did not experience a major depressive episode in the past 2 months were not excluded. Participants provided informed written consent and all procedures were approved by the Institutional Review Board at the University of Maryland, College Park (Protocol #659385).

At baseline (0 months), the Maryland Threat Countdown fMRI paradigm (**Figure 1b**) was used to quantify neural reactivity to the uncertain and certain anticipation of threat (i.e., aversive stimulation). At 0, 6, 24, and 30 months, self-reported internalizing symptoms were assessed (**Figure 1a**). NLEs were assessed using ‘gold-standard’ clinical interviews at 0, 15, and 30 months (**Figure 1d**). Follow-up assessments were conducted in the laboratory or online according to participant preference.

Data from the Maryland iRisk study have been featured in several prior publications, but have never been used to address the present aims (Bas-Hoogendam et al., *in press*; Conway et al., 2024; Cornwell et al., 2025; Didier et al., 2026; Grogans et al., 2024; Hur, DeYoung, et al., 2020; Hur et al., 2022; Hur, Smith, et al., 2020; Shackman et al., 2024).

### Participants

A total of 258 participants were enrolled (**Supplementary Figure S1**). Of these, eight were excluded at the clinical interview and 9 withdrew before the MRI assessment, leaving 241 scheduled MRI sessions. Of these, 6 participants withdrew due to excess distress in the scanner, 1 withdrew from the study after the imaging session, and 4 were excluded due to incidental neurological findings. One participant was excluded from fMRI analyses due to gross susceptibility artifacts in the echoplanar imaging (EPI) data, 2 were excluded due to insufficient usable fMRI data (see below), 6 were excluded due to excess motion artifact (see below), and 1 was excluded due to technical issues, yielding a racially diverse cross-sectional sample of 220 participants (49.5% female; 61.4% White, 18.2% Asian, 8.6% African American, 4.1% Hispanic, 7.7% Multiracial/Other; *M*=18.8 years, *SD*=0.35). Data missingness for questionnaire and interview assessments is detailed in **Supplementary Table S1**. Four participants had no follow-up symptom data, leaving a prospective sample of 216 (49.5% female; 61.1% White, 18.5% Asian, 8.8% African American, 4.2% Hispanic, 7.4% Multiracial/Other; *M*=18.8 years, *SD*=0.35).

### Power Analyses

Sample size was determined *a priori* using simple benchmark (i.e., analysis independent) effect sizes as part of the award that supported data collection (R01-MH107444). The target sample size (*N*≈240) was chosen to afford acceptable power and precision given available resources. At the time of study design, G-power (version 3.1.9.2) indicated >99% power to detect a benchmark (‘generic’) medium-sized effect (*r*=0.30) with up to 20% planned attrition (*n*=192 usable datasets) using α=0.05, two-tailed (Faul et al., 2007).

### Pre-Registration, Deviation, and Resource Sharing

Our general approach and hypotheses were preregistered (https://osf.io/8efbv/). We deviated from the preregistered analytic plan in one key respect. A severe floor effect compelled us to omit planned exploratory analyses of Suicidality (see the **Supplement** for details). Raw data and select materials are available at the National Institute of Mental Health Data Archive (https://nda.nih.gov/edit_collection.html?id=2447). Neuroimaging maps and anatomical regions-of-interest are available at NeuroVault (https://identifiers.org/neurovault.collection:24796). Task materials are available at OSF (https://osf.io/e2ngf). De-identified processed data and analytic code are available at OSF (https://osf.io/8efbv/). The negative-affect brain signature is available at GitHub (https://github.com/canlab/Neuroimaging_Pattern_Masks/tree/master/Multivariate_signature_patterns/2021_Ceko_MPA2_multiaversive).

### Neuroticism/Negative Emotionality (N/NE)

#### Multiscale N/NE

We used established measures of neuroticism (Big Five Inventory; John et al., 2008) and trait anxiety (International Personality Item Pool; Goldberg, 1999; Goldberg et al., 2006) to quantify individual differences in N/NE at the screening, 0-month, and 6-month assessments (**Figure 1a**). Participants used a 1 (*disagree strongly*) to 5 (*agree strongly*) scale to rate a total of 18 items (e.g., *depressed or blue, tense, worry, nervous, get distressed easily, fear for the worst, afraid of many things*). At screening, the neuroticism and anxiety scales were strongly correlated (*r*s>0.85) and internally consistent (*α*s>0.85). To minimize error and occasion-specific fluctuations in responding, analyses employed a multiscale, multi-occasion composite, as in prior work (Grogans et al., 2024). This was computed by *z*-transforming the neuroticism and trait-anxiety scales—using the mean and variance from the much larger screening sample—and then averaging across the two scales and three measurement occasions. The resulting composite captured a sizable range of the N/NE spectrum and showed strong internal-consistency (*α*=0.95) and test-retest (ICC*3,k*=0.90) reliability.

#### Monoscale N/NE

The revised Big Five Inventory (BFI-2) provided a second index of individual differences in the risk-conferring N/NE phenotype (Soto & John, 2017). At the baseline and 6-month assessments (but not screening), participants used a 1 (*disagree strongly*) to 5 (*agree strongly*) scale to rate 12 items indexing dispositional anxiety, depression/sadness, and emotional volatility. Scores were averaged across assessments. The resulting monoscale composite showed strong internal-consistency (*α*=0.92) and test-retest (ICC*3,k*=0.89) reliability.

### Internalizing Symptoms

Internalizing symptoms were assessed at 0, 6, 24, and 30 months using the Inventory of Depression and Anxiety Symptoms (IDAS), modified to cover past-month symptoms (**Figure 1a, 1d**) (Watson & O’Hara, 2017; Watson et al., 2007). Participants used a 1 (*not at all*) to 5 (*extremely*) scale to rate themselves on 64 items. Item responses were summed to compute scale scores. The IDAS includes 10 narrow symptom scales: Appetite Gain, Appetite Loss, Ill Temper, Insomnia, Lassitude, Panic, Social Anxiety, Suicidality, Traumatic Intrusions, and Well-Being. The IDAS also includes two broad scales: General Depression (which contains items drawn from several narrow IDAS scales) and Dysphoria (which does not). To maximize independence of measures, we used Dysphoria to index broad internalizing symptoms (Conway et al., 2024; Watson et al., 2007; Watson et al., 2012). Dysphoria captures *“a large, nonspecific factor representing the core affective and cognitive symptoms of depression and anxiety”* (Watson et al., 2012, p. 399), making it a reasonable marker of the tripartite model’s general-distress construct. Specific items probe concentration difficulties, depression, disinterest, inadequacy, restlessness, self-blame, and worry. Variation in Dysphoria is a sensitive and specific marker of DSM internalizing diagnoses (Stasik-O’Brien et al., 2019). The Panic and Well-being scales map onto the narrow tripartite dimensions of anxious arousal and high-PA, respectively (Watson et al., 2007). Panic indexes somatic symptoms (e.g., dizziness, dry mouth, trembling, racing heart), whereas Well-being captures symptoms of positive, energized engagement (e.g., interest, optimism, pleasure, and pride). Higher levels of Dysphoria and Panic, and lower levels of Well-being are associated with greater impairment (Cervin et al., 2024; Sanchez-Garcia et al., 2025; Vittengl et al., 2024). To allow consistent interpretation across symptom dimensions, Well-being was reversed to create an “Anhedonia” scale, with higher scores indicating more severe deficits. To minimize error and occasion-specific fluctuations in responding (DeYoung et al., 2025; Gell et al., 2024; Kang et al., 2024; Makowski et al., 2024; Nikolaidis et al., 2022; Schoeler et al., 2025; Tiego et al., 2023), we averaged across adjacent assessments to create ‘baseline’ (0 and 6 months) and ‘follow-up’ (24 and 30 months) symptom composites, consistent with prior work in this sample (Conway et al., 2024). At baseline and follow-up, robust means (*SD*) were 19.19 (6.08) and 19.39 (6.98) for general distress, 9.76 (2.15) and 9.56 (1.93) for anxious arousal, and 22.82 (6.31) and 23.43 (7.07) for anhedonia. Internal-consistency reliability was acceptable for all scales (α/ω>0.86 for the three primary symptom composites; **Supplementary Tables S2-S3**).

### NLEs

NLE exposure was assessed at 0, 15, and 30 months by an experienced masters-level diagnostician using the Cambridge Interview for Recent Life Events (C-IRLE; **Figure 1a**) (Paykel, 1997). Compared to self-report, semi-structured interviews reduce several common errors (e.g., false positives, false negatives, idiosyncratic event interpretations), resulting in a more reliable and valid assessment of NLE frequency and severity (Monroe, 2008; Monroe & Reid, 2008). At each follow-up assessment, the diagnostician rated the occurrence and negative impact of 64 distinct life events (e.g., *death of close friend, major academic failure, romantic breakup*) over the prior 15 months (**Supplementary Figure S2**). Negative impact was rated on a 1 (*severe*) to 4 (*mild*) scale. Negative impact was defined as “the degree of unpleasant impact, stress or threat the event would be expected to bring to bear on someone when its full nature and particular circumstances are taken into account,” and clinicians were instructed not to let the individual’s subjective report of the impact of an event unduly influence their rating (Paykel, 1997). Consistent with prior work (Swartz et al., 2015), severity ratings were reverse scored—placing them on a 1 (*mild*) to 4 (*severe*) scale— and summed across follow-up assessments to create an overall severity-weighted frequency score (**Figure 1e**). Higher values indicate more frequent and/or severe NLE exposure across the 30-month follow-up.

**Supplementary Figure S2.**
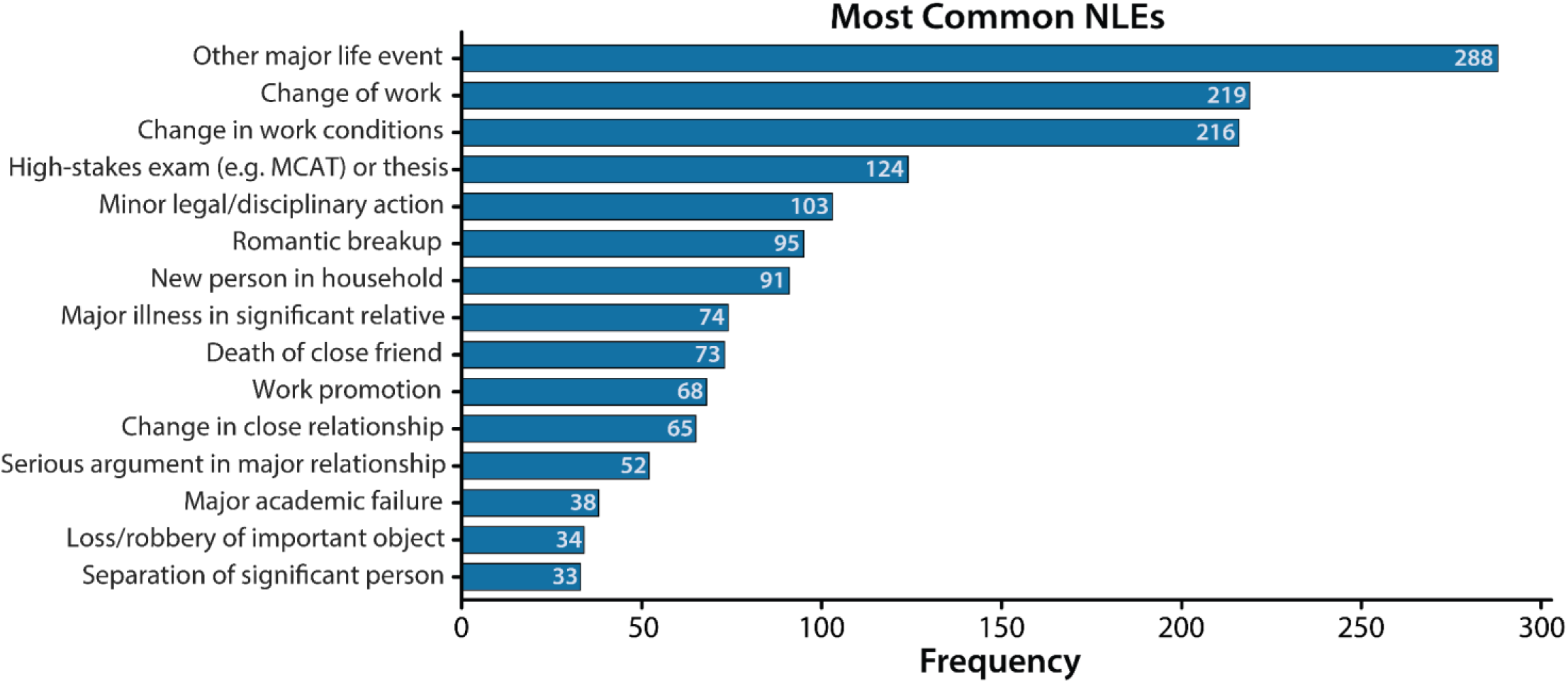
Most frequent NLEs. Bar chart depicts the 15 most frequently reported NLEs across the 30-month follow-up. Abbreviations—MCAT, Medical College Admission Test; NLE, negative life events.

### Questionnaire and Interview Data Missingness and Exclusions

Data missingness for the clinical questionnaire (IDAS) and interview assessments (SCID-5 and C-IRLE) was minimal (<2.8%; **Supplementary Table S1**).

### Threat-Anticipation Paradigm

#### Paradigm structure and design considerations

The Maryland Threat Countdown paradigm is a well-established, fMRI-optimized variant of temporally uncertain-threat assays that have been validated using fear-potentiated startle and acute anxiolytic administration (e.g., benzodiazepine) in mice, rats, and humans (Daldrup et al., 2015; Hefner et al., 2013; Lange et al., 2017; Miles et al., 2011; Moberg et al., 2017). The paradigm has been successfully used in several prior studies (Cornwell et al., 2025; Didier et al., 2026). The MTC paradigm takes the form of a 2 (*Valence:* Threat, Safety) × 2 (*Temporal Certainty:* Uncertain, Certain) randomized, event-related, repeated-measures design (3 scans; 6 trials/condition/scan; **Figure 1b** and **Supplementary Figure S3**). Subjects were completely informed about the task design and contingencies prior to scanning. Simulations were used to optimize the detection and deconvolution of task-related hemodynamic signals. Stimulus presentation and ratings acquisition were controlled using *Presentation* (version 19.0, Neurobehavioral Systems, Berkeley, CA).

On certain threat trials, participants saw a descending stream of integers (‘count-down;’ e.g., 30, 29, 28…3, 2, 1) for 18.75 s. To ensure robust distress, this anticipation epoch culminated with the presentation of a noxious electric shock, unpleasant photograph (e.g., mutilated body), and thematically related audio clip (e.g., scream, gunshot). Uncertain threat trials were similar, but the integer stream was randomized and presented for an uncertain and variable duration (8.75-30.00 s; *M*=18.75 s). Participants knew that something aversive was going to occur, but they had no way of knowing precisely when. Consistent with best-practices (Fox et al., 2018), the average duration of the anticipation epoch was identical across conditions, ensuring an equal number of measurements (TRs/condition). The specific mean duration was chosen to enhance detection of task-related differences in the blood oxygen level-dependent (BOLD) signal (‘activation’) (Henson, 2007) and to allow sufficient time for sustained responses to become evident. Safety trials were similar but terminated with the delivery of benign reinforcers (see below). Valence was continuously signaled during the anticipation epoch (‘countdown’) by the background color of the display. Temporal certainty was signaled by the nature of the integer stream. Certain trials always began with the presentation of the number 30. On uncertain trials, integers were randomly drawn from a near-uniform distribution ranging from 1 to 45 to reinforce the impression that they could be much shorter or longer than certain trials and to minimize incidental temporal learning (‘time-keeping’). To concretely demonstrate the variable duration of uncertain trials, during scanning, the first three uncertain trials featured short (8.75 s), medium (15.00 s), and long (28.75 s) anticipation epochs. To mitigate potential confusion and eliminate mnemonic demands, a lower-case ‘c’ or ‘u’ was presented at the lower edge of the display throughout the anticipatory epoch. White-noise visual masks (3.2 s) were presented between trials to minimize the persistence of visual reinforcers in iconic memory.

Participants were occasionally prompted (following the offset of the white-noise visual mask) to rate the intensity of fear/anxiety experienced a few seconds earlier, during the anticipation (‘countdown’) period of the prior trial, using a 1 (*minimal*) to 4 (*maximal*) scale and an MRI-compatible response pad (MRA, Washington, PA). Ratings were comparatively sparse; each condition was rated once per scan (16.7% trials; **Supplementary Figure S3**).

#### Validation

Prior work by our group in the present sample and in an independent sample of community volunteers demonstrates that the threat conditions of the Maryland Threat Countdown paradigm elicit robust symptoms of subjective distress and objective psychophysiological signs of arousal, confirming its validity as an experimental probe of fear and anxiety (Didier et al., 2026).

#### Procedures

Prior to scanning, participants practiced an abbreviated version of the paradigm—without electrical stimulation—until they indicated and staff confirmed understanding. Benign and aversive electrical stimulation levels were individually titrated. *Benign stimulation.* Participants were asked whether they could “reliably detect” a 20 V stimulus and whether it was “at all unpleasant.” If the subject could not detect the stimulus, the voltage was increased by 4 V and the process repeated. If the subject indicated that the stimulus was unpleasant, the voltage was reduced by 4 V and the process was repeated. The final level chosen served as the benign electrical stimulation during the imaging assessment (*M*=21.06 V, *SD*=5.06). *Aversive stimulation.* Participants received a 100 V stimulus and were asked whether it was “as unpleasant as you are willing to tolerate”—an instruction specifically chosen to maximize anxious distress and arousal. If the subject indicated that they were willing to tolerate more intense stimulation, the voltage was increased by 10 V and the process repeated. If the subject indicated that the stimulus was too intense, the voltage was reduced by 5 V and the process repeated. The final level chosen served as the aversive electrical stimulation during the imaging assessment (*M*=117.85 V, *SD*=26.10). Following each scan, staff re-assessed whether stimulation was sufficiently intense and increased the level as necessary.

#### Electrical stimuli

Electrical stimuli (100 ms; 2 ms pulses every 10 ms) were generated using an MRI-compatible constant-voltage stimulator system (STMEPM-MRI; Biopac Systems, Inc., Goleta, CA). Stimuli were delivered using MRI-compatible, disposable carbon electrodes (Biopac) attached to the fourth and fifth digits of the non-dominant hand.

#### Visual stimuli

A total of 72 aversive and benign photographs (1.8 s) were selected from the International Affective Picture System (Hur, Smith, et al., 2020). Visual stimuli were digitally back-projected (Powerlite Pro G5550, Epson America, Inc., Long Beach, CA) onto a semi-opaque screen mounted at the head-end of the scanner bore and viewed using a mirror mounted on the head-coil.

#### Auditory stimuli

A total of 72 aversive and benign auditory stimuli (0.8 s) were adapted from open-access online sources. Auditory stimuli were delivered using an amplifier (PA-1 Whirlwind) with in-line noise-reducing filters and ear buds (S14; Sensimetrics, Gloucester, MA) fitted with noise-reducing ear plugs (Hearing Components, Inc., St. Paul, MN).

### MRI Data Acquisition

MRI data were acquired using a Siemens Magnetom TIM Trio 3 Tesla scanner (32-channel head-coil). During scanning, foam inserts were used to immobilize the participant’s head within the head-coil and mitigate potential motion artifact. Participants were continuously monitored using an MRI-compatible eye-tracker (Eyelink 1000; SR Research, Ottawa, Ontario, Canada) and the AFNI real-time motion plugin (Cox, 1996). Sagittal T1-weighted anatomical images were acquired using a magnetization prepared rapid acquisition gradient echo sequence (TR=2,400 ms; TE=2.01 ms; inversion time=1,060 ms; flip=8°; slice thickness=0.8 mm; in-plane=0.8 × 0.8 mm; matrix=300 × 320; field-of-view=240 × 256). A T2-weighted image was collected co-planar to the T1-weighted image (TR=3,200 ms; TE=564 ms; flip angle=120°). To enhance resolution, a multi-band sequence was used to collect oblique-axial EPI volumes (multiband acceleration=6; TR=1,250 ms; TE=39.4 ms; flip=36.4°; slice thickness=2.2 mm, number of slices=60; in-plane resolution=2.1875 × 2.1875 mm; matrix=96 × 96). Images were collected in the oblique-axial plane (approximately −20° relative to the AC-PC plane) to minimize potential susceptibility artifacts. For the threat-anticipation task, three 478-volume EPI scans were acquired. The scanner automatically discarded 7 volumes prior to the first recorded volume. To enable fieldmap correction, two oblique-axial spin echo (SE) images were collected in opposing phase-encoding directions (rostral-to-caudal and caudal-to-rostral) at the same location and resolution as the functional volumes (i.e., co-planar; TR=7,220 ms; TE=73 ms). Measures of respiration and pulse were continuously acquired during scanning using a respiration belt and photo-plethysmograph affixed to the first digit of the non-dominant hand. Following the last scan, participants were removed from the scanner, debriefed, compensated, and discharged.

### MRI data processing pipeline

Methods were optimized to minimize spatial normalization error and other potential sources of noise. The general pipeline was adapted from that of Cornwell and colleagues (Cornwell et al., 2025) and supersedes that used in earlier work by our group (e.g., Grogans et al., 2025). Data were visually inspected before and after processing for quality assurance.

#### Anatomical Data Processing.\

T1- and T2-weighted images were inhomogeneity corrected using *N4* (Tustison et al., 2010) and denoised using *ANTS* (Avants et al., 2011). The brain was then extracted using *BEaST* (Eskildsen et al., 2012) and brain-extracted and normalized reference brains from *IXI* (BIAC, 2022). Brain-extracted T1 images were normalized to a variant of the 1-mm T1-weighted MNI152 template modified to remove extracerebral tissue (non-linear 6th-generation symmetric average; Grabner et al., 2006). Normalization was performed using the diffeomorphic approach implemented in *SyN* (version 2.3.4) (Avants et al., 2011). T2-weighted images were rigidly co-registered with the corresponding T1 prior to normalization. The brain extraction mask from the T1 was then applied. Tissue priors were unwarped to native space using the inverse diffeomorphic transformation (Lorio et al., 2016). Brain-extracted T1 and T2 images were segmented using native-space priors generated in *FAST* (version 6.0.4) for subsequent use in T1-EPI co-registration (Jenkinson et al., 2012).

#### Fieldmap Data Processing

SE images and *topup* were used to create fieldmaps. Fieldmaps were converted to radians, median-filtered, and smoothed (2-mm). The average of the distortion-corrected SE images was inhomogeneity corrected using *N4* and masked to remove extracerebral voxels using *3dSkullStrip* (*AFNI* version 23.1.10). The resulting mask was minimally eroded to further exclude extracerebral voxels.

#### Functional Data Processing

EPI files were de-spiked (*3dDespike*), slice-time corrected to the TR-center using *3dTshift*, and motion-corrected to the first volume and inhomogeneity corrected using *ANTS* (12-parameter affine). Transformations were saved in ITK-compatible format for subsequent processing (McCormick et al., 2014). The first volume was extracted for EPI-T1 co-registration. The reference EPI volume was simultaneously co-registered with the corresponding T1-weighted image in native space and corrected for geometric distortions using boundary-based registration (Jenkinson et al., 2012). This step incorporated the previously created fieldmap, undistorted SE, T1, white matter (WM) image, and masks. The spatial transformations necessary to transform each EPI volume from native space to the reference EPI, from the reference EPI to the T1, and from the T1 to the template were concatenated and applied to the processed EPI data in a single step to minimize incidental spatial blurring. Normalized EPI data were resampled (2 mm^3^) using fifth-order b-splines. Subcortical region-of-interest (ROI) analyses (e.g., BST) leveraged spatially unsmoothed data and anatomically defined regions of interest (see below), as in our prior work. Frontocortical analyses employed data that were spatially smoothed (4-mm) using *3DblurInMask* to minimize potential variation in frontocortical neuroanatomy (Shackman et al., 2011). To minimize signal mixing, smoothing was confined to the gray-matter compartment, defined using a variant of the Harvard-Oxford cortical and subcortical atlases that was expanded to include the bed nucleus of the stria terminalis (BST) and periaqueductal gray (PAG) (Desikan et al., 2006; Edlow et al., 2012; Frazier et al., 2005; Makris et al., 2006; Theiss et al., 2017).

### fMRI data exclusions, modeling, and derivative variables

#### Data exclusions

Volume-to-volume displacement (>0.5 mm) was used to assess residual motion artifact. Scans with excessively frequent artifacts (>2 *SD*) were discarded. Participants with insufficient usable fMRI data (<2 scans) were excluded from the relevant analyses (see above).

#### First-Level (Single-Subject) fMRI Modeling

Neuroimaging research by our group and others has heavily relied on oversimplified ‘boxcar’ modeling approaches that reduce threat-elicited neural dynamics to a single average response (Wang et al., 2024). Here we used a novel first-level modeling approach to tease apart sustained responses to uncertain-and-distal threat from phasic responses to certain-and-imminent threat (**Figure 1c**). First-level modeling was performed using general linear models (GLMs) implemented in *3dREMLfit* (ARMA_1,1_; 4^th^-order Legendre high-pass filter). Regressors were convolved with the *SPM12* canonical hemodynamic-response function (HRF). ***Sustained responses to uncertain-and-distal threat.*** Building on recent work by our group (Cornwell et al., 2025), uncertain trials were modeled using a punctate event (‘impulse’) time-locked to the onset of the anticipation epoch and a variable-duration rectangular function that spanned its entirety. The latter regressor captures variance in the hemodynamic signal associated with a particular trial type (e.g., uncertain threat) above-and-beyond that captured by the onset regressor. Unlike conventional boxcar models, this provides an estimate of sustained activation that is unconfounded by non-specific orienting or salience responses triggered by the dramatic change in sensory stimulation associated with trial onset (Menon, 2015; Sokolov et al., 2002).

#### Phasic responses to certain-and-imminent threat

Certain trials were modeled using a piecewise approach that split the anticipation epoch into a sequence of 3 short (6.25 s), non-overlapping rectangular functions (‘blocks’), each convolved with a canonical HRF. The third convolved block (12.5-18.75 s) provides a natural means of modeling phasic surges in activation in the moments just before certain threat encounters.

#### Other events, nuisance regressors, and censoring

Epochs corresponding to the presentation of the four types of reinforcers, white-noise visual masks, and rating prompts were modeled using variable-duration rectangular functions. The reinforcer regressors included first derivatives to better absorb potential nuisance variance. Other nuisance variates included volume-to-volume displacement and its first derivative, 6 motion parameters and their first derivatives, cerebrospinal fluid (CSF) signal, instantaneous pulse and respiration rates, and nuisance signals (e.g., brain edge, CSF edge, global motion, white matter, extracerebral soft tissue) (Anderson et al., 2011; Pruim et al., 2015). Volumes with excessive volume-to-volume displacement (>0.75 mm) and those during and immediately following reinforcer delivery were censored. To maximize design efficiency, the second certain-safety block (6.25-12.5 s) served as the first-level reference condition and contributed to the baseline estimate (Poline et al., 2007). EPI volumes acquired before the first trial and following the final trial were unmodeled and contributed to the baseline estimate. Regressor co-linearity was acceptable (Mumford et al., 2015).

#### Second-level (group) fMRI modeling

For descriptive purposes, standard whole-brain voxelwise (‘second-level’) repeated-measures GLMs (‘random effects’) were computed using *SPM12* and used to quantify sustained responses to uncertain-and-distal threat and phasic responses to certain-and-imminent threat (vs. baseline). As in other individual-differences research by our group (Grogans et al., 2024; Shackman et al., 2025) and others (Swartz et al., 2015), the decision to focus on estimates of activation (e.g., uncertain threat) relative to the implicit baseline was aimed at maximizing reliability and power (Baranger et al., 2021; Brown et al., 2011; Elliott et al., 2020; Hedge et al., 2020; Hedge et al., 2018; Heilicher et al., 2022; Infantolino et al., 2018; Kennedy et al., 2022). Clusters and peaks were labeled using the Harvard–Oxford atlas (Desikan et al., 2006; Frazier et al., 2005; Makris et al., 2006).

#### Brain metrics

##### Subcortical regions

Ce, BST, and PAG activation were quantified using established anatomical ROIs (Edlow et al., 2012; Theiss et al., 2017; Tillman et al., 2018) decimated to the 2-mm resolution of the fMRI data. Consistent with prior work by our group, subcortical activation was quantified using spatially unsmoothed fMRI data, maximizing anatomical resolution (Cornwell et al., 2025; Grogans et al., 2024; Kim et al., 2023; Tillman et al., 2018). The BST ROI was modified to remove voxels encroaching upon neighboring regions of the striatum, thalamus, and ventricles. It mostly encompasses the supra-commissural BST, given the difficulty of reliably discriminating the borders of regions below the anterior commissure in T1-weighted images (Kruger et al., 2015; Walter et al., 1991). Regression coefficients were averaged across voxels and hemispheres, separately for each combination of task contrast (e.g., uncertain threat), region (e.g., BST), and participant. Average split-half parallel reliability (*ρ*_*SP*_)—often termed Spearman-Brown corrected reliability—was acceptable (BST: 0.70; Ce: 0.76; PAG: 0.70), though somewhat lower for UT-Sustained in BST (0.57) and PAG (0.65) (Cho, 2016). Cronbach’s alpha (i.e., tau-equivalent reliability, *ρST*) was nearly identical. *Frontocortical regions.* Frontocortical regions are large and functionally heterogeneous, rendering anatomical ROIs suboptimal (e.g., MCC: 34,840 mm^3^). To sidestep this issue, frontocortical ROIs were functionally prescribed based on peak task effects within anatomical regions identified in prior studies of threat anticipation (Grogans et al., 2024; Shackman & Fox, 2021). Anatomical regions were determined using the Harvard–Oxford atlas (Desikan et al., 2006; Frazier et al., 2005; Makris et al., 2006). For each combination of region and hemisphere (e.g., left MCC), regression coefficients were extracted using cubical ROIs (faces, edges, and corners; 27 voxels, 216 mm^3^) centered on regional peaks (Hur et al., 2022), including dlPFC/FP (Left: *x*=-36, *y*=46, *z*=30; Right: *x*=30, *y*=50, *z*=28), Rostral AI/FrO (Left: *x*=-32, *y*=28, *z*=2; Right: *x*=34, *y*=28, *z*=4), Caudal AI/FrO (Left: *x*=-38, *y*=14, *z*=4; Right: *x*=44, *y*=14, *z*=0), and MCC (Left: *x*=-8, *y*=12, *z*=38; Right: *x*=8, *y*=10, *z*=42). The rostral AI/FrO peaks were located at the probabilistic intersection of the AI, FrO, fronto-orbital cortex, and inferior frontal gyrus (pars triangularis). One voxel was removed from the left dlPFC ROI because it fell outside of the GM mask. To ensure invariant ROI prescriptions across threat conditions, peaks were identified using the voxelwise average of the two contrast maps (uncertain-threat sustained > baseline and certain-threat block 3 (‘late’) > baseline). Frontocortical activation was quantified using spatially smoothed (4-mm) fMRI data to minimize potential variation in frontocortical neuroanatomy (Shackman et al., 2011), consistent with prior work (Hur et al., 2022). Regression coefficients were separately averaged for each combination of condition (e.g., uncertain-threat anticipation), region (e.g., MCC), and participant. To reduce the number of comparisons, we created composite measures of frontocortical activity for each threat condition by averaging across regions (*ρSP*=0.84), consistent with prior work (Hur et al., 2022).

#### Multivoxel negative-affect signature

It is widely believed that individuals at risk for internalizing illness overreact to stressors and threats, manifesting as more intense or pervasive feelings of anxiety, fear, and other negative emotions (Barlow et al., 2014; Grogans et al., 2024; Shackman et al., 2016). Yet standard fMRI analyses cannot address the momentary dynamics of conscious feelings (Poldrack, 2011; Woo et al., 2017). Here we used an independently trained and validated multivoxel pattern or ‘signature’ of negative affect (**Figure 1f**) to covertly probe the intensity of sustained distress elicited by uncertain-and-distal threat (“anxiety”) and phasic distress elicited by certain-and-imminent threat (“fear”)—something that would otherwise entail the imposition of a secondary rating task, with unknown consequences for momentary emotional experience (Cornwell et al., 2025). Conceptually similar multivoxel pattern analysis (MVPA) approaches have been successfully used in other areas of the behavioral and clinical neurosciences; for example, to unobtrusively decode the contents of working memory or understand the mechanisms underlying psychosocial interventions (Peelen & Downing, 2023; Wielgosz et al., 2022). The negative-affect signature employed here was initially developed and validated by Čeko, Wager, and colleagues for noxious stimuli and validated for anticipated threat by Cornwell, Shackman, and colleagues (Čeko et al., 2022; Cornwell et al., 2025). Like other measures of emotion, the negative-affect signature is not a pure index of emotional appraisal, experience, or expression; but instead reflects an amalgam of all the perceptual, experiential, expressive, and regulatory processes that systematically covary with the intensity of experimentally elicited distress (Bo et al., 2024; Ekman & Davidson, 1994; Sicorello et al., 2026; Silvers et al., 2015; Wager et al., 2018). Here we computed the dot-product between the negative-affect signature and activation estimates (*β*s) for the Sustained and Phasic (third convolved block) regressors relative to baseline (**Figure 1f**). This enabled us to generate separate signature responses (i.e., probabilistic estimates of negative-affect intensity) for sustained responses to uncertain-and-distal threat and phasic responses to certain-and-imminent threat. Split-half reliability was acceptable (*ρ*_*SP*_=0.86). One-sample Student’s *t* tests confirmed that the signature is nominally sensitive to both uncertain and certain anticipated threat (*t*(219)>8.40, *p*<0.001).

### Analytic strategy

#### Overview

The overarching goal of this study was to determine whether increased recruitment of canonical threat-anticipation circuits is associated with the severity of concurrent and future internalizing symptoms (general distress, anxious arousal, and anhedonia), whether these associations are more evident for sustained responses to uncertain-and-distal threat or phasic responses to certain-and-imminent threat, and whether prospective associations are conditional on NLE exposure. Exploratory analyses of other narrow symptoms (e.g., social anxiety) are reported in the **Supplement**. Analyses leveraged an MM-robust GLM framework. MM-robust models are less sensitive to outliers (i.e., higher breakdown point) than ordinary least squares (OLS), robust-M (e.g., Tukey’s bi-weight), and conventional Bayesian regression models with Gaussian errors; provide a better fit to the bulk of the data; and sacrifice minimal power (i.e., high efficiency) when conventional test assumptions are met (Gagnon et al., 2020; Maechler et al., 2024; Yohai, 1987). Statistics are reported for the nominal sample size, sum of the robustness weights (i.e., how much each case contributed to the fit), and Kish’s effective sample size (Kish, 1965). Variables were *z*-transformed using the largest available sample, ensuring consistency across cross-sectional and prospective-longitudinal models. Given the very low level of data missingness (<2.8%; **Supplementary Table S1**), specialized missing-data procedures were not employed (Jakobsen et al., 2017).

#### Statistical ‘Significance.’

The standard frequentist significance threshold is *p*=0.05. Yet from a Bayesian perspective, weakly ‘significant’ associations (e.g., *p*=0.04) can actually favor the null hypothesis in well-powered samples (i.e., the Jeffreys-Lindley "paradox;" Wagenmakers & Ly, 2023). Treating such effects as meaningful runs the risk of interpreting stochastic noise. To sidestep this, we adopted a more stringent criterion for testing brain-symptom associations: Bayes Factor (*BF₁₀*)≥3 at the nominal sample size (two-tailed), equivalent to *p*=0.006 in our prospective-longitudinal analyses. *BF₁₀* was computed in *bain* (version 0.2.11) using the approximate adjusted fractional BF (AAFBF), which can be computed from robust coefficients and *SE*s, unlike alternative approaches (Gu et al., 2018). The prior was a normal distribution centered on zero (*H0*), with *SD*=√*N* × *SE*, which is more conservative for medium-to-small associations than popular alternatives (Jeffreys-Zellner-Siow Cauchy; JASP Team, 2025) (**see Supplementary Note 1**). *BF10* quantifies the relative performance of the null hypothesis (*H0*; e.g., the absence of a credible association) versus the alternative (*H1*; e.g., the presence of a credible association) on a 0 to ∞ scale, with 3 indicating moderate evidence in favor of the alternative (van Doorn et al., 2021; Wagenmakers et al., 2018). The reciprocal of *BF10* represents the relative likelihood of the null hypothesis (e.g., *BF10*=0.10, *H0* is 10 times more likely than *H1*). Throughout this report, we refer to effects satisfying *BF10*≥3 as ‘credible’ and those satisfying *p*≤0.05 as ‘nominally significant.’ As an aid to readers, we report both metrics for brain-symptom associations.

#### GLMs

*Cross-sectional models* tested whether baseline brain metrics are associated with the severity of concurrent symptoms, and whether such associations are more evident for sustained responses to uncertain-and-distal threat or phasic responses to certain-and-imminent threat. Models took the following form:

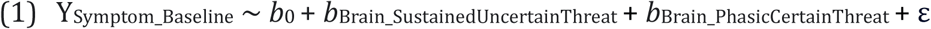

Separate models were implemented for each combination of symptom and brain metric, including the negative-affect signature. In each model, sustained responses to uncertain-threat and phasic responses to certain-threat anticipation were entered simultaneously, enabling us to estimate their unique predictive value, over-and-above the other metric. This approach also accounts for person-level nuisance variation (e.g., global signal).

*Prospective-longitudinal change models* were conceptually similar, but tested whether baseline brain metrics are associated with the severity of future symptoms, controlling for baseline severity, and whether such associations are conditional on the degree of NLE exposure during follow-up. These models took the following form:

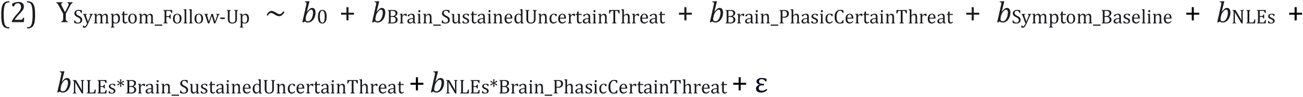

Follow-up analyses enabled us to quantify the added predictive value (i.e., incremental validity) of credible brain metrics. To do so, we re-computed the relevant robust GLM after incorporating one of our two questionnaire measures of dispositional risk for internalizing illness (i.e., multiscale or monoscale N/NE). A similar approach was used to assess the neural specificity of credible brain metrics, with the remaining regions and their interaction terms added as simultaneous predictors. Finally, to enhance interpretability, credible frontocortical-composite associations were anatomically decomposed by computing separate follow-up models for each of the constituent brain regions (e.g., dlPFC), as in our prior work (Hur et al., 2022). Credible *Brain × NLE* interactions were decomposed using simple slopes and robust covariance estimates (Aiken & West, 1991).

#### Follow-Up Robustness Tests: Outliers

MM-robust estimation is more resistant to predictor and outcome outliers than either OLS or M-robust estimation, but it is an imperfect safeguard (Yohai, 1987). Follow-up tests enabled us to determine whether credible brain-symptom associations survive the exclusion of extreme cases. In Stage 1, ‘bad-leverage’ cases were excluded and the GLM was refit. Bad-leverage cases are extreme on the predictors (multivariate leverage) and poorly fitted (residuals). In Stage 2, bad-leverage cases *and* “vertical outliers” were excluded and the model was again refit. Vertical outliers are poorly fitted, but do not show extreme leverage. Cases were classified using a robust multivariate approach (Maechler et al., 2024; Rousseeuw & Van Driessen, 1999; Rousseeuw & van Zomeren, 1990). At each stage, Bayesian credibility was re-evaluated. Effects were classified as ‘robust’ if the criterion was satisfied after both refits, ‘marginal’ if it was satisfied after the first but not the second, and ‘fragile’ if it was not satisfied after the first.

#### Follow-Up Robustness Tests: Scale Invariance and Curvature

*Brain* × *NLE* interactions can be misleading. A credible interaction means the product of the two standardized predictors explains significant symptom variance, but it does not license claims of statistical moderation. First, ordinal interactions are scale dependent. Monotonic transformations of the outcome can create, remove or reverse them (Loftus, 1978; Wagenmakers et al., 2012). Follow-up tests were used to determine whether credible interactions survive transforms spanning different degrees and kinds of rescaling, including mild and moderate power transforms (square-root and natural-logarithm; Box & Cox, 1964) and a rank-based inverse normal transform, which discards all interval and spacing information (Beasley et al., 2009). Interactions were classified as ‘scale-invariant’ if the Bayesian credibility criterion was satisfied across all transforms, ‘scale-sensitive’ if it was satisfied under a subset, and ‘scale-dependent’ if it was satisfied under none. Second, curvilinear main effects (e.g., *NLE*² → *Symptoms*) can produce, inflate or reverse the sign of interactions when predictors are correlated. Therefore, we tested whether credible interactions are robust to the inclusion of three additional squared predictor terms (*CT-Phasic*², *UT-Sustained*², and *NLE*²), consistent with best practices (Cortina, 1993; Ganzach, 1997; Lubinski & Humphreys, 1990). Interactions were classified as ‘curvature-independent’ if the *Brain* × *NLE* interaction remained credible at the nominal sample size with the three squared terms in the model, and ‘curvature-confounded’ if it did not.

#### Statistical software

Analyses were conducted using *R* [version 4.3.3] (R Core Team, 2024) and *RStudio* (version 2022.12.0.353) (RStudio Team, 2022). Specific packages included *bain* [version 0.2.11] (Gu et al., 2024), *dplyr* [version 1.2.1] (Wickham, François, et al., 2026), *flextable* [version 0.9.7] (Gohel & Skintzos, 2024), *gdtools* [version 0.4.1] (Gohel et al., 2024), *ggplot2* [version 4.0.3] (Wickham, Chang, et al., 2026), *mvtnorm* [version 1.3-1] (Genz et al., 2024), *officer* [version 0.7.5] (Gohel et al., 2026), *robustbase* [version 0.99-4-1] (Maechler et al., 2024), *rrcov* [version 1.7-6] (Todorov, 2024), and *tidyr* [version 1.3.2] (Wickham et al., 2025). Data visualizations were used to confirm that test assumptions are satisfied (Tukey, 1977). Some figures were created using *MRIcron* (version 1.0.20190902) (Rorden, 2025) and *MRIcroGL* (version 1.2.20201102) (Rorden, 2025).

## RESULTS

### A substantial portion of the iRisk sample showed worsening internalizing illness

As a precursor to hypothesis testing, we examined longitudinal changes in internalizing illness. Across the 30-month longitudinal follow-up, there were marked individual differences in clinical change. Nearly half our risk-enriched sample (46%) showed a numeric worsening of general-distress symptoms and more than a quarter (26%) presented with a new or recurrent DSM-5 internalizing diagnosis (**Figure 1d**). More than half (51%) reported worsening anhedonia and nearly 2 in 5 (38%) reported increased levels of anxious arousal. Taken together, these findings suggest that there is sufficient clinical change to permit meaningful analyses of longitudinal brain-symptom associations.

### Marked variation in NLE exposure

There was also notable variation in NLE frequency (*M*=9.47, *SD*=3.66, *Range*=3-23) as well as the overall severity-weighted composite (*M*=10.83, *SD*=4.37, *Range*=3-27; **Figure 1e**). Variation in the composite was largely driven by differences in frequency, as NLE severity was largely confined to the mild range (*M*=1.14, *SD*=0.12, *Range*=1.00-1.67). Specific NLEs spanned work, relationships, and academics (**Supplementary Figure S2**). Exploratory analyses indicated a marginal (*p*=0.06) prospective association between NLE exposure and general distress, such that individuals exposed to more frequent or severe NLEs showed a worsening course of symptoms (**Supplementary Table S19**). Prospective associations with anxious arousal and anhedonia were nil (*p*>0.42; **Supplementary Tables S20-S21**).

### Uncertain- and certain-threat anticipation recruit a common cortico-subcortical network

Prior neuroimaging studies have heavily focused on oversimplified ‘boxcar’ models that reduce threat-elicited neural dynamics to a singular response (Wang et al., 2024). Building on recent methodological developments by our group (Cornwell et al., 2025), we leveraged a finer-grained first-level modeling approach that made it possible to tease apart sustained and phasic responses to anticipated threat (**Figure 1c**). As shown in **Figure 2**, whole-brain voxelwise GLMs confirmed that uncertain-and-distal threat elicits sustained responses across a distributed network of brain regions previously implicated in the expression and regulation of fear and anxiety, including both frontocortical (e.g., MCC, AI/FrO, dlPFC/FP) and subcortical regions (e.g., PAG, BST, and dorsal amygdala; FDR *q*<0.05; **Supplementary Tables S5-S12**) (Bo et al., 2024; Chavanne & Robinson, 2021; Cornwell et al., 2025; Radua et al., 2025; Shackman & Fox, 2021). A remarkably similar cortico-subcortical network showed phasic responses to certain-and-imminent threat (**Figure 2** and **Supplementary Tables S13-S18**). Consistent with this impression, a minimum-conjunction of the two contrasts (Logical ‘AND;’ Nichols et al., 2005) revealed voxelwise colocalization in every one of these key regions (**Figure 2**). Together, these results indicate that both kinds of threat recruit a common threat-anticipation network that exhibits sustained activation when threat encounters are temporally uncertain and distal, and phasic surges in the moments just before certain threat encounters. As yet, the relevance of these neural dynamics to current and future internalizing symptoms remains unknown.

**Figure 2.**
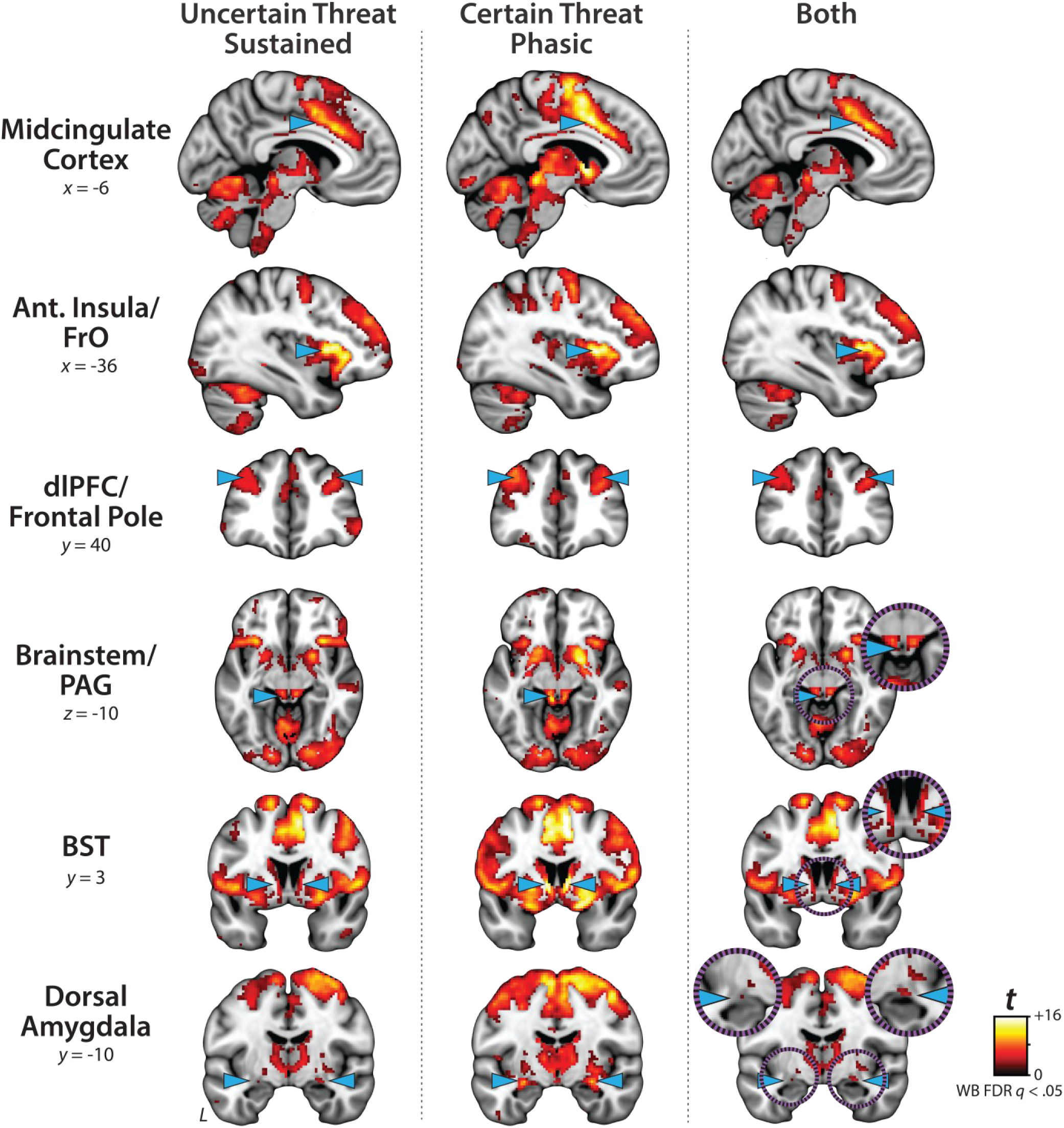
Uncertain- and certain-threat anticipation recruit a common cortico-subcortical network. Key regions (*blue arrowheads*) show sustained responses to uncertain-and-distal threat (*first column*) and phasic responses to certain-and-imminent threat (*second column*), relative to the implicit baseline (*q*<0.05, whole-brain corrected). *Third column* depicts the voxelwise conjunction (logical ‘AND’) of the two thresholded contrasts. Co-localization is evident throughout the network, including the BST and dorsal amygdala (Ce). For additional details, see **Supplementary Tables S5-S18**. *Purple insets* depict magnified views of overlap in the region of the PAG, BST, and Ce. Abbreviations—Ant., anterior; BST, bed nucleus of the stria terminalis; Ce, central nucleus of the amygdala; dlPFC, dorsolateral prefrontal cortex; FDR, false discovery rate; FrO, frontal operculum; L, left hemisphere; PAG, periaqueductal gray; *t*, Student’s *t* test; WB, whole-brain corrected.

### Frontocortical responses to certain threat are associated with the longitudinal course of general-distress symptoms

Next, we used a series of MM-robust GLMs to test whether increased recruitment of threat circuitry is credibly associated with the severity of concurrent and future internalizing symptoms, whether these associations are more evident for sustained or phasic threat responses, and whether prospective associations are conditional on the degree of NLE exposure (*BF₁₀*≥3).

Cross-sectional analyses indicated that none of the brain metrics—subcortical, frontocortical, or the whole-brain NA signature—was associated with the severity of internalizing symptoms at baseline (|*t*|<2.54, *p*≥0.01, *BF₁₀*≤1.84; **Supplementary Tables S22-S36**). On the other hand, prospective-longitudinal analyses demonstrated that stronger phasic frontocortical responses to certain-and-imminent threat were associated with a more favorable course of general-distress symptoms (*t*=-2.77, *p*=0.006, *BF₁₀*=3.19; **Figures 3a** and **S4**; **Supplementary Table S37**). Follow-up checks confirmed that this association was robust and remained credible even when censoring high-leverage cases or using a different Bayesian prior (**Supplementary Table S38** and **Supplementary Note 1**). In contrast, the course of general distress was not associated with either sustained responses to uncertain threat or NLE exposure (|*t*|<2.15, *p*<0.05, *BF₁₀*<0.69). Likewise, neither *Brain* × *NLE* interaction was credible, indicating that the credible frontocortical association is not conditional on stressor exposure (|*t*|<0.88, *p*>0.37, *BF₁₀*<0.11). None of the other primary prospective-longitudinal models yielded credible associations (|*t*|<2.72, *p*>0.006, *BF₁₀*<2.66; **Supplementary Tables S39-S52** and **Supplementary Note 1**). Consistent with this pattern, prospective relations between phasic frontocortical reactivity and general distress remained credible when controlling for all of the other focal brain regions and their interaction terms (*t*=-3.13, *p*=0.002, *BF₁₀*=9.21; **Supplementary Table S53**). From a frequentist perspective, it is notable that this association remained significant even when adjusting *p* to control for the inclusion of 20 neural metrics in the model (*p_Šidák_*=0.04, corrected). In sum, individual differences in phasic frontocortical responses to certain-and-imminent threat are robustly associated with the longitudinal course of broad internalizing symptoms.

**Figure 3.**
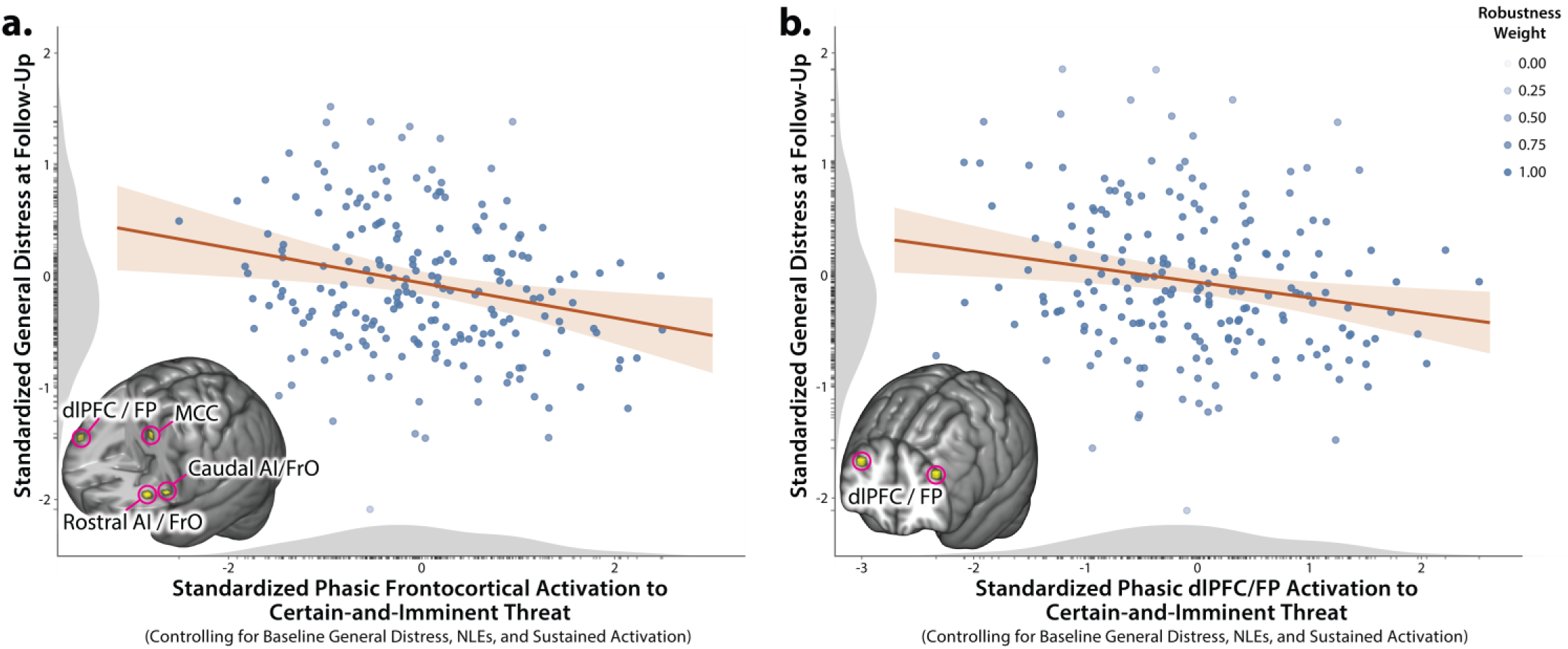
Phasic responses to certain-and-imminent threat in frontocortical regions are prospectively associated with the longitudinal course of general-distress symptoms. **a.** *Frontocortical composite.* Greater phasic frontocortical reactivity to certain-and-imminent threat was associated with a more favorable course of general-distress symptoms (*p*=0.006, *BF_10_*>3.18). **b.** *dlPFC/FP.* Among the regions encompassed by the frontocortical composite, only dlPFC/FP showed a credible prospective association with the severity of future general-distress symptoms (*p*=0.006, *BF_10_*>3.07). Both the frontocortical and dlPFC/FP associations survived follow-up robustness checks. Figures depict partial-regression fits (± 95% CI), adjusting for baseline general distress, sustained reactivity to uncertain threat, NLE exposure, and NLE interactions. Opacity depicts the degree to which each case contributed to the robust fit (near-transparent: zero-weighted; opaque: full-weighted). For visual clarity, data are plotted for the median ± 3 × MAD. See **Supplementary Figures S4-S5** for the full range. Abbreviations—BF_10_, Bayes factor; CI, confidence interval; CT-Phasic, phasic hemodynamic response to certain-and-imminent threat; df, degrees of freedom; MAD, median absolute deviation; NLE, negative life event; UT-Sustained, sustained hemodynamic response to uncertain-and-distal threat.

In head-to-head comparisons of predictive validity, simple paper-and-pencil measures often outperform more sophisticated neuroimaging metrics (Shackman & Fox, 2018). To clarify the value of phasic frontocortical threat reactivity, we computed robust GLMs that also included one of two questionnaire measures of N/NE, a key dispositional risk factor for internalizing illness (Hur et al., 2019; Shackman et al., 2016). As expected, higher levels of N/NE were nominally associated with a worsening course of general-distress symptoms (Multiscale N/NE: *t*=2.39, *p*=0.02, *BF₁₀*=1.19; Monoscale N/NE: *t*=3.47, *p*<0.001, *BF₁₀*=27.92; **Supplementary Tables S54-S55**), consistent with prior work (Conway et al., 2024; Hur et al., 2019). More importantly, prospective associations between phasic frontocortical threat reactivity and general distress remained credible when controlling for variation in N/NE and NLE exposure (*t*<-2.94, *p*=0.003, *BF₁₀*>5.34). In contrast to frontocortical reactivity, our interviewer-rated measure of NLE exposure was not credible in either robust GLM (|*t*|<2.10, *p*=0.04, *BF₁₀*<0.61). Collectively, these observations underscore the added predictive value (‘incremental validity’) of phasic frontocortical reactivity to certain-and-imminent threat, over and above more conventional non-biological measures of risk.

Multiregion composites have a number of psychometric and statistical advantages, but by design they cannot address the contributions of the constituent regions. To address this, a series of follow-up GLMs was used to anatomically decompose the frontocortical composite and determine the relevance of individual regions. Although nominally significant (*p*<0.05) prospective associations were evident for three of four constituents (dlPFC/FP, caudal AI/FrO, and MCC), only the dlPFC/FP satisfied the more stringent Bayesian criterion (*t*=-2.76, *p*=0.006, *BF₁₀*=3.08; **Figure 3b, Supplementary Figure S5**, and **Supplementary Tables S56-S59**). This association remained credible in follow-up robustness checks (**Supplementary Table S60**) and in a simplified model that omitted baseline symptom severity (*t*=-3.12, *p*=0.002, *BF₁₀*=8.72; **Supplementary Table S61**). Together these observations highlight the relevance of phasic dlPFC/FP threat reactivity to future internalizing symptoms.

Exploratory analyses of other narrow internalizing symptoms captured by the IDAS revealed several prospective associations that were both credible and robust in follow-up checks (**Supplementary Note 2**). Given the absence of strong *a priori* predictions, we refrain from interpreting these hypothesis-generating discoveries (**Supplementary Figures S6-S8 and Tables S62-S137**).

## DISCUSSION

Internalizing disorders are common and challenging to treat, underscoring the need to understand the factors that confer risk and resilience. Recent work has begun to reveal the distributed neural circuits governing the dynamic expression and regulation of fear, anxiety, and other negative emotions (Cornwell et al., 2025), but the relevance of these discoveries to the course of internalizing symptoms has remained enigmatic. Here we leveraged a novel combination of tools to identify the neural systems associated with internalizing symptoms in a risk-enriched sample of 220 emerging adults (**Figure 1**). Results demonstrated that individuals marked by stronger frontocortical responses to certain-and-imminent threat showed a more favorable course of transdiagnostic general-distress symptoms across the 2.5-year follow-up. Across tests, variation in phasic frontocortical reactivity to certain-and-imminent threat was the only predictor of longitudinal change that was credible and robust (**Figure 3a** and **Supplementary Note 1**). This prospective association remained credible when controlling for subcortical and NA-signature threat reactivity. It also remained credible when controlling for differences in experiential risk (NLE exposure) and dispositional risk (N/NE), underscoring the unique predictive value of phasic frontocortical threat reactivity, over and above more conventional non-biological measures of risk. Follow-up analyses indicated that prospective associations with the frontocortical composite predominantly reflected the dlPFC/FP (**Figure 3b**). Collectively, these observations suggest that, among the cortical and subcortical regions recruited by the Maryland Threat Countdown paradigm (**Figure 2**), longitudinal changes in internalizing illness are most closely associated with phasic dlPFC/FP reactivity to certain-and-imminent threat.

Our results suggest that phasic dlPFC/FP reactivity to certain threat confers resilience; individuals marked by larger surges in activation in the moments just before certain encounters with unpleasant stimulation showed a more favorable course of general-distress symptoms. Why? Work harnessing the millisecond resolution of psychophysiological measures demonstrates that certain-and-imminent threat triggers a phasic surge of heightened defensive responding and somatic arousal (Abend et al., 2022; Grillon, Ameli, Foot, et al., 1993; Grillon, Ameli, Merikangas, et al., 1993; Löw et al., 2015; Moberg et al., 2017; Monat, 1976; Monat et al., 1972). Prior work by our group revealed similar dynamics for the whole-brain negative-affect signature, indicating that heightened defensive responses to certain-and-imminent threat are accompanied by intense feelings of subjective distress (Cornwell et al., 2025). This burst of emotion demands regulation (Shackman & Lapate, 2018), an interpretation supported by converging lines of experimental, neuroimaging, and mechanistic evidence. First, dlPFC/FP is consistently recruited in studies of instructed emotion regulation (e.g., Morawetz et al., 2020). Recent work by Bo, Wager, and colleagues has revealed a gradient of functional specialization across the dlPFC: posterior regions are associated with both emotional reactivity and regulation, whereas anterior regions (e.g., FP) are selectively associated with regulation. In fact, follow-up analyses show that the dlPFC/FP region featured in our analyses is anatomically colocalized with Bo’s ‘reappraisal-specific’ system (**Supplementary Figure S9**) (Bo et al., 2024). Second, spontaneous emotion regulation is common in negative-affect induction studies (Aldao & Nolen-Hoeksema, 2013; Suri et al., 2015; Vlasenko et al., 2024; Volokhov & Demaree, 2010) and covaries with dlPFC/FP activation (x=24, y=52, z=20; Silvers et al., 2015). In a pioneering report, Silvers and colleagues demonstrated that trial-by-trial fluctuations in dlPFC/FP activity are associated with lower levels of distress when responding ‘naturally’ to unpleasant photographs, an analytic strategy not permitted in the present study by the sparseness of our distress ratings (16.7% trials). Taken with Bo’s results, these findings provide strong evidence that the dlPFC/FP region featured in our analyses contributes to the regulation of negative affect, both instructed and spontaneous. Third, heightened dlPFC/FP threat reactivity to shock-threat has been associated with dampened signs and symptoms of fear and anxiety in the laboratory, reinforcing a role in spontaneous emotion regulation (Balderston et al., 2017). Fourth, transcranial magnetic stimulation (TMS) perturbation of an overlapping region of anterior dlPFC potentiates defensive responses (startle) to threat, consistent with a mechanistic role in spontaneous regulation (Balderston et al., 2020; Teferi et al., 2024; Teferi et al., 2023). Together, these observations motivate the hypothesis that the prospective association we observed reflects either an increased dlPFC/FP-centered-circuit capacity to spontaneously regulate acute distress (*increased quality*) or a reduced threshold to deploy such tactics (*increased frequency*). This hypothesis is consistent with a wealth of clinical evidence. Individuals with internalizing disorders are less likely to use adaptive regulatory strategies, such as acceptance and reappraisal, to cope with everyday hassles and challenges (Clamor et al., 2026). Less frequent use of adaptive strategies confers risk and is associated with a less favorable course of depression symptoms (Kökönyei et al., 2024). Efficacious psychosocial treatments for internalizing illness increase the frequency of using adaptive strategies and, to the extent that they do so, are associated with decreased symptom severity (i.e., show a dose-response effect; Daros et al., 2021). A key challenge for the future will be to identify the specific regulatory strategies and momentary processes that proximally support the multi-year association we identified (Lincoln et al., 2022). For example, fMRI data could be fused with ecological momentary assessment or daily-diary reports of emotional reactivity and regulation (Hur et al., 2022). Combining fMRI with transcranial neuromodulation techniques (e.g., TMS) would provide clues about causation and, potentially, opportunities for enhancing the benefits of spontaneous regulation (Feeser et al., 2014).

**Supplementary Figure S9.**
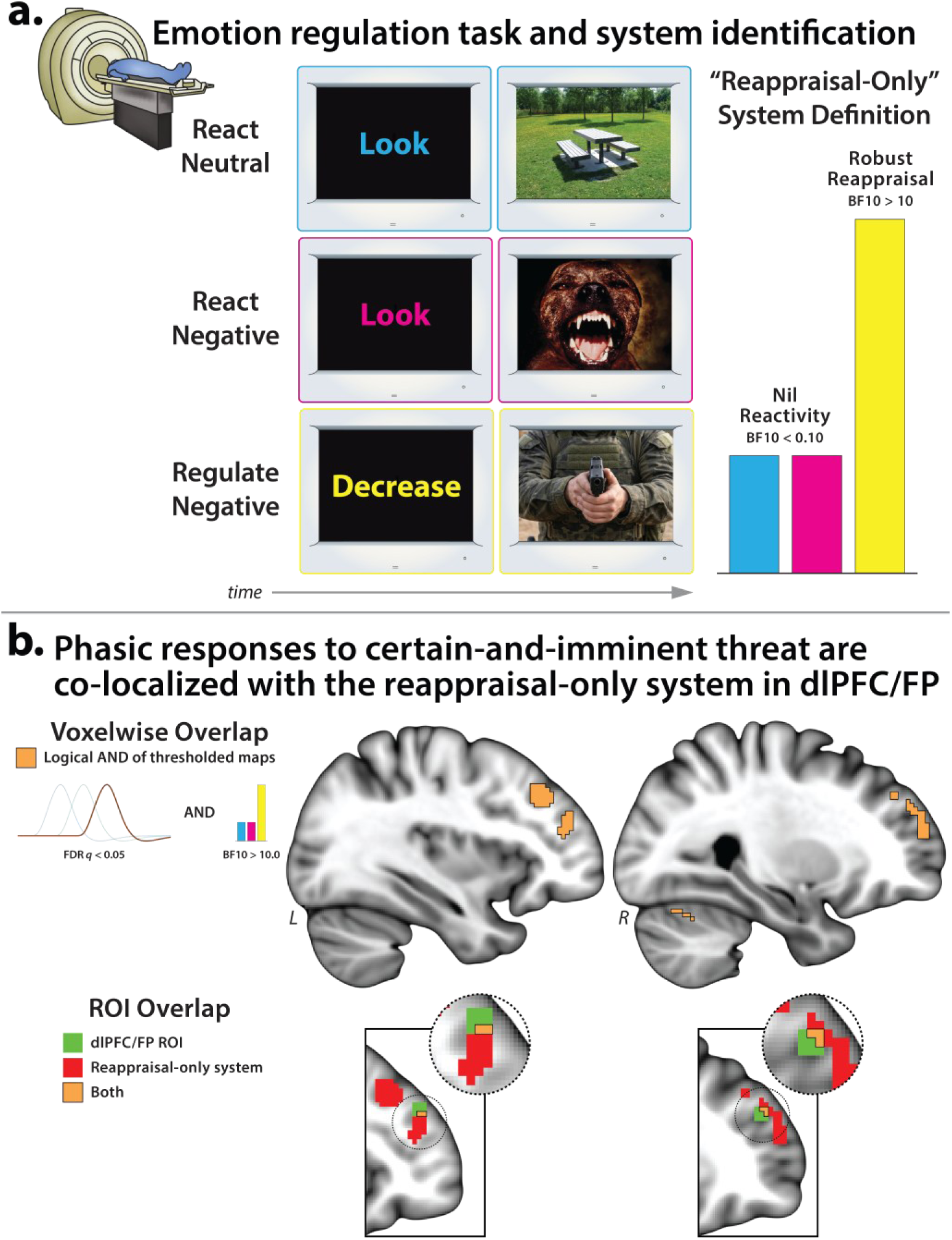
Threat-sensitive regions of the dlPFC/FP are anatomically colocalized with Bo, Wager, and colleagues’ reappraisal-specific emotion-regulation system. To understand the functional significance of the dlPFC/FP region highlighted by our prospective-longitudinal results, we used publicly available data to characterize the degree of overlap with neural systems linked to emotional reactivity and regulation in a comprehensive mega-analysis (*N*=358) by Bo, Wager, and colleagues (Bo et al., 2024). **a. Emotion regulation task and system identification.** Participants completed a three-condition fMRI paradigm assessing emotional reactivity (React Negative vs. React Neutral) and regulation (Regulate Negative vs. React Negative). A compound Bayesian criterion was used to rigorously identify regions selectively involved in down-regulating task-elicited negative affect. This “reappraisal-only” system was defined to include regions showing robust activation in the Regulate Negative condition (*BF_10_*>10) *and* negligible responses to unpleasant photographs in the absence of explicit regulation instructions (*BF_10_*<0.10). **b. Phasic responses to certain-and-imminent threat are co-localized with the “reappraisal-only” system in dlPFC/FP.** Upper row shows the minimum conjunction (logical “AND”) of phasic response to certain-and-imminent threat in the Maryland iRisk sample and Bo’s reappraisal-only system. Lower row shows voxelwise overlap (*orange*) between the dlPFC/FP ROIs used in our analyses (*green*) and Bo’s reappraisal-only system (*red*). Abbreviations—*BF₁₀*, Bayes factor; dlPFC, dorsolateral prefrontal cortex; FDR, false discovery rate; FP, frontal pole; ROI, region of interest. *Note.* The image of the gunman was generated using artificial intelligence and does not depict any specific person, living or deceased.

Our findings also have methodological implications. On one hand, questionnaire studies provide compelling evidence that more frequent use of adaptive emotion-regulation strategies confers resilience and is an active ingredient in effective psychosocial treatments (Clamor et al., 2026; Daros et al., 2021; Kökönyei et al., 2024). Yet neuroimaging research has almost entirely focused on instructed emotion-regulation paradigms, which minimize variation in the likelihood or frequency of using cognitive reappraisal and other adaptive regulatory strategies (Silvers & Moreira, 2019; Suri et al., 2015). Indeed, two recent large-scale studies demonstrate that the degree of emotion-regulation circuit recruitment is effectively unrelated to the kinds of frequency-focused questionnaire data that are the focus of most clinical research (Bo et al., 2024; Sicorello et al., 2026). Given this misalignment between the construct of interest and experimental assays, it is perhaps unsurprising that case-control neuroimaging studies have generally failed to uncover robust neural differences in instructed emotion-regulation tasks (Lincoln et al., 2022). Our results and those of others (Sicorello et al., 2026) suggest that it will be more fruitful to re-focus neuroimaging research on tasks that capture variation in the likelihood of regulation, whether implemented as an explicit choice (Suri et al., 2015) or an implicit one (Silvers et al., 2015; Vlasenko et al., 2024; Volokhov & Demaree, 2010).

Our results indicate that phasic frontocortical reactivity to certain threat predicts a statistically credible but numerically modest amount of variance in future internalizing symptoms (3.5%-4.8%; **Supplementary Tables S37, S53-S56**), a bit stronger than longitudinal associations between N/NE and divorce (2.9%) (Roberts et al., 2007). While too modest for screening or other clinical applications, the magnitude of this association compares favorably with other psychiatrically relevant brain-phenotype associations, including prospective associations between striatal reward reactivity and depression (1%) and amygdala reactivity to threat-related faces and internalizing symptoms (2.7%) (Grogans et al., 2022). From a mechanistic perspective, the small-but-reliable hits uncovered by adequately powered association studies are useful for prioritizing targets for perturbation studies. This reflects the fact that modest brain-behavior associations do not preclude substantially larger effects with targeted biological interventions (e.g., TMS; Shackman & Fox, 2018).

It merits comment that phasic frontocortical threat reactivity was not credibly related to general distress at baseline. This is neither unprecedented nor wholly surprising. Paralleling the present results, Pizzagalli and colleagues showed that resting cingulate theta activity is robustly associated with the course of depressive symptoms in a large multi-site sample, but unrelated to individual differences in baseline severity (Pizzagalli et al., 2018). Several features of our study design make this pattern less puzzling. It is well established that excluding individuals based on a correlate of the outcome (i.e., internalizing severity) typically attenuates cross-sectional associations (Winship & Mare, 1992) while leaving baseline-adjusted prospective-longitudinal estimates largely unaffected (Gelman et al., 2020). Because the present sample was collected as part of a parent study focused on internalizing risk, individuals with a current diagnosis were excluded. While this was necessary to address our aims, it transiently restricted the upper range of internalizing symptoms, attenuating cross-sectional brain-symptom associations. Because general distress is only moderately stable, this restriction fades with time. Indeed, the variance in general-distress symptoms at follow-up was a third larger than baseline (consistent with stochastic experiences and regression to the mean re-populating the upper part of the distribution across the follow-up; Bland & Altman, 1994; Held & Foley, 1994), affording a greater breadth of symptoms to predict. In sum, a credible prospective association in the absence of a cross-sectional one is entirely consistent with both prior work and the statistical properties of the Maryland iRisk study design.

Clearly, several challenges remain for future research. First, it will be important to determine whether our conclusions generalize to more clinically and demographically representative samples, other threats (e.g., social), other kinds of threat uncertainty, and more severe-but-infrequent stressors (e.g., romantic breakup, high-stakes examination, trauma; Bolger & Schilling, 1991; Kendler et al., 2025; Mineka et al., 2020; Monroe & Harkness, 2022; Okhan et al., 2026; Villano & Heller, 2024; Villano et al., 2024). Second, the origins of internalizing illness are complex, multifactorial, and likely reflect the coordinated interactions of widely distributed neural networks (Mineka et al., 2020; Monroe & Harkness, 2022; Tozzi et al., 2024; Zhang et al., 2023). Moving forward, it will be important to clarify the relevance of functional connectivity between dlPFC/FP and regions proximally involved in generating symptoms and signs of negative affect.

Internalizing illness imposes a staggering burden on public health, afflicting ∼690M individuals worldwide each year (GBD2021, 2024; IHME, 2025). In the U.S., nearly 1 in 3 individuals will experience a lifetime anxiety disorder (NCS-R, 2007) and 1 in 5 will experience a depression disorder (Hasin et al., 2018). Direct healthcare costs exceed $75B annually and diagnoses and service utilization are surging (Brody & Hughes, 2025; Cummings et al., 2025; Dieleman et al., 2025; Forrest et al., 2025; Gkitakou et al., 2026; Keyes et al., 2024; Momen et al., 2025; Olfson et al., 2025a, 2025b; SAMHSA, 2024; Wu et al., 2025; Yang et al., 2024). Existing first-line treatments are only moderately effective, and remain inaccessible, unacceptable, or intolerable for many (Brenan, 2024; Craske et al., 2017; Cuijpers et al., 2024; Cuijpers et al., 2020; Davenport et al., 2023; Harrer et al., 2025; Marx et al., 2023; NAMI, 2021, 2023; PANF, 2023; PHCoE, 2021; Pollitz et al., 2023; Reinert et al., 2024; RHIhub, 2024; Simon et al., 2024; Walker et al., 2015). Our results highlight the relevance of phasic dlPFC/FP threat reactivity to the longitudinal development of internalizing symptoms, demonstrating that individuals marked by stronger surges in activation just before threat encounters show a more favorable trajectory of general-distress symptoms. Converging lines of evidence motivate the hypothesis that this association stems from individual differences in the spontaneous regulation of acute distress. These observations provide a neurobiological framework for conceptualizing a key transdiagnostic internalizing symptom, highlight key avenues for future research, and lay the groundwork for developing more effective intervention strategies. A comparatively large, racially diverse, and risk-enriched sample and best-practices approach enhance confidence in the robustness and translational relevance of these findings.

## Supporting information

Supplementary Method and Results

## Supplement

Supplementary Method, Results, and Discussion (one .docx file)

## ACKNOWLEDGEMENTS

Authors acknowledge assistance and critical feedback from A. Antonacci, J. Blanchard, C. Conway, S. Das, L. Friedman, J. Furcolo, M. Gamer, A. Gard, C. Grubb, G. Hancock, R. Hum, C. Kaplan, T. Kashdan, J. Kuang, C. Lejuez, D. Limon, B. Nacewicz, L. Pessoa, E. Redcay, S. Rose, J. Swayambunathan, M. Tabor, A. Vogel, members of the Affective and Translational Neuroscience Laboratory, the staff of the Maryland Neuroimaging Center, and the Offices of the Registrar and Academic Computing Services at the University of Maryland. This work was partially supported by the National Biomedical Research Institute; National Institutes of Health (AA030042, AA031261, DA040717, MH107444, MH121409, MH121735, MH126426, MH128336, MH129851, MH131264, MH132280, OD011107); National Research Foundation of Korea (2021R1F1A1063385, 2021S1A5A2A03070229); University of California, Davis; University of Maryland; and Yonsei Signature Research Cluster Program (2021-22-0005). Authors declare no conflicts of interest.

## AUTHOR CONTRIBUTIONS

A.J.S., K.A.D., and J.F.S. designed the overall study. K.N.K. and A.J.S. envisioned the present project. J.F.S. and A.J.S. developed and optimized the imaging paradigm. K.A.D. managed data collection and study administration. K.A.D., J.F.S., A.S.A., S.I., J.W., L.E.C., and R.M.T. collected data. K.N.K., S.E.G., J.F.S., and A.J.S. developed the analytic strategy. J.F.S., M.K., and A.J.S. developed data processing and analytic software for imaging analyses. J.H., J.F.S., and H.C.K. processed imaging data. S.E.G., P.R.D., K.N.K., and A.J.S. curated clinical and life-stress data. K.N.K., S.E.G., J.F.S., and A.J.S. analyzed data. K.N.K., S.E.G., A.S.F., J.F.S., and A.J.S. interpreted data. K.N.K., S.E.G., and A.J.S. wrote the paper. K.N.K., S.E.G., and A.J.S. created figures and tables. A.J.S. funded and supervised all aspects of the study. All authors contributed to reviewing and revising the paper and approved the final version.

## PREREGISTRATION

Our general approach and hypotheses were preregistered (https://osf.io/8efbv/).

## RESOURCE SHARING

Raw data and select materials are publicly available at the National Institute of Mental Health Data Archive (https://nda.nih.gov/edit_collection.html?id=2447). Neuroimaging maps and anatomical regions-of-interest are available at NeuroVault (https://identifiers.org/neurovault.collection:24796). Task materials are available at OSF (https://osf.io/e2ngf). De-identified processed data and analytic code are available at OSF (https://osf.io/8efbv/). The negative affect brain signature is available at GitHub (https://github.com/canlab/Neuroimaging_Pattern_Masks/tree/master/Multivariate_signature_patterns/2021_Ceko_MPA2_multiaversive).

## AI DISCLOSURE

The modeling framework was co-designed by K.N.K., S.E.G., and A.J.S. Original code, figures, and tables were created by K.N.K. Generative artificial intelligence was used for project management; data, analytics, and code audits; reproducible pipeline development and testing; code styling and annotation; and figure/table optimization. See the **Supplement** for full details. Protected information was not provided to AI; all data were de-identified. A.J.S. and K.N.K. verified all output. Authors take full responsibility for all content and conclusions.

