## Supplementary Method and Results for "Threat-Evoked Prefrontal Activity Is Associated With a More Favorable Course of Transdiagnostic Internalizing Symptoms"

[1]Department of Psychology, University of Maryland; [2]Neuroscience and Cognitive Science Program, University of Maryland; & [3]Maryland Neuroimaging Center, University of Maryland, College Park, MD 20742 USA; [4]Section on Neuroscience and Novel Therapeutics, Emotion and Development Branch, National Institute of Mental Health, Bethesda, MD 20892 USA; [5]Department of Psychology, Yonsei University, Seoul 03722, Republic of Korea; [6]Department of Psychology, Hofstra University, Hempstead, NY 11549 USA; [7] Department of Child and Adolescent Psychiatry and Behavioral Sciences, Children’s Hospital of Philadelphia, Philadelphia, PA 19104 USA; [8]Manning College of Information and Computer Sciences, University of Massachusetts Amherst, Amherst, MA 01002 USA; [9]River City Counseling, Chattanooga, TN 37419 USA; [10]McGill Neuropsychology, Bethesda, MD 20814 USA; [11]Charité–Universitätsmedizin Berlin, 10117 Berlin, Germany; [12]Department of Psychology and [13]National Biomedical Research Institute, University of California, Davis, CA 95616 USA.

* contributed equally

**Please address manuscript correspondence to**

Kalina N. Kalinova (kkalinov@umd.edu) or Alexander J. Shackman (shackman@umd.edu)

### Contents



- **Participant Flow, Attrition, and Reliability** 4
- **Preregistration Deviation, Additions, and Clarification** 6
- **Most Frequent Negative Life Events** 11
- **Task Schematic** 12
- **AI Disclosure** 13
- **Cluster Tables for Whole-Brain Activation Contrasts** 14
- **NLE-Only Prospective-Longitudinal Models** 94
- **Cross-Sectional Models, Primary Outcomes** 97
- **Credible Prospective-Longitudinal Model: Frontocortical Composite and General Distress** 112
- **Frontocortical Composite and General Distress: Partial-Regression Figure** 113
- **Robustness Tests: Frontocortical Composite and General Distress** 114
- **Prospective-Longitudinal Models Without a Credible Brain Association, Primary Outcomes** 115
- **Supplementary Note 1** 129
- **Incremental Validity Test: Frontocortical Composite vs. Other Regions and General Distress** 130
- **Incremental Validity Tests: Frontocortical Composite vs. Neuroticism/Negative Emotionality and General Distress** 132
- **Frontocortical Composite Regional-Decomposition** 134
- **dlPFC/FP and General Distress: Partial-Regression Figure** 138
- **Robustness Tests: dlPFC/FP and General Distress** 139
- **dlPFC/FP and General Distress, Baseline General Distress Omitted from the Model** 140
- **Supplementary Note 2** 141
- **Exploratory Models** 142
- **Exploratory Models, Frontocortical Decomposition and Simple Slopes** 212
- **Exploratory Models, Robustness Tests** 217
- **Exploratory Models, Partial-Regression and Simple-Slope Figures** 219
- **Supplementary Discussion Figure** 222
- **Supplementary References** 223

**User Note—***This file is meant to be used with the Navigation pane in Microsoft Word. On a Mac, type ⌘ + F. On a Windows machine, type <control>+F. Then select the Headings menu. Clicking on the headings will “jump” to that location in the document.*

#### Participant Flow, Attrition, and Reliability

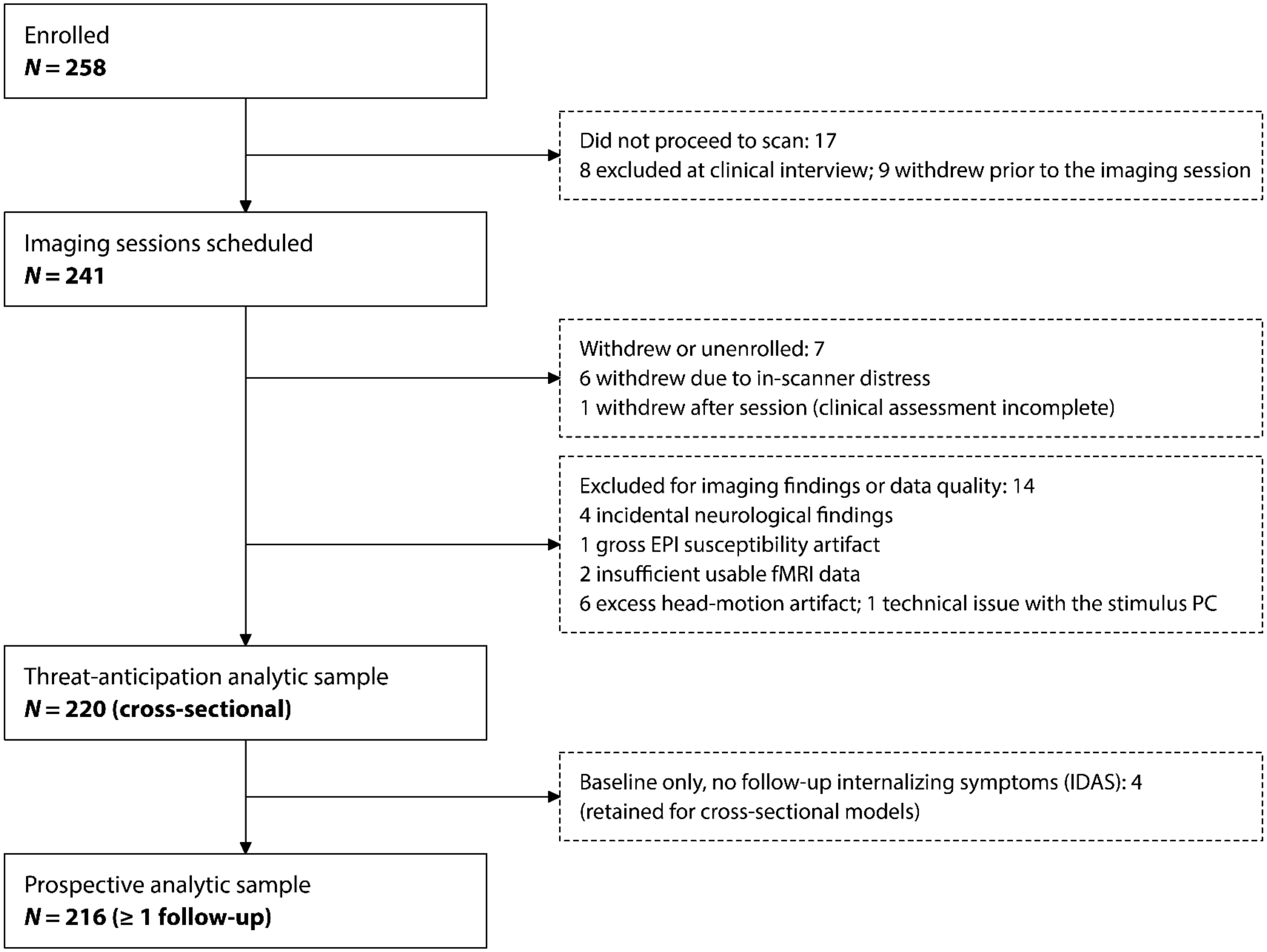


**Supplementary Figure S1. CONSORT diagram.** Missing assessments at each wave are reported in Table S1. Abbreviations—EPI, echoplanar imaging; fMRI, functional magnetic resonance imaging; IDAS, Inventory of Depression and Anxiety Symptoms; MRI, magnetic resonance imaging.

#### Table S1

*Sample Attrition and Data Missingness*

| Assessment | *n* available | *n* missing | % missing |
| --- | --- | --- | --- |
| **IDAS (self-report)** | | | |
| 0 months | 220 | 0 | 0.0 |
| 6 months | 218 | 2 | 0.9 |
| 24 months | 215 | 5 | 2.3 |
| 30 months | 214 | 6 | 2.7 |
| ≥ 1 follow-up (24- or 30-mo) | 216 | 4 | 1.8 |
| **SCID-5 (diagnostic interview)** | | | |
| 0 months | 220 | 0 | 0.0 |
| 15 months | 217 | 3 | 1.4 |
| 30 months | 215 | 5 | 2.3 |
| ≥ 1 follow-up (15- or 30-mo) | 218 | 2 | 0.9 |
| **C-IRLE / NLE (life-events interview)** | | | |
| 0 months | 220 | 0 | 0.0 |
| 15 months | 217 | 3 | 1.4 |
| 30 months | 214 | 6 | 2.7 |
| ≥ 1 follow-up (15- or 30-mo) | 218 | 2 | 0.9 |

*Note.* A total of 220 participants had usable baseline neuroimaging data. Of them, four provided no follow-up symptom data. Two of the four completed a 15-month interview. All four are included in cross-sectional, but not prospective-longitudinal analyses. Interview counts reflect usable assessments. One participant completed a 15-month interview that was not codable and one 30-month C-IRLE record was erroneously destroyed before coding. Abbreviations—C-IRLE, Cambridge Interview for Recent Life Events; IDAS, Inventory of Depression and Anxiety Symptoms; NLE, severity-weighted Negative Life Events score derived from the follow-up C-IRLE and analytically available for participants with ≥ 1 follow-up C-IRLE; SCID-5, Structured Clinical Interview for DSM-5.

### Preregistration Deviation, Additions, and Clarification

Our general hypotheses and approach were preregistered (https://osf.io/8efbv/). In this section, we disclose all deviations, key additional analyses, and one minor factual clarification.

#### A. Deviation

##### A1 · IDAS Suicidality · DEVIATION

*Registered.* Suicidality was 1 of 8 IDAS scales designated for exploratory analysis.

*Rationale.* The scale showed a severe floor effect. At baseline, 145 of 220 participants (65.9%) scored at the scale minimum, and 165 of 220 (75.0%) scored within half a point of it. Given this lack of variance, the scale cannot be accommodated by standard regression models and we elected to remove it from analyses.

*Timing.* After analyses were begun, but before results were known.

#### B. Additions

##### B1 · Robustness checks · ADDITION

*Registered.* Robustness checks were not included in the preregistered analytic plan.

*Rationale and Implementation.* A series of checks was used to assess the robustness of credible ($BF_{10} \geq 3$) main and interaction effects and, ultimately, to determine which effects merited discussion. This approach incorporates several methodological best practices and is more conservative than the preregistered plan.

**Influential observations.** MM robust regression is more resistant to predictor ($x$) and outcome ($y$) outliers than either ordinary least squares (OLS) regression or Tukey biweight robust regression (M estimator), but it is an imperfect safeguard (Yohai, 1987). A case that is extreme on the predictors can still exert an undue influence on model fit. Therefore, a two-stage refit was used to test whether credible effects survive the exclusion of a limited number of influential observations. In Stage 1, bad-leverage cases were excluded and the robust regression was refit. Bad-leverage cases are extreme on the predictors ($x$) and poorly fitted by the model (Rousseeuw & van Zomeren, 1990). In Stage 2, both bad-leverage cases and vertical outliers were excluded and the model was again refit. Vertical outliers ($y$) are poorly fitted but not extreme on the predictors. At each stage, Bayesian credibility was re-evaluated . Effects were classified as "robust" if they remained credible after both refits, "marginal" if they remained credible after the first refit but not the second, and "fragile" if they were not credible after the first refit.

**Interactions: Scale invariance and curvature.** *Brain* × *NLE* interactions can be misleading. A credible interaction means that the product of the two standardized predictors explains credible variance in symptoms, but in isolation it does not license moderation claims. First, ordinal interactions depend on the scale of measurement. Monotonic transformations of the outcome can create, remove or reverse them (Loftus, 1978; Wagenmakers et al., 2012). To assess this, we tested whether credible interactions are robust across three monotonic transforms, consistent with methodological recommendations (Wagenmakers et al., 2012). The transforms were chosen to span different degrees and kinds of rescaling, including mild and moderate power transforms (square-root and natural-logarithm; Box & Cox, 1964) and a rank transform that discards all interval and spacing information (rank-based inverse normal; Beasley et al., 2009). Interactions were classified as "scale-invariant" if the interaction was credible at the nominal sample size across all three transforms, "scale-sensitive" if it was credible under a subset, and "scale-dependent" if it was credible under none. Second, curvilinear associations (e.g., $NLE^2 \rightarrow Symptoms$) can produce, inflate or reverse the sign of interaction terms when predictors are correlated. Therefore, we tested whether credible interactions are robust to the inclusion of three additional squared predictor terms ($\textit{CT-Phasic}^2$, $\textit{UT-Sustained}^2$, and $NLE^2$), consistent with best practices (Cortina, 1993; Ganzach, 1997; Lubinski & Humphreys, 1990). Interactions were classified as "curvature-independent" if the linear *Brain* × *NLE* interaction term remained credible at the nominal sample size with the three squared terms in the model, and "curvature-confounded" if it did not.

*Timing.* After analyses were begun.

#### B2 · Confirmatory tests of the whole-brain negative-affect signature · ADDITION

*Registered.* Confirmatory tests of the kind previously used by our group (Cornwell et al., 2025) were erroneously omitted from the preregistration.

*Rationale and Implementation.* As a precursor to hypothesis testing, we confirmed that the signature (Čeko et al., 2022) is nominally sensitive to anticipated threat. Specifically, one-sample Student’s *t*-tests were used to compare sustained responses to uncertain threat and phasic responses to certain threat, both relative to the implicit baseline.

##### B3 · Follow-up incremental validity tests · ADDITION

*Registered.* Incremental validity follow-up tests were not included in the preregistered analytic plan.

*Rationale and Implementation.* In head-to-head comparisons of criterion validity, simple paper-and-pencil measures often outperform more sophisticated neuroimaging measures (Shackman & Fox, 2018). To gauge the added explanatory value (‘incremental validity’) of credible brain metrics, we recomputed the relevant MM-robust GLM after incorporating one of two multi-occasion questionnaire measures of N/NE, a key risk factor for internalizing illness. A similar approach was used to assess the neural specificity of credible brain metrics, with the remaining regions and their interaction terms added as simultaneous predictors.

#### C. Minor Factual Clarification

##### C1 · Variable standardization · CLARIFICATION

*Registered.* “All predictors will be mean-centered.”

*Clarified.* We meant to convey that predictors and outcomes would be $z$-transformed and, hence, regression coefficients would be standardized. Each variable was transformed once, using all available observations. This placed all variables on the same standard scale. Interaction terms represent the product of the standardized components.

##### C2 · Frontocortical composite · CLARIFICATION

*Registered.* “We will also examine a functionally defined frontocortical composite that encompasses the bilateral midcingulate cortex (MCC), anterior insula/frontal operculum (AI/FrO), and dorsolateral prefrontal cortex (dlPFC).”

*Clarified.* We meant to convey that this would include 4 predictors, as in prior work by our group (Hur et al., 2022).

**Table S2**
*Internal-Consistency Reliability of the IDAS Scales by Assessment Wave*

| **Scale** | ***k*** | **0-Month** | | **6-Month** | | **24-Month** | | **30-Month** | |
| --- | --- | --- | --- | --- | --- | --- | --- | --- | --- |
| | | **α** | **ω** | **α** | **ω** | **α** | **ω** | **α** | **ω** |
| Anhedonia | 8 | .92 | .92 | .92 | .92 | .94 | .94 | .93 | .93 |
| Appetite Gain | 3 | .74 | .74 | .78 | .78 | .77 | .78 | .83 | .83 |
| Appetite Loss | 3 | .92 | .92 | .95 | .95 | .96 | .96 | .95 | .95 |
| Dysphoria | 10 | .90 | .90 | .89 | .89 | .92 | .92 | .90 | .91 |
| Ill Temper | 5 | .73 | .76 | .84 | .85 | .83 | .83 | .83 | .85 |
| Insomnia | 6 | .75 | .77 | .73 | .75 | .80 | .81 | .84 | .84 |
| Lassitude | 6 | .79 | .80 | .78 | .79 | .81 | .81 | .80 | .81 |
| Panic | 8 | .83 | .86 | .86 | .87 | .86 | .87 | .88 | .89 |
| Social Anxiety | 5 | .78 | .79 | .83 | .84 | .76 | .77 | .76 | .77 |
| Suicidality | 6 | .82 | .85 | .81 | .84 | .88 | .91 | .79 | .81 |
| Traumatic Intrusions | 4 | .70 | .71 | .82 | .83 | .81 | .82 | .81 | .82 |

*Note.* Anhedonia is reverse-scored IDAS Well-Being. Abbreviations—α, Cronbach's coefficient alpha; ω, McDonald's omega (total); IDAS, Inventory of Depression and Anxiety Symptoms; *k*, number of items in the scale.

**Table S3**
*Internal-Consistency Reliability of the Composite IDAS Scales at Baseline and Follow-Up*

| Scale | $k$ | Baseline | | Follow-Up | |
|---|---|---|---|---|---|
| | | $\alpha$ | $\omega$ | $\alpha$ | $\omega$ |
| Anhedonia | 8 | .94 | .94 | .95 | .95 |
| Appetite Gain | 3 | .80 | .80 | .83 | .84 |
| Appetite Loss | 3 | .95 | .95 | .96 | .96 |
| Dysphoria | 10 | .91 | .92 | .93 | .93 |
| Ill Temper | 5 | .80 | .82 | .86 | .87 |
| Insomnia | 6 | .77 | .79 | .86 | .86 |
| Lassitude | 6 | .82 | .83 | .85 | .85 |
| Panic | 8 | .87 | .88 | .90 | .90 |
| Social Anxiety | 5 | .85 | .86 | .80 | .80 |
| Suicidality [a] | 6 | .83 | .86 | .85 | .90 |
| Traumatic Intrusions | 4 | .81 | .82 | .86 | .87 |

*Note.* $N = 220$ cross-sectional sample at baseline and $N = 216$ prospective-longitudinal sample at follow-up (listwise deletion within each scale). Composite “baseline” and “follow-up” scores are item sums over the 0- and 6-month and the 24- and 30-month waves, respectively. Anhedonia is reverse-scored IDAS Well-Being. Abbreviations—$\alpha$, Cronbach's coefficient alpha; $\omega$, McDonald's omega (total); IDAS, Inventory of Depression and Anxiety Symptoms; $k$, number of items in the scale. [a] Suicidality shows strong floor effects in this non-clinical cohort; coefficients should be read with that distribution in mind.

#### Most Frequent Negative Life Events

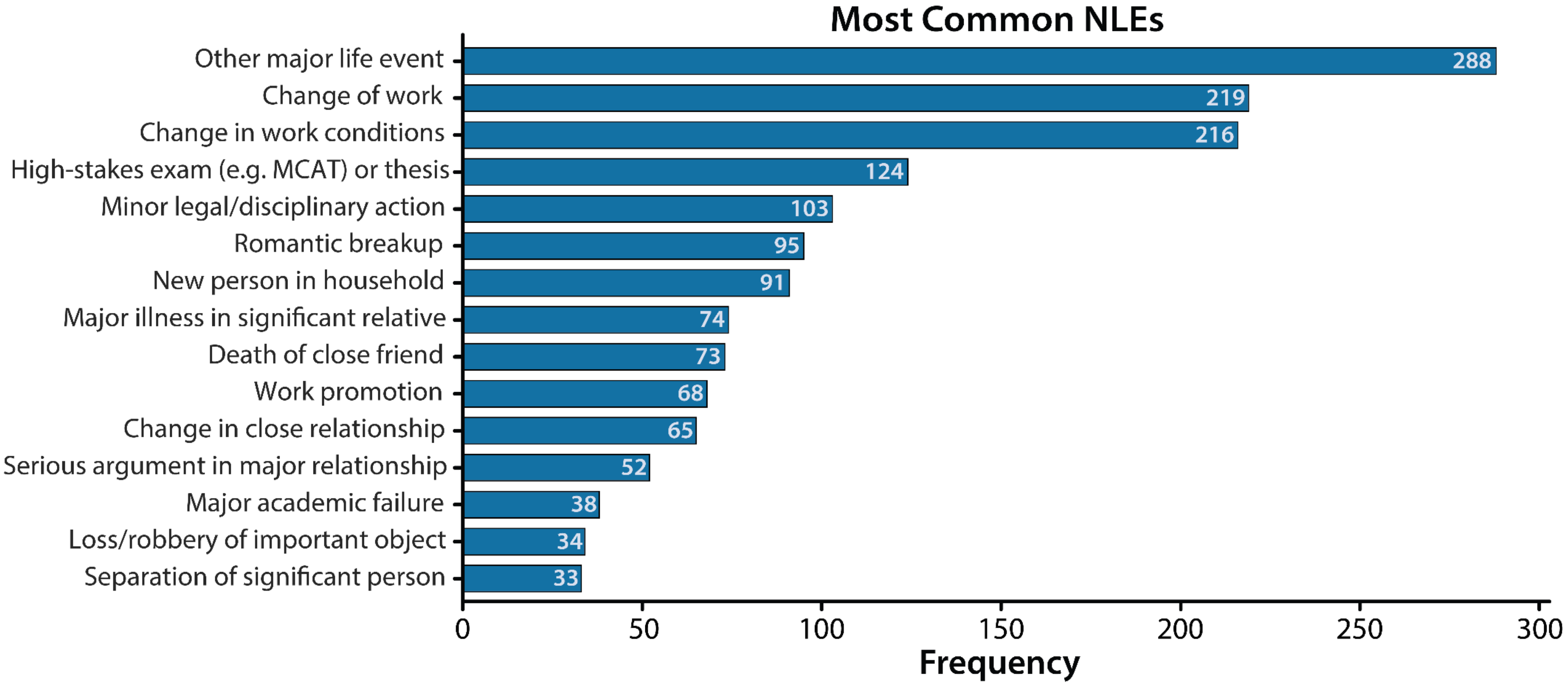



**Supplementary Figure S2. Most frequent NLEs.** Bar chart depicts the 15 most frequently reported NLEs across the 30-month follow-up. Abbreviations—MCAT, Medical College Admission Test; NLE, negative life events.

#### Task Schematic

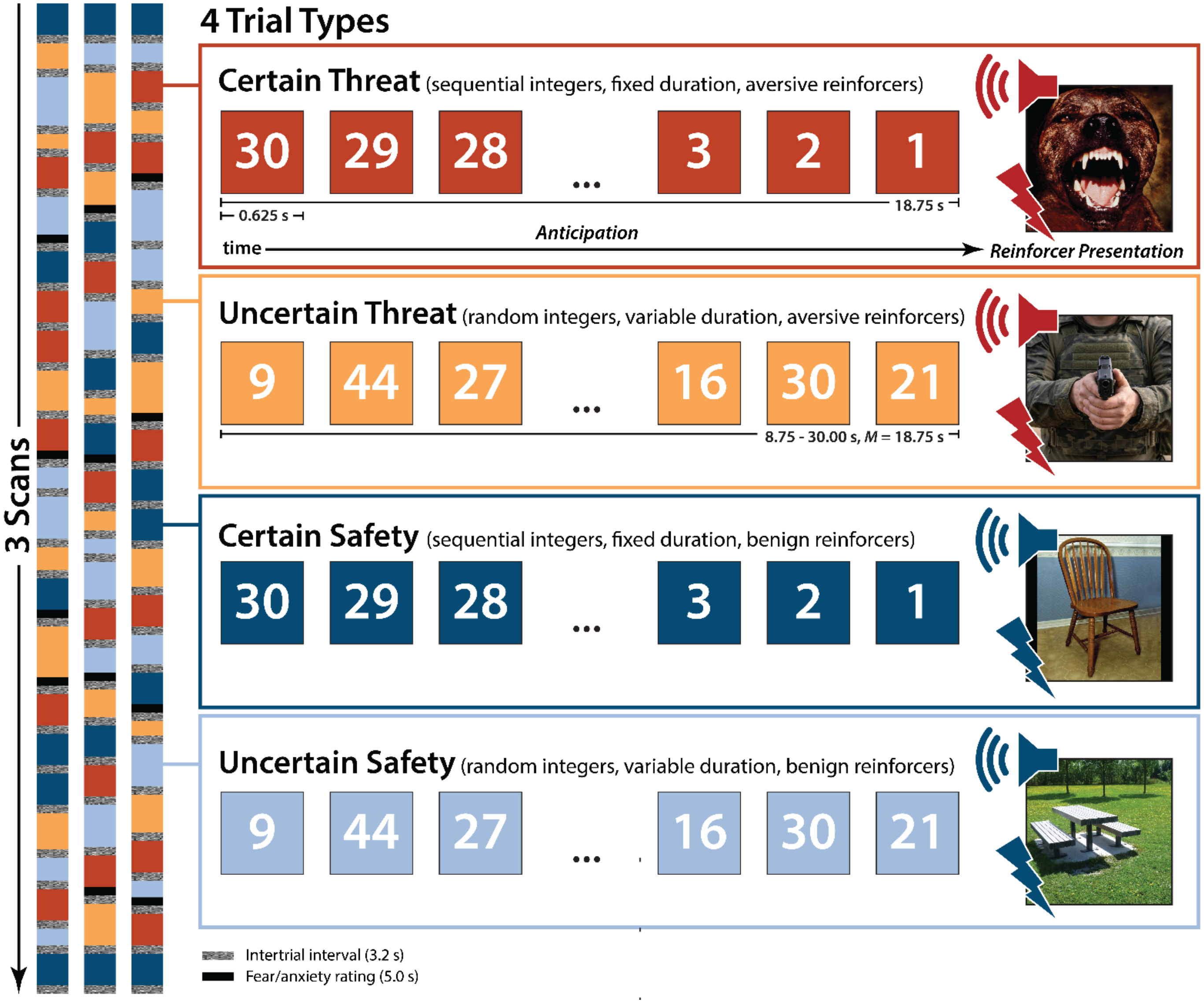



**Supplementary Figure S3. Threat-anticipation paradigm.** The Maryland Threat Countdown task takes the form of a 2 (*Valence:* Threat, Safety) × 2 (*Temporal Certainty:* Certain, Uncertain) repeated-measures, randomized event-related design. Participants were completely informed about the task design and contingencies prior to scanning. The task was administered in 3 scans, with short breaks between scans. On certain-threat trials, participants saw a descending stream of integers (“countdown”) for 18.75 s. To ensure robust anxiety, this anticipation epoch always terminated with the presentation of a noxious electric shock, unpleasant photograph, and thematically related audio clip (e.g., scream). Uncertain-threat trials were similar, but the integer stream was randomized and presented for an uncertain and variable duration (8.75–30.00 s; $M$ = 18.75 s). Participants knew that something aversive was going to occur, but they had no way of knowing precisely *when*. Safety trials were similar but terminated with the delivery of benign reinforcers (e.g., just-perceptible electrical stimulation). White-noise visual masks (3.2 s) were presented between trials to minimize persistence of visual reinforcers in iconic memory. Participants were periodically prompted to rate the intensity of fear/anxiety experienced a few seconds earlier, during the anticipation (“countdown”) epoch of the prior trial. *Note.* The image of the gunman was generated using artificial intelligence and does not depict any specific person, living or deceased.

### AI Disclosure

**Table S4**
*Detailed AI Disclosure (Claude Opus 4.8 and 5.5, default parameters)*

| Task | Phase 1 — Analytics Development | Phase 2 — Audits and Optimization |
| --- | --- | --- |
| Data Integrity Audit | KNK and SEG performed initial audit | AJS and Claude audited and addressed. KNK verified. |
| Core Statistical Code | KNK wrote and implemented the original statistical code, under the direction of AJS, and with consultation from SEG and Claude | AJS and Claude audited the analytic plan and *R* code against best practices and optimized style and annotation. AJS and Claude developed and tested the reproducibility kit. KNK verified. |
| Bayesian-significance criterion | AJS and KNK designed in consultation with Claude | N/A |
| Statistical Robustness/Fragility Tests | AJS designed in consultation with Claude | AJS and Claude implemented and audited. KNK verified. |
| Figures/Tables | KNK wrote and implemented the original code for creating figures and tables, with consultation from SEG | AJS and Claude audited and optimized style and annotation. KNK verified. |
| Manuscript | KNK, SEG, and AJS drafted the manuscript | Claude verified that all methodological and statistical claims aligned with the statistical code and output and provided feedback on substance and copy |
| Project Management | AJS managed operations, task delegation, and milestones in collaboration with Claude | N/A |

### Cluster Tables for Whole-Brain Activation Contrasts

#### Table S5

*Descriptive Statistics for Clusters and Local Extrema Showing Greater Activation for the Uncertain-Threat Sustained Regressor Relative to the Implicit Baseline (Whole-Brain FDR-Corrected, $q < 0.05$; 4-mm FWHM Smoothed Data)*

| Cluster Volume ($mm^3$) | Region | $t$ | $x$ | $y$ | $z$ |
| --- | --- | --- | --- | --- | --- |
| 91,944 | Right Frontal Pole | 6.96 | 54 | 40 | −6 |
| | Right Frontal Orbital Cortex | 12.62 | 32 | 22 | −8 |
| | Right Frontal Operculum Cortex | 15.28 | 46 | 20 | 0 |
| | Right Inferior Frontal Gyrus, pars opercularis | 10.17 | 58 | 10 | 4 |
| | Left Accumbens | 3.52 | −8 | 8 | −8 |
| | Right Precentral Gyrus | 9.27 | 62 | 8 | 10 |
| | Right Accumbens | 4.64 | 10 | 6 | −8 |
| | Left Caudate | 6.38 | −16 | 4 | 22 |
| | Left Bed Nucleus of the Stria Terminalis | 5.49 | −8 | 4 | −2 |
| | Right Central Opercular Cortex | 11.61 | 54 | 4 | 4 |
| | Right Putamen | 11.77 | 26 | 2 | −6 |
| | Right Thalamus | 8.23 | 10 | 0 | 8 |
| | Right Pallidum | 5.61 | 12 | −2 | −6 |
| | Left Thalamus | 4.61 | 0 | −4 | 6 |
| | Right Caudate | 7.94 | 12 | −4 | 16 |
| | Right Amygdala | 4.33 | 20 | −4 | −10 |
| | Right Amygdala | 4.51 | 26 | −10 | −12 |
| | Left Thalamus | 7.69 | −4 | −18 | −2 |
| | Left Brain-Stem | 10.83 | −2 | −28 | −2 |
| | Right Brain-Stem | 11.09 | 4 | −28 | −2 |
| 72,360 | Left Cingulate Gyrus, anterior division | 12.49 | −4 | 20 | 34 |
| | Right Cingulate Gyrus, anterior division | 7.86 | 2 | 20 | 22 |
| | Right Inferior Frontal Gyrus, pars opercularis | 3.36 | 48 | 20 | 24 |
| | Right Paracingulate Gyrus | 14.06 | 10 | 18 | 36 |
| | Left Middle Frontal Gyrus | 3.71 | −46 | 10 | 48 |
| | Left Paracingulate Gyrus | 10.78 | −8 | 10 | 40 |

| **Cluster Volume ($mm^3$)** | **Region** | ***t*** | ***x*** | ***y*** | ***z*** |
| --- | --- | --- | --- | --- | --- |
| | Left Superior Frontal Gyrus | 11.68 | −14 | 6 | 66 |
| | Left Juxtapositional Lobule Cortex (formerly Supplementary Motor Cortex) | 11.84 | −4 | 4 | 48 |
| | Right Juxtapositional Lobule Cortex (formerly Supplementary Motor Cortex) | 15.12 | 8 | 4 | 54 |
| | Right Superior Frontal Gyrus | 11.81 | 16 | 4 | 68 |
| | Right Precentral Gyrus | 13.66 | 42 | −2 | 48 |
| | Left Precentral Gyrus | 7.62 | −38 | −4 | 48 |
| | Left Cingulate Gyrus, posterior division | 6.18 | −4 | −24 | 30 |
| | Right Cingulate Gyrus, posterior division | 6.30 | 6 | −24 | 28 |
| | Right Postcentral Gyrus | 6.27 | 46 | −26 | 50 |
| 30,592 | Right Middle Temporal Gyrus, temporooccipital part | 2.96 | 46 | −56 | 6 |
| | Right Temporal Occipital Fusiform Cortex | 4.84 | 44 | −60 | −16 |
| | Right Lateral Occipital Cortex, inferior division | 8.89 | 42 | −82 | −14 |
| | Right Occipital Fusiform Gyrus | 10.91 | 22 | −86 | −6 |
| | Right Occipital Pole | 11.85 | 26 | −94 | 12 |
| 26,320 | Left Frontal Pole | 2.46 | −48 | 44 | −2 |
| | Left Frontal Operculum Cortex | 15.95 | −38 | 14 | 4 |
| | Left Inferior Frontal Gyrus, pars opercularis | 8.74 | −56 | 12 | 8 |
| | Left Putamen | 9.52 | −26 | 6 | −6 |
| | Left Precentral Gyrus | 9.34 | −56 | 4 | 6 |
| | Left Central Opercular Cortex | 11.03 | −48 | 2 | 2 |
| | Left Pallidum | 3.84 | −20 | −10 | −4 |
| 21,592 | Right Middle Temporal Gyrus, posterior division | 7.64 | 50 | −28 | −4 |
| | Right Parietal Operculum Cortex | 9.10 | 56 | −28 | 26 |
| | Right Supramarginal Gyrus, posterior division | 11.42 | 62 | −46 | 34 |
| | Right Angular Gyrus | 7.86 | 56 | −48 | 50 |
| 13,024 | Left Supramarginal Gyrus, anterior division | 7.12 | −64 | −30 | 22 |
| | Left Parietal Operculum Cortex | 7.34 | −60 | −30 | 22 |
| | Left Supramarginal Gyrus, posterior division | 10.69 | −58 | −50 | 36 |
| 12,512 | Left Frontal Pole | 10.54 | −30 | 52 | 28 |
| | Left Middle Frontal Gyrus | 7.24 | −36 | 36 | 32 |
| 7,824 | Right Frontal Pole | 9.05 | 32 | 52 | 24 |
| | Right Middle Frontal Gyrus | 3.60 | 36 | 34 | 36 |

| **Cluster Volume ($mm^3$)** | **Region** | ***t*** | ***x*** | ***y*** | ***z*** |
|---|---|---|---|---|---|
| 6,696 | Left Lateral Occipital Cortex, inferior division | 4.56 | −34 | −86 | −10 |
| | Left Occipital Pole | 6.96 | −20 | −98 | 6 |
| 4,736 | Right Postcentral Gyrus | 3.47 | 32 | −34 | 48 |
| | Right Superior Parietal Lobule | 8.15 | 24 | −46 | 64 |
| 624 | Right Frontal Pole | 5.51 | 26 | 58 | −8 |
| 608 | Right Temporal Pole | 4.13 | 44 | 6 | −36 |
| 496 | Left Frontal Pole | 4.52 | −32 | 52 | −12 |
| 288 | Left Superior Parietal Lobule | 3.79 | −20 | −52 | 64 |
| 280 | Left Middle Temporal Gyrus, posterior division | 2.65 | −54 | −32 | −8 |
| 136 | Left Middle Temporal Gyrus, anterior division | 3.46 | −48 | −2 | −32 |
| 104 | Right Occipital Pole | 2.67 | 14 | −102 | −10 |
| 80 | Left Caudate | 3.53 | −18 | −14 | 24 |
| 80 | Left Middle Frontal Gyrus | 3.41 | −42 | 20 | 52 |
| 72 | Right Pallidum | 3.09 | 22 | −8 | −2 |
| 64 | Left Precuneus Cortex | 2.91 | −12 | −68 | 40 |
| 48 | Left Postcentral Gyrus | 3.36 | −42 | −30 | 46 |
| 40 | Left Temporal Pole | 3.00 | −44 | 10 | −40 |
| 32 | Left Inferior Temporal Gyrus, anterior division | 2.55 | −44 | −2 | −42 |
| 32 | Left Thalamus | 3.71 | −4 | −24 | 14 |
| 24 | Right Inferior Temporal Gyrus, posterior division | 2.84 | 52 | −32 | −28 |
| 24 | Right Frontal Pole | 2.86 | 8 | 54 | 36 |
| 16 | Left Temporal Pole | 2.48 | −40 | 6 | −44 |
| 16 | Left Temporal Pole | 2.78 | −36 | 22 | −40 |
| 16 | Left Middle Temporal Gyrus, posterior division | 2.79 | −56 | −10 | −28 |
| 16 | Left Frontal Orbital Cortex | 2.45 | −20 | 24 | −16 |
| 16 | Right Hippocampus | 3.26 | 36 | −34 | −6 |
| 16 | Right Frontal Pole | 2.42 | 42 | 48 | 2 |
| 16 | Right Frontal Pole | 2.60 | 36 | 62 | 6 |
| 16 | Left Lateral Occipital Cortex, superior division | 2.70 | −36 | −64 | 60 |
| 8 | Left Brain-Stem | 2.37 | −12 | −34 | −44 |
| 8 | Right Inferior Temporal Gyrus, anterior division | 2.50 | 52 | −4 | −44 |
| 8 | Right Temporal Pole | 2.42 | 38 | 12 | −40 |
| 8 | Left Inferior Temporal Gyrus, anterior division | 2.33 | −44 | −8 | −38 |
| 8 | Left Temporal Pole | 2.97 | −22 | 16 | −38 |

| Cluster Volume ($mm^3$) | Region | $t$ | $x$ | $y$ | $z$ |
| --- | --- | --- | --- | --- | --- |
| 8 | Left Middle Temporal Gyrus, anterior division | 2.52 | −56 | −2 | −30 |
| 8 | Left Frontal Pole | 2.40 | −8 | 42 | −28 |
| 8 | Left Inferior Temporal Gyrus, posterior division | 2.58 | −46 | −36 | −26 |
| 8 | Left Amygdala | 2.35 | −24 | −10 | −12 |
| 8 | Right Insular Cortex | 2.36 | 44 | −4 | −6 |
| 8 | Left Thalamus | 2.40 | −22 | −34 | −2 |
| 8 | Left Middle Temporal Gyrus, temporooccipital part | 2.36 | −58 | −48 | 2 |
| 8 | Left Frontal Pole | 2.41 | −36 | 52 | 2 |
| 8 | Right Caudate | 2.86 | 14 | 14 | 4 |
| 8 | Left Thalamus | 2.49 | 0 | −22 | 10 |
| 8 | Right Precentral Gyrus | 2.77 | 56 | 6 | 26 |
| 8 | Left Superior Frontal Gyrus | 2.34 | −6 | 36 | 48 |
| 8 | Left Superior Parietal Lobule | 2.53 | −30 | −48 | 62 |

*Note.* Abbreviations—BST, bed nucleus of the stria terminalis.

**Table S6**

*Descriptive Statistics for Clusters and Local Extrema Showing Greater Activation for the Implicit Baseline Relative to the Uncertain-Threat Sustained Regressor (Whole-Brain FDR-Corrected, $q < 0.05$; 4-mm FWHM Smoothed Data)*

| Cluster Volume ($mm^3$) | Region | $t$ | $x$ | $y$ | $z$ |
| --- | --- | --- | --- | --- | --- |
| 403,944 | Right Frontal Pole | 9.92 | 36 | 36 | −14 |
| | Right Frontal Orbital Cortex | 7.78 | 26 | 32 | −18 |
| | Right Temporal Pole | 6.10 | 44 | 20 | −32 |
| | Left Frontal Orbital Cortex | 4.39 | −28 | 12 | −24 |
| | Left Temporal Pole | 5.64 | −32 | 8 | −28 |
| | Left Amygdala | 6.47 | −32 | 2 | −18 |
| | Right Amygdala | 6.07 | 24 | 2 | −20 |
| | Left Amygdala | 7.08 | −24 | 0 | −18 |
| | Right Planum Polare | 7.27 | 50 | 0 | −6 |
| | Left Temporal Fusiform Cortex, anterior division | 5.44 | −30 | −2 | −36 |
| | Left Amygdala | 5.87 | −30 | −2 | −16 |
| | Right Inferior Temporal Gyrus, anterior division | 2.54 | 44 | −2 | −44 |
| | Right Superior Temporal Gyrus, anterior division | 9.33 | 50 | −2 | −20 |
| | Left Middle Temporal Gyrus, anterior division | 8.96 | −62 | −4 | −16 |
| | Left Amygdala | 2.93 | −26 | −4 | −28 |
| | Left Amygdala | 4.95 | −26 | −4 | −12 |
| | Right Amygdala | 6.50 | 18 | −4 | −18 |
| | Right Temporal Fusiform Cortex, anterior division | 6.37 | 30 | −4 | −38 |
| | Right Middle Temporal Gyrus, anterior division | 10.52 | 58 | −6 | −16 |
| | Left Putamen | 5.47 | −26 | −8 | −8 |
| | Right Insular Cortex | 13.32 | 38 | −8 | 14 |
| | Left Postcentral Gyrus | 13.88 | −52 | −10 | 26 |
| | Left Insular Cortex | 14.17 | −36 | −10 | 12 |
| | Left Hippocampus | 8.13 | −16 | −10 | −20 |
| | Right Central Opercular Cortex | 9.14 | 44 | −10 | 16 |
| | Right Heschls Gyrus (includes H1 and H2) | 5.94 | 54 | −10 | 2 |
| | Left Precentral Gyrus | 14.10 | −54 | −12 | 48 |
| | Left Planum Polare | 5.89 | −48 | −12 | −2 |
| | Left Cingulate Gyrus, anterior division | 6.57 | −10 | −12 | 42 |

| **Cluster Volume ($mm^3$)** | **Region** | $t$ | $x$ | $y$ | $z$ |
|---|---|---|---|---|---|
| | Right Hippocampus | 12.94 | 20 | −12 | −24 |
| | Left Heschls Gyrus (includes H1 and H2) | 7.76 | −54 | −14 | 6 |
| | Left Central Opercular Cortex | 14.63 | −38 | −14 | 16 |
| | Right Middle Temporal Gyrus, posterior division | 5.38 | 66 | −14 | −20 |
| | Left Parahippocampal Gyrus, anterior division | 11.26 | −20 | −16 | −24 |
| | Right Inferior Temporal Gyrus, posterior division | 5.77 | 44 | −16 | −28 |
| | Left Planum Temporale | 10.25 | −62 | −18 | 8 |
| | Right Parahippocampal Gyrus, anterior division | 3.41 | 30 | −18 | −32 |
| | Right Superior Temporal Gyrus, posterior division | 7.79 | 68 | −18 | 4 |
| | Right Planum Temporale | 6.87 | 64 | −20 | 8 |
| | Left Brain-Stem | 4.46 | −12 | −22 | −30 |
| | Right Brain-Stem | 4.38 | 10 | −22 | −42 |
| | Right Thalamus | 7.11 | 16 | −26 | −4 |
| | Right Supramarginal Gyrus, anterior division | 6.18 | 60 | −26 | 46 |
| | Left Superior Temporal Gyrus, posterior division | 7.48 | −68 | −28 | 6 |
| | Right Temporal Fusiform Cortex, posterior division | 4.34 | 42 | −28 | −20 |
| | Left Supramarginal Gyrus, anterior division | 4.91 | −56 | −30 | 42 |
| | Left Thalamus | 8.38 | −16 | −32 | −4 |
| | Right Precentral Gyrus | 14.38 | 2 | −32 | 64 |
| | Right Parahippocampal Gyrus, posterior division | 14.28 | 26 | −32 | −18 |
| | Right Postcentral Gyrus | 15.04 | 2 | −36 | 62 |
| | Right Supramarginal Gyrus, posterior division | 5.05 | 44 | −36 | 40 |
| | Left Parietal Operculum Cortex | 8.02 | −42 | −38 | 16 |
| | Left Temporal Fusiform Cortex, posterior division | 14.80 | −30 | −38 | −14 |
| | Left Parahippocampal Gyrus, posterior division | 13.52 | −22 | −42 | −14 |
| | Right Cingulate Gyrus, posterior division | 15.29 | 10 | −42 | 2 |
| | Left Middle Temporal Gyrus, posterior division | 4.53 | −66 | −44 | −6 |
| | Left Inferior Temporal Gyrus, posterior division | 3.61 | −58 | −44 | −22 |
| | Left Cingulate Gyrus, posterior division | 14.09 | −8 | −44 | 4 |
| | Right Superior Parietal Lobule | 5.12 | 38 | −44 | 48 |
| | Left Superior Parietal Lobule | 6.94 | −34 | −52 | 54 |
| | Right Lingual Gyrus | 16.26 | 12 | −52 | 2 |
| | Left Middle Temporal Gyrus, temporooccipital part | 8.04 | −60 | −54 | −10 |
| | Left Angular Gyrus | 4.25 | −48 | −56 | 20 |

| Cluster Volume ($mm^3$) | Region | $t$ | $x$ | $y$ | $z$ |
|---|---|---|---|---|---|
| | Right Angular Gyrus | 8.70 | 48 | −56 | 20 |
| | Left Temporal Occipital Fusiform Cortex | 4.11 | −42 | −60 | −20 |
| | Left Lingual Gyrus | 16.28 | −12 | −60 | 4 |
| | Left Inferior Temporal Gyrus, temporooccipital part | 5.32 | −50 | −62 | −20 |
| | Right Precuneus Cortex | 22.03 | 8 | −62 | 18 |
| | Right Occipital Fusiform Gyrus | 6.60 | 24 | −66 | −12 |
| | Left Lateral Occipital Cortex, inferior division | 9.02 | −52 | −68 | −6 |
| | Left Precuneus Cortex | 19.69 | −6 | −68 | 20 |
| | Right Intracalcarine Cortex | 21.30 | 12 | −68 | 12 |
| | Left Lateral Occipital Cortex, superior division | 14.00 | −42 | −74 | 30 |
| | Left Occipital Fusiform Gyrus | 2.47 | −26 | −74 | −14 |
| | Right Lateral Occipital Cortex, superior division | 15.91 | 46 | −74 | 32 |
| | Right Supracalcarine Cortex | 17.32 | 2 | −76 | 16 |
| | Right Cuneal Cortex | 15.24 | 2 | −78 | 36 |
| | Left Intracalcarine Cortex | 19.75 | −14 | −80 | 6 |
| | Right Occipital Pole | 10.25 | 8 | −88 | 32 |
| | Left Occipital Pole | 10.14 | −2 | −96 | 16 |
| 43,408 | Left Frontal Pole | 8.45 | −4 | 70 | 8 |
| | Right Frontal Pole | 13.63 | 4 | 56 | −8 |
| | Right Frontal Medial Cortex | 12.83 | 6 | 50 | −10 |
| | Left Paracingulate Gyrus | 9.15 | −8 | 46 | −8 |
| | Right Paracingulate Gyrus | 10.23 | 0 | 42 | −12 |
| | Left Frontal Medial Cortex | 9.01 | −8 | 38 | −12 |
| | Left Cingulate Gyrus, anterior division | 6.99 | −2 | 38 | −2 |
| | Right Cingulate Gyrus, anterior division | 6.72 | 4 | 34 | 8 |
| | Left Subcallosal Cortex | 7.58 | −6 | 26 | −14 |
| | Left Caudate | 3.49 | −14 | 22 | −4 |
| | Right Caudate | 4.71 | 14 | 22 | 6 |
| | Right Frontal Orbital Cortex | 3.81 | 10 | 18 | −26 |
| | Right Subcallosal Cortex | 9.07 | 2 | 16 | −6 |
| 14,704 | Right Superior Frontal Gyrus | 14.28 | 26 | 30 | 50 |
| | Right Middle Frontal Gyrus | 12.33 | 26 | 18 | 46 |
| 11,160 | Left Frontal Pole | 2.77 | −4 | 50 | 46 |
| | Left Superior Frontal Gyrus | 9.39 | −24 | 24 | 50 |

| **Cluster Volume ($mm^3$)** | **Region** | ***t*** | ***x*** | ***y*** | ***z*** |
| --- | --- | --- | --- | --- | --- |
| | Left Middle Frontal Gyrus | 9.38 | −26 | 16 | 50 |
| 8,392 | Left Frontal Pole | 5.17 | −40 | 36 | 14 |
| | Left Inferior Frontal Gyrus, pars triangularis | 6.39 | −44 | 32 | 16 |
| | Left Middle Frontal Gyrus | 6.05 | −46 | 22 | 28 |
| | Left Precentral Gyrus | 4.51 | −42 | 6 | 28 |
| 5,216 | Right Middle Temporal Gyrus, posterior division | 5.19 | 62 | −38 | −14 |
| | Right Middle Temporal Gyrus, temporooccipital part | 6.61 | 60 | −56 | −10 |
| | Right Inferior Temporal Gyrus, temporooccipital part | 4.52 | 54 | −60 | −8 |
| 4,976 | Right Frontal Pole | 6.20 | 48 | 42 | 10 |
| | Right Middle Frontal Gyrus | 5.10 | 48 | 32 | 22 |
| 3,408 | Left Frontal Pole | 2.55 | −22 | 42 | −14 |
| | Left Frontal Orbital Cortex | 8.81 | −32 | 34 | −12 |
| 544 | Left Cingulate Gyrus, anterior division | 5.01 | −2 | −2 | 30 |
| | Right Cingulate Gyrus, anterior division | 5.32 | 4 | −4 | 30 |
| 272 | Left Juxtapositional Lobule Cortex (formerly Supplementary Motor Cortex) | 5.62 | −4 | 0 | 64 |
| 200 | Left Temporal Pole | 4.41 | −24 | 4 | −44 |
| 96 | Left Frontal Pole | 2.76 | −12 | 38 | −26 |
| 80 | Left Superior Frontal Gyrus | 3.74 | −6 | 50 | 36 |
| 72 | Left Middle Temporal Gyrus, posterior division | 2.80 | −68 | −30 | −20 |
| 64 | Left Brain-Stem | 3.15 | −2 | −20 | −32 |
| 64 | Right Brain-Stem | 2.80 | 2 | −28 | −30 |
| 64 | Left Inferior Temporal Gyrus, posterior division | 3.05 | −58 | −30 | −26 |
| 64 | Left Frontal Orbital Cortex | 2.83 | −16 | 16 | −16 |
| 56 | Right Postcentral Gyrus | 3.51 | 38 | −30 | 60 |
| 48 | Left Temporal Pole | 2.33 | −30 | 12 | −48 |
| 48 | Left Inferior Temporal Gyrus, posterior division | 2.82 | −44 | −20 | −34 |
| 48 | Left Frontal Pole | 2.89 | −14 | 52 | −20 |
| 32 | Right Inferior Temporal Gyrus, posterior division | 2.63 | 58 | −14 | −38 |
| 32 | Left Frontal Orbital Cortex | 2.81 | −14 | 18 | −26 |
| 32 | Left Subcallosal Cortex | 2.40 | −10 | 20 | −16 |
| 32 | Right Accumbens | 2.61 | 12 | 14 | −10 |
| 32 | Right Putamen | 2.40 | 32 | −10 | 4 |
| 24 | Right Parahippocampal Gyrus, anterior division | 2.25 | 16 | 0 | −28 |

| Cluster Volume ($mm^3$) | Region | $t$ | $x$ | $y$ | $z$ |
|---|---|---|---|---|---|
| 24 | Right Brain-Stem | 2.51 | 0 | −16 | −26 |
| 24 | Right Frontal Pole | 2.58 | 38 | 50 | −4 |
| 16 | Right Inferior Temporal Gyrus, anterior division | 2.42 | 44 | −2 | −48 |
| 16 | Right Temporal Fusiform Cortex, posterior division | 2.22 | 34 | −12 | −44 |
| 16 | Right Brain-Stem | 2.35 | 14 | −34 | −40 |
| 16 | Left Frontal Orbital Cortex | 2.21 | −22 | 14 | −18 |
| 16 | Left Putamen | 3.04 | −28 | −12 | 12 |
| 16 | Right Middle Frontal Gyrus | 2.51 | 42 | 26 | 34 |
| 16 | Left Superior Frontal Gyrus | 2.30 | −4 | 42 | 44 |
| 16 | Right Frontal Pole | 2.10 | 10 | 44 | 44 |
| 8 | Left Brain-Stem | 2.61 | −4 | −42 | −36 |
| 8 | Right Brain-Stem | 2.17 | 0 | −24 | −36 |
| 8 | Right Parahippocampal Gyrus, anterior division | 2.21 | 26 | −12 | −36 |
| 8 | Left Brain-Stem | 2.39 | −8 | −18 | −26 |
| 8 | Left Frontal Orbital Cortex | 2.43 | −14 | 30 | −22 |
| 8 | Left Frontal Pole | 2.25 | −20 | 50 | −20 |
| 8 | Left Inferior Temporal Gyrus, posterior division | 2.22 | −48 | −40 | −18 |
| 8 | Left Temporal Fusiform Cortex, posterior division | 2.13 | −40 | −38 | −18 |
| 8 | Left Frontal Pole | 2.39 | −12 | 58 | −18 |
| 8 | Right Putamen | 2.24 | 32 | −16 | −6 |
| 8 | Right Putamen | 2.12 | 28 | −12 | −6 |
| 8 | Left Pallidum | 2.19 | −22 | −6 | 0 |
| 8 | Right Lateral Occipital Cortex, inferior division | 2.15 | 38 | −76 | 4 |
| 8 | Right Pallidum | 2.36 | 20 | −6 | 4 |
| 8 | Left Middle Temporal Gyrus, temporooccipital part | 2.51 | −48 | −54 | 6 |
| 8 | Left Cingulate Gyrus, anterior division | 2.10 | −10 | 38 | 12 |
| 8 | Left Thalamus | 2.09 | −8 | −28 | 14 |
| 8 | Right Precentral Gyrus | 2.23 | 56 | 12 | 30 |
| 8 | Left Frontal Pole | 2.65 | −12 | 52 | 32 |
| 8 | Right Cingulate Gyrus, posterior division | 2.15 | 6 | −22 | 38 |
| 8 | Right Middle Frontal Gyrus | 2.20 | 42 | 18 | 42 |
| 8 | Right Postcentral Gyrus | 2.09 | 32 | −30 | 52 |

**Table S7**

*Descriptive Statistics for Clusters and Local Extrema Showing Greater Activation for the Uncertain-Safety Onset Regressor Relative to the Implicit Baseline (Whole-Brain FDR-Corrected, $q < 0.05$; 4-mm FWHM Smoothed Data)*

| Cluster Volume ($mm^3$) | Region | $t$ | $x$ | $y$ | $z$ |
| --- | --- | --- | --- | --- | --- |
| 182,840 | Right Inferior Temporal Gyrus, posterior division | 3.72 | 60 | −20 | −30 |
| | Right Hippocampus | 2.99 | 22 | −28 | −8 |
| | Right Supramarginal Gyrus, anterior division | 5.13 | 60 | −30 | 48 |
| | Right Thalamus | 4.46 | 18 | −32 | −4 |
| | Right Parahippocampal Gyrus, posterior division | 4.31 | 22 | −36 | −18 |
| | Left Supramarginal Gyrus, anterior division | 5.50 | −54 | −38 | 54 |
| | Right Brain-Stem | 4.22 | 10 | −38 | −18 |
| | Right Temporal Fusiform Cortex, posterior division | 5.05 | 34 | −38 | −26 |
| | Right Middle Temporal Gyrus, posterior division | 6.56 | 64 | −38 | −14 |
| | Right Supramarginal Gyrus, posterior division | 11.01 | 48 | −44 | 56 |
| | Left Supramarginal Gyrus, posterior division | 4.80 | −44 | −46 | 50 |
| | Right Middle Temporal Gyrus, temporooccipital part | 9.60 | 58 | −50 | −8 |
| | Left Middle Temporal Gyrus, temporooccipital part | 4.56 | −58 | −54 | −8 |
| | Left Angular Gyrus | 3.63 | −44 | −54 | 48 |
| | Left Temporal Occipital Fusiform Cortex | 4.80 | −32 | −54 | −18 |
| | Right Angular Gyrus | 9.60 | 42 | −54 | 56 |
| | Right Lingual Gyrus | 12.28 | 22 | −56 | −10 |
| | Right Inferior Temporal Gyrus, temporooccipital part | 13.53 | 48 | −56 | −20 |
| | Right Temporal Occipital Fusiform Cortex | 10.40 | 42 | −58 | −18 |
| | Left Inferior Temporal Gyrus, temporooccipital part | 7.88 | −50 | −60 | −20 |
| | Left Lingual Gyrus | 12.97 | −12 | −62 | −4 |
| | Right Occipital Fusiform Gyrus | 12.26 | 44 | −64 | −16 |
| | Left Occipital Fusiform Gyrus | 8.14 | −38 | −66 | −20 |
| | Right Intracalcarine Cortex | 15.47 | 12 | −68 | 10 |
| | Left Lateral Occipital Cortex, superior division | 7.15 | −26 | −72 | 50 |
| | Right Lateral Occipital Cortex, inferior division | 15.58 | 44 | −72 | −6 |
| | Right Supracalcarine Cortex | 12.64 | 2 | −74 | 18 |
| | Right Lateral Occipital Cortex, superior division | 10.11 | 30 | −74 | 48 |
| | Left Intracalcarine Cortex | 14.29 | −12 | −78 | 8 |

| **Cluster Volume ($mm^3$)** | **Region** | ***t*** | ***x*** | ***y*** | ***z*** |
| --- | --- | --- | --- | --- | --- |
| | Left Cuneal Cortex | 6.13 | −12 | −78 | 26 |
| | Right Precuneus Cortex | 7.04 | 0 | −78 | 50 |
| | Right Cuneal Cortex | 14.49 | 2 | −78 | 28 |
| | Left Lateral Occipital Cortex, inferior division | 11.58 | −44 | −82 | 4 |
| | Right Occipital Pole | 10.68 | 6 | −88 | 32 |
| | Left Occipital Pole | 10.56 | −6 | −90 | 34 |
| 23,040 | Right Frontal Pole | 7.40 | 50 | 42 | 16 |
| | Right Frontal Orbital Cortex | 3.53 | 28 | 32 | −12 |
| | Right Superior Frontal Gyrus | 3.23 | 20 | 24 | 50 |
| | Right Middle Frontal Gyrus | 7.37 | 30 | 16 | 60 |
| | Right Precentral Gyrus | 6.65 | 50 | 10 | 24 |
| 2,280 | Right Postcentral Gyrus | 4.22 | 56 | −6 | 26 |
| | Right Precentral Gyrus | 4.59 | 46 | −12 | 38 |
| 2,184 | Left Precentral Gyrus | 5.03 | −50 | −10 | 30 |
| | Left Postcentral Gyrus | 3.88 | −40 | −18 | 38 |
| 2,024 | Right Temporal Pole | 3.47 | 36 | 12 | −24 |
| | Right Planum Polare | 4.98 | 46 | 6 | −12 |
| | Right Insular Cortex | 5.09 | 42 | 2 | −12 |
| | Right Amygdala | 5.19 | 18 | 0 | −18 |
| | Right Amygdala | 4.81 | 30 | −6 | −22 |
| | Right Amygdala | 5.31 | 22 | −12 | −14 |
| 1,032 | Left Middle Frontal Gyrus | 4.25 | −46 | 22 | 46 |
| 912 | Left Frontal Pole | 4.06 | −48 | 42 | 12 |
| 840 | Right Brain-Stem | 6.56 | 0 | −44 | −52 |
| | Left Brain-Stem | 3.06 | −6 | −48 | −56 |
| 704 | Left Frontal Medial Cortex | 3.35 | −4 | 48 | −28 |
| | Right Frontal Medial Cortex | 5.93 | 4 | 38 | −28 |
| 672 | Left Putamen | 5.40 | −28 | 0 | 10 |
| 624 | Left Frontal Pole | 4.50 | −46 | 50 | −12 |
| 512 | Left Planum Polare | 5.90 | −46 | −4 | −6 |
| 440 | Left Frontal Pole | 3.56 | −42 | 42 | −16 |
| 416 | Right Putamen | 5.30 | 32 | −16 | 0 |
| 376 | Left Hippocampus | 4.38 | −24 | −10 | −20 |
| | Left Amygdala | 3.98 | −22 | −10 | −16 |

| **Cluster Volume ($mm^3$)** | **Region** | $t$ | $x$ | $y$ | $z$ |
| --- | --- | --- | --- | --- | --- |
| 312 | Right Central Opercular Cortex | 3.58 | 44 | −10 | 16 |
| 280 | Right Brain-Stem | 5.55 | 0 | −38 | −26 |
| 168 | Left Temporal Pole | 3.87 | −36 | 6 | −22 |
| 152 | Left Central Opercular Cortex | 3.94 | −46 | −10 | 16 |
| 144 | Right Putamen | 3.09 | 32 | −4 | 6 |
| 128 | Left Hippocampus | 4.19 | −20 | −30 | −10 |
| | Left Parahippocampal Gyrus, posterior division | 3.06 | −16 | −30 | −10 |
| 120 | Left Caudate | 5.03 | −16 | −4 | 24 |
| 112 | Left Angular Gyrus | 3.30 | −50 | −56 | 36 |
| 104 | Left Frontal Pole | 4.51 | −30 | 50 | 2 |
| 80 | Right Inferior Temporal Gyrus, posterior division | 3.34 | 52 | −20 | −32 |
| 80 | Right Putamen | 3.98 | 28 | 12 | 0 |
| 80 | Right Precentral Gyrus | 3.09 | 20 | −26 | 58 |
| | Right Postcentral Gyrus | 2.72 | 24 | −32 | 60 |
| 72 | Right Temporal Fusiform Cortex, posterior division | 3.00 | 36 | −22 | −22 |
| 64 | Right Inferior Temporal Gyrus, posterior division | 3.31 | 48 | −26 | −26 |
| 64 | Left Frontal Pole | 3.08 | −40 | 38 | 10 |
| 56 | Left Amygdala | 3.50 | −22 | 2 | −20 |
| 56 | Left Middle Frontal Gyrus | 3.47 | −36 | 18 | 56 |
| 48 | Right Hippocampus | 3.26 | 12 | −10 | −20 |
| 32 | Left Inferior Temporal Gyrus, posterior division | 3.31 | −62 | −38 | −20 |
| 32 | Left Putamen | 2.77 | −32 | −16 | 2 |
| 32 | Left Central Opercular Cortex | 2.56 | −34 | 8 | 14 |
| 24 | Left Temporal Pole | 3.05 | −28 | 6 | −26 |
| 24 | Left Hippocampus | 3.44 | −12 | −12 | −18 |
| 24 | Left Subcallosal Cortex | 3.01 | −4 | 14 | −18 |
| 24 | Right Brain-Stem | 2.75 | 0 | −34 | −12 |
| 24 | Left Putamen | 3.74 | −32 | −16 | −8 |
| 24 | Left Insular Cortex | 2.74 | −40 | −8 | 6 |
| 24 | Right Insular Cortex | 2.71 | 38 | −6 | 6 |
| 24 | Right Caudate | 3.80 | 18 | 8 | 20 |
| 24 | Right Cingulate Gyrus, posterior division | 2.69 | 2 | −34 | 36 |
| 24 | Right Middle Frontal Gyrus | 3.27 | 38 | 18 | 38 |
| 24 | Right Frontal Pole | 2.67 | 12 | 44 | 46 |

| **Cluster Volume ($mm^3$)** | **Region** | $t$ | $x$ | $y$ | $z$ |
|---|---|---|---|---|---|
| 16 | Right Brain-Stem | 2.63 | 0 | −32 | −60 |
| 16 | Right Inferior Temporal Gyrus, anterior division | 2.64 | 56 | −4 | −38 |
| 16 | Right Inferior Temporal Gyrus, posterior division | 2.56 | 60 | −18 | −34 |
| 16 | Left Temporal Pole | 2.99 | −24 | 18 | −34 |
| 16 | Left Frontal Orbital Cortex | 2.58 | −22 | 16 | −28 |
| 16 | Right Inferior Temporal Gyrus, temporooccipital part | 2.90 | 60 | −40 | −24 |
| 16 | Left Temporal Occipital Fusiform Cortex | 2.86 | −28 | −46 | −20 |
| 16 | Right Inferior Temporal Gyrus, posterior division | 2.64 | 44 | −24 | −20 |
| 16 | Left Temporal Pole | 2.64 | −42 | 12 | −20 |
| 16 | Right Hippocampus | 2.54 | 22 | −24 | −12 |
| 16 | Left Pallidum | 2.62 | −18 | −10 | −6 |
| 16 | Right Putamen | 2.61 | 28 | 2 | −2 |
| 16 | Right Frontal Pole | 2.95 | 18 | 62 | 12 |
| 16 | Left Caudate | 3.05 | −18 | 8 | 16 |
| 16 | Right Caudate | 3.04 | 16 | 16 | 18 |
| 8 | Right Inferior Temporal Gyrus, anterior division | 2.73 | 38 | −6 | −48 |
| 8 | Right Temporal Fusiform Cortex, anterior division | 2.43 | 32 | 2 | −48 |
| 8 | Right Temporal Pole | 2.77 | 28 | 8 | −46 |
| 8 | Right Middle Temporal Gyrus, posterior division | 2.43 | 58 | −10 | −30 |
| 8 | Right Inferior Temporal Gyrus, temporooccipital part | 2.73 | 58 | −42 | −26 |
| 8 | Left Middle Temporal Gyrus, posterior division | 2.62 | −60 | −32 | −18 |
| 8 | Right Hippocampus | 2.46 | 18 | −16 | −18 |
| 8 | Left Amygdala | 2.80 | −12 | −6 | −18 |
| 8 | Left Frontal Pole | 2.50 | −22 | 38 | −16 |
| 8 | Right Frontal Pole | 3.02 | 8 | 62 | −16 |
| 8 | Left Frontal Pole | 2.69 | −26 | 40 | −12 |
| 8 | Left Hippocampus | 2.54 | −26 | −22 | −10 |
| 8 | Right Frontal Pole | 2.53 | 28 | 58 | −2 |
| 8 | Right Thalamus | 2.52 | 18 | −28 | 2 |
| 8 | Left Frontal Pole | 2.54 | −44 | 50 | 6 |
| 8 | Left Putamen | 2.68 | −28 | −18 | 10 |
| 8 | Right Thalamus | 2.45 | 20 | −22 | 12 |
| 8 | Left Caudate | 2.53 | −18 | 18 | 12 |
| 8 | Left Frontal Pole | 2.84 | −32 | 42 | 18 |

| **Cluster Volume ($mm^3$)** | **Region** | ***t*** | ***x*** | ***y*** | ***z*** |
| :---: | :--- | :---: | :---: | :---: | :---: |
| 8 | Right Precuneus Cortex | 2.81 | 10 | −70 | 42 |
| 8 | Right Postcentral Gyrus | 2.46 | 4 | −38 | 56 |
| 8 | Left Superior Frontal Gyrus | 2.45 | −16 | 16 | 56 |

**Table S8**

*Descriptive Statistics for Clusters and Local Extrema Showing Greater Activation for the Implicit Baseline Relative to the Uncertain-Safety Onset Regressor (Whole-Brain FDR-Corrected, $q < 0.05$; 4-mm FWHM Smoothed Data)*

| Cluster Volume ($mm^3$) | Region | $t$ | $x$ | $y$ | $z$ |
| --- | --- | --- | --- | --- | --- |
| 468,688 | Right Frontal Pole | 8.27 | 0 | 60 | −10 |
| | Left Frontal Pole | 7.86 | −2 | 56 | 10 |
| | Right Frontal Medial Cortex | 7.39 | 0 | 52 | −10 |
| | Left Frontal Medial Cortex | 5.98 | −4 | 38 | −14 |
| | Left Subcallosal Cortex | 5.95 | −4 | 28 | −14 |
| | Right Subcallosal Cortex | 4.96 | 4 | 28 | −20 |
| | Left Inferior Frontal Gyrus, pars triangularis | 5.56 | −56 | 26 | 12 |
| | Left Insular Cortex | 19.35 | −32 | 26 | 4 |
| | Left Frontal Orbital Cortex | 14.99 | −30 | 24 | −6 |
| | Right Inferior Frontal Gyrus, pars triangularis | 4.67 | 58 | 24 | 16 |
| | Left Inferior Frontal Gyrus, pars opercularis | 8.64 | −50 | 18 | −2 |
| | Left Frontal Operculum Cortex | 14.52 | −34 | 18 | 8 |
| | Left Accumbens | 9.44 | −10 | 18 | −4 |
| | Right Paracingulate Gyrus | 12.72 | 4 | 14 | 46 |
| | Right Cingulate Gyrus, anterior division | 14.25 | 10 | 14 | 36 |
| | Right Putamen | 8.98 | 16 | 14 | −8 |
| | Right Middle Frontal Gyrus | 7.40 | 34 | 14 | 28 |
| | Right Frontal Operculum Cortex | 12.19 | 40 | 14 | 6 |
| | Left Putamen | 11.45 | −14 | 12 | −10 |
| | Right Frontal Orbital Cortex | 6.54 | 22 | 12 | −20 |
| | Left Temporal Pole | 8.07 | −48 | 10 | −24 |
| | Left Cingulate Gyrus, anterior division | 12.64 | −8 | 10 | 38 |
| | Right Accumbens | 14.68 | 6 | 10 | −4 |
| | Right Temporal Pole | 7.83 | 50 | 10 | −22 |
| | Left Paracingulate Gyrus | 12.69 | −4 | 8 | 44 |
| | Left Caudate | 14.60 | −6 | 6 | −2 |
| | Right Juxtapositional Lobule Cortex (formerly Supplementary Motor Cortex) | 19.00 | 8 | 6 | 54 |

| Cluster Volume ($mm^3$) | Region | $t$ | $x$ | $y$ | $z$ |
|---|---|---|---|---|---|
| | Left Juxtapositional Lobule Cortex (formerly Supplementary Motor Cortex) | 17.97 | −6 | 4 | 56 |
| | Right Pallidum | 4.09 | 16 | 4 | 0 |
| | Right Insular Cortex | 6.20 | 38 | 4 | 6 |
| | Right Caudate | 10.45 | 10 | 2 | 10 |
| | Left Middle Temporal Gyrus, anterior division | 11.08 | −54 | 0 | −18 |
| | Right Parahippocampal Gyrus, anterior division | 4.09 | 26 | 0 | −32 |
| | Right Inferior Temporal Gyrus, anterior division | 2.91 | 50 | 0 | −42 |
| | Right Superior Temporal Gyrus, anterior division | 8.85 | 52 | 0 | −18 |
| | Left Inferior Temporal Gyrus, anterior division | 4.40 | −48 | −2 | −40 |
| | Left Middle Frontal Gyrus | 14.81 | −38 | −2 | 58 |
| | Left Pallidum | 6.61 | −18 | −2 | 0 |
| | Right Superior Frontal Gyrus | 10.53 | 12 | −2 | 70 |
| | Right Amygdala | 3.95 | 24 | −2 | −30 |
| | Right Precentral Gyrus | 15.21 | 40 | −2 | 48 |
| | Left Superior Temporal Gyrus, anterior division | 13.45 | −56 | −6 | −10 |
| | Left Temporal Fusiform Cortex, anterior division | 4.08 | −32 | −6 | −44 |
| | Left Superior Frontal Gyrus | 12.11 | −12 | −6 | 66 |
| | Right Hippocampus | 2.54 | 28 | −8 | −28 |
| | Right Temporal Fusiform Cortex, anterior division | 2.59 | 34 | −8 | −44 |
| | Left Amygdala | 4.05 | −28 | −10 | −12 |
| | Right Planum Polare | 3.54 | 44 | −10 | −10 |
| | Right Planum Temporale | 4.34 | 66 | −10 | 6 |
| | Left Temporal Fusiform Cortex, posterior division | 4.18 | −38 | −14 | −32 |
| | Left Parahippocampal Gyrus, anterior division | 4.36 | −26 | −14 | −36 |
| | Right Thalamus | 11.84 | 6 | −14 | 12 |
| | Right Middle Temporal Gyrus, posterior division | 8.22 | 50 | −16 | −12 |
| | Left Precentral Gyrus | 16.95 | −40 | −18 | 54 |
| | Left Thalamus | 13.73 | −4 | −18 | 12 |
| | Right Central Opercular Cortex | 8.44 | 56 | −18 | 14 |
| | Left Central Opercular Cortex | 11.36 | −54 | −20 | 18 |
| | Left Planum Polare | 3.79 | −40 | −20 | −2 |
| | Right Parietal Operculum Cortex | 8.60 | 52 | −20 | 14 |
| | Right Heschls Gyrus (includes H1 and H2) | 6.60 | 38 | −22 | 4 |

| **Cluster Volume ($mm^3$)** | **Region** | ***t*** | ***x*** | ***y*** | ***z*** |
| --- | --- | --- | --- | --- | --- |
| | Right Postcentral Gyrus | 9.50 | 48 | −22 | 42 |
| | Left Inferior Temporal Gyrus, posterior division | 3.33 | −44 | −24 | −26 |
| | Right Cingulate Gyrus, posterior division | 5.96 | 6 | −24 | 28 |
| | Right Superior Temporal Gyrus, posterior division | 5.36 | 54 | −24 | −2 |
| | Left Middle Temporal Gyrus, posterior division | 4.51 | −70 | −26 | −4 |
| | Left Postcentral Gyrus | 15.94 | −36 | −28 | 52 |
| | Left Parahippocampal Gyrus, posterior division | 5.33 | −16 | −28 | −20 |
| | Left Supramarginal Gyrus, anterior division | 4.54 | −66 | −30 | 28 |
| | Left Superior Temporal Gyrus, posterior division | 6.92 | −62 | −30 | 2 |
| | Left Brain-Stem | 15.16 | −6 | −30 | −4 |
| | Right Brain-Stem | 15.27 | 6 | −30 | −4 |
| | Left Parietal Operculum Cortex | 6.86 | −50 | −32 | 20 |
| | Left Hippocampus | 5.40 | −28 | −36 | −6 |
| | Right Superior Parietal Lobule | 7.17 | 32 | −38 | 50 |
| | Right Middle Temporal Gyrus, temporooccipital part | 5.57 | 60 | −38 | 2 |
| | Left Planum Temporale | 3.73 | −60 | −40 | 18 |
| | Right Supramarginal Gyrus, posterior division | 5.93 | 58 | −40 | 14 |
| | Left Superior Parietal Lobule | 8.73 | −34 | −42 | 60 |
| | Left Supramarginal Gyrus, posterior division | 7.74 | −60 | −46 | 10 |
| | Left Cingulate Gyrus, posterior division | 7.56 | −10 | −46 | 34 |
| | Left Precuneus Cortex | 7.86 | −4 | −48 | 42 |
| | Right Angular Gyrus | 5.66 | 58 | −48 | 16 |
| | Left Angular Gyrus | 8.47 | −62 | −52 | 16 |
| | Right Precuneus Cortex | 6.49 | 18 | −54 | 20 |
| | Left Lateral Occipital Cortex, superior division | 7.65 | −60 | −62 | 20 |
| | Right Lateral Occipital Cortex, superior division | 3.76 | 16 | −62 | 56 |
| | Right Occipital Fusiform Gyrus | 12.20 | 26 | −78 | −8 |
| | Left Occipital Fusiform Gyrus | 18.25 | −18 | −86 | −12 |
| | Right Occipital Pole | 9.73 | 22 | −96 | 14 |
| | Left Occipital Pole | 9.61 | −18 | −98 | 8 |
| 2,200 | Right Hippocampus | 5.90 | 32 | −32 | −8 |
| 392 | Left Frontal Pole | 3.70 | −14 | 42 | −24 |
| | Left Frontal Medial Cortex | 3.25 | −8 | 36 | −24 |
| 312 | Left Temporal Fusiform Cortex, posterior division | 3.68 | −40 | −42 | −20 |

| **Cluster Volume ($mm^3$)** | **Region** | $t$ | $x$ | $y$ | $z$ |
|---|---|---|---|---|---|
| | Left Temporal Occipital Fusiform Cortex | 2.95 | −30 | −44 | −16 |
| 192 | Right Frontal Pole | 2.41 | 32 | 38 | 32 |
| | Right Middle Frontal Gyrus | 3.33 | 30 | 32 | 34 |
| 120 | Right Lateral Occipital Cortex, superior division | 3.65 | 22 | −66 | 68 |
| 80 | Left Inferior Temporal Gyrus, posterior division | 2.82 | −50 | −32 | −26 |
| 72 | Left Amygdala | 2.83 | −24 | −2 | −26 |
| 72 | Left Inferior Temporal Gyrus, posterior division | 3.15 | −60 | −26 | −24 |
| 64 | Right Parahippocampal Gyrus, anterior division | 2.37 | 28 | −10 | −36 |
| 64 | Right Frontal Pole | 2.48 | 32 | 52 | 20 |
| 56 | Right Temporal Fusiform Cortex, posterior division | 2.90 | 40 | −14 | −38 |
| 40 | Right Brain-Stem | 2.30 | 4 | −40 | −58 |
| 32 | Left Middle Temporal Gyrus, posterior division | 2.97 | −70 | −24 | −16 |
| 32 | Right Pallidum | 2.57 | 24 | −6 | 0 |
| 32 | Left Frontal Pole | 2.73 | −22 | 62 | 4 |
| 32 | Right Frontal Pole | 2.97 | 18 | 62 | 20 |
| 32 | Left Superior Frontal Gyrus | 2.26 | −12 | 38 | 54 |
| 24 | Right Parahippocampal Gyrus, posterior division | 2.56 | 18 | −28 | −20 |
| 24 | Right Frontal Pole | 2.38 | 28 | 64 | −12 |
| 24 | Right Pallidum | 3.73 | 18 | −8 | −6 |
| 24 | Right Frontal Pole | 2.75 | 26 | 48 | 18 |
| 16 | Right Temporal Fusiform Cortex, posterior division | 2.36 | 38 | −8 | −32 |
| 16 | Left Brain-Stem | 2.45 | −12 | −14 | −30 |
| 16 | Right Middle Temporal Gyrus, anterior division | 2.33 | 52 | −2 | −30 |
| 16 | Right Parahippocampal Gyrus, anterior division | 2.55 | 24 | −22 | −28 |
| 16 | Right Middle Temporal Gyrus, anterior division | 2.40 | 60 | 4 | −28 |
| 16 | Left Temporal Occipital Fusiform Cortex | 2.64 | −42 | −50 | −20 |
| 16 | Left Frontal Orbital Cortex | 2.39 | −38 | 30 | −18 |
| 16 | Left Frontal Orbital Cortex | 2.66 | −30 | 34 | −20 |
| 16 | Left Middle Frontal Gyrus | 2.23 | −28 | 28 | 32 |
| 16 | Right Frontal Pole | 2.57 | 14 | 50 | 36 |
| 16 | Right Supramarginal Gyrus, anterior division | 2.34 | 60 | −30 | 36 |
| 16 | Left Lateral Occipital Cortex, superior division | 2.20 | −56 | −64 | 38 |
| 16 | Right Precuneus Cortex | 2.49 | 10 | −62 | 46 |
| 16 | Right Lateral Occipital Cortex, superior division | 2.59 | 14 | −66 | 52 |

| Cluster Volume ($mm^3$) | Region | $t$ | $x$ | $y$ | $z$ |
|---|---|---|---|---|---|
| 16 | Left Superior Frontal Gyrus | 2.18 | −20 | 26 | 56 |
| 16 | Left Postcentral Gyrus | 2.26 | −14 | −44 | 60 |
| 8 | Left Brain-Stem | 2.29 | −2 | −46 | −68 |
| 8 | Right Temporal Pole | 2.71 | 30 | 16 | −46 |
| 8 | Right Inferior Temporal Gyrus, anterior division | 2.20 | 46 | −8 | −44 |
| 8 | Left Temporal Pole | 2.12 | −34 | 20 | −42 |
| 8 | Right Temporal Pole | 2.19 | 44 | 16 | −40 |
| 8 | Right Temporal Pole | 2.35 | 38 | 20 | −38 |
| 8 | Left Inferior Temporal Gyrus, posterior division | 2.14 | −44 | −18 | −32 |
| 8 | Left Inferior Temporal Gyrus, posterior division | 2.48 | −60 | −36 | −28 |
| 8 | Left Inferior Temporal Gyrus, posterior division | 3.16 | −56 | −24 | −20 |
| 8 | Left Frontal Pole | 2.14 | −18 | 42 | −18 |
| 8 | Right Temporal Occipital Fusiform Cortex | 2.26 | 30 | −42 | −16 |
| 8 | Right Temporal Fusiform Cortex, posterior division | 2.18 | 34 | −38 | −14 |
| 8 | Left Insular Cortex | 2.15 | −38 | −4 | −12 |
| 8 | Left Middle Temporal Gyrus, posterior division | 2.33 | −70 | −30 | −10 |
| 8 | Right Thalamus | 3.30 | 22 | −30 | 0 |
| 8 | Right Cingulate Gyrus, posterior division | 2.74 | 8 | −44 | 10 |
| 8 | Left Putamen | 2.15 | −24 | −8 | 10 |
| 8 | Right Frontal Pole | 2.25 | 32 | 44 | 22 |
| 8 | Right Frontal Pole | 2.33 | 6 | 62 | 30 |
| 8 | Right Frontal Pole | 2.33 | 18 | 46 | 32 |
| 8 | Right Frontal Pole | 2.20 | 20 | 54 | 34 |
| 8 | Right Precuneus Cortex | 2.27 | 8 | −62 | 50 |

**Table S9**

*Descriptive Statistics for Clusters and Local Extrema Showing Greater Activation for the Uncertain-Safety Sustained Regressor Relative to the Implicit Baseline (Whole-Brain FDR-Corrected, $q < 0.05$; 4-mm FWHM Smoothed Data)*

| Cluster Volume ($mm^3$) | Region | $t$ | $x$ | $y$ | $z$ |
|---|---|---|---|---|---|
| 30,848 | Right Temporal Occipital Fusiform Cortex | 7.90 | 38 | −50 | −18 |
| | Right Inferior Temporal Gyrus, temporooccipital part | 5.80 | 50 | −56 | −18 |
| | Right Occipital Fusiform Gyrus | 14.24 | 24 | −88 | −10 |
| | Right Lateral Occipital Cortex, inferior division | 11.37 | 36 | −88 | −8 |
| | Right Occipital Pole | 14.25 | 30 | −94 | 4 |
| 14,952 | Left Lateral Occipital Cortex, inferior division | 8.58 | −34 | −86 | −12 |
| | Left Occipital Fusiform Gyrus | 11.77 | −20 | −86 | −10 |
| | Left Occipital Pole | 12.76 | −16 | −92 | −10 |
| 10,464 | Left Frontal Pole | 3.10 | −10 | 40 | 52 |
| | Right Superior Frontal Gyrus | 5.15 | 4 | 22 | 60 |
| | Left Cingulate Gyrus, anterior division | 5.05 | −6 | 20 | 34 |
| | Left Superior Frontal Gyrus | 6.31 | −10 | 14 | 68 |
| | Left Paracingulate Gyrus | 4.38 | −4 | 12 | 48 |
| | Right Paracingulate Gyrus | 4.33 | 2 | 8 | 46 |
| | Right Juxtapositional Lobule Cortex (formerly Supplementary Motor Cortex) | 5.67 | 8 | 4 | 54 |
| | Right Cingulate Gyrus, anterior division | 5.53 | 4 | −2 | 44 |
| | Left Juxtapositional Lobule Cortex (formerly Supplementary Motor Cortex) | 3.78 | −8 | −6 | 52 |
| 9,136 | Left Frontal Pole | 4.76 | −50 | 46 | −12 |
| | Left Inferior Frontal Gyrus, pars triangularis | 4.61 | −56 | 32 | 6 |
| | Left Frontal Orbital Cortex | 4.72 | −40 | 26 | −2 |
| | Left Insular Cortex | 6.60 | −32 | 26 | 4 |
| | Left Inferior Frontal Gyrus, pars opercularis | 3.83 | −52 | 22 | 18 |
| | Left Frontal Operculum Cortex | 6.46 | −40 | 20 | 4 |
| | Left Temporal Pole | 2.96 | −54 | 8 | −8 |
| 7,704 | Right Middle Frontal Gyrus | 4.18 | 44 | 20 | 26 |
| | Right Inferior Frontal Gyrus, pars opercularis | 5.77 | 42 | 12 | 28 |
| | Right Precentral Gyrus | 7.03 | 40 | −2 | 46 |

| **Cluster Volume ($mm^3$)** | **Region** | $t$ | $x$ | $y$ | $z$ |
| --- | --- | --- | --- | --- | --- |
| | Right Superior Frontal Gyrus | 3.49 | 18 | −6 | 74 |
| 4,952 | Right Frontal Pole | 3.39 | 54 | 40 | −6 |
| | Right Inferior Frontal Gyrus, pars triangularis | 4.74 | 54 | 24 | 6 |
| | Right Frontal Operculum Cortex | 5.90 | 48 | 20 | 2 |
| | Right Inferior Frontal Gyrus, pars opercularis | 4.13 | 58 | 20 | 16 |
| 3,744 | Right Insular Cortex | 4.91 | 42 | −14 | 12 |
| | Right Heschls Gyrus (includes H1 and H2) | 3.79 | 54 | −14 | 6 |
| | Right Central Opercular Cortex | 5.75 | 54 | −18 | 14 |
| | Right Parietal Operculum Cortex | 6.02 | 48 | −20 | 14 |
| | Right Supramarginal Gyrus, anterior division | 4.63 | 62 | −24 | 22 |
| 2,296 | Left Supramarginal Gyrus, posterior division | 4.67 | −56 | −46 | 52 |
| | Left Lateral Occipital Cortex, superior division | 4.56 | −40 | −66 | 56 |
| 2,088 | Right Precentral Gyrus | 5.44 | 60 | 8 | 6 |
| | Right Insular Cortex | 3.52 | 38 | 2 | 4 |
| | Right Central Opercular Cortex | 6.72 | 56 | 2 | 6 |
| 1,744 | Left Inferior Frontal Gyrus, pars opercularis | 4.01 | −56 | 18 | 28 |
| | Left Middle Frontal Gyrus | 4.62 | −40 | 18 | 54 |
| 1,680 | Left Precentral Gyrus | 3.95 | −56 | 2 | 6 |
| | Left Planum Polare | 4.08 | −58 | −2 | 2 |
| | Left Superior Temporal Gyrus, anterior division | 3.97 | −60 | −4 | −2 |
| | Left Central Opercular Cortex | 4.85 | −50 | −6 | 6 |
| | Left Insular Cortex | 4.32 | −42 | −6 | −4 |
| 1,224 | Left Cingulate Gyrus, posterior division | 5.13 | −2 | −24 | 28 |
| | Right Cingulate Gyrus, posterior division | 5.42 | 4 | −24 | 28 |
| 520 | Right Postcentral Gyrus | 5.02 | 44 | −26 | 48 |
| 408 | Right Insular Cortex | 4.68 | 40 | 0 | −6 |
| 368 | Left Frontal Pole | 4.27 | −34 | 54 | 22 |
| 368 | Right Frontal Pole | 3.26 | 14 | 38 | 52 |
| | Right Superior Frontal Gyrus | 3.67 | 6 | 34 | 56 |
| 264 | Right Precentral Gyrus | 4.28 | 12 | −26 | 48 |
| 248 | Right Lateral Occipital Cortex, superior division | 3.98 | 42 | −60 | 56 |
| 232 | Left Insular Cortex | 4.35 | −38 | 6 | −10 |
| 192 | Right Supramarginal Gyrus, posterior division | 3.57 | 66 | −42 | 34 |
| 176 | Right Putamen | 3.77 | 32 | −6 | −4 |

| Cluster Volume ($mm^3$) | Region | $t$ | $x$ | $y$ | $z$ |
|---|---|---|---|---|---|
| 168 | Right Superior Parietal Lobule | 3.60 | 32 | −56 | 46 |
| | Right Lateral Occipital Cortex, superior division | 3.22 | 38 | −60 | 48 |
| 160 | Right Middle Frontal Gyrus | 3.91 | 50 | 18 | 46 |
| 144 | Right Brain-Stem | 5.51 | 8 | −30 | −4 |
| 112 | Right Angular Gyrus | 3.25 | 54 | −50 | 54 |
| 88 | Left Thalamus | 3.61 | −4 | −18 | 0 |
| 80 | Right Thalamus | 3.63 | 6 | −12 | 6 |
| 80 | Left Cingulate Gyrus, anterior division | 4.05 | −2 | 14 | 24 |
| 80 | Left Middle Frontal Gyrus | 3.33 | −46 | 30 | 22 |
| 72 | Left Frontal Pole | 4.22 | −8 | 42 | −28 |
| 64 | Right Lateral Occipital Cortex, superior division | 3.68 | 32 | −72 | 22 |
| 56 | Left Temporal Occipital Fusiform Cortex | 4.13 | −42 | −48 | −20 |
| 56 | Left Frontal Pole | 3.30 | −46 | 50 | 8 |
| 56 | Left Thalamus | 3.94 | −8 | −14 | 16 |
| 56 | Left Frontal Pole | 3.07 | −42 | 48 | 24 |
| 48 | Right Frontal Orbital Cortex | 3.55 | 28 | 20 | −12 |
| 48 | Left Middle Temporal Gyrus, posterior division | 3.15 | −60 | −38 | −2 |
| 48 | Right Cingulate Gyrus, anterior division | 4.09 | 6 | 8 | 26 |
| 48 | Left Frontal Pole | 3.47 | −24 | 60 | 26 |
| 40 | Left Frontal Pole | 3.49 | −34 | 64 | −4 |
| 40 | Left Frontal Pole | 3.07 | −12 | 58 | 28 |
| 40 | Left Frontal Pole | 3.27 | −14 | 54 | 40 |
| 40 | Left Superior Frontal Gyrus | 3.61 | −12 | −8 | 66 |
| 32 | Right Inferior Temporal Gyrus, posterior division | 3.16 | 60 | −36 | −22 |
| 32 | Left Frontal Orbital Cortex | 3.46 | −36 | 22 | −18 |
| 32 | Left Thalamus | 3.31 | −6 | −12 | 4 |
| 32 | Right Frontal Pole | 2.95 | 16 | 50 | 32 |
| 24 | Right Brain-Stem | 3.63 | 0 | −30 | −34 |
| 24 | Left Temporal Pole | 3.54 | −50 | 14 | −20 |
| 24 | Left Planum Polare | 3.14 | −42 | −18 | −6 |
| 24 | Left Frontal Pole | 3.17 | −40 | 40 | 4 |
| 24 | Right Frontal Pole | 2.97 | 42 | 46 | 2 |
| 24 | Left Frontal Pole | 2.81 | −32 | 60 | 4 |
| 24 | Left Postcentral Gyrus | 3.10 | −66 | −22 | 26 |

| **Cluster Volume ($mm^3$)** | **Region** | $t$ | $x$ | $y$ | $z$ |
|---|---|---|---|---|---|
| 24 | Left Middle Frontal Gyrus | 2.99 | −42 | 28 | 40 |
| 24 | Right Supramarginal Gyrus, posterior division | 2.91 | 64 | −40 | 44 |
| 24 | Right Middle Frontal Gyrus | 2.92 | 42 | 14 | 46 |
| 24 | Right Middle Frontal Gyrus | 3.07 | 38 | 14 | 50 |
| 24 | Left Frontal Pole | 2.81 | −10 | 46 | 50 |
| 24 | Right Postcentral Gyrus | 3.08 | 36 | −36 | 62 |
| 24 | Right Superior Parietal Lobule | 3.15 | 38 | −46 | 68 |
| 16 | Right Brain-Stem | 2.81 | 8 | −38 | −56 |
| 16 | Left Brain-Stem | 2.82 | −10 | −20 | −34 |
| 16 | Left Temporal Occipital Fusiform Cortex | 2.77 | −36 | −44 | −18 |
| 16 | Left Frontal Pole | 3.30 | −20 | 36 | −18 |
| 16 | Left Temporal Occipital Fusiform Cortex | 3.29 | −34 | −52 | −16 |
| 16 | Left Insular Cortex | 2.74 | −38 | 2 | −16 |
| 16 | Left Frontal Pole | 2.89 | −48 | 36 | −14 |
| 16 | Left Frontal Pole | 2.85 | −22 | 62 | −6 |
| 16 | Left Frontal Pole | 2.84 | −28 | 56 | 2 |
| 16 | Left Insular Cortex | 2.78 | −36 | −20 | 4 |
| 16 | Right Planum Temporale | 2.98 | 60 | −10 | 6 |
| 16 | Left Frontal Pole | 3.06 | −40 | 54 | 8 |
| 16 | Left Parietal Operculum Cortex | 2.94 | −60 | −30 | 22 |
| 16 | Right Middle Frontal Gyrus | 2.82 | 52 | 20 | 32 |
| 16 | Left Middle Frontal Gyrus | 3.30 | −50 | 22 | 40 |
| 16 | Right Postcentral Gyrus | 3.01 | 34 | −34 | 56 |
| 8 | Left Brain-Stem | 2.81 | −2 | −28 | −46 |
| 8 | Right Brain-Stem | 2.80 | 2 | −18 | −44 |
| 8 | Left Subcallosal Cortex | 2.95 | −8 | 24 | −24 |
| 8 | Left Frontal Orbital Cortex | 2.73 | −28 | 16 | −18 |
| 8 | Left Frontal Pole | 2.76 | −44 | 48 | −18 |
| 8 | Left Temporal Occipital Fusiform Cortex | 2.83 | −38 | −60 | −16 |
| 8 | Left Middle Temporal Gyrus, posterior division | 2.79 | −62 | −34 | −16 |
| 8 | Right Brain-Stem | 3.04 | 8 | −30 | −16 |
| 8 | Left Frontal Orbital Cortex | 2.77 | −42 | 32 | −14 |
| 8 | Left Occipital Fusiform Gyrus | 2.93 | −32 | −66 | −12 |
| 8 | Right Frontal Pole | 2.79 | 24 | 60 | −12 |

| **Cluster Volume ($mm^3$)** | **Region** | ***t*** | ***x*** | ***y*** | ***z*** |
|---|---|---|---|---|---|
| 8 | Left Frontal Pole | 2.91 | −40 | 56 | −10 |
| 8 | Left Middle Temporal Gyrus, posterior division | 3.00 | −52 | −30 | −4 |
| 8 | Right Superior Temporal Gyrus, anterior division | 3.10 | 60 | 0 | −4 |
| 8 | Left Lateral Occipital Cortex, inferior division | 2.92 | −46 | −88 | −2 |
| 8 | Left Middle Temporal Gyrus, posterior division | 2.74 | −50 | −32 | −2 |
| 8 | Right Insular Cortex | 2.79 | 40 | 14 | −2 |
| 8 | Left Insular Cortex | 2.92 | −38 | −20 | 0 |
| 8 | Right Frontal Pole | 2.95 | 38 | 64 | 0 |
| 8 | Right Thalamus | 2.89 | 12 | −14 | 2 |
| 8 | Right Thalamus | 3.03 | 8 | −4 | 2 |
| 8 | Left Middle Temporal Gyrus, temporooccipital part | 2.74 | −66 | −50 | 4 |
| 8 | Right Insular Cortex | 2.73 | 36 | −20 | 4 |
| 8 | Right Insular Cortex | 3.63 | 42 | −10 | 6 |
| 8 | Right Frontal Pole | 2.89 | 40 | 40 | 6 |
| 8 | Left Frontal Pole | 3.05 | −8 | 60 | 14 |
| 8 | Left Occipital Pole | 3.46 | −12 | −102 | 22 |
| 8 | Left Occipital Pole | 2.85 | −16 | −100 | 24 |
| 8 | Right Occipital Pole | 2.89 | 16 | −98 | 28 |
| 8 | Left Cingulate Gyrus, anterior division | 3.00 | −4 | 4 | 28 |
| 8 | Right Lateral Occipital Cortex, superior division | 2.85 | 34 | −64 | 30 |
| 8 | Left Middle Frontal Gyrus | 2.95 | −38 | 32 | 32 |
| 8 | Left Middle Frontal Gyrus | 2.96 | −38 | 20 | 40 |
| 8 | Right Middle Frontal Gyrus | 2.73 | 44 | 28 | 44 |
| 8 | Left Lateral Occipital Cortex, superior division | 2.90 | −32 | −80 | 50 |
| 8 | Right Superior Frontal Gyrus | 2.73 | 0 | 32 | 52 |
| 8 | Right Lateral Occipital Cortex, superior division | 2.72 | 32 | −70 | 56 |
| 8 | Right Superior Frontal Gyrus | 2.75 | 16 | 2 | 74 |

#### Table S10

*Descriptive Statistics for Clusters and Local Extrema Showing Greater Activation for the Implicit Baseline Relative to the Uncertain-Safety Sustained Regressor (Whole-Brain FDR-Corrected, $q < 0.05$; 4-mm FWHM Smoothed Data)*

| Cluster Volume ($mm^3$) | Region | $t$ | $x$ | $y$ | $z$ |
|---|---|---|---|---|---|
| 206,064 | Right Amygdala | 3.12 | 20 | −6 | −14 |
| | Right Amygdala | 3.67 | 24 | −12 | −14 |
| | Right Hippocampus | 4.12 | 26 | −18 | −20 |
| | Right Parahippocampal Gyrus, anterior division | 5.82 | 20 | −20 | −22 |
| | Right Precentral Gyrus | 2.98 | 2 | −32 | 56 |
| | Right Thalamus | 3.71 | 18 | −34 | 0 |
| | Right Parahippocampal Gyrus, posterior division | 6.35 | 22 | −34 | −18 |
| | Left Parahippocampal Gyrus, posterior division | 5.84 | −14 | −36 | −8 |
| | Left Thalamus | 4.07 | −14 | −36 | 6 |
| | Right Temporal Fusiform Cortex, posterior division | 5.77 | 34 | −36 | −14 |
| | Left Supramarginal Gyrus, anterior division | 2.73 | −40 | −38 | 38 |
| | Left Temporal Fusiform Cortex, posterior division | 2.90 | −32 | −38 | −24 |
| | Right Postcentral Gyrus | 3.79 | 10 | −42 | 76 |
| | Left Postcentral Gyrus | 5.75 | −12 | −44 | 56 |
| | Left Cingulate Gyrus, posterior division | 6.05 | −8 | −44 | 2 |
| | Right Temporal Occipital Fusiform Cortex | 5.62 | 28 | −44 | −10 |
| | Left Brain-Stem | 5.44 | −2 | −48 | −58 |
| | Right Brain-Stem | 5.12 | 6 | −48 | −54 |
| | Right Cingulate Gyrus, posterior division | 4.56 | 4 | −50 | 16 |
| | Right Angular Gyrus | 5.33 | 60 | −50 | 22 |
| | Left Superior Parietal Lobule | 5.93 | −34 | −52 | 54 |
| | Left Angular Gyrus | 3.04 | −52 | −60 | 16 |
| | Left Middle Temporal Gyrus, temporooccipital part | 3.67 | −48 | −60 | 8 |
| | Right Intracalcarine Cortex | 9.09 | 16 | −60 | 8 |
| | Right Precuneus Cortex | 8.67 | 20 | −60 | 8 |
| | Left Precuneus Cortex | 6.70 | −10 | −62 | 12 |
| | Right Lingual Gyrus | 8.86 | 16 | −62 | −6 |
| | Left Supracalcarine Cortex | 6.66 | −18 | −64 | 18 |
| | Left Lingual Gyrus | 8.72 | −10 | −64 | 4 |

| **Cluster Volume ($mm^3$)** | **Region** | $t$ | $x$ | $y$ | $z$ |
|---|---|---|---|---|---|
| | Right Supracalcarine Cortex | 8.17 | 22 | −64 | 18 |
| | Left Occipital Fusiform Gyrus | 5.16 | −28 | −68 | −18 |
| | Right Cuneal Cortex | 9.04 | 12 | −68 | 22 |
| | Left Lateral Occipital Cortex, inferior division | 5.79 | −50 | −70 | −4 |
| | Left Intracalcarine Cortex | 8.89 | −6 | −76 | 14 |
| | Left Cuneal Cortex | 8.68 | −4 | −76 | 20 |
| | Right Lateral Occipital Cortex, superior division | 8.79 | 42 | −76 | 28 |
| | Left Lateral Occipital Cortex, superior division | 7.77 | −24 | −80 | 32 |
| | Left Occipital Pole | 6.86 | −16 | −90 | 36 |
| | Right Occipital Pole | 6.57 | 8 | −92 | 20 |
| 9,488 | Right Frontal Pole | 5.83 | 30 | 36 | 42 |
| | Right Middle Frontal Gyrus | 6.41 | 30 | 32 | 50 |
| | Right Superior Frontal Gyrus | 6.25 | 24 | 12 | 50 |
| 6,456 | Left Precentral Gyrus | 9.46 | −54 | −6 | 48 |
| 5,176 | Left Superior Temporal Gyrus, posterior division | 3.83 | −68 | −28 | 6 |
| | Left Parietal Operculum Cortex | 5.18 | −50 | −32 | 16 |
| | Left Planum Temporale | 6.86 | −52 | −40 | 20 |
| | Left Supramarginal Gyrus, posterior division | 3.13 | −52 | −42 | 34 |
| 5,008 | Right Temporal Pole | 3.44 | 54 | 14 | −22 |
| | Right Superior Temporal Gyrus, anterior division | 5.23 | 54 | 4 | −18 |
| | Right Middle Temporal Gyrus, anterior division | 3.52 | 60 | −4 | −16 |
| | Right Middle Temporal Gyrus, posterior division | 4.25 | 54 | −12 | −16 |
| | Right Planum Temporale | 2.63 | 60 | −18 | 6 |
| | Right Superior Temporal Gyrus, posterior division | 5.09 | 62 | −26 | 0 |
| 3,944 | Left Frontal Pole | 3.16 | −2 | 64 | 0 |
| | Right Frontal Pole | 2.67 | 6 | 58 | −2 |
| | Right Frontal Medial Cortex | 4.16 | 6 | 50 | −10 |
| | Left Paracingulate Gyrus | 2.76 | −6 | 44 | −10 |
| | Right Paracingulate Gyrus | 3.89 | 10 | 44 | −4 |
| | Right Cingulate Gyrus, anterior division | 3.34 | 6 | 36 | 0 |
| | Left Cingulate Gyrus, anterior division | 3.47 | −2 | 34 | −8 |
| | Right Subcallosal Cortex | 6.24 | 0 | 16 | −6 |
| | Left Subcallosal Cortex | 3.78 | −2 | 14 | −16 |

| **Cluster Volume ($mm^3$)** | **Region** | ***t*** | ***x*** | ***y*** | ***z*** |
| --- | --- | --- | --- | --- | --- |
| 3,096 | Left Juxtapositional Lobule Cortex (formerly Supplementary Motor Cortex) | 8.17 | −2 | 0 | 64 |
| | Right Juxtapositional Lobule Cortex (formerly Supplementary Motor Cortex) | 4.31 | 6 | 0 | 70 |
| 2,952 | Right Postcentral Gyrus | 4.06 | 64 | −18 | 38 |
| | Right Supramarginal Gyrus, anterior division | 6.90 | 52 | −28 | 46 |
| | Right Supramarginal Gyrus, posterior division | 3.58 | 48 | −36 | 54 |
| | Right Superior Parietal Lobule | 2.94 | 44 | −40 | 58 |
| 2,608 | Right Precentral Gyrus | 5.64 | 56 | −2 | 44 |
| | Right Postcentral Gyrus | 5.34 | 52 | −12 | 48 |
| 2,280 | Left Putamen | 4.45 | −28 | −8 | 0 |
| | Left Pallidum | 3.99 | −24 | −14 | −4 |
| 1,728 | Right Caudate | 6.07 | 16 | 4 | 22 |
| | Right Thalamus | 4.69 | 14 | −20 | 18 |
| 1,256 | Left Frontal Pole | 3.10 | −30 | 38 | 42 |
| | Left Superior Frontal Gyrus | 3.85 | −22 | 28 | 42 |
| | Left Middle Frontal Gyrus | 3.58 | −26 | 26 | 44 |
| 872 | Left Superior Temporal Gyrus, anterior division | 2.95 | −58 | −2 | −12 |
| | Left Middle Temporal Gyrus, anterior division | 3.74 | −60 | −6 | −14 |
| | Left Middle Temporal Gyrus, posterior division | 4.08 | −56 | −14 | −16 |
| 608 | Right Caudate | 4.28 | 16 | 20 | 2 |
| 536 | Right Postcentral Gyrus | 4.54 | 22 | −30 | 62 |
| 520 | Right Superior Parietal Lobule | 3.70 | 38 | −46 | 50 |
| 416 | Right Hippocampus | 3.65 | 32 | −14 | −26 |
| | Right Parahippocampal Gyrus, anterior division | 4.05 | 26 | −18 | −34 |
| 392 | Right Pallidum | 3.13 | 20 | −4 | 4 |
| | Right Putamen | 4.64 | 24 | −8 | 6 |
| 368 | Left Hippocampus | 4.88 | −18 | −20 | −18 |
| 360 | Left Inferior Temporal Gyrus, posterior division | 3.54 | −56 | −44 | −22 |
| | Left Inferior Temporal Gyrus, temporooccipital part | 3.60 | −58 | −46 | −20 |
| 312 | Left Precentral Gyrus | 2.66 | −6 | −16 | 70 |
| | Right Precentral Gyrus | 4.14 | 6 | −20 | 76 |
| 304 | Left Hippocampus | 4.04 | −28 | −10 | −26 |
| 288 | Left Brain-Stem | 3.88 | −12 | −20 | −24 |

| Cluster Volume ($mm^3$) | Region | $t$ | $x$ | $y$ | $z$ |
|---|---|---|---|---|---|
| 280 | Right Temporal Fusiform Cortex, anterior division | 3.29 | 36 | −8 | −38 |
| | Right Temporal Fusiform Cortex, posterior division | 3.36 | 40 | −12 | −38 |
| 272 | Right Precentral Gyrus | 3.94 | 64 | −2 | 16 |
| 264 | Right Brain-Stem | 3.25 | 0 | −28 | −14 |
| | Left Periaqueductal Gray | 2.43 | −2 | −34 | −10 |
| 256 | Left Caudate | 5.65 | −16 | −4 | 20 |
| | Left Thalamus | 3.92 | −10 | −8 | 16 |
| 216 | Left Frontal Pole | 3.09 | −28 | 48 | 36 |
| 208 | Right Postcentral Gyrus | 3.76 | 32 | −30 | 56 |
| 208 | Left Precentral Gyrus | 3.44 | −26 | −22 | 76 |
| 200 | Right Superior Temporal Gyrus, posterior division | 2.73 | 48 | −26 | −2 |
| | Right Middle Temporal Gyrus, posterior division | 3.77 | 46 | −32 | −2 |
| | Right Middle Temporal Gyrus, temporooccipital part | 3.14 | 48 | −40 | 2 |
| 176 | Left Temporal Pole | 3.64 | −38 | 14 | −22 |
| 176 | Left Putamen | 4.53 | −30 | −20 | 0 |
| 176 | Left Caudate | 4.25 | −18 | −18 | 22 |
| 160 | Left Inferior Temporal Gyrus, posterior division | 3.65 | −48 | −38 | −20 |
| | Left Temporal Fusiform Cortex, posterior division | 2.69 | −46 | −40 | −24 |
| 152 | Left Temporal Pole | 2.84 | −24 | 2 | −42 |
| | Left Parahippocampal Gyrus, anterior division | 3.49 | −22 | −2 | −40 |
| 144 | Right Inferior Temporal Gyrus, posterior division | 3.38 | 58 | −16 | −36 |
| 144 | Right Frontal Pole | 3.65 | 22 | 34 | −22 |
| 136 | Right Frontal Pole | 3.26 | 32 | 54 | −12 |
| 120 | Right Amygdala | 2.75 | 26 | 2 | −24 |
| 120 | Left Precentral Gyrus | 3.08 | −24 | −26 | 66 |
| 104 | Left Thalamus | 2.55 | 0 | −6 | 8 |
| | Right Thalamus | 3.42 | 2 | −6 | 2 |
| 104 | Left Central Opercular Cortex | 3.17 | −54 | −16 | 14 |
| 104 | Right Paracingulate Gyrus | 3.10 | 12 | 44 | 16 |
| 96 | Left Temporal Fusiform Cortex, posterior division | 3.64 | −28 | −12 | −42 |
| 96 | Right Temporal Pole | 3.39 | 36 | 14 | −28 |
| 96 | Right Cingulate Gyrus, anterior division | 3.69 | 2 | 34 | 16 |
| 88 | Left Temporal Pole | 3.18 | −30 | 18 | −40 |
| 88 | Right Frontal Pole | 2.81 | 24 | 48 | −16 |

| **Cluster Volume ($mm^3$)** | **Region** | $t$ | $x$ | $y$ | $z$ |
|---|---|---|---|---|---|
| 88 | Right Inferior Frontal Gyrus, pars opercularis | 2.91 | 58 | 12 | 24 |
| | Right Precentral Gyrus | 2.64 | 54 | 8 | 22 |
| 80 | Right Temporal Pole | 3.64 | 44 | 10 | −20 |
| 80 | Left Amygdala | 3.43 | −28 | −10 | −16 |
| 80 | Right Inferior Temporal Gyrus, temporooccipital part | 3.14 | 62 | −52 | −12 |
| 80 | Left Cingulate Gyrus, posterior division | 3.00 | −12 | −18 | 40 |
| 72 | Left Temporal Pole | 3.02 | −24 | 6 | −26 |
| 72 | Right Frontal Orbital Cortex | 3.22 | 16 | 12 | −18 |
| 72 | Left Lateral Occipital Cortex, superior division | 3.04 | −48 | −64 | 28 |
| 64 | Right Inferior Temporal Gyrus, anterior division | 2.79 | 54 | −8 | −36 |
| 64 | Left Temporal Pole | 3.76 | −26 | 6 | −36 |
| 64 | Left Parahippocampal Gyrus, anterior division | 3.07 | −26 | −6 | −34 |
| 64 | Right Subcallosal Cortex | 2.76 | 8 | 22 | −24 |
| | Right Frontal Orbital Cortex | 3.14 | 12 | 20 | −26 |
| 64 | Left Brain-Stem | 3.29 | −4 | −18 | −20 |
| 64 | Left Caudate | 3.06 | −16 | 20 | 6 |
| 64 | Right Frontal Pole | 3.61 | 16 | 62 | 16 |
| 64 | Left Frontal Pole | 3.40 | −20 | 44 | 38 |
| 64 | Left Precentral Gyrus | 3.40 | −26 | −26 | 58 |
| 64 | Right Postcentral Gyrus | 2.71 | 16 | −32 | 74 |
| 56 | Left Thalamus | 3.45 | −6 | −26 | 14 |
| 56 | Left Precentral Gyrus | 3.14 | −14 | −16 | 70 |
| 48 | Left Brain-Stem | 3.53 | −18 | −34 | −40 |
| 48 | Right Middle Temporal Gyrus, anterior division | 2.64 | 56 | 0 | −36 |
| 48 | Left Hippocampus | 2.93 | −28 | −22 | −10 |
| 48 | Left Hippocampus | 3.44 | −34 | −28 | −8 |
| 48 | Left Putamen | 3.73 | −32 | −14 | −8 |
| 48 | Left Lateral Occipital Cortex, superior division | 2.70 | −48 | −70 | 32 |
| 48 | Left Supramarginal Gyrus, anterior division | 2.87 | −54 | −30 | 38 |
| 40 | Left Temporal Pole | 2.96 | −38 | 10 | −46 |
| 40 | Left Subcallosal Cortex | 2.79 | −10 | 14 | −20 |
| 40 | Right Frontal Orbital Cortex | 3.21 | 12 | 14 | −20 |
| 40 | Right Frontal Pole | 3.00 | 18 | 66 | −16 |
| 40 | Right Thalamus | 3.20 | 16 | −22 | −2 |

| **Cluster Volume ($mm^3$)** | **Region** | $t$ | $x$ | $y$ | $z$ |
|---|---|---|---|---|---|
| 40 | Left Postcentral Gyrus | 2.95 | −66 | −8 | 14 |
| 40 | Right Frontal Pole | 2.76 | 6 | 72 | 12 |
| 40 | Right Angular Gyrus | 3.26 | 46 | −48 | 24 |
| 40 | Right Precentral Gyrus | 2.61 | 54 | 2 | 36 |
| 32 | Left Brain-Stem | 2.46 | −4 | −38 | −62 |
| 32 | Right Inferior Temporal Gyrus, anterior division | 3.01 | 46 | −2 | −40 |
| 32 | Right Temporal Pole | 2.46 | 48 | 6 | −38 |
| 32 | Right Temporal Pole | 2.68 | 36 | 22 | −36 |
| 32 | Right Parahippocampal Gyrus, anterior division | 3.23 | 28 | 2 | −34 |
| 32 | Right Temporal Pole | 2.95 | 30 | 8 | −32 |
| 32 | Right Hippocampus | 2.87 | 24 | −6 | −24 |
| 32 | Left Frontal Orbital Cortex | 2.48 | −36 | 32 | −20 |
| 32 | Left Frontal Pole | 2.83 | −24 | 48 | −18 |
| 32 | Right Middle Temporal Gyrus, posterior division | 2.85 | 70 | −22 | −18 |
| 32 | Left Middle Temporal Gyrus, posterior division | 2.81 | −56 | −26 | −10 |
| 32 | Right Caudate | 2.91 | 6 | 14 | 4 |
| 32 | Right Paracingulate Gyrus | 2.59 | 2 | 54 | 8 |
| 32 | Left Caudate | 2.74 | −16 | 8 | 12 |
| 32 | Left Superior Frontal Gyrus | 2.43 | −24 | 20 | 54 |
| 32 | Right Postcentral Gyrus | 2.72 | 24 | −36 | 60 |
| 32 | Left Precentral Gyrus | 2.48 | −38 | −20 | 68 |
| 24 | Left Inferior Temporal Gyrus, anterior division | 2.46 | −56 | −10 | −32 |
| 24 | Left Temporal Pole | 2.87 | −28 | 4 | −30 |
| 24 | Right Inferior Temporal Gyrus, posterior division | 2.85 | 52 | −26 | −26 |
| 24 | Right Temporal Pole | 3.16 | 52 | 20 | −26 |
| 24 | Left Hippocampus | 3.19 | −14 | −14 | −18 |
| 24 | Left Frontal Pole | 2.69 | −6 | 66 | −18 |
| 24 | Right Frontal Pole | 2.53 | 8 | 66 | −16 |
| 24 | Left Frontal Pole | 2.74 | −6 | 58 | −12 |
| 24 | Right Putamen | 2.99 | 32 | −16 | −6 |
| 24 | Right Frontal Pole | 2.67 | 6 | 68 | −4 |
| 24 | Right Frontal Pole | 2.79 | 18 | 66 | −2 |
| 24 | Right Paracingulate Gyrus | 2.62 | 12 | 44 | 2 |
| | Right Cingulate Gyrus, anterior division | 2.54 | 10 | 42 | 4 |

| **Cluster Volume ($mm^3$)** | **Region** | ***t*** | ***x*** | ***y*** | ***z*** |
| --- | --- | --- | --- | --- | --- |
| 24 | Left Cingulate Gyrus, anterior division | 2.60 | −6 | 38 | 4 |
| 24 | Right Middle Temporal Gyrus, temporooccipital part | 2.43 | 48 | −44 | 6 |
| 24 | Left Paracingulate Gyrus | 2.72 | −8 | 54 | 10 |
| 24 | Left Thalamus | 2.84 | 0 | −16 | 12 |
| 16 | Right Brain-Stem | 2.66 | 6 | −36 | −62 |
| 16 | Left Brain-Stem | 2.76 | −4 | −28 | −38 |
| 16 | Right Parahippocampal Gyrus, anterior division | 2.54 | 20 | −2 | −38 |
| 16 | Right Brain-Stem | 2.85 | 10 | −14 | −34 |
| 16 | Right Temporal Pole | 2.69 | 56 | 8 | −36 |
| 16 | Right Temporal Pole | 2.81 | 32 | 6 | −36 |
| 16 | Left Parahippocampal Gyrus, anterior division | 2.68 | −28 | −12 | −32 |
| 16 | Left Temporal Pole | 2.73 | −52 | 8 | −32 |
| 16 | Right Temporal Pole | 2.98 | 22 | 12 | −30 |
| 16 | Right Temporal Pole | 2.67 | 52 | 10 | −28 |
| 16 | Right Temporal Pole | 2.69 | 46 | 16 | −26 |
| 16 | Left Inferior Temporal Gyrus, posterior division | 2.66 | −48 | −28 | −24 |
| 16 | Right Parahippocampal Gyrus, anterior division | 2.67 | 12 | −6 | −22 |
| 16 | Left Middle Temporal Gyrus, anterior division | 2.51 | −62 | −6 | −22 |
| 16 | Left Brain-Stem | 2.77 | −10 | −26 | −18 |
| 16 | Right Frontal Pole | 2.51 | 20 | 42 | −20 |
| 16 | Right Hippocampus | 2.56 | 32 | −24 | −14 |
| 16 | Right Insular Cortex | 2.70 | 36 | 14 | −10 |
| 16 | Right Frontal Pole | 2.80 | 20 | 66 | −10 |
| 16 | Right Middle Temporal Gyrus, posterior division | 2.73 | 54 | −18 | −10 |
| 16 | Right Amygdala | 2.46 | 26 | −10 | −10 |
| 16 | Right Middle Temporal Gyrus, posterior division | 2.56 | 54 | −36 | −4 |
| 16 | Left Frontal Pole | 2.47 | −6 | 58 | −4 |
| 16 | Right Frontal Pole | 2.64 | 10 | 72 | 0 |
| 16 | Right Middle Temporal Gyrus, temporooccipital part | 2.72 | 56 | −40 | 0 |
| 16 | Left Thalamus | 2.81 | −14 | −16 | 0 |
| 16 | Right Putamen | 2.39 | 24 | 10 | 4 |
| 16 | Right Putamen | 3.11 | 30 | −16 | 8 |
| 16 | Right Cingulate Gyrus, anterior division | 2.58 | 0 | 32 | 10 |
| 16 | Left Frontal Pole | 2.51 | −24 | 60 | 8 |

| **Cluster Volume ($mm^3$)** | **Region** | $t$ | $x$ | $y$ | $z$ |
|---|---|---|---|---|---|
| 16 | Left Frontal Pole | 2.39 | −4 | 68 | 10 |
| 16 | Left Frontal Pole | 2.90 | −8 | 66 | 12 |
| 16 | Left Caudate | 2.49 | −18 | 8 | 18 |
| 16 | Right Paracingulate Gyrus | 2.50 | 2 | 46 | 24 |
| 16 | Right Supramarginal Gyrus, posterior division | 2.95 | 54 | −38 | 26 |
| 16 | Right Superior Parietal Lobule | 2.94 | 26 | −54 | 52 |
| 16 | Left Superior Frontal Gyrus | 2.62 | −20 | 14 | 52 |
| 8 | Left Brain-Stem | 2.83 | −2 | −44 | −66 |
| 8 | Left Brain-Stem | 2.38 | −2 | −32 | −60 |
| 8 | Left Brain-Stem | 2.45 | −6 | −32 | −58 |
| 8 | Right Inferior Temporal Gyrus, anterior division | 2.36 | 44 | 4 | −46 |
| 8 | Right Temporal Pole | 2.71 | 38 | 6 | −44 |
| 8 | Right Temporal Pole | 2.51 | 48 | 10 | −44 |
| 8 | Left Temporal Pole | 2.52 | −40 | 16 | −44 |
| 8 | Right Temporal Pole | 2.45 | 44 | 6 | −42 |
| 8 | Right Brain-Stem | 2.37 | 6 | −32 | −40 |
| 8 | Right Temporal Pole | 2.82 | 42 | 20 | −40 |
| 8 | Left Brain-Stem | 2.54 | −14 | −20 | −38 |
| 8 | Left Temporal Fusiform Cortex, anterior division | 2.36 | −36 | −8 | −38 |
| 8 | Left Temporal Fusiform Cortex, anterior division | 2.35 | −32 | 0 | −38 |
| 8 | Right Temporal Fusiform Cortex, posterior division | 2.53 | 36 | −18 | −36 |
| 8 | Right Temporal Pole | 2.50 | 54 | 12 | −36 |
| 8 | Right Temporal Pole | 2.39 | 26 | 18 | −34 |
| 8 | Left Brain-Stem | 2.38 | −8 | −28 | −32 |
| 8 | Left Inferior Temporal Gyrus, posterior division | 2.38 | −50 | −18 | −32 |
| 8 | Left Brain-Stem | 2.67 | −2 | −20 | −30 |
| 8 | Left Parahippocampal Gyrus, anterior division | 2.84 | −22 | −14 | −28 |
| 8 | Right Parahippocampal Gyrus, anterior division | 2.42 | 18 | −6 | −28 |
| 8 | Right Temporal Pole | 2.47 | 46 | 20 | −26 |
| 8 | Right Frontal Pole | 2.92 | 6 | 56 | −26 |
| 8 | Right Inferior Temporal Gyrus, posterior division | 2.42 | 56 | −30 | −24 |
| 8 | Left Frontal Orbital Cortex | 2.38 | −14 | 26 | −24 |
| 8 | Right Inferior Temporal Gyrus, temporooccipital part | 2.42 | 56 | −56 | −22 |
| 8 | Left Temporal Pole | 2.36 | −48 | 22 | −22 |

| **Cluster Volume ($mm^3$)** | **Region** | $t$ | $x$ | $y$ | $z$ |
|---|---|---|---|---|---|
| 8 | Right Brain-Stem | 2.42 | 0 | −26 | −20 |
| 8 | Right Hippocampus | 3.54 | 12 | −12 | −20 |
| 8 | Right Subcallosal Cortex | 2.68 | 2 | 22 | −20 |
| 8 | Right Temporal Pole | 2.38 | 40 | 16 | −18 |
| 8 | Left Frontal Medial Cortex | 2.37 | −6 | 36 | −18 |
| 8 | Left Frontal Medial Cortex | 2.60 | −4 | 40 | −18 |
| 8 | Left Frontal Pole | 2.57 | −32 | 40 | −18 |
| 8 | Right Subcallosal Cortex | 2.35 | 10 | 16 | −16 |
| 8 | Right Frontal Orbital Cortex | 2.54 | 42 | 28 | −16 |
| 8 | Right Frontal Pole | 2.54 | 6 | 68 | −12 |
| 8 | Right Putamen | 2.72 | 32 | −12 | −10 |
| 8 | Right Frontal Pole | 2.35 | 30 | 42 | −10 |
| 8 | Left Frontal Medial Cortex | 2.50 | −6 | 50 | −10 |
| 8 | Left Middle Temporal Gyrus, posterior division | 2.41 | −56 | −36 | −6 |
| 8 | Right Hippocampus | 2.38 | 34 | −28 | −6 |
| 8 | Right Frontal Pole | 2.46 | 2 | 62 | −6 |
| 8 | Right Middle Temporal Gyrus, temporooccipital part | 2.40 | 52 | −54 | −4 |
| 8 | Right Frontal Pole | 2.42 | 8 | 62 | −4 |
| 8 | Right Pallidum | 2.66 | 14 | 2 | −2 |
| 8 | Right Hippocampus | 2.39 | 24 | −34 | 0 |
| 8 | Right Caudate | 3.04 | 8 | 20 | 2 |
| 8 | Left Frontal Pole | 2.42 | −16 | 66 | 4 |
| 8 | Right Cingulate Gyrus, anterior division | 2.36 | 6 | 34 | 8 |
| 8 | Left Frontal Pole | 2.42 | −8 | 70 | 8 |
| 8 | Left Insular Cortex | 2.61 | −40 | −10 | 10 |
| 8 | Left Frontal Pole | 2.39 | −18 | 62 | 10 |
| 8 | Left Middle Temporal Gyrus, temporooccipital part | 2.43 | −48 | −52 | 12 |
| 8 | Left Thalamus | 2.44 | −14 | −32 | 12 |
| 8 | Right Thalamus | 2.41 | 16 | −6 | 12 |
| 8 | Right Planum Temporale | 2.40 | 54 | −34 | 16 |
| 8 | Right Cingulate Gyrus, anterior division | 2.42 | 2 | 26 | 16 |
| 8 | Left Thalamus | 2.38 | −14 | −14 | 18 |
| 8 | Left Precentral Gyrus | 2.44 | −48 | 6 | 24 |
| 8 | Right Frontal Pole | 2.40 | 40 | 36 | 24 |

| Cluster Volume ($mm^3$) | Region | $t$ | $x$ | $y$ | $z$ |
|---|---|---|---|---|---|
| 8 | Right Cingulate Gyrus, posterior division | 2.39 | 10 | −46 | 32 |
| 8 | Right Cingulate Gyrus, posterior division | 2.45 | 12 | −38 | 36 |
| 8 | Left Middle Frontal Gyrus | 2.51 | −32 | 30 | 36 |
| 8 | Right Superior Frontal Gyrus | 2.38 | 2 | 52 | 38 |
| 8 | Left Supramarginal Gyrus, anterior division | 2.42 | −54 | −32 | 46 |
| 8 | Left Supramarginal Gyrus, anterior division | 2.57 | −56 | −30 | 48 |
| 8 | Right Lateral Occipital Cortex, superior division | 2.46 | 34 | −72 | 50 |
| 8 | Left Superior Frontal Gyrus | 2.56 | −18 | 26 | 50 |
| 8 | Left Postcentral Gyrus | 2.58 | −48 | −22 | 54 |
| 8 | Left Middle Frontal Gyrus | 3.03 | −32 | 8 | 54 |
| 8 | Left Postcentral Gyrus | 2.52 | −8 | −40 | 64 |
| 8 | Left Precentral Gyrus | 2.69 | −28 | −20 | 66 |
| 8 | Left Superior Frontal Gyrus | 2.59 | −20 | −4 | 74 |

*Note.* Abbreviations—PAG, periaqueductal gray.

**Table S11**

*Descriptive Statistics for Clusters and Local Extrema Showing Greater Activation for the Uncertain-Threat Onset Regressor Relative to the Implicit Baseline (Whole-Brain FDR-Corrected, $q < 0.05$; 4-mm FWHM Smoothed Data)*

| Cluster Volume ($mm^3$) | Region | $t$ | $x$ | $y$ | $z$ |
| --- | --- | --- | --- | --- | --- |
| 273,896 | Right Frontal Pole | 9.83 | 52 | 40 | 14 |
| | Right Frontal Orbital Cortex | 8.39 | 24 | 30 | −20 |
| | Right Inferior Frontal Gyrus, pars opercularis | 11.18 | 52 | 14 | 32 |
| | Right Middle Frontal Gyrus | 9.30 | 52 | 10 | 46 |
| | Right Superior Frontal Gyrus | 6.38 | 26 | 8 | 58 |
| | Right Temporal Pole | 5.12 | 34 | 8 | −28 |
| | Right Insular Cortex | 5.14 | 34 | 8 | −16 |
| | Right Precentral Gyrus | 11.49 | 46 | 8 | 24 |
| | Right Amygdala | 6.89 | 22 | 0 | −20 |
| | Right Amygdala | 3.63 | 30 | 0 | −26 |
| | Right Amygdala | 5.34 | 20 | −4 | −16 |
| | Right Temporal Fusiform Cortex, anterior division | 6.13 | 32 | −4 | −40 |
| | Right Inferior Temporal Gyrus, anterior division | 3.64 | 46 | −4 | −38 |
| | Right Amygdala | 5.59 | 14 | −6 | −18 |
| | Right Amygdala | 4.22 | 20 | −6 | −24 |
| | Right Parahippocampal Gyrus, anterior division | 5.60 | 30 | −10 | −30 |
| | Right Amygdala | 6.74 | 24 | −12 | −14 |
| | Right Inferior Temporal Gyrus, posterior division | 5.01 | 44 | −16 | −30 |
| | Right Hippocampus | 6.07 | 22 | −22 | −14 |
| | Right Supramarginal Gyrus, anterior division | 6.16 | 60 | −26 | 48 |
| | Right Middle Temporal Gyrus, posterior division | 3.94 | 60 | −30 | −14 |
| | Right Thalamus | 6.40 | 18 | −32 | −4 |
| | Left Thalamus | 5.38 | −18 | −36 | 4 |
| | Right Parahippocampal Gyrus, posterior division | 4.93 | 20 | −36 | −16 |
| | Left Hippocampus | 3.57 | −22 | −38 | 2 |
| | Right Temporal Fusiform Cortex, posterior division | 8.88 | 38 | −38 | −24 |
| | Right Supramarginal Gyrus, posterior division | 10.77 | 50 | −38 | 56 |
| | Left Supramarginal Gyrus, anterior division | 5.86 | −54 | −40 | 52 |
| | Left Cingulate Gyrus, posterior division | 8.54 | −10 | −42 | 2 |

| **Cluster Volume ($mm^3$)** | **Region** | $t$ | $x$ | $y$ | $z$ |
| --- | --- | --- | --- | --- | --- |
| | Right Cingulate Gyrus, posterior division | 10.45 | 10 | −42 | 2 |
| | Left Inferior Temporal Gyrus, posterior division | 4.66 | −58 | −44 | −26 |
| | Left Supramarginal Gyrus, posterior division | 8.49 | −42 | −48 | 46 |
| | Right Lingual Gyrus | 13.67 | 22 | −50 | 0 |
| | Right Inferior Temporal Gyrus, temporooccipital part | 17.65 | 50 | −52 | −20 |
| | Right Superior Parietal Lobule | 11.27 | 40 | −54 | 56 |
| | Left Lingual Gyrus | 11.99 | −20 | −56 | 0 |
| | Right Middle Temporal Gyrus, temporooccipital part | 14.07 | 60 | −56 | −10 |
| | Right Intracalcarine Cortex | 10.24 | 16 | −60 | 8 |
| | Left Temporal Occipital Fusiform Cortex | 9.73 | −44 | −62 | −22 |
| | Left Inferior Temporal Gyrus, temporooccipital part | 11.07 | −50 | −64 | −20 |
| | Right Occipital Fusiform Gyrus | 16.45 | 44 | −64 | −16 |
| | Right Lateral Occipital Cortex, superior division | 14.19 | 32 | −68 | 34 |
| | Left Occipital Fusiform Gyrus | 10.77 | −36 | −72 | −20 |
| | Left Lateral Occipital Cortex, superior division | 10.09 | −26 | −72 | 50 |
| | Right Precuneus Cortex | 12.03 | 0 | −72 | 54 |
| | Right Lateral Occipital Cortex, inferior division | 18.35 | 46 | −72 | −8 |
| | Left Lateral Occipital Cortex, inferior division | 14.51 | −48 | −78 | −4 |
| | Left Intracalcarine Cortex | 4.54 | −10 | −80 | 8 |
| | Left Precuneus Cortex | 13.03 | −4 | −80 | 46 |
| | Left Cuneal Cortex | 14.26 | −4 | −82 | 40 |
| | Right Cuneal Cortex | 14.48 | 6 | −82 | 40 |
| | Right Supracalcarine Cortex | 7.08 | 2 | −86 | 6 |
| | Left Occipital Pole | 11.00 | −6 | −90 | 34 |
| | Right Occipital Pole | 10.99 | 2 | −96 | 16 |
| 8,184 | Left Frontal Medial Cortex | 3.87 | −4 | 38 | −24 |
| | Left Frontal Pole | 4.15 | −20 | 36 | −20 |
| | Left Frontal Orbital Cortex | 4.16 | −20 | 28 | −18 |
| | Left Subcallosal Cortex | 2.85 | −10 | 26 | −22 |
| | Left Temporal Pole | 5.31 | −28 | 6 | −28 |
| | Left Planum Polare | 2.62 | −46 | 2 | −14 |
| | Left Amygdala | 4.68 | −32 | 2 | −20 |
| | Left Amygdala | 3.94 | −24 | 2 | −26 |
| | Left Temporal Fusiform Cortex, anterior division | 4.93 | −30 | 0 | −36 |

| **Cluster Volume ($mm^3$)** | **Region** | $t$ | $x$ | $y$ | $z$ |
|---|---|---|---|---|---|
| | Left Amygdala | 5.73 | −26 | 0 | −20 |
| | Left Amygdala | 2.44 | −28 | −4 | −28 |
| | Left Amygdala | 5.59 | −20 | −8 | −18 |
| | Left Amygdala | 3.74 | −12 | −8 | −16 |
| | Left Parahippocampal Gyrus, anterior division | 4.22 | −22 | −12 | −36 |
| | Left Temporal Fusiform Cortex, posterior division | 4.33 | −32 | −14 | −42 |
| | Left Hippocampus | 6.47 | −26 | −14 | −14 |
| 1,712 | Right Cingulate Gyrus, posterior division | 5.99 | 2 | −30 | 32 |
| 1,336 | Right Frontal Pole | 5.03 | 4 | 68 | −14 |
| 1,216 | Right Frontal Pole | 2.80 | 2 | 64 | 26 |
| | Right Superior Frontal Gyrus | 4.08 | 4 | 50 | 36 |
| 416 | Right Middle Temporal Gyrus, posterior division | 3.26 | 52 | −20 | −10 |
| | Right Superior Temporal Gyrus, posterior division | 4.11 | 50 | −24 | −2 |
| 352 | Left Middle Frontal Gyrus | 3.09 | −26 | 10 | 48 |
| | Left Superior Frontal Gyrus | 3.68 | −22 | 8 | 54 |
| 248 | Left Frontal Pole | 3.23 | −46 | 40 | 14 |
| 232 | Right Brain-Stem | 5.16 | 0 | −38 | −26 |
| 200 | Right Temporal Pole | 3.97 | 52 | 6 | −20 |
| 200 | Left Middle Frontal Gyrus | 3.09 | −48 | 32 | 24 |
| 152 | Left Subcallosal Cortex | 3.20 | −6 | 14 | −16 |
| | Right Subcallosal Cortex | 2.88 | 2 | 12 | −12 |
| 144 | Left Frontal Pole | 3.09 | −44 | 48 | 8 |
| 128 | Right Brain-Stem | 4.11 | 0 | −50 | −62 |
| 128 | Left Frontal Pole | 3.32 | −6 | 54 | −26 |
| 128 | Left Precentral Gyrus | 3.08 | −60 | −4 | 18 |
| 128 | Left Precentral Gyrus | 2.79 | −54 | −10 | 36 |
| | Left Postcentral Gyrus | 2.63 | −56 | −12 | 30 |
| 96 | Right Subcallosal Cortex | 3.45 | 4 | 24 | −24 |
| 96 | Right Frontal Pole | 3.34 | 18 | 52 | −14 |
| 96 | Right Subcallosal Cortex | 3.19 | 4 | 24 | −12 |
| 88 | Left Frontal Pole | 3.22 | −8 | 70 | −10 |
| 80 | Right Brain-Stem | 2.80 | 10 | −44 | −56 |
| 80 | Right Frontal Pole | 2.94 | 20 | 68 | 2 |
| 72 | Left Inferior Temporal Gyrus, anterior division | 2.67 | −46 | −4 | −48 |

| **Cluster Volume ($mm^3$)** | **Region** | $t$ | $x$ | $y$ | $z$ |
|---|---|---|---|---|---|
| 72 | Left Temporal Fusiform Cortex, posterior division | 3.06 | −24 | −38 | −18 |
| 64 | Left Precuneus Cortex | 3.02 | −16 | −64 | 28 |
| 56 | Left Temporal Pole | 2.97 | −40 | 16 | −34 |
| 56 | Right Frontal Medial Cortex | 3.57 | 6 | 36 | −18 |
| 48 | Left Inferior Temporal Gyrus, anterior division | 2.70 | −48 | 0 | −46 |
| 48 | Left Temporal Fusiform Cortex, posterior division | 2.75 | −36 | −30 | −30 |
| 40 | Right Brain-Stem | 2.74 | 0 | −44 | −52 |
| 40 | Left Subcallosal Cortex | 3.03 | −6 | 22 | −16 |
| 40 | Left Frontal Pole | 2.93 | −44 | 56 | −6 |
| 32 | Right Inferior Temporal Gyrus, posterior division | 3.06 | 60 | −22 | −28 |
| 32 | Left Occipital Pole | 2.38 | −26 | −100 | 2 |
| 32 | Right Cingulate Gyrus, anterior division | 3.17 | 6 | −2 | 32 |
| 32 | Left Cingulate Gyrus, anterior division | 3.23 | −4 | −2 | 30 |
| 32 | Left Superior Frontal Gyrus | 2.87 | −6 | 46 | 34 |
| 32 | Right Frontal Pole | 2.68 | 8 | 42 | 48 |
| 24 | Left Brain-Stem | 2.70 | −6 | −32 | −56 |
| 24 | Left Parahippocampal Gyrus, posterior division | 2.61 | −28 | −30 | −26 |
| 24 | Left Frontal Orbital Cortex | 2.58 | −28 | 22 | −26 |
| 16 | Left Temporal Fusiform Cortex, anterior division | 2.47 | −30 | −2 | −48 |
| 16 | Left Brain-Stem | 2.51 | −2 | −42 | −42 |
| 16 | Left Inferior Temporal Gyrus, anterior division | 2.36 | −44 | 0 | −38 |
| 16 | Left Planum Polare | 2.66 | −40 | −4 | −18 |
| 16 | Left Frontal Pole | 3.06 | −26 | 38 | −10 |
| 16 | Right Lingual Gyrus | 2.63 | 28 | −50 | −4 |
| 16 | Right Subcallosal Cortex | 3.11 | 2 | 18 | −2 |
| 16 | Right Cuneal Cortex | 2.40 | 10 | −84 | 24 |
| 8 | Right Brain-Stem | 2.61 | 0 | −44 | −64 |
| 8 | Right Brain-Stem | 2.40 | 8 | −34 | −56 |
| 8 | Right Brain-Stem | 2.49 | 4 | −30 | −56 |
| 8 | Right Temporal Pole | 2.37 | 36 | 12 | −48 |
| 8 | Left Inferior Temporal Gyrus, anterior division | 2.37 | −52 | −4 | −44 |
| 8 | Right Temporal Pole | 2.33 | 50 | 6 | −38 |
| 8 | Left Inferior Temporal Gyrus, posterior division | 2.34 | −52 | −26 | −28 |
| 8 | Left Inferior Temporal Gyrus, posterior division | 2.70 | −62 | −36 | −22 |

| **Cluster Volume ($mm^3$)** | **Region** | $t$ | $x$ | $y$ | $z$ |
|---|---|---|---|---|---|
| 8 | Right Temporal Pole | 2.36 | 54 | 18 | −22 |
| 8 | Right Middle Temporal Gyrus, posterior division | 2.35 | 58 | −16 | −20 |
| 8 | Left Subcallosal Cortex | 2.40 | −2 | 20 | −20 |
| 8 | Left Frontal Pole | 2.57 | −14 | 60 | −20 |
| 8 | Left Temporal Occipital Fusiform Cortex | 2.32 | −30 | −48 | −16 |
| 8 | Right Brain-Stem | 2.46 | 8 | −38 | −16 |
| 8 | Right Middle Temporal Gyrus, posterior division | 2.32 | 58 | −10 | −16 |
| 8 | Right Middle Temporal Gyrus, posterior division | 2.98 | 60 | −22 | −12 |
| 8 | Right Middle Temporal Gyrus, posterior division | 2.38 | 60 | −10 | −12 |
| 8 | Right Frontal Pole | 2.35 | 36 | 58 | −12 |
| 8 | Right Frontal Pole | 2.86 | 36 | 64 | 10 |
| 8 | Right Precuneus Cortex | 2.42 | 2 | −54 | 18 |
| 8 | Left Lateral Occipital Cortex, superior division | 2.42 | −38 | −88 | 24 |
| 8 | Right Postcentral Gyrus | 2.33 | 60 | −8 | 30 |
| 8 | Right Postcentral Gyrus | 2.36 | 58 | −6 | 36 |
| 8 | Left Superior Frontal Gyrus | 2.40 | −20 | 4 | 58 |

#### Table S12

*Descriptive Statistics for Clusters and Local Extrema Showing Greater Activation for the Implicit Baseline Relative to the Uncertain-Threat Onset Regressor (Whole-Brain FDR-Corrected, $q < 0.05$; 4-mm FWHM Smoothed Data)*

| Cluster Volume ($mm^3$) | Region | $t$ | $x$ | $y$ | $z$ |
| --- | --- | --- | --- | --- | --- |
| 449,832 | Left Frontal Pole | 8.69 | −2 | 62 | 6 |
| | Right Frontal Pole | 7.89 | 24 | 56 | 34 |
| | Left Frontal Medial Cortex | 7.12 | −2 | 54 | −8 |
| | Left Paracingulate Gyrus | 7.87 | −6 | 34 | 28 |
| | Right Middle Frontal Gyrus | 3.82 | 38 | 34 | 34 |
| | Left Frontal Orbital Cortex | 3.56 | −38 | 32 | −12 |
| | Right Frontal Operculum Cortex | 15.90 | 34 | 24 | 6 |
| | Right Frontal Orbital Cortex | 8.87 | 40 | 24 | −4 |
| | Left Inferior Frontal Gyrus, pars triangularis | 7.41 | −56 | 22 | 10 |
| | Left Insular Cortex | 14.77 | −32 | 20 | 8 |
| | Right Insular Cortex | 11.66 | 32 | 20 | −8 |
| | Left Inferior Frontal Gyrus, pars opercularis | 7.40 | −52 | 18 | 24 |
| | Left Caudate | 11.36 | −10 | 18 | 2 |
| | Right Caudate | 12.06 | 14 | 18 | −4 |
| | Left Temporal Pole | 5.33 | −50 | 16 | −22 |
| | Left Superior Frontal Gyrus | 7.25 | −12 | 16 | 64 |
| | Right Accumbens | 11.79 | 12 | 16 | −6 |
| | Left Accumbens | 10.79 | −10 | 14 | −6 |
| | Left Frontal Operculum Cortex | 11.37 | −44 | 12 | −2 |
| | Left Middle Frontal Gyrus | 5.72 | −44 | 12 | 52 |
| | Right Superior Frontal Gyrus | 5.78 | 18 | 12 | 64 |
| | Left Putamen | 11.31 | −14 | 10 | −10 |
| | Left Cingulate Gyrus, anterior division | 13.01 | −6 | 10 | 38 |
| | Right Paracingulate Gyrus | 12.56 | 0 | 10 | 48 |
| | Right Cingulate Gyrus, anterior division | 13.71 | 6 | 10 | 42 |
| | Right Putamen | 11.00 | 16 | 10 | −8 |
| | Left Bed Nucleus of the Stria Terminalis | 10.30 | −6 | 4 | 0 |
| | Right Pallidum | 5.34 | 14 | 4 | −2 |

| Cluster Volume ($mm^3$) | Region | $t$ | $x$ | $y$ | $z$ |
|---|---|---|---|---|---|
| | Left Juxtapositional Lobule Cortex (formerly Supplementary Motor Cortex) | 15.07 | −6 | 2 | 54 |
| | Left Pallidum | 7.73 | −18 | 0 | −2 |
| | Right Amygdala | 10.87 | 24 | 0 | −12 |
| | Right Central Opercular Cortex | 13.36 | 50 | 0 | 4 |
| | Left Central Opercular Cortex | 15.62 | −46 | −2 | 8 |
| | Left Amygdala | 9.74 | −26 | −2 | −12 |
| | Right Juxtapositional Lobule Cortex (formerly Supplementary Motor Cortex) | 14.76 | 0 | −2 | 54 |
| | Left Middle Temporal Gyrus, anterior division | 2.32 | −62 | −4 | −26 |
| | Right Superior Temporal Gyrus, anterior division | 3.28 | 66 | −4 | −2 |
| | Left Superior Temporal Gyrus, anterior division | 9.82 | −56 | −6 | −12 |
| | Right Amygdala | 5.98 | 24 | −6 | −10 |
| | Right Precentral Gyrus | 14.05 | 42 | −12 | 54 |
| | Left Planum Temporale | 4.47 | −58 | −16 | 2 |
| | Right Postcentral Gyrus | 10.19 | 58 | −16 | 44 |
| | Left Postcentral Gyrus | 15.96 | −54 | −20 | 44 |
| | Left Precentral Gyrus | 18.68 | −36 | −20 | 46 |
| | Left Thalamus | 13.70 | −4 | −20 | 10 |
| | Right Thalamus | 12.35 | 6 | −20 | 10 |
| | Right Heschls Gyrus (includes H1 and H2) | 10.75 | 40 | −20 | 2 |
| | Left Middle Temporal Gyrus, posterior division | 3.49 | −56 | −24 | −18 |
| | Left Parietal Operculum Cortex | 15.02 | −44 | −24 | 18 |
| | Right Supramarginal Gyrus, anterior division | 3.17 | 68 | −26 | 28 |
| | Left Brain-Stem | 17.32 | −4 | −30 | −4 |
| | Right Parietal Operculum Cortex | 11.91 | 44 | −30 | 18 |
| | Right Brain-Stem | 11.31 | 6 | −32 | −4 |
| | Left Superior Temporal Gyrus, posterior division | 8.85 | −64 | −40 | 10 |
| | Right Middle Temporal Gyrus, temporooccipital part | 3.53 | 54 | −40 | 0 |
| | Right Supramarginal Gyrus, posterior division | 3.16 | 58 | −40 | 6 |
| | Left Superior Parietal Lobule | 11.35 | −32 | −42 | 58 |
| | Left Cingulate Gyrus, posterior division | 7.08 | −8 | −46 | 34 |
| | Left Supramarginal Gyrus, posterior division | 9.60 | −64 | −48 | 14 |
| | Right Cingulate Gyrus, posterior division | 2.64 | 12 | −48 | 34 |

| Cluster Volume ($mm^3$) | Region | $t$ | $x$ | $y$ | $z$ |
| --- | --- | --- | --- | --- | --- |
| | Right Superior Parietal Lobule | 8.51 | 20 | −50 | 68 |
| | Right Angular Gyrus | 4.07 | 64 | −50 | 20 |
| | Left Precuneus Cortex | 8.68 | −8 | −52 | 36 |
| | Left Angular Gyrus | 11.25 | −62 | −54 | 18 |
| | Right Precuneus Cortex | 5.80 | 0 | −62 | 20 |
| | Right Lateral Occipital Cortex, superior division | 3.79 | 16 | −62 | 60 |
| | Left Lateral Occipital Cortex, superior division | 6.37 | −56 | −68 | 32 |
| 6,392 | Left Occipital Fusiform Gyrus | 15.80 | −18 | −86 | −10 |
| 5,032 | Right Occipital Fusiform Gyrus | 10.18 | 26 | −76 | −6 |
| | Right Occipital Pole | 4.44 | 22 | −96 | −8 |
| 2,752 | Left Lateral Occipital Cortex, superior division | 7.50 | −28 | −86 | 18 |
| | Left Occipital Pole | 4.63 | −26 | −94 | 10 |
| 2,464 | Right Angular Gyrus | 4.15 | 54 | −58 | 28 |
| 592 | Left Frontal Pole | 4.56 | −30 | 50 | −14 |
| 424 | Right Occipital Pole | 4.58 | 20 | −94 | 16 |
| 240 | Right Lateral Occipital Cortex, superior division | 2.30 | 24 | −84 | 26 |
| 136 | Left Middle Temporal Gyrus, posterior division | 3.42 | −58 | −12 | −22 |
| 136 | Right Middle Temporal Gyrus, posterior division | 3.35 | 68 | −10 | −22 |
| 136 | Left Middle Temporal Gyrus, posterior division | 2.87 | −66 | −26 | −18 |
| 104 | Right Frontal Medial Cortex | 2.83 | 2 | 38 | −30 |
| 72 | Right Brain-Stem | 2.97 | 6 | −46 | −56 |
| 64 | Right Inferior Temporal Gyrus, posterior division | 2.66 | 52 | −10 | −44 |
| 64 | Left Inferior Temporal Gyrus, posterior division | 2.99 | −60 | −20 | −28 |
| 64 | Right Frontal Pole | 2.53 | 30 | 64 | −12 |
| 56 | Right Middle Temporal Gyrus, anterior division | 2.63 | 60 | 0 | −32 |
| 56 | Right Frontal Pole | 3.26 | 24 | 56 | −6 |
| 48 | Left Temporal Fusiform Cortex, posterior division | 2.73 | −40 | −32 | −24 |
| | Left Inferior Temporal Gyrus, posterior division | 2.57 | −46 | −34 | −24 |
| 48 | Right Frontal Pole | 2.47 | 16 | 46 | 50 |
| 40 | Right Middle Temporal Gyrus, posterior division | 2.39 | 60 | −16 | −14 |
| 40 | Left Frontal Pole | 3.01 | −40 | 44 | −6 |
| 40 | Right Cingulate Gyrus, posterior division | 2.78 | 8 | −28 | 28 |
| 32 | Right Middle Temporal Gyrus, anterior division | 2.52 | 52 | 0 | −28 |
| 32 | Left Frontal Orbital Cortex | 2.61 | −30 | 32 | −14 |

| Cluster Volume ($mm^3$) | Region | $t$ | $x$ | $y$ | $z$ |
|---|---|---|---|---|---|
| 32 | Right Frontal Pole | 3.26 | 18 | 60 | −12 |
| 32 | Left Thalamus | 3.27 | −22 | −30 | −2 |
| 32 | Left Middle Frontal Gyrus | 2.34 | −34 | 28 | 36 |
| 32 | Right Lateral Occipital Cortex, superior division | 2.77 | 22 | −66 | 68 |
| 24 | Right Temporal Pole | 2.42 | 46 | 12 | −44 |
| 24 | Left Brain-Stem | 2.48 | −12 | −14 | −28 |
| 24 | Left Middle Temporal Gyrus, posterior division | 2.50 | −66 | −18 | −24 |
| 24 | Right Middle Temporal Gyrus, posterior division | 2.30 | 54 | −32 | −6 |
| 24 | Right Frontal Pole | 2.48 | 28 | 52 | 4 |
| 24 | Right Middle Temporal Gyrus, temporooccipital part | 2.81 | 48 | −42 | 6 |
| 24 | Left Precuneus Cortex | 2.30 | −12 | −56 | 16 |
| 24 | Left Frontal Pole | 2.42 | −42 | 40 | 20 |
| 16 | Left Middle Temporal Gyrus, posterior division | 2.63 | −60 | −32 | −14 |
| 16 | Right Superior Temporal Gyrus, anterior division | 2.34 | 54 | −4 | −12 |
| 16 | Left Frontal Pole | 2.36 | −22 | 48 | −12 |
| 16 | Right Hippocampus | 4.96 | 24 | −26 | −8 |
| 16 | Right Frontal Pole | 2.21 | 26 | 62 | −8 |
| 16 | Left Hippocampus | 2.75 | −18 | −40 | −2 |
| 16 | Right Cingulate Gyrus, posterior division | 2.14 | 6 | −50 | 18 |
| 16 | Left Caudate | 2.45 | −12 | 2 | 20 |
| 8 | Left Brain-Stem | 2.23 | −12 | −18 | −38 |
| 8 | Right Inferior Temporal Gyrus, posterior division | 2.29 | 60 | −14 | −36 |
| 8 | Left Middle Temporal Gyrus, anterior division | 2.25 | −58 | 0 | −32 |
| 8 | Left Middle Temporal Gyrus, anterior division | 2.12 | −60 | −2 | −30 |
| 8 | Right Inferior Temporal Gyrus, posterior division | 2.25 | 52 | −32 | −28 |
| 8 | Right Middle Temporal Gyrus, posterior division | 2.17 | 60 | −14 | −26 |
| 8 | Left Frontal Medial Cortex | 2.14 | −2 | 46 | −24 |
| 8 | Left Temporal Fusiform Cortex, posterior division | 2.66 | −40 | −34 | −18 |
| 8 | Left Middle Temporal Gyrus, posterior division | 2.23 | −64 | −34 | −16 |
| 8 | Right Frontal Pole | 2.20 | 34 | 58 | −16 |
| 8 | Left Temporal Fusiform Cortex, posterior division | 2.19 | −36 | −36 | −14 |
| 8 | Left Frontal Pole | 2.14 | −48 | 46 | −14 |
| 8 | Left Frontal Pole | 2.27 | −22 | 66 | −14 |
| 8 | Right Middle Temporal Gyrus, posterior division | 2.18 | 70 | −18 | −10 |

| **Cluster Volume ($mm^3$)** | **Region** | ***t*** | ***x*** | ***y*** | ***z*** |
|:---:|:---|:---:|:---:|:---:|:---:|
| 8 | Right Middle Temporal Gyrus, posterior division | 2.28 | 56 | −26 | −8 |
| 8 | Right Thalamus | 2.47 | 22 | −30 | 0 |
| 8 | Left Cingulate Gyrus, posterior division | 2.12 | −6 | −46 | 14 |
| 8 | Right Precuneus Cortex | 2.48 | 14 | −52 | 16 |
| 8 | Right Cingulate Gyrus, posterior division | 2.87 | 8 | −38 | 26 |
| 8 | Right Angular Gyrus | 2.68 | 50 | −48 | 32 |
| 8 | Left Middle Frontal Gyrus | 2.30 | −42 | 24 | 34 |

*Note.* Abbreviations—BST, bed nucleus of the stria terminalis.

#### Table S13

*Descriptive Statistics for Clusters and Local Extrema Showing Greater Activation for the Certain-Threat Late ("Phasic") Regressor Relative to the Implicit Baseline (Whole-Brain FDR-Corrected, $q < 0.05$; 4-mm FWHM Smoothed Data)*

| Cluster Volume ($mm^3$) | Region | $t$ | $x$ | $y$ | $z$ |
|---|---|---|---|---|---|
| 330,248 | Right Frontal Operculum Cortex | 17.28 | 34 | 24 | 8 |
| | Left Frontal Orbital Cortex | 9.80 | −30 | 22 | −8 |
| | Right Insular Cortex | 10.17 | 38 | 20 | −8 |
| | Right Paracingulate Gyrus | 14.47 | 10 | 18 | 36 |
| | Right Middle Frontal Gyrus | 5.18 | 42 | 18 | 26 |
| | Left Frontal Operculum Cortex | 16.84 | −38 | 14 | 4 |
| | Left Putamen | 13.54 | −20 | 14 | −4 |
| | Left Insular Cortex | 14.74 | −42 | 12 | −2 |
| | Left Paracingulate Gyrus | 16.12 | −8 | 12 | 38 |
| | Left Inferior Frontal Gyrus, pars opercularis | 9.43 | −54 | 10 | 0 |
| | Left Cingulate Gyrus, anterior division | 16.48 | −6 | 10 | 40 |
| | Right Accumbens | 11.96 | 6 | 10 | −4 |
| | Right Cingulate Gyrus, anterior division | 17.19 | 8 | 10 | 40 |
| | Right Inferior Frontal Gyrus, pars opercularis | 9.04 | 58 | 10 | 6 |
| | Right Putamen | 15.46 | 20 | 8 | 0 |
| | Left Caudate | 15.52 | −6 | 6 | 0 |
| | Right Caudate | 16.10 | 8 | 6 | 4 |
| | Right Central Opercular Cortex | 11.61 | 48 | 6 | 0 |
| | Right Juxtapositional Lobule Cortex (formerly Supplementary Motor Cortex) | 17.48 | 8 | 4 | 56 |
| | Left Central Opercular Cortex | 12.14 | −50 | 2 | 2 |
| | Left Pallidum | 12.90 | −20 | 2 | 2 |
| | Left Precentral Gyrus | 12.99 | −48 | −4 | 52 |
| | Left Superior Frontal Gyrus | 15.02 | −10 | −6 | 70 |
| | Left Juxtapositional Lobule Cortex (formerly Supplementary Motor Cortex) | 15.54 | −4 | −8 | 66 |
| | Right Amygdala | 8.31 | 30 | −8 | −16 |
| | Left Planum Polare | 3.99 | −44 | −10 | −10 |
| | Left Amygdala | 10.24 | −26 | −10 | −12 |

| **Cluster Volume ($mm^3$)** | **Region** | $t$ | $x$ | $y$ | $z$ |
| --- | --- | --- | --- | --- | --- |
| | Right Superior Frontal Gyrus | 13.54 | 16 | −10 | 70 |
| | Right Amygdala | 10.88 | 28 | −10 | −12 |
| | Right Planum Polare | 4.26 | 40 | −10 | −10 |
| | Left Amygdala | 3.44 | −18 | −12 | −12 |
| | Right Pallidum | 2.77 | 22 | −14 | 0 |
| | Right Thalamus | 9.75 | 6 | −16 | 6 |
| | Right Heschls Gyrus (includes H1 and H2) | 6.63 | 52 | −18 | 8 |
| | Left Postcentral Gyrus | 10.58 | −62 | −22 | 26 |
| | Right Precentral Gyrus | 19.79 | 40 | −22 | 58 |
| | Left Cingulate Gyrus, posterior division | 10.59 | −12 | −24 | 40 |
| | Left Heschls Gyrus (includes H1 and H2) | 5.67 | −46 | −26 | 6 |
| | Left Thalamus | 12.33 | −4 | −26 | 0 |
| | Right Postcentral Gyrus | 21.90 | 34 | −26 | 54 |
| | Right Planum Temporale | 4.95 | 62 | −28 | 12 |
| | Right Parietal Operculum Cortex | 13.15 | 48 | −30 | 24 |
| | Left Parietal Operculum Cortex | 10.96 | −60 | −32 | 22 |
| | Left Planum Temporale | 4.69 | −50 | −32 | 8 |
| | Right Brain-Stem | 10.82 | 6 | −32 | −4 |
| | Left Brain-Stem | 13.77 | −6 | −34 | −8 |
| | Left Supramarginal Gyrus, anterior division | 8.61 | −56 | −38 | 34 |
| | Right Cingulate Gyrus, posterior division | 2.96 | 14 | −38 | 40 |
| | Right Superior Parietal Lobule | 11.58 | 24 | −40 | 60 |
| | Right Supramarginal Gyrus, posterior division | 9.63 | 62 | −42 | 22 |
| | Right Middle Temporal Gyrus, temporooccipital part | 3.83 | 56 | −44 | 4 |
| | Right Angular Gyrus | 7.54 | 60 | −46 | 30 |
| | Right Precuneus Cortex | 3.15 | 4 | −48 | 54 |
| | Left Supramarginal Gyrus, posterior division | 6.88 | −60 | −50 | 42 |
| | Left Superior Parietal Lobule | 5.43 | −30 | −50 | 40 |
| | Right Temporal Occipital Fusiform Cortex | 8.49 | 34 | −60 | −20 |
| 15,144 | Right Lateral Occipital Cortex, inferior division | 5.72 | 38 | −78 | −12 |
| | Right Lingual Gyrus | 9.03 | 10 | −86 | −8 |
| | Right Occipital Fusiform Gyrus | 8.62 | 20 | −86 | −6 |
| | Right Occipital Pole | 12.96 | 28 | −92 | 8 |
| 12,128 | Left Frontal Pole | 9.84 | −34 | 48 | 30 |

| Cluster Volume ($mm^3$) | Region | $t$ | $x$ | $y$ | $z$ |
|---|---|---|---|---|---|
| | Left Middle Frontal Gyrus | 6.25 | −28 | 36 | 30 |
| 8,928 | Right Frontal Pole | 9.39 | 34 | 46 | 32 |
| | Right Middle Frontal Gyrus | 5.58 | 32 | 32 | 34 |
| 7,528 | Left Occipital Fusiform Gyrus | 8.62 | −20 | −84 | −10 |
| | Left Lingual Gyrus | 8.90 | −8 | −84 | −8 |
| | Left Occipital Pole | 6.86 | −20 | −96 | 12 |
| 1,736 | Right Middle Temporal Gyrus, posterior division | 5.47 | 60 | −22 | −10 |
| | Right Superior Temporal Gyrus, posterior division | 3.54 | 62 | −22 | −2 |
| 1,640 | Left Cingulate Gyrus, anterior division | 6.03 | −4 | −14 | 30 |
| | Left Cingulate Gyrus, posterior division | 6.93 | −4 | −20 | 28 |
| | Right Cingulate Gyrus, posterior division | 6.58 | 4 | −22 | 28 |
| 1,040 | Right Precuneus Cortex | 6.63 | 14 | −70 | 40 |
| 960 | Left Precuneus Cortex | 7.26 | −10 | −70 | 40 |
| 680 | Left Frontal Pole | 4.16 | −24 | 66 | −12 |
| 528 | Left Frontal Pole | 3.85 | −26 | 38 | −12 |
| 480 | Left Precuneus Cortex | 4.23 | −10 | −48 | 56 |
| 440 | Right Middle Temporal Gyrus, temporooccipital part | 2.97 | 46 | −54 | 6 |
| | Right Lateral Occipital Cortex, inferior division | 3.37 | 44 | −70 | 4 |
| 376 | Right Hippocampus | 3.82 | 24 | −36 | −2 |
| 376 | Left Supramarginal Gyrus, posterior division | 2.52 | −56 | −48 | 12 |
| | Left Middle Temporal Gyrus, temporooccipital part | 3.33 | −50 | −52 | 10 |
| 304 | Left Middle Temporal Gyrus, anterior division | 2.92 | −58 | −4 | −34 |
| | Left Inferior Temporal Gyrus, anterior division | 3.32 | −46 | −8 | −42 |
| 232 | Left Hippocampus | 4.06 | −22 | −38 | 0 |
| 208 | Right Frontal Pole | 3.51 | 24 | 68 | −6 |
| 200 | Left Lateral Occipital Cortex, inferior division | 3.25 | −48 | −86 | −4 |
| 160 | Right Brain-Stem | 3.16 | 16 | −22 | −32 |
| 144 | Right Temporal Fusiform Cortex, posterior division | 4.20 | 34 | −16 | −32 |
| 136 | Left Lateral Occipital Cortex, inferior division | 4.32 | −40 | −74 | 4 |
| 88 | Left Lateral Occipital Cortex, inferior division | 2.62 | −42 | −90 | −6 |
| 88 | Right Precuneus Cortex | 3.00 | 10 | −58 | 56 |
| 80 | Left Inferior Temporal Gyrus, posterior division | 2.81 | −50 | −36 | −28 |
| 72 | Right Temporal Pole | 3.15 | 46 | 10 | −40 |
| 72 | Right Temporal Occipital Fusiform Cortex | 2.66 | 42 | −50 | −14 |

| **Cluster Volume ($mm^3$)** | **Region** | $t$ | $x$ | $y$ | $z$ |
| --- | --- | --- | --- | --- | --- |
| 72 | Left Middle Temporal Gyrus, posterior division | 2.99 | −58 | −26 | −12 |
| 64 | Right Inferior Temporal Gyrus, anterior division | 3.64 | 50 | −6 | −38 |
| 64 | Left Inferior Temporal Gyrus, posterior division | 4.00 | −56 | −34 | −18 |
| 64 | Right Lateral Occipital Cortex, inferior division | 3.01 | 54 | −72 | −12 |
| 64 | Left Superior Parietal Lobule | 3.05 | −20 | −48 | 66 |
| 56 | Right Frontal Pole | 2.92 | 26 | 64 | −14 |
| 48 | Right Middle Temporal Gyrus, anterior division | 3.28 | 58 | −4 | −34 |
| 48 | Right Hippocampus | 3.15 | 36 | −32 | −10 |
| 40 | Left Frontal Orbital Cortex | 2.84 | −22 | 28 | −22 |
| 40 | Right Hippocampus | 3.14 | 36 | −20 | −12 |
| 40 | Right Lateral Occipital Cortex, superior division | 3.12 | 26 | −78 | 30 |
| 40 | Left Angular Gyrus | 2.88 | −46 | −54 | 46 |
| 32 | Right Frontal Pole | 2.31 | 18 | 34 | −24 |
| 32 | Left Frontal Pole | 2.70 | −34 | 66 | −4 |
| 24 | Right Inferior Temporal Gyrus, posterior division | 2.70 | 50 | −34 | −22 |
| 24 | Left Amygdala | 2.54 | −32 | −2 | −20 |
| 24 | Left Middle Temporal Gyrus, posterior division | 2.46 | −66 | −32 | −20 |
| 24 | Left Inferior Temporal Gyrus, posterior division | 2.37 | −58 | −28 | −20 |
| 24 | Left Lateral Occipital Cortex, inferior division | 2.84 | −42 | −64 | 6 |
| 24 | Right Lateral Occipital Cortex, superior division | 2.64 | 28 | −72 | 26 |
| 24 | Left Postcentral Gyrus | 2.55 | −4 | −38 | 56 |
| 24 | Right Postcentral Gyrus | 2.59 | 6 | −34 | 62 |
| 16 | Right Inferior Temporal Gyrus, anterior division | 2.50 | 52 | −2 | −42 |
| 16 | Left Temporal Pole | 2.57 | −24 | 18 | −38 |
| 16 | Right Parahippocampal Gyrus, anterior division | 2.66 | 22 | −10 | −36 |
| 16 | Left Parahippocampal Gyrus, anterior division | 2.38 | −24 | −20 | −32 |
| 16 | Right Temporal Fusiform Cortex, posterior division | 2.62 | 42 | −32 | −26 |
| 16 | Left Hippocampus | 2.59 | −26 | −28 | −14 |
| 16 | Left Frontal Pole | 2.58 | −20 | 54 | −14 |
| 16 | Left Middle Temporal Gyrus, posterior division | 2.66 | −58 | −34 | −10 |
| 16 | Left Frontal Pole | 2.67 | −16 | 62 | −12 |
| 16 | Left Middle Temporal Gyrus, posterior division | 2.41 | −68 | −26 | −10 |
| 16 | Right Lateral Occipital Cortex, inferior division | 2.42 | 48 | −76 | −8 |
| 16 | Right Lateral Occipital Cortex, inferior division | 2.57 | 42 | −70 | −4 |

| **Cluster Volume ($mm^3$)** | **Region** | ***t*** | ***x*** | ***y*** | ***z*** |
|---|---|---|---|---|---|
| 16 | Left Frontal Pole | 3.29 | −44 | 36 | 4 |
| 16 | Left Lateral Occipital Cortex, inferior division | 2.41 | −48 | −64 | 6 |
| 16 | Left Lateral Occipital Cortex, inferior division | 2.69 | −58 | −62 | 8 |
| 8 | Right Temporal Pole | 2.22 | 42 | 6 | −40 |
| 8 | Right Brain-Stem | 2.42 | 16 | −22 | −38 |
| 8 | Right Temporal Pole | 2.50 | 22 | 18 | −38 |
| 8 | Left Brain-Stem | 2.58 | −4 | −20 | −36 |
| 8 | Left Inferior Temporal Gyrus, anterior division | 2.40 | −44 | −4 | −36 |
| 8 | Left Brain-Stem | 2.42 | −18 | −24 | −34 |
| 8 | Left Hippocampus | 2.22 | −28 | −8 | −24 |
| 8 | Right Inferior Temporal Gyrus, posterior division | 2.21 | 52 | −34 | −18 |
| 8 | Left Middle Temporal Gyrus, posterior division | 2.27 | −60 | −30 | −18 |
| 8 | Left Hippocampus | 2.33 | −34 | −16 | −16 |
| 8 | Left Frontal Orbital Cortex | 2.56 | −24 | 32 | −16 |
| 8 | Left Hippocampus | 2.41 | −36 | −22 | −14 |
| 8 | Left Hippocampus | 2.47 | −34 | −20 | −12 |
| 8 | Left Lateral Occipital Cortex, inferior division | 2.53 | −38 | −84 | −6 |
| 8 | Right Hippocampus | 2.67 | 30 | −40 | −2 |
| 8 | Right Frontal Pole | 2.23 | 40 | 48 | 2 |
| 8 | Right Inferior Frontal Gyrus, pars triangularis | 2.23 | 50 | 32 | 4 |
| 8 | Right Frontal Pole | 2.25 | 24 | 58 | 6 |
| 8 | Left Lateral Occipital Cortex, inferior division | 2.54 | −60 | −68 | 8 |
| 8 | Left Lateral Occipital Cortex, inferior division | 2.27 | −48 | −68 | 10 |
| 8 | Right Middle Temporal Gyrus, temporooccipital part | 2.34 | 46 | −54 | 12 |
| 8 | Left Superior Parietal Lobule | 2.63 | −28 | −48 | 54 |

**Table S14**

*Descriptive Statistics for Clusters and Local Extrema Showing Greater Activation for the Implicit Baseline Relative to the Certain-Threat Late ("Phasic") Regressor (Whole-Brain FDR-Corrected, q < 0.05; 4-mm FWHM Smoothed Data)*

| Cluster Volume ($mm^3$) | Region | $t$ | $x$ | $y$ | $z$ |
|---|---|---|---|---|---|
| 288,648 | Right Frontal Medial Cortex | 6.05 | 6 | 54 | −12 |
| | Left Frontal Medial Cortex | 6.69 | −4 | 52 | −12 |
| | Right Paracingulate Gyrus | 5.03 | 4 | 50 | 18 |
| | Left Paracingulate Gyrus | 5.41 | −10 | 46 | −6 |
| | Left Frontal Pole | 7.65 | −48 | 44 | −12 |
| | Left Cingulate Gyrus, anterior division | 2.82 | −8 | 44 | 8 |
| | Right Frontal Pole | 7.29 | 14 | 44 | 48 |
| | Right Cingulate Gyrus, anterior division | 3.30 | 2 | 40 | 6 |
| | Left Inferior Frontal Gyrus, pars triangularis | 6.15 | −54 | 34 | 12 |
| | Right Frontal Orbital Cortex | 4.84 | 44 | 30 | −12 |
| | Right Subcallosal Cortex | 4.08 | 4 | 26 | −16 |
| | Left Subcallosal Cortex | 4.29 | −2 | 24 | −26 |
| | Right Superior Frontal Gyrus | 10.84 | 26 | 24 | 50 |
| | Left Frontal Orbital Cortex | 6.25 | −42 | 22 | −16 |
| | Right Middle Frontal Gyrus | 9.61 | 30 | 20 | 54 |
| | Left Superior Frontal Gyrus | 8.13 | −26 | 18 | 52 |
| | Left Middle Frontal Gyrus | 6.00 | −38 | 10 | 54 |
| | Left Temporal Pole | 6.66 | −54 | 6 | −20 |
| | Right Temporal Pole | 7.12 | 56 | 6 | −22 |
| | Left Parahippocampal Gyrus, anterior division | 3.95 | −22 | 2 | −24 |
| | Right Amygdala | 3.46 | 24 | 2 | −20 |
| | Right Superior Temporal Gyrus, anterior division | 8.05 | 62 | 2 | −10 |
| | Right Planum Polare | 7.75 | 50 | 0 | −6 |
| | Left Middle Temporal Gyrus, anterior division | 8.19 | −52 | −2 | −18 |
| | Left Amygdala | 2.99 | −20 | −2 | −26 |
| | Right Middle Temporal Gyrus, anterior division | 6.65 | 60 | −2 | −16 |
| | Left Superior Temporal Gyrus, anterior division | 7.91 | −60 | −6 | −8 |
| | Left Amygdala | 3.85 | −22 | −6 | −22 |
| | Right Insular Cortex | 4.17 | 38 | −6 | 12 |

| Cluster Volume ($mm^3$) | Region | $t$ | $x$ | $y$ | $z$ |
| --- | --- | --- | --- | --- | --- |
| | Right Parahippocampal Gyrus, anterior division | 3.94 | 18 | −8 | −28 |
| | Right Central Opercular Cortex | 3.41 | 48 | −8 | 16 |
| | Left Planum Polare | 5.02 | −48 | −10 | 0 |
| | Right Amygdala | 3.66 | 18 | −10 | −18 |
| | Right Planum Temporale | 7.59 | 66 | −10 | 6 |
| | Right Postcentral Gyrus | 6.93 | 66 | −12 | 34 |
| | Right Middle Temporal Gyrus, posterior division | 4.40 | 62 | −14 | −22 |
| | Left Middle Temporal Gyrus, posterior division | 5.89 | −58 | −16 | −8 |
| | Left Planum Temporale | 6.53 | −64 | −18 | 10 |
| | Right Hippocampus | 6.77 | 20 | −20 | −18 |
| | Left Brain-Stem | 2.98 | −14 | −22 | −22 |
| | Left Superior Temporal Gyrus, posterior division | 4.50 | −68 | −24 | 2 |
| | Left Temporal Fusiform Cortex, posterior division | 6.43 | −34 | −24 | −24 |
| | Right Precentral Gyrus | 5.16 | 6 | −24 | 80 |
| | Right Inferior Temporal Gyrus, posterior division | 2.80 | 46 | −24 | −24 |
| | Right Supramarginal Gyrus, anterior division | 2.85 | 60 | −24 | 48 |
| | Left Hippocampus | 7.36 | −20 | −28 | −12 |
| | Left Precentral Gyrus | 5.21 | −10 | −28 | 80 |
| | Right Thalamus | 3.84 | 20 | −30 | −4 |
| | Right Brain-Stem | 3.52 | 16 | −32 | −28 |
| | Left Parahippocampal Gyrus, posterior division | 11.81 | −32 | −36 | −14 |
| | Left Thalamus | 4.28 | −8 | −36 | 4 |
| | Right Parahippocampal Gyrus, posterior division | 11.53 | 22 | −38 | −14 |
| | Right Temporal Fusiform Cortex, posterior division | 6.76 | 30 | −38 | −22 |
| | Left Postcentral Gyrus | 6.70 | −2 | −42 | 68 |
| | Right Lingual Gyrus | 14.64 | 14 | −44 | −2 |
| | Left Lingual Gyrus | 14.07 | −14 | −46 | −4 |
| | Right Cingulate Gyrus, posterior division | 9.55 | 2 | −50 | 16 |
| | Left Cingulate Gyrus, posterior division | 9.44 | −2 | −52 | 16 |
| | Right Temporal Occipital Fusiform Cortex | 10.05 | 28 | −52 | −8 |
| | Left Middle Temporal Gyrus, temporooccipital part | 5.13 | −58 | −54 | −8 |
| | Left Temporal Occipital Fusiform Cortex | 10.92 | −24 | −56 | −10 |
| | Right Angular Gyrus | 6.45 | 46 | −56 | 26 |
| | Left Inferior Temporal Gyrus, temporooccipital part | 6.10 | −56 | −58 | −10 |

| **Cluster Volume ($mm^3$)** | **Region** | ***t*** | ***x*** | ***y*** | ***z*** |
| --- | --- | --- | --- | --- | --- |
| | Left Angular Gyrus | 5.99 | −44 | −58 | 26 |
| | Left Superior Parietal Lobule | 5.65 | −24 | −58 | 62 |
| | Left Precuneus Cortex | 10.99 | −6 | −68 | 20 |
| | Left Occipital Fusiform Gyrus | 6.54 | −24 | −70 | −12 |
| | Right Precuneus Cortex | 13.99 | 0 | −70 | 22 |
| | Left Lateral Occipital Cortex, superior division | 9.73 | −42 | −74 | 32 |
| | Right Supracalcarine Cortex | 16.86 | 2 | −74 | 12 |
| | Right Lateral Occipital Cortex, inferior division | 8.01 | 48 | −76 | 12 |
| | Right Intracalcarine Cortex | 17.52 | 14 | −78 | 8 |
| | Left Intracalcarine Cortex | 16.15 | −10 | −80 | 6 |
| | Right Cuneal Cortex | 13.51 | 2 | −82 | 36 |
| | Right Lateral Occipital Cortex, superior division | 9.84 | 16 | −82 | 46 |
| | Left Lateral Occipital Cortex, inferior division | 7.94 | −40 | −84 | 10 |
| | Right Occipital Pole | 6.23 | 22 | −90 | 34 |
| | Left Occipital Pole | 11.86 | −6 | −92 | 32 |
| 4,568 | Left Postcentral Gyrus | 7.58 | −50 | −16 | 56 |
| 2,600 | Right Middle Temporal Gyrus, posterior division | 3.61 | 70 | −38 | 0 |
| | Right Middle Temporal Gyrus, temporooccipital part | 6.10 | 58 | −44 | −8 |
| | Right Inferior Temporal Gyrus, temporooccipital part | 2.84 | 58 | −52 | −16 |
| 1,416 | Left Postcentral Gyrus | 5.89 | −64 | −8 | 28 |
| 648 | Right Subcallosal Cortex | 5.78 | 0 | 14 | −8 |
| 240 | Right Frontal Orbital Cortex | 3.51 | 16 | 16 | −24 |
| 224 | Right Temporal Fusiform Cortex, anterior division | 2.32 | 38 | −6 | −34 |
| | Right Temporal Fusiform Cortex, posterior division | 3.76 | 42 | −12 | −26 |
| 208 | Right Lateral Occipital Cortex, superior division | 3.00 | 18 | −60 | 66 |
| 192 | Right Brain-Stem | 4.40 | 0 | −38 | −24 |
| | Left Brain-Stem | 3.56 | −2 | −40 | −26 |
| 184 | Right Frontal Pole | 3.39 | 14 | 56 | −20 |
| 152 | Right Lateral Occipital Cortex, inferior division | 3.65 | 44 | −78 | −18 |
| 112 | Left Temporal Fusiform Cortex, anterior division | 3.71 | −36 | −8 | −44 |
| 112 | Left Insular Cortex | 4.26 | −36 | −8 | 12 |
| 104 | Right Brain-Stem | 3.67 | 0 | −34 | −64 |
| 104 | Right Postcentral Gyrus | 3.64 | 18 | −32 | 78 |
| 96 | Left Central Opercular Cortex | 3.49 | −44 | −12 | 18 |

| **Cluster Volume ($mm^3$)** | **Region** | $t$ | $x$ | $y$ | $z$ |
|---|---|---|---|---|---|
| 88 | Right Brain-Stem | 4.11 | 0 | −44 | −52 |
| 72 | Right Occipital Fusiform Gyrus | 2.77 | 44 | −66 | −18 |
| 64 | Right Temporal Pole | 3.17 | 26 | 14 | −40 |
| 64 | Right Temporal Fusiform Cortex, anterior division | 3.59 | 30 | −2 | −38 |
| 64 | Right Superior Temporal Gyrus, posterior division | 3.07 | 70 | −28 | 2 |
| 64 | Left Insular Cortex | 3.50 | −38 | −6 | 4 |
| 56 | Right Inferior Temporal Gyrus, posterior division | 2.98 | 56 | −24 | −28 |
| 56 | Right Frontal Pole | 3.05 | 6 | 68 | −16 |
| 48 | Left Hippocampus | 2.77 | −30 | −14 | −24 |
| 48 | Left Frontal Orbital Cortex | 2.57 | −12 | 10 | −22 |
| 48 | Right Frontal Pole | 3.41 | 20 | 44 | −18 |
| 48 | Left Postcentral Gyrus | 3.40 | −24 | −38 | 58 |
| 40 | Left Frontal Pole | 3.07 | −20 | 60 | −8 |
| 40 | Right Thalamus | 2.60 | 18 | −30 | 2 |
| 40 | Right Inferior Frontal Gyrus, pars opercularis | 3.09 | 52 | 14 | 22 |
| 32 | Left Occipital Pole | 2.79 | −14 | −104 | −10 |
| 32 | Right Frontal Pole | 2.59 | 24 | 70 | 4 |
| 24 | Right Temporal Pole | 2.62 | 24 | 14 | −46 |
| 24 | Left Parahippocampal Gyrus, anterior division | 2.93 | −24 | −16 | −34 |
| 24 | Left Temporal Fusiform Cortex, anterior division | 2.65 | −30 | −6 | −36 |
| 24 | Left Inferior Temporal Gyrus, posterior division | 2.84 | −46 | −18 | −34 |
| 24 | Left Inferior Temporal Gyrus, posterior division | 3.47 | −48 | −30 | −24 |
| 24 | Right Occipital Fusiform Gyrus | 3.39 | 20 | −86 | −18 |
| 16 | Right Temporal Pole | 2.84 | 40 | 8 | −46 |
| 16 | Right Inferior Temporal Gyrus, anterior division | 2.86 | 46 | −2 | −42 |
| 16 | Right Temporal Fusiform Cortex, anterior division | 2.61 | 26 | −2 | −44 |
| 16 | Left Temporal Pole | 2.49 | −24 | 8 | −42 |
| 16 | Left Parahippocampal Gyrus, anterior division | 2.42 | −20 | 0 | −34 |
| 16 | Left Frontal Orbital Cortex | 2.38 | −20 | 14 | −26 |
| 16 | Right Frontal Medial Cortex | 2.65 | 10 | 34 | −20 |
| 16 | Left Frontal Orbital Cortex | 2.50 | −28 | 34 | −22 |
| 16 | Left Subcallosal Cortex | 3.30 | −10 | 28 | −20 |
| 16 | Right Inferior Temporal Gyrus, temporooccipital part | 2.33 | 54 | −44 | −18 |
| 16 | Right Amygdala | 2.85 | 12 | −8 | −16 |

| **Cluster Volume ($mm^3$)** | **Region** | ***t*** | ***x*** | ***y*** | ***z*** |
| --- | --- | --- | --- | --- | --- |
| 16 | Right Subcallosal Cortex | 2.74 | 10 | 20 | −14 |
| 16 | Left Putamen | 2.90 | −32 | −12 | −6 |
| 16 | Left Pallidum | 2.94 | −24 | −16 | −4 |
| 16 | Left Frontal Pole | 2.45 | −22 | 60 | 0 |
| 16 | Right Lateral Occipital Cortex, superior division | 2.38 | 18 | −66 | 54 |
| 8 | Left Brain-Stem | 2.74 | −8 | −36 | −60 |
| 8 | Left Brain-Stem | 2.31 | −4 | −32 | −60 |
| 8 | Right Temporal Pole | 2.37 | 24 | 4 | −46 |
| 8 | Right Temporal Fusiform Cortex, posterior division | 2.30 | 34 | −12 | −44 |
| 8 | Left Inferior Temporal Gyrus, posterior division | 2.34 | −56 | −40 | −28 |
| 8 | Right Frontal Pole | 2.33 | 4 | 60 | −26 |
| 8 | Left Temporal Fusiform Cortex, posterior division | 2.41 | −42 | −32 | −24 |
| 8 | Left Inferior Temporal Gyrus, temporooccipital part | 2.30 | −58 | −46 | −22 |
| 8 | Left Frontal Orbital Cortex | 2.43 | −26 | 22 | −22 |
| 8 | Right Frontal Pole | 2.83 | 14 | 44 | −22 |
| 8 | Right Frontal Pole | 2.73 | 16 | 40 | −20 |
| 8 | Right Middle Temporal Gyrus, posterior division | 2.57 | 48 | −16 | −14 |
| 8 | Right Frontal Pole | 2.33 | 34 | 58 | −14 |
| 8 | Left Frontal Pole | 2.78 | −12 | 60 | −14 |
| 8 | Left Frontal Pole | 2.49 | −28 | 58 | −10 |
| 8 | Left Occipital Fusiform Gyrus | 2.40 | −30 | −76 | −8 |
| 8 | Right Frontal Pole | 2.38 | 30 | 64 | −6 |
| 8 | Right Lateral Occipital Cortex, inferior division | 2.51 | 54 | −68 | −4 |
| 8 | Left Paracingulate Gyrus | 2.34 | −12 | 52 | 4 |
| 8 | Right Thalamus | 2.52 | 12 | −32 | 10 |
| 8 | Right Frontal Pole | 2.43 | 38 | 38 | 10 |
| 8 | Left Central Opercular Cortex | 2.56 | −40 | −18 | 20 |
| 8 | Right Supramarginal Gyrus, anterior division | 2.32 | 56 | −34 | 50 |
| 8 | Right Superior Frontal Gyrus | 2.37 | 12 | 22 | 60 |
| 8 | Left Precuneus Cortex | 2.40 | −8 | −56 | 66 |

**Table S15**

*Descriptive Statistics for Clusters and Local Extrema Showing Greater Activation for the Certain-Threat Early Regressor Relative to the Implicit Baseline (Whole-Brain FDR-Corrected, $q < 0.05$; 4-mm FWHM Smoothed Data)*

| Cluster Volume ($mm^3$) | Region | $t$ | $x$ | $y$ | $z$ |
| --- | --- | --- | --- | --- | --- |
| 57,504 | Right Inferior Temporal Gyrus, temporooccipital part | 5.25 | 50 | −54 | −22 |
| | Right Temporal Occipital Fusiform Cortex | 5.01 | 24 | −56 | −16 |
| | Left Occipital Fusiform Gyrus | 9.63 | −32 | −68 | −20 |
| | Right Lingual Gyrus | 4.32 | 16 | −68 | −12 |
| | Left Lingual Gyrus | 5.34 | −12 | −70 | −12 |
| | Right Lateral Occipital Cortex, inferior division | 3.08 | 46 | −78 | −12 |
| 16,592 | Right Frontal Pole | 6.15 | 50 | 46 | −2 |
| | Right Frontal Orbital Cortex | 3.51 | 50 | 32 | −10 |
| | Right Inferior Frontal Gyrus, pars triangularis | 4.33 | 56 | 26 | 2 |
| | Right Inferior Frontal Gyrus, pars opercularis | 3.68 | 58 | 20 | 16 |
| | Right Temporal Pole | 2.96 | 54 | 18 | −16 |
| | Right Frontal Operculum Cortex | 5.94 | 48 | 14 | −2 |
| 14,280 | Right Supramarginal Gyrus, posterior division | 6.98 | 60 | −40 | 36 |
| | Right Angular Gyrus | 5.85 | 48 | −48 | 56 |
| | Right Lateral Occipital Cortex, superior division | 5.72 | 8 | −66 | 64 |
| | Left Precuneus Cortex | 3.68 | −4 | −68 | 62 |
| | Right Precuneus Cortex | 4.99 | 2 | −72 | 54 |
| | Left Cuneal Cortex | 5.57 | −6 | −82 | 42 |
| | Left Lateral Occipital Cortex, superior division | 2.89 | −16 | −84 | 36 |
| 8,104 | Left Supramarginal Gyrus, posterior division | 7.04 | −56 | −48 | 44 |
| | Left Angular Gyrus | 5.60 | −50 | −56 | 50 |
| | Left Lateral Occipital Cortex, superior division | 4.87 | −46 | −60 | 48 |
| 7,888 | Left Frontal Pole | 5.75 | −38 | 56 | −10 |
| 2,960 | Right Superior Frontal Gyrus | 7.82 | 6 | 18 | 68 |
| 2,752 | Right Frontal Orbital Cortex | 2.99 | 24 | 12 | −16 |
| | Right Putamen | 5.93 | 28 | 8 | 4 |
| 1,512 | Left Inferior Frontal Gyrus, pars opercularis | 3.29 | −54 | 16 | 0 |
| | Left Frontal Operculum Cortex | 5.38 | −46 | 16 | −4 |
| | Left Central Opercular Cortex | 3.25 | −40 | 6 | 10 |

| Cluster Volume ($mm^3$) | Region | $t$ | $x$ | $y$ | $z$ |
|---|---|---|---|---|---|
| 1,328 | Right Brain-Stem | 4.87 | 10 | −38 | −56 |
| | Left Brain-Stem | 4.37 | −6 | −46 | −62 |
| 1,176 | Right Caudate | 6.72 | 18 | −4 | 24 |
| 984 | Left Middle Frontal Gyrus | 4.45 | −34 | 30 | 40 |
| 976 | Left Caudate | 7.57 | −16 | 2 | 22 |
| 824 | Right Middle Temporal Gyrus, posterior division | 3.81 | 58 | −32 | −14 |
| | Right Inferior Temporal Gyrus, temporooccipital part | 4.02 | 62 | −46 | −16 |
| 616 | Right Amygdala | 5.47 | 30 | −8 | −16 |
| | Right Amygdala | 4.00 | 24 | −10 | −12 |
| | Right Putamen | 5.22 | 32 | −12 | −8 |
| 456 | Left Amygdala | 5.11 | −26 | −12 | −14 |
| | Left Putamen | 6.09 | −32 | −16 | −8 |
| 432 | Right Middle Frontal Gyrus | 3.87 | 44 | 26 | 44 |
| 392 | Left Putamen | 3.78 | −28 | 4 | 6 |
| 368 | Left Middle Temporal Gyrus, posterior division | 3.35 | −62 | −38 | −10 |
| | Left Inferior Temporal Gyrus, posterior division | 4.58 | −56 | −38 | −16 |
| 280 | Right Frontal Medial Cortex | 4.26 | 2 | 34 | −30 |
| 280 | Right Cuneal Cortex | 3.61 | 2 | −88 | 34 |
| | Right Occipital Pole | 6.30 | 2 | −92 | 26 |
| 256 | Right Frontal Pole | 4.05 | 10 | 40 | 56 |
| 248 | Right Middle Frontal Gyrus | 3.25 | 48 | 12 | 48 |
| 216 | Right Hippocampus | 4.21 | 36 | −32 | −6 |
| 200 | Right Brain-Stem | 3.98 | 12 | −26 | −16 |
| 200 | Right Superior Temporal Gyrus, posterior division | 3.78 | 48 | −24 | −4 |
| | Right Middle Temporal Gyrus, posterior division | 3.44 | 50 | −26 | −8 |
| 176 | Left Putamen | 3.80 | −30 | 4 | −4 |
| 152 | Right Brain-Stem | 4.35 | 0 | −38 | −30 |
| 136 | Right Brain-Stem | 4.14 | 0 | −36 | −18 |
| 120 | Right Planum Polare | 3.55 | 42 | 2 | −16 |
| | Right Insular Cortex | 4.00 | 38 | −2 | −8 |
| 120 | Left Putamen | 3.80 | −24 | 14 | −2 |
| 112 | Left Lateral Occipital Cortex, inferior division | 3.21 | −50 | −82 | −2 |
| 112 | Right Frontal Pole | 3.35 | 8 | 62 | 28 |
| 104 | Right Middle Temporal Gyrus, posterior division | 3.79 | 60 | −24 | −8 |

| **Cluster Volume ($mm^3$)** | **Region** | ***t*** | ***x*** | ***y*** | ***z*** |
|---|---|---|---|---|---|
| 88 | Right Middle Temporal Gyrus, temporooccipital part | 3.56 | 66 | −52 | −8 |
| 80 | Left Frontal Pole | 3.33 | −26 | 60 | −8 |
| 80 | Right Middle Frontal Gyrus | 3.37 | 42 | 6 | 60 |
| 72 | Left Brain-Stem | 3.63 | −2 | −44 | −44 |
| 72 | Right Temporal Pole | 3.43 | 32 | 6 | −20 |
| 72 | Right Middle Temporal Gyrus, temporooccipital part | 3.16 | 66 | −40 | −10 |
| 64 | Left Insular Cortex | 3.38 | −38 | 2 | −16 |
| 64 | Right Superior Temporal Gyrus, posterior division | 3.73 | 58 | −18 | −4 |
| 64 | Right Putamen | 3.59 | 30 | −20 | 4 |
| 64 | Left Middle Frontal Gyrus | 2.95 | −40 | 16 | 50 |
| 56 | Left Caudate | 4.02 | −18 | 16 | 12 |
| 48 | Left Brain-Stem | 3.28 | −10 | −40 | −52 |
| 48 | Left Temporal Pole | 3.67 | −26 | 18 | −32 |
| 48 | Right Thalamus | 4.09 | 14 | −34 | 8 |
| 48 | Right Thalamus | 3.21 | 8 | −30 | 12 |
| 48 | Right Frontal Pole | 3.07 | 36 | 38 | 42 |
| 32 | Right Brain-Stem | 2.90 | 0 | −32 | −60 |
| 32 | Right Temporal Pole | 3.45 | 22 | 16 | −38 |
| 32 | Left Brain-Stem | 2.94 | −10 | −38 | −26 |
| 32 | Left Hippocampus | 3.91 | −34 | −28 | −8 |
| 32 | Right Planum Polare | 3.38 | 48 | −8 | −6 |
| 32 | Left Thalamus | 3.00 | −22 | −34 | −2 |
| 32 | Right Precentral Gyrus | 3.15 | 56 | 4 | 8 |
| 24 | Right Temporal Pole | 2.81 | 32 | 24 | −34 |
| 24 | Right Insular Cortex | 3.06 | 36 | 14 | −6 |
| 24 | Right Hippocampus | 4.19 | 24 | −32 | −4 |
| 24 | Right Putamen | 3.11 | 26 | −8 | 10 |
| 24 | Left Putamen | 2.98 | −28 | −6 | 12 |
| 24 | Right Frontal Pole | 3.08 | 32 | 50 | 10 |
| 24 | Right Central Opercular Cortex | 3.14 | 36 | 6 | 14 |
| 24 | Right Middle Frontal Gyrus | 3.23 | 42 | 30 | 36 |
| 24 | Right Lateral Occipital Cortex, superior division | 2.79 | 38 | −64 | 44 |
| 24 | Left Superior Frontal Gyrus | 3.06 | −4 | 38 | 50 |
| 24 | Right Middle Frontal Gyrus | 2.97 | 46 | 4 | 56 |

| **Cluster Volume ($mm^3$)** | **Region** | $t$ | $x$ | $y$ | $z$ |
| --- | --- | --- | --- | --- | --- |
| 16 | Right Temporal Fusiform Cortex, posterior division | 2.88 | 40 | –20 | –32 |
| 16 | Left Inferior Temporal Gyrus, temporooccipital part | 3.16 | –60 | –48 | –24 |
| 16 | Right Amygdala | 2.83 | 16 | –2 | –16 |
| 16 | Right Insular Cortex | 2.86 | 36 | 8 | –4 |
| 16 | Right Frontal Pole | 2.70 | 20 | 58 | –6 |
| 16 | Right Pallidum | 2.92 | 22 | –10 | –2 |
| 16 | Left Pallidum | 3.25 | –20 | –12 | –4 |
| 16 | Left Frontal Pole | 2.74 | –18 | 58 | 24 |
| 16 | Left Frontal Pole | 2.75 | –12 | 58 | 26 |
| 16 | Right Middle Frontal Gyrus | 2.68 | 32 | 30 | 34 |
| 16 | Right Frontal Pole | 2.74 | 34 | 46 | 36 |
| 16 | Right Angular Gyrus | 2.75 | 40 | –56 | 44 |
| 16 | Right Lateral Occipital Cortex, superior division | 3.01 | 20 | –60 | 66 |
| 8 | Right Brain-Stem | 3.43 | 4 | –44 | –68 |
| 8 | Right Parahippocampal Gyrus, anterior division | 2.84 | 20 | –10 | –36 |
| 8 | Left Inferior Temporal Gyrus, posterior division | 2.68 | –54 | –26 | –30 |
| 8 | Left Inferior Temporal Gyrus, posterior division | 2.69 | –62 | –24 | –30 |
| 8 | Left Frontal Pole | 3.22 | –18 | 38 | –20 |
| 8 | Left Brain-Stem | 2.83 | –14 | –24 | –18 |
| 8 | Left Frontal Pole | 2.73 | –22 | 44 | –18 |
| 8 | Right Amygdala | 2.97 | 20 | –2 | –16 |
| 8 | Left Insular Cortex | 3.13 | –36 | 4 | –10 |
| 8 | Left Frontal Pole | 2.66 | –18 | 60 | –8 |
| 8 | Right Pallidum | 2.64 | 14 | 4 | 2 |
| 8 | Right Occipital Pole | 2.63 | 2 | –100 | 4 |
| 8 | Right Middle Temporal Gyrus, temporooccipital part | 2.74 | 52 | –44 | 4 |
| 8 | Right Caudate | 2.67 | 18 | 18 | 4 |
| 8 | Left Inferior Frontal Gyrus, pars triangularis | 2.97 | –50 | 22 | 14 |
| 8 | Right Parietal Operculum Cortex | 2.70 | 36 | –22 | 22 |
| 8 | Left Frontal Pole | 3.11 | –38 | 42 | 24 |
| 8 | Right Middle Frontal Gyrus | 2.70 | 36 | 30 | 34 |
| 8 | Left Superior Frontal Gyrus | 2.72 | –6 | 36 | 46 |

#### Table S16

*Descriptive Statistics for Clusters and Local Extrema Showing Greater Activation for the Implicit Baseline Relative to the Certain-Threat Early Regressor (Whole-Brain FDR-Corrected, $q < 0.05$; 4-mm FWHM Smoothed Data)*

| Cluster Volume ($mm^3$) | Region | $t$ | $x$ | $y$ | $z$ |
|---|---|---|---|---|---|
| 403,440 | Left Frontal Pole | 8.85 | −2 | 64 | 4 |
| | Right Frontal Pole | 12.65 | 0 | 64 | −8 |
| | Left Paracingulate Gyrus | 8.23 | −6 | 46 | −8 |
| | Right Frontal Medial Cortex | 8.81 | 0 | 46 | −12 |
| | Left Frontal Medial Cortex | 8.34 | −2 | 42 | −14 |
| | Right Paracingulate Gyrus | 8.83 | 0 | 42 | −10 |
| | Right Cingulate Gyrus, anterior division | 8.29 | 2 | 42 | 6 |
| | Left Cingulate Gyrus, anterior division | 7.25 | −2 | 40 | −2 |
| | Left Superior Frontal Gyrus | 7.37 | −26 | 32 | 52 |
| | Left Inferior Frontal Gyrus, pars triangularis | 4.74 | −46 | 28 | 18 |
| | Left Caudate | 9.10 | −10 | 20 | −2 |
| | Right Accumbens | 10.16 | 10 | 20 | −4 |
| | Right Temporal Pole | 4.82 | 38 | 18 | −32 |
| | Right Superior Frontal Gyrus | 2.72 | 8 | 16 | 54 |
| | Right Putamen | 6.78 | 16 | 16 | −10 |
| | Left Middle Frontal Gyrus | 4.51 | −54 | 14 | 34 |
| | Left Inferior Frontal Gyrus, pars opercularis | 5.90 | −42 | 14 | 26 |
| | Left Frontal Orbital Cortex | 5.44 | −24 | 14 | −20 |
| | Left Subcallosal Cortex | 11.39 | −4 | 14 | −6 |
| | Right Insular Cortex | 3.33 | 38 | 14 | −16 |
| | Right Caudate | 7.36 | 6 | 12 | 2 |
| | Right Frontal Orbital Cortex | 5.99 | 16 | 12 | −18 |
| | Left Temporal Pole | 6.15 | −48 | 10 | −24 |
| | Left Accumbens | 9.85 | −12 | 10 | −12 |
| | Right Subcallosal Cortex | 7.16 | 10 | 10 | −16 |
| | Left Superior Temporal Gyrus, anterior division | 7.44 | −58 | 0 | −12 |
| | Left Temporal Fusiform Cortex, anterior division | 3.57 | −38 | 0 | −40 |
| | Left Amygdala | 2.67 | −28 | 0 | −28 |
| | Left Inferior Temporal Gyrus, anterior division | 2.75 | −44 | −2 | −46 |

| Cluster Volume ($mm^3$) | Region | $t$ | $x$ | $y$ | $z$ |
|---|---|---|---|---|---|
| | Right Middle Frontal Gyrus | 6.01 | 38 | −2 | 52 |
| | Left Pallidum | 3.80 | −20 | −6 | 0 |
| | Right Middle Temporal Gyrus, anterior division | 6.47 | 60 | −6 | −20 |
| | Left Middle Temporal Gyrus, anterior division | 9.44 | −62 | −8 | −10 |
| | Right Temporal Fusiform Cortex, anterior division | 2.80 | 36 | −8 | −38 |
| | Left Putamen | 3.17 | −30 | −10 | −2 |
| | Right Middle Temporal Gyrus, posterior division | 4.12 | 68 | −10 | −20 |
| | Left Juxtapositional Lobule Cortex (formerly Supplementary Motor Cortex) | 8.48 | −4 | −12 | 56 |
| | Right Juxtapositional Lobule Cortex (formerly Supplementary Motor Cortex) | 6.23 | 4 | −12 | 66 |
| | Right Thalamus | 6.76 | 6 | −14 | 12 |
| | Left Middle Temporal Gyrus, posterior division | 4.07 | −68 | −16 | −16 |
| | Left Heschls Gyrus (includes H1 and H2) | 2.71 | −46 | −16 | 4 |
| | Left Parahippocampal Gyrus, anterior division | 2.89 | −30 | −16 | −34 |
| | Left Amygdala | 2.82 | −20 | −16 | −14 |
| | Left Thalamus | 8.48 | −4 | −16 | 12 |
| | Right Parahippocampal Gyrus, anterior division | 6.50 | 20 | −18 | −22 |
| | Left Hippocampus | 6.87 | −20 | −20 | −20 |
| | Right Inferior Temporal Gyrus, posterior division | 2.81 | 46 | −20 | −30 |
| | Left Central Opercular Cortex | 7.33 | −46 | −22 | 14 |
| | Left Planum Polare | 3.34 | −40 | −24 | 0 |
| | Left Insular Cortex | 7.45 | −34 | −24 | 16 |
| | Right Precentral Gyrus | 10.01 | 6 | −26 | 56 |
| | Right Hippocampus | 9.31 | 24 | −26 | −8 |
| | Left Postcentral Gyrus | 12.26 | −30 | −28 | 58 |
| | Left Precentral Gyrus | 11.55 | −28 | −28 | 64 |
| | Left Brain-Stem | 7.80 | −6 | −30 | −4 |
| | Right Brain-Stem | 7.42 | 8 | −30 | −4 |
| | Right Supramarginal Gyrus, anterior division | 2.91 | 56 | −30 | 46 |
| | Left Parietal Operculum Cortex | 5.77 | −48 | −32 | 18 |
| | Left Supramarginal Gyrus, anterior division | 3.08 | −46 | −32 | 44 |
| | Right Temporal Fusiform Cortex, posterior division | 5.51 | 32 | −32 | −18 |
| | Left Parahippocampal Gyrus, posterior division | 7.45 | −26 | −34 | −18 |

| Cluster Volume ($mm^3$) | Region | $t$ | $x$ | $y$ | $z$ |
|---|---|---|---|---|---|
| | Right Parahippocampal Gyrus, posterior division | 6.83 | 22 | −34 | −18 |
| | Right Postcentral Gyrus | 9.89 | 0 | −36 | 64 |
| | Left Superior Temporal Gyrus, posterior division | 6.22 | −56 | −38 | 6 |
| | Right Supramarginal Gyrus, posterior division | 4.62 | 50 | −40 | 16 |
| | Left Temporal Fusiform Cortex, posterior division | 5.01 | −34 | −42 | −20 |
| | Left Supramarginal Gyrus, posterior division | 4.39 | −58 | −44 | 14 |
| | Left Middle Temporal Gyrus, temporooccipital part | 5.26 | −56 | −50 | 8 |
| | Left Cingulate Gyrus, posterior division | 9.47 | −4 | −50 | 16 |
| | Right Cingulate Gyrus, posterior division | 10.68 | 4 | −50 | 18 |
| | Right Superior Parietal Lobule | 4.37 | 28 | −50 | 50 |
| | Left Superior Parietal Lobule | 6.38 | −28 | −52 | 48 |
| | Left Precuneus Cortex | 4.49 | −20 | −52 | 4 |
| | Right Angular Gyrus | 6.51 | 44 | −52 | 22 |
| | Left Lingual Gyrus | 8.97 | −8 | −54 | 2 |
| | Left Angular Gyrus | 6.39 | −60 | −58 | 14 |
| | Left Inferior Temporal Gyrus, temporooccipital part | 4.33 | −56 | −58 | −16 |
| | Right Temporal Occipital Fusiform Cortex | 6.74 | 32 | −58 | −14 |
| | Right Middle Temporal Gyrus, temporooccipital part | 4.04 | 52 | −58 | 10 |
| | Left Temporal Occipital Fusiform Cortex | 4.44 | −38 | −60 | −16 |
| | Right Precuneus Cortex | 14.19 | 0 | −68 | 18 |
| | Right Lateral Occipital Cortex, inferior division | 6.51 | 54 | −68 | 4 |
| | Right Occipital Fusiform Gyrus | 12.56 | 28 | −70 | −10 |
| | Right Lateral Occipital Cortex, superior division | 6.43 | 54 | −70 | 24 |
| | Left Lateral Occipital Cortex, inferior division | 5.99 | −44 | −74 | 2 |
| | Left Occipital Fusiform Gyrus | 10.70 | −28 | −76 | −8 |
| | Left Intracalcarine Cortex | 18.02 | −10 | −76 | 10 |
| | Left Lateral Occipital Cortex, superior division | 8.33 | −38 | −80 | 40 |
| | Right Lingual Gyrus | 8.03 | 16 | −80 | −10 |
| | Right Intracalcarine Cortex | 19.34 | 14 | −82 | 4 |
| | Right Occipital Pole | 17.35 | 12 | −90 | −2 |
| | Left Occipital Pole | 14.80 | −10 | −94 | −4 |
| 7,912 | Left Brain-Stem | 5.93 | −4 | −30 | −36 |
| | Right Brain-Stem | 4.65 | 2 | −30 | −42 |
| 5,704 | Right Frontal Pole | 4.87 | 26 | 40 | 46 |

| **Cluster Volume ($mm^3$)** | **Region** | ***t*** | ***x*** | ***y*** | ***z*** |
|---|---|---|---|---|---|
| | Right Superior Frontal Gyrus | 7.21 | 26 | 32 | 50 |
| | Right Middle Frontal Gyrus | 4.14 | 30 | 20 | 54 |
| 4,664 | Right Inferior Frontal Gyrus, pars triangularis | 3.58 | 46 | 30 | 16 |
| | Right Inferior Frontal Gyrus, pars opercularis | 4.19 | 42 | 16 | 26 |
| | Right Middle Frontal Gyrus | 3.45 | 34 | 14 | 28 |
| | Right Precentral Gyrus | 5.05 | 54 | 6 | 32 |
| 3,344 | Right Central Opercular Cortex | 4.18 | 38 | −16 | 18 |
| | Right Insular Cortex | 7.54 | 36 | −22 | 14 |
| | Right Heschls Gyrus (includes H1 and H2) | 4.61 | 46 | −24 | 14 |
| | Right Parietal Operculum Cortex | 6.44 | 36 | −28 | 18 |
| | Right Planum Temporale | 2.57 | 54 | −34 | 22 |
| 888 | Right Postcentral Gyrus | 2.94 | 66 | −14 | 14 |
| 576 | Right Frontal Orbital Cortex | 4.60 | 32 | 28 | 0 |
| | Right Insular Cortex | 2.30 | 32 | 20 | −4 |
| 208 | Right Brain-Stem | 3.33 | 0 | −18 | −22 |
| 192 | Left Temporal Fusiform Cortex, posterior division | 2.43 | −40 | −16 | −30 |
| | Left Inferior Temporal Gyrus, posterior division | 3.97 | −46 | −20 | −34 |
| 184 | Left Temporal Pole | 3.33 | −24 | 4 | −42 |
| | Left Parahippocampal Gyrus, anterior division | 3.73 | −20 | 0 | −38 |
| 160 | Right Insular Cortex | 2.82 | 42 | −8 | 2 |
| 144 | Left Frontal Pole | 2.97 | −14 | 52 | 44 |
| | Left Superior Frontal Gyrus | 2.73 | −6 | 52 | 36 |
| 104 | Right Inferior Temporal Gyrus, anterior division | 3.33 | 38 | 2 | −38 |
| 96 | Right Parahippocampal Gyrus, anterior division | 3.47 | 16 | 0 | −24 |
| 96 | Left Brain-Stem | 3.19 | −8 | −30 | −24 |
| 96 | Left Frontal Pole | 2.93 | −14 | 50 | −20 |
| 80 | Left Frontal Orbital Cortex | 3.44 | −14 | 20 | −16 |
| 80 | Right Frontal Pole | 2.99 | 28 | 34 | −12 |
| 80 | Left Postcentral Gyrus | 3.20 | −64 | −8 | 16 |
| 72 | Right Frontal Pole | 2.51 | 26 | 56 | 6 |
| 72 | Right Paracingulate Gyrus | 3.10 | 10 | 34 | 34 |
| 64 | Left Frontal Pole | 3.02 | −12 | 36 | −26 |
| 56 | Left Brain-Stem | 3.22 | −4 | −14 | −38 |
| 56 | Left Temporal Fusiform Cortex, posterior division | 2.59 | −40 | −24 | −20 |

| Cluster Volume ($mm^3$) | Region | $t$ | $x$ | $y$ | $z$ |
|---|---|---|---|---|---|
| 56 | Right Frontal Pole | 3.53 | 36 | 34 | −16 |
| 56 | Left Central Opercular Cortex | 2.33 | −50 | −2 | 2 |
| | Left Planum Polare | 2.21 | −50 | −8 | 2 |
| 56 | Right Insular Cortex | 3.48 | 32 | 20 | 8 |
| 56 | Left Frontal Pole | 2.87 | −24 | 62 | 16 |
| 48 | Right Temporal Pole | 2.53 | 42 | 6 | −46 |
| 48 | Right Temporal Pole | 2.72 | 52 | 12 | −34 |
| 48 | Right Insular Cortex | 2.43 | 38 | −4 | 14 |
| 40 | Right Precentral Gyrus | 3.08 | 54 | 4 | 16 |
| 32 | Right Brain-Stem | 2.41 | 4 | −36 | −50 |
| 32 | Right Inferior Temporal Gyrus, anterior division | 2.50 | 44 | −4 | −44 |
| 32 | Right Frontal Pole | 2.58 | 6 | 56 | −28 |
| 32 | Right Temporal Pole | 2.65 | 22 | 6 | −26 |
| 32 | Right Frontal Pole | 3.38 | 14 | 48 | −26 |
| 32 | Right Brain-Stem | 3.15 | 4 | −24 | −16 |
| 32 | Right Middle Temporal Gyrus, temporooccipital part | 3.24 | 54 | −52 | 2 |
| 32 | Right Postcentral Gyrus | 2.79 | 56 | −8 | 24 |
| 32 | Right Superior Parietal Lobule | 2.49 | 34 | −48 | 66 |
| 24 | Right Brain-Stem | 3.13 | 4 | −12 | −26 |
| 24 | Left Inferior Temporal Gyrus, posterior division | 2.59 | −48 | −38 | −24 |
| 24 | Left Inferior Temporal Gyrus, posterior division | 2.56 | −48 | −38 | −18 |
| 24 | Right Insular Cortex | 2.41 | 38 | −6 | −2 |
| 24 | Right Central Opercular Cortex | 2.40 | 50 | −6 | 4 |
| 24 | Right Supramarginal Gyrus, anterior division | 2.28 | 42 | −30 | 38 |
| 16 | Right Inferior Temporal Gyrus, anterior division | 2.54 | 48 | −6 | −46 |
| 16 | Left Brain-Stem | 2.28 | −18 | −34 | −42 |
| 16 | Left Temporal Pole | 2.19 | −46 | 12 | −42 |
| 16 | Right Temporal Pole | 2.44 | 26 | 14 | −36 |
| 16 | Right Temporal Fusiform Cortex, posterior division | 2.31 | 36 | −28 | −30 |
| 16 | Right Hippocampus | 2.62 | 12 | −10 | −22 |
| 16 | Right Temporal Occipital Fusiform Cortex | 2.24 | 42 | −44 | −18 |
| 16 | Left Amygdala | 2.33 | −28 | 0 | −16 |
| 16 | Left Frontal Orbital Cortex | 2.30 | −40 | 26 | −12 |
| 16 | Right Insular Cortex | 2.62 | 36 | 20 | 2 |

| Cluster Volume ($mm^3$) | Region | $t$ | $x$ | $y$ | $z$ |
| --- | --- | --- | --- | --- | --- |
| 16 | Right Superior Temporal Gyrus, posterior division | 2.78 | 66 | −18 | 2 |
| 16 | Right Central Opercular Cortex | 2.20 | 58 | −12 | 8 |
| 16 | Right Insular Cortex | 2.48 | 36 | 4 | 8 |
| 16 | Left Precentral Gyrus | 2.50 | −48 | −8 | 28 |
| 16 | Right Cingulate Gyrus, posterior division | 3.20 | 10 | −26 | 38 |
| 16 | Right Superior Frontal Gyrus | 2.43 | 22 | −2 | 52 |
| 16 | Right Superior Frontal Gyrus | 2.25 | 20 | 24 | 64 |
| 8 | Left Temporal Pole | 2.16 | −28 | 12 | −44 |
| 8 | Left Temporal Pole | 2.55 | −20 | 8 | −42 |
| 8 | Right Brain-Stem | 2.29 | 22 | −34 | −34 |
| 8 | Left Inferior Temporal Gyrus, posterior division | 2.22 | −58 | −32 | −28 |
| 8 | Left Frontal Orbital Cortex | 2.19 | −36 | 24 | −22 |
| 8 | Right Frontal Pole | 3.04 | 16 | 40 | −20 |
| 8 | Right Frontal Pole | 2.28 | 30 | 36 | −18 |
| 8 | Left Planum Polare | 2.44 | −42 | −16 | −8 |
| 8 | Left Frontal Orbital Cortex | 2.34 | −44 | 34 | −6 |
| 8 | Left Pallidum | 2.39 | −24 | −16 | −4 |
| 8 | Left Insular Cortex | 2.21 | −36 | 12 | −4 |
| 8 | Left Planum Polare | 2.39 | −50 | −4 | −2 |
| 8 | Left Insular Cortex | 2.22 | −34 | 12 | 0 |
| 8 | Left Middle Temporal Gyrus, temporooccipital part | 2.20 | −68 | −50 | 2 |
| 8 | Left Frontal Pole | 2.51 | −20 | 60 | 2 |
| 8 | Right Pallidum | 2.25 | 20 | −6 | 4 |
| 8 | Right Cingulate Gyrus, anterior division | 2.21 | 10 | 40 | 4 |
| 8 | Right Central Opercular Cortex | 2.52 | 48 | 0 | 8 |
| 8 | Left Caudate | 2.39 | −10 | −2 | 12 |
| 8 | Left Caudate | 2.81 | −8 | 12 | 12 |
| 8 | Right Caudate | 2.88 | 14 | 18 | 14 |
| 8 | Right Thalamus | 2.73 | 6 | −6 | 16 |
| 8 | Right Caudate | 2.17 | 10 | 10 | 16 |
| 8 | Right Frontal Pole | 2.61 | 16 | 62 | 16 |
| 8 | Right Cingulate Gyrus, anterior division | 2.19 | 6 | 16 | 22 |
| 8 | Right Cingulate Gyrus, anterior division | 2.29 | 0 | 16 | 22 |
| 8 | Right Cingulate Gyrus, anterior division | 2.21 | 6 | 26 | 22 |

| **Cluster Volume ($mm^3$)** | **Region** | $t$ | $x$ | $y$ | $z$ |
| :---: | :--- | :---: | :---: | :---: | :---: |
| 8 | Left Cingulate Gyrus, anterior division | 2.50 | −6 | 20 | 28 |
| 8 | Left Paracingulate Gyrus | 2.48 | −8 | 38 | 28 |
| 8 | Right Paracingulate Gyrus | 2.27 | 0 | 28 | 34 |
| 8 | Right Precuneus Cortex | 2.28 | 12 | −64 | 38 |
| 8 | Right Paracingulate Gyrus | 2.36 | 10 | 26 | 40 |
| 8 | Right Superior Frontal Gyrus | 2.20 | 6 | 42 | 44 |
| 8 | Right Superior Parietal Lobule | 2.49 | 30 | −42 | 50 |

**Table S17**

*Descriptive Statistics for Clusters and Local Extrema Showing Greater Activation for the Certain-Threat Middle Regressor Relative to the Implicit Baseline (Whole-Brain FDR-Corrected, $q < 0.05$; 4-mm FWHM Smoothed Data)*

| Cluster Volume ($mm^3$) | Region | $t$ | $x$ | $y$ | $z$ |
|---|---|---|---|---|---|
| 47,360 | Left Inferior Temporal Gyrus, temporooccipital part | 3.65 | −42 | −50 | −14 |
| | Left Temporal Occipital Fusiform Cortex | 3.67 | −42 | −54 | −14 |
| | Left Lateral Occipital Cortex, inferior division | 5.50 | −44 | −66 | −10 |
| | Right Lingual Gyrus | 6.24 | 6 | −72 | −10 |
| | Left Occipital Fusiform Gyrus | 6.39 | −14 | −88 | −12 |
| | Left Occipital Pole | 5.70 | −20 | −102 | 10 |
| 43,528 | Left Cingulate Gyrus, anterior division | 5.84 | −8 | 24 | 30 |
| | Left Paracingulate Gyrus | 5.31 | −4 | 22 | 36 |
| | Right Paracingulate Gyrus | 6.91 | 12 | 18 | 36 |
| | Right Juxtapositional Lobule Cortex (formerly Supplementary Motor Cortex) | 5.04 | 8 | 6 | 66 |
| | Right Superior Frontal Gyrus | 5.96 | 12 | 6 | 68 |
| | Left Superior Frontal Gyrus | 5.89 | −16 | 4 | 66 |
| | Left Juxtapositional Lobule Cortex (formerly Supplementary Motor Cortex) | 6.74 | −6 | 4 | 52 |
| | Left Precentral Gyrus | 7.58 | −46 | 0 | 40 |
| | Left Middle Frontal Gyrus | 5.30 | −36 | −4 | 62 |
| | Right Precentral Gyrus | 4.11 | 36 | −14 | 64 |
| | Left Supramarginal Gyrus, anterior division | 5.65 | −48 | −30 | 40 |
| | Left Postcentral Gyrus | 5.34 | −40 | −32 | 48 |
| | Left Supramarginal Gyrus, posterior division | 3.24 | −52 | −42 | 46 |
| | Left Superior Parietal Lobule | 4.33 | −28 | −54 | 48 |
| | Left Lateral Occipital Cortex, superior division | 5.09 | −24 | −62 | 50 |
| 11,856 | Left Frontal Pole | 6.74 | −32 | 56 | 20 |
| | Right Superior Frontal Gyrus | 3.42 | 6 | 56 | 32 |
| | Right Frontal Pole | 5.06 | 26 | 48 | 26 |
| | Left Middle Frontal Gyrus | 3.82 | −28 | 36 | 32 |
| 9,712 | Left Superior Temporal Gyrus, posterior division | 5.20 | −58 | −34 | 2 |
| | Left Middle Temporal Gyrus, posterior division | 6.04 | −50 | −42 | 0 |

| **Cluster Volume ($mm^3$)** | **Region** | ***t*** | ***x*** | ***y*** | ***z*** |
| --- | --- | --- | --- | --- | --- |
| | Left Middle Temporal Gyrus, temporooccipital part | 4.38 | −58 | −46 | 2 |
| | Left Supramarginal Gyrus, posterior division | 4.86 | −58 | −48 | 30 |
| | Left Angular Gyrus | 4.90 | −54 | −54 | 40 |
| 9,584 | Right Supramarginal Gyrus, anterior division | 5.88 | 50 | −26 | 42 |
| | Right Postcentral Gyrus | 6.67 | 42 | −32 | 44 |
| | Right Supramarginal Gyrus, posterior division | 6.25 | 42 | −38 | 42 |
| | Right Angular Gyrus | 4.68 | 50 | −46 | 34 |
| | Right Superior Parietal Lobule | 5.85 | 30 | −48 | 46 |
| | Right Lateral Occipital Cortex, superior division | 4.42 | 24 | −60 | 50 |
| 9,304 | Left Frontal Orbital Cortex | 5.53 | −34 | 30 | −2 |
| | Left Temporal Pole | 5.37 | −42 | 24 | −32 |
| | Left Inferior Frontal Gyrus, pars triangularis | 6.07 | −54 | 22 | −2 |
| | Left Inferior Frontal Gyrus, pars opercularis | 3.08 | −54 | 20 | 18 |
| | Left Frontal Operculum Cortex | 7.21 | −38 | 14 | 8 |
| | Left Central Opercular Cortex | 4.37 | −46 | 6 | 4 |
| 6,112 | Right Inferior Frontal Gyrus, pars triangularis | 5.62 | 52 | 30 | −4 |
| | Right Insular Cortex | 3.94 | 30 | 26 | 0 |
| | Right Frontal Orbital Cortex | 4.62 | 30 | 22 | −10 |
| | Right Frontal Operculum Cortex | 5.52 | 32 | 22 | 10 |
| | Right Central Opercular Cortex | 3.43 | 50 | 8 | 2 |
| 6,008 | Right Inferior Frontal Gyrus, pars opercularis | 3.20 | 46 | 16 | 24 |
| | Right Middle Frontal Gyrus | 5.63 | 42 | 2 | 48 |
| | Right Precentral Gyrus | 5.60 | 40 | 0 | 46 |
| 4,352 | Right Superior Temporal Gyrus, posterior division | 4.22 | 56 | −20 | −4 |
| | Right Middle Temporal Gyrus, posterior division | 5.71 | 48 | −28 | −4 |
| | Right Supramarginal Gyrus, posterior division | 4.55 | 58 | −40 | 6 |
| | Right Middle Temporal Gyrus, temporooccipital part | 4.84 | 52 | −42 | 4 |
| 3,384 | Left Brain-Stem | 3.78 | −6 | −34 | −50 |
| | Right Brain-Stem | 5.12 | 6 | −48 | −58 |
| 1,416 | Right Caudate | 4.52 | 14 | 18 | −4 |
| | Right Putamen | 3.76 | 16 | 14 | −8 |
| | Right Subcallosal Cortex | 3.15 | 12 | 12 | −16 |
| | Right Accumbens | 6.06 | 6 | 10 | −6 |
| | Right Bed Nucleus of the Stria Terminalis | 4.86 | 8 | 4 | 0 |

| **Cluster Volume ($mm^3$)** | **Region** | $t$ | $x$ | $y$ | $z$ |
| --- | --- | --- | --- | --- | --- |
| 1,056 | Right Lateral Occipital Cortex, superior division | 5.64 | 32 | −68 | 30 |
| 1,048 | Left Accumbens | 4.61 | −14 | 14 | −8 |
| | Left Bed Nucleus of the Stria Terminalis | 5.92 | −4 | 4 | −2 |
| | Left Bed Nucleus of the Stria Terminalis | 5.40 | −6 | 2 | 0 |
| 832 | Right Lingual Gyrus | 3.96 | 12 | −84 | −8 |
| | Right Occipital Fusiform Gyrus | 5.81 | 22 | −86 | −8 |
| 760 | Right Thalamus | 4.36 | 12 | −34 | 6 |
| | Right Hippocampus | 6.11 | 20 | −36 | 4 |
| 744 | Right Periaqueductal Gray | 3.75 | 0 | −36 | −12 |
| | Left Brain-Stem | 4.99 | −2 | −40 | −22 |
| | Right Brain-Stem | 3.95 | 6 | −42 | −24 |
| 568 | Right Lateral Occipital Cortex, inferior division | 4.68 | 44 | −62 | 6 |
| 464 | Left Thalamus | 5.09 | −20 | −36 | 2 |
| | Left Hippocampus | 4.52 | −16 | −38 | 4 |
| 448 | Left Lateral Occipital Cortex, superior division | 3.56 | −26 | −74 | 30 |
| 424 | Right Inferior Temporal Gyrus, temporooccipital part | 3.62 | 52 | −60 | −14 |
| | Right Lateral Occipital Cortex, inferior division | 3.58 | 48 | −68 | −12 |
| 416 | Left Inferior Frontal Gyrus, pars opercularis | 3.96 | −56 | 14 | 26 |
| | Left Precentral Gyrus | 3.11 | −56 | 8 | 22 |
| 368 | Right Supramarginal Gyrus, posterior division | 3.22 | 56 | −40 | 22 |
| | Right Angular Gyrus | 3.27 | 64 | −50 | 20 |
| 312 | Right Temporal Pole | 3.70 | 50 | 18 | −16 |
| 272 | Right Lateral Occipital Cortex, inferior division | 3.28 | 34 | −88 | 0 |
| | Right Occipital Pole | 3.22 | 34 | −92 | 6 |
| 240 | Left Brain-Stem | 4.71 | −2 | −30 | −4 |
| 232 | Left Thalamus | 4.91 | 0 | −4 | 6 |
| | Left Thalamus | 4.73 | −2 | −6 | 8 |
| | Right Thalamus | 2.96 | 2 | −14 | 14 |
| 208 | Left Frontal Pole | 3.52 | −52 | 44 | 0 |
| 184 | Right Inferior Frontal Gyrus, pars opercularis | 3.67 | 52 | 16 | 14 |
| 176 | Left Frontal Pole | 3.44 | −6 | 58 | 34 |
| 168 | Right Temporal Pole | 3.15 | 48 | 22 | −30 |
| 168 | Left Amygdala | 2.78 | −24 | 2 | −26 |
| | Left Amygdala | 3.11 | −26 | 0 | −28 |

| **Cluster Volume ($mm^3$)** | **Region** | ***t*** | ***x*** | ***y*** | ***z*** |
| --- | --- | --- | --- | --- | --- |
| | Left Amygdala | 2.94 | −20 | 0 | −24 |
| | Left Amygdala | 2.54 | −28 | −2 | −26 |
| | Left Parahippocampal Gyrus, anterior division | 4.16 | −20 | −4 | −30 |
| 160 | Right Brain-Stem | 4.51 | 12 | −30 | −14 |
| 152 | Left Brain-Stem | 3.46 | −14 | −24 | −22 |
| 152 | Left Hippocampus | 3.99 | −16 | −18 | −18 |
| 144 | Left Caudate | 3.60 | −18 | 20 | −2 |
| | Left Putamen | 3.23 | −22 | 16 | −6 |
| 136 | Left Frontal Pole | 3.83 | −8 | 52 | 40 |
| 128 | Right Temporal Pole | 3.77 | 56 | 14 | −26 |
| 128 | Right Angular Gyrus | 3.25 | 54 | −56 | 28 |
| 112 | Left Frontal Pole | 3.31 | −34 | 50 | −14 |
| 104 | Left Temporal Pole | 3.37 | −46 | 10 | −38 |
| 104 | Left Cingulate Gyrus, anterior division | 3.83 | −2 | 22 | 22 |
| 96 | Left Lateral Occipital Cortex, inferior division | 3.54 | −42 | −80 | −4 |
| 96 | Right Superior Frontal Gyrus | 3.45 | 24 | 8 | 64 |
| 88 | Left Temporal Pole | 3.70 | −30 | 16 | −34 |
| 88 | Right Inferior Frontal Gyrus, pars triangularis | 3.57 | 58 | 26 | 16 |
| 88 | Right Postcentral Gyrus | 3.12 | 56 | −18 | 36 |
| | Right Supramarginal Gyrus, anterior division | 3.23 | 56 | −22 | 34 |
| 80 | Right Precuneus Cortex | 3.33 | 8 | −44 | 44 |
| 72 | Left Frontal Pole | 3.14 | −38 | 60 | −6 |
| 64 | Right Temporal Pole | 3.01 | 50 | 6 | −34 |
| 64 | Right Lateral Occipital Cortex, inferior division | 3.57 | 36 | −88 | −10 |
| 64 | Right Angular Gyrus | 3.16 | 52 | −46 | 18 |
| 56 | Right Hippocampus | 3.19 | 16 | −12 | −16 |
| 56 | Left Brain-Stem | 3.29 | −12 | −30 | −12 |
| 56 | Right Middle Temporal Gyrus, posterior division | 3.23 | 66 | −16 | −10 |
| 56 | Left Paracingulate Gyrus | 3.07 | −6 | 52 | 4 |
| 48 | Left Temporal Fusiform Cortex, posterior division | 3.31 | −40 | −34 | −18 |
| 48 | Left Thalamus | 3.32 | −12 | −10 | 6 |
| 48 | Left Paracingulate Gyrus | 2.99 | −12 | 50 | 12 |
| 48 | Right Occipital Pole | 2.90 | 32 | −90 | 16 |
| 48 | Right Cingulate Gyrus, anterior division | 3.44 | 2 | 14 | 26 |

| Cluster Volume ($mm^3$) | Region | $t$ | $x$ | $y$ | $z$ |
|---|---|---|---|---|---|
| 40 | Right Temporal Pole | 3.76 | 36 | 14 | −36 |
| 40 | Right Hippocampus | 3.51 | 34 | −28 | −10 |
| 40 | Right Occipital Pole | 2.91 | 36 | −94 | −4 |
| 40 | Left Cingulate Gyrus, anterior division | 2.83 | −10 | 44 | 10 |
| 40 | Right Occipital Pole | 3.17 | 20 | −102 | 18 |
| 40 | Left Middle Frontal Gyrus | 2.93 | −42 | 28 | 40 |
| 32 | Right Temporal Pole | 3.01 | 38 | 20 | −42 |
| 32 | Left Inferior Temporal Gyrus, anterior division | 2.94 | −46 | −4 | −32 |
| 32 | Left Temporal Fusiform Cortex, posterior division | 3.27 | −42 | −26 | −20 |
| 32 | Left Hippocampus | 3.19 | −30 | −18 | −18 |
| 32 | Right Hippocampus | 3.20 | 22 | −18 | −16 |
| 32 | Right Frontal Pole | 2.92 | 26 | 54 | 0 |
| 32 | Right Frontal Pole | 3.23 | 22 | 62 | 4 |
| 32 | Left Thalamus | 3.10 | −4 | −28 | 8 |
| 32 | Right Cingulate Gyrus, anterior division | 3.24 | 6 | 38 | 20 |
| 32 | Left Middle Frontal Gyrus | 3.39 | −40 | 30 | 26 |
| 32 | Left Middle Frontal Gyrus | 2.94 | −34 | 28 | 38 |
| 24 | Left Brain-Stem | 2.90 | −6 | −38 | −64 |
| 24 | Right Temporal Pole | 3.20 | 28 | 22 | −40 |
| 24 | Right Middle Temporal Gyrus, anterior division | 3.90 | 48 | 0 | −30 |
| 24 | Left Middle Temporal Gyrus, anterior division | 2.69 | −54 | −2 | −30 |
| 24 | Right Parahippocampal Gyrus, anterior division | 2.86 | 22 | −14 | −28 |
| 24 | Right Hippocampus | 2.92 | 20 | −8 | −26 |
| 24 | Right Temporal Occipital Fusiform Cortex | 2.98 | 30 | −42 | −16 |
| 24 | Right Hippocampus | 2.85 | 32 | −16 | −16 |
| 24 | Left Frontal Pole | 2.78 | −44 | 56 | −8 |
| 24 | Left Superior Temporal Gyrus, anterior division | 2.65 | −60 | 0 | −6 |
| 24 | Right Thalamus | 3.48 | 12 | −10 | 10 |
| 24 | Left Thalamus | 2.67 | −10 | −6 | 8 |
| 24 | Right Thalamus | 2.98 | 6 | −22 | 14 |
| 24 | Right Frontal Pole | 2.70 | 22 | 66 | 18 |
| 24 | Right Lateral Occipital Cortex, superior division | 3.15 | 46 | −60 | 22 |
| 24 | Right Caudate | 3.01 | 18 | −6 | 24 |
| 24 | Left Cingulate Gyrus, anterior division | 2.79 | −4 | −2 | 30 |

| Cluster Volume ($mm^3$) | Region | $t$ | $x$ | $y$ | $z$ |
| --- | --- | --- | --- | --- | --- |
| 24 | Left Postcentral Gyrus | 2.81 | −58 | −22 | 34 |
| 24 | Right Superior Frontal Gyrus | 2.82 | 2 | 44 | 42 |
| 16 | Left Temporal Pole | 3.20 | −26 | 10 | −42 |
| 16 | Left Brain-Stem | 2.69 | −2 | −34 | −36 |
| 16 | Left Temporal Fusiform Cortex, posterior division | 2.99 | −40 | −14 | −28 |
| 16 | Left Brain-Stem | 2.84 | −6 | −18 | −22 |
| 16 | Right Temporal Occipital Fusiform Cortex | 2.94 | 36 | −44 | −18 |
| 16 | Right Hippocampus | 2.79 | 32 | −22 | −16 |
| 16 | Left Middle Temporal Gyrus, posterior division | 3.05 | −62 | −22 | −12 |
| 16 | Left Lateral Occipital Cortex, inferior division | 2.57 | −52 | −70 | −10 |
| 16 | Right Pallidum | 2.86 | 12 | 0 | −4 |
| 16 | Left Subcallosal Cortex | 3.22 | −2 | 14 | −2 |
| 16 | Right Thalamus | 2.92 | 8 | −10 | 0 |
| 16 | Left Hippocampus | 2.98 | −20 | −42 | 2 |
| 16 | Left Frontal Pole | 2.66 | −44 | 56 | 2 |
| 16 | Left Lateral Occipital Cortex, inferior division | 3.14 | −40 | −72 | 8 |
| 16 | Right Caudate | 2.93 | 8 | 6 | 10 |
| 16 | Left Caudate | 2.57 | −16 | 16 | 8 |
| 16 | Left Thalamus | 2.90 | 0 | −20 | 10 |
| 16 | Right Middle Temporal Gyrus, temporooccipital part | 2.75 | 58 | −58 | 12 |
| 16 | Left Thalamus | 2.71 | −8 | −28 | 12 |
| 16 | Right Cingulate Gyrus, anterior division | 3.12 | 6 | 28 | 18 |
| 16 | Right Cingulate Gyrus, anterior division | 3.19 | 6 | 20 | 22 |
| 16 | Left Middle Frontal Gyrus | 2.64 | −44 | 18 | 28 |
| 16 | Left Precuneus Cortex | 3.07 | −12 | −52 | 36 |
| 16 | Right Supramarginal Gyrus, posterior division | 2.78 | 54 | −44 | 46 |
| 16 | Left Superior Frontal Gyrus | 3.03 | −6 | 44 | 46 |
| 16 | Right Frontal Pole | 2.73 | 12 | 42 | 50 |
| 16 | Left Frontal Pole | 2.62 | −10 | 46 | 50 |
| 16 | Right Lateral Occipital Cortex, superior division | 3.35 | 14 | −64 | 56 |
| 8 | Left Brain-Stem | 2.57 | −2 | −48 | −66 |
| 8 | Left Temporal Fusiform Cortex, anterior division | 2.71 | −32 | 0 | −50 |
| 8 | Right Parahippocampal Gyrus, anterior division | 2.96 | 22 | −4 | −40 |
| 8 | Right Temporal Pole | 2.84 | 34 | 18 | −40 |

| **Cluster Volume ($mm^3$)** | **Region** | ***t*** | ***x*** | ***y*** | ***z*** |
|---|---|---|---|---|---|
| 8 | Left Temporal Pole | 2.60 | −24 | 18 | −40 |
| 8 | Left Inferior Temporal Gyrus, anterior division | 2.94 | −44 | 0 | −38 |
| 8 | Left Temporal Pole | 2.52 | −20 | 8 | −36 |
| 8 | Right Temporal Pole | 2.63 | 34 | 26 | −34 |
| 8 | Left Temporal Pole | 2.66 | −48 | 6 | −32 |
| 8 | Left Brain-Stem | 2.65 | −10 | −38 | −28 |
| 8 | Left Parahippocampal Gyrus, anterior division | 2.85 | −18 | −12 | −28 |
| 8 | Left Frontal Orbital Cortex | 2.59 | −22 | 14 | −26 |
| 8 | Left Temporal Fusiform Cortex, posterior division | 2.62 | −40 | −20 | −24 |
| 8 | Left Temporal Fusiform Cortex, posterior division | 2.53 | −44 | −34 | −22 |
| 8 | Left Parahippocampal Gyrus, anterior division | 3.02 | −12 | −6 | −22 |
| 8 | Right Hippocampus | 2.73 | 36 | −16 | −20 |
| 8 | Left Frontal Orbital Cortex | 2.53 | −24 | 10 | −18 |
| 8 | Right Temporal Occipital Fusiform Cortex | 3.08 | 34 | −40 | −16 |
| 8 | Left Middle Temporal Gyrus, posterior division | 2.60 | −66 | −36 | −16 |
| 8 | Right Amygdala | 2.61 | 30 | 2 | −16 |
| 8 | Right Frontal Pole | 2.54 | 36 | 52 | −14 |
| 8 | Right Lateral Occipital Cortex, inferior division | 2.54 | 44 | −76 | −12 |
| 8 | Right Frontal Pole | 2.66 | 42 | 56 | −10 |
| 8 | Left Superior Temporal Gyrus, anterior division | 2.73 | −58 | 2 | −8 |
| 8 | Left Pallidum | 2.52 | −14 | −6 | −4 |
| 8 | Left Insular Cortex | 2.53 | −32 | 18 | −4 |
| 8 | Right Frontal Pole | 2.81 | 28 | 60 | −4 |
| 8 | Left Caudate | 2.62 | −10 | 18 | 4 |
| 8 | Right Frontal Pole | 2.64 | 36 | 62 | 4 |
| 8 | Left Thalamus | 2.98 | −14 | −34 | 8 |
| 8 | Left Frontal Operculum Cortex | 2.66 | −36 | 26 | 8 |
| 8 | Right Frontal Pole | 2.67 | 38 | 42 | 8 |
| 8 | Right Paracingulate Gyrus | 2.83 | 12 | 52 | 8 |
| 8 | Left Inferior Frontal Gyrus, pars opercularis | 2.59 | −54 | 12 | 10 |
| 8 | Left Caudate | 2.73 | −16 | 14 | 14 |
| 8 | Right Frontal Pole | 2.57 | 30 | 60 | 14 |
| 8 | Right Frontal Pole | 2.52 | 30 | 64 | 14 |
| 8 | Left Lateral Occipital Cortex, superior division | 3.12 | −28 | −78 | 16 |

| **Cluster Volume ($mm^3$)** | **Region** | $t$ | $x$ | $y$ | $z$ |
|---|---|---|---|---|---|
| 8 | Left Thalamus | 2.60 | −4 | −18 | 16 |
| 8 | Right Occipital Pole | 2.57 | 26 | −98 | 18 |
| 8 | Left Central Opercular Cortex | 2.60 | −54 | −16 | 18 |
| 8 | Right Inferior Frontal Gyrus, pars opercularis | 2.61 | 54 | 10 | 18 |
| 8 | Right Paracingulate Gyrus | 2.55 | 6 | 54 | 18 |
| 8 | Left Lateral Occipital Cortex, superior division | 2.53 | −30 | −78 | 20 |
| 8 | Left Lateral Occipital Cortex, superior division | 2.80 | −26 | −76 | 20 |
| 8 | Left Middle Frontal Gyrus | 2.57 | −36 | 16 | 28 |
| 8 | Right Superior Frontal Gyrus | 2.59 | 8 | 52 | 28 |
| 8 | Left Postcentral Gyrus | 2.91 | −54 | −18 | 30 |
| 8 | Right Supramarginal Gyrus, posterior division | 2.72 | 62 | −46 | 36 |
| 8 | Right Precuneus Cortex | 2.66 | 14 | −50 | 42 |
| 8 | Right Frontal Pole | 2.93 | 16 | 54 | 42 |
| 8 | Right Precuneus Cortex | 2.55 | 8 | −60 | 54 |
| 8 | Left Frontal Pole | 2.52 | −10 | 40 | 54 |

*Note.* Abbreviations—BST, bed nucleus of the stria terminalis; PAG, periaqueductal gray.

**Table S18**

*Descriptive Statistics for Clusters and Local Extrema Showing Greater Activation for the Implicit Baseline Relative to the Certain-Threat Middle Regressor (Whole-Brain FDR-Corrected, $q < 0.05$; 4-mm FWHM Smoothed Data)*

| Cluster Volume ($mm^3$) | Region | $t$ | $x$ | $y$ | $z$ |
| --- | --- | --- | --- | --- | --- |
| 162,560 | Right Temporal Pole | 4.59 | 38 | 12 | −24 |
| | Right Cingulate Gyrus, anterior division | 4.56 | 4 | 10 | 36 |
| | Right Frontal Orbital Cortex | 3.03 | 16 | 8 | −18 |
| | Right Pallidum | 6.14 | 26 | −8 | 0 |
| | Left Cingulate Gyrus, anterior division | 5.83 | −10 | −12 | 42 |
| | Right Juxtapositional Lobule Cortex (formerly Supplementary Motor Cortex) | 6.19 | 8 | −12 | 48 |
| | Right Postcentral Gyrus | 7.60 | 50 | −12 | 50 |
| | Right Precentral Gyrus | 9.42 | 38 | −14 | 46 |
| | Right Putamen | 7.58 | 30 | −16 | 2 |
| | Right Central Opercular Cortex | 9.85 | 38 | −16 | 18 |
| | Right Planum Polare | 8.77 | 42 | −16 | −2 |
| | Right Heschls Gyrus (includes H1 and H2) | 9.89 | 52 | −16 | 6 |
| | Right Thalamus | 5.06 | 14 | −22 | −2 |
| | Right Insular Cortex | 9.13 | 36 | −22 | 14 |
| | Right Planum Temporale | 9.56 | 60 | −24 | 12 |
| | Left Precentral Gyrus | 7.59 | −20 | −26 | 60 |
| | Right Supramarginal Gyrus, anterior division | 5.68 | 60 | −26 | 24 |
| | Left Parahippocampal Gyrus, posterior division | 4.98 | −24 | −28 | −26 |
| | Right Parietal Operculum Cortex | 6.50 | 50 | −28 | 22 |
| | Right Parahippocampal Gyrus, posterior division | 6.84 | 22 | −34 | −18 |
| | Right Temporal Fusiform Cortex, posterior division | 3.88 | 30 | −34 | −18 |
| | Left Postcentral Gyrus | 6.38 | −2 | −42 | 68 |
| | Right Cingulate Gyrus, posterior division | 8.96 | 10 | −42 | 2 |
| | Right Lingual Gyrus | 10.24 | 14 | −44 | −2 |
| | Left Cingulate Gyrus, posterior division | 6.27 | −8 | −48 | 6 |
| | Left Lingual Gyrus | 10.69 | −12 | −52 | −2 |
| | Right Inferior Temporal Gyrus, temporooccipital part | 4.29 | 56 | −52 | −24 |
| | Left Precuneus Cortex | 7.70 | −20 | −56 | 4 |

| **Cluster Volume ($mm^3$)** | **Region** | ***t*** | ***x*** | ***y*** | ***z*** |
| --- | --- | --- | --- | --- | --- |
| | Right Temporal Occipital Fusiform Cortex | 3.54 | 38 | −56 | −16 |
| | Left Supracalcarine Cortex | 5.46 | −18 | −64 | 18 |
| | Right Occipital Fusiform Gyrus | 5.99 | 26 | −66 | −10 |
| | Right Intracalcarine Cortex | 19.50 | 12 | −70 | 12 |
| | Left Occipital Fusiform Gyrus | 4.30 | −26 | −72 | −6 |
| | Right Precuneus Cortex | 7.89 | 2 | −72 | 54 |
| | Right Supracalcarine Cortex | 14.49 | 2 | −76 | 16 |
| | Right Cuneal Cortex | 10.94 | 2 | −76 | 30 |
| | Left Intracalcarine Cortex | 19.36 | −12 | −78 | 8 |
| | Right Lateral Occipital Cortex, superior division | 5.80 | 18 | −80 | 46 |
| | Left Lateral Occipital Cortex, superior division | 4.31 | −14 | −84 | 46 |
| | Right Lateral Occipital Cortex, inferior division | 4.49 | 34 | −84 | −18 |
| | Left Occipital Pole | 8.52 | −2 | −96 | 10 |
| | Right Occipital Pole | 8.42 | 0 | −96 | 14 |
| 28,920 | Left Amygdala | 7.41 | −22 | 0 | −14 |
| | Left Amygdala | 2.50 | −28 | −2 | −20 |
| | Left Pallidum | 6.21 | −26 | −8 | −4 |
| | Left Insular Cortex | 5.47 | −40 | −10 | 10 |
| | Left Amygdala | 3.05 | −28 | −10 | −14 |
| | Left Central Opercular Cortex | 6.19 | −38 | −16 | 18 |
| | Left Precentral Gyrus | 6.81 | −36 | −16 | 46 |
| | Left Putamen | 5.47 | −32 | −16 | −2 |
| | Left Postcentral Gyrus | 7.53 | −36 | −18 | 42 |
| | Left Planum Polare | 8.08 | −42 | −20 | 0 |
| | Left Planum Temporale | 10.72 | −52 | −22 | 6 |
| | Left Heschls Gyrus (includes H1 and H2) | 9.54 | −46 | −28 | 8 |
| | Left Supramarginal Gyrus, anterior division | 3.36 | −62 | −30 | 32 |
| | Left Parietal Operculum Cortex | 4.69 | −46 | −38 | 22 |
| 2,544 | Left Lateral Occipital Cortex, superior division | 5.25 | −42 | −80 | 18 |
| | Left Lateral Occipital Cortex, inferior division | 4.71 | −46 | −84 | 4 |
| 1,136 | Right Lateral Occipital Cortex, inferior division | 3.70 | 42 | −74 | 10 |
| | Right Lateral Occipital Cortex, superior division | 4.34 | 48 | −74 | 18 |
| 984 | Right Frontal Pole | 4.09 | 10 | 72 | −2 |
| 784 | Left Frontal Pole | 2.81 | −22 | 42 | −14 |

| **Cluster Volume ($mm^3$)** | **Region** | $t$ | $x$ | $y$ | $z$ |
| --- | --- | --- | --- | --- | --- |
| | Left Frontal Orbital Cortex | 4.87 | −28 | 36 | −14 |
| 640 | Right Frontal Pole | 2.74 | 20 | 38 | −22 |
| | Right Frontal Orbital Cortex | 4.34 | 22 | 32 | −18 |
| 576 | Right Parahippocampal Gyrus, posterior division | 3.71 | 24 | −24 | −24 |
| | Right Temporal Fusiform Cortex, posterior division | 4.01 | 38 | −26 | −30 |
| 424 | Right Superior Frontal Gyrus | 4.01 | 24 | 30 | 58 |
| | Right Middle Frontal Gyrus | 3.06 | 28 | 30 | 50 |
| 408 | Left Thalamus | 3.72 | −14 | −16 | 4 |
| 384 | Right Lateral Occipital Cortex, inferior division | 3.39 | 54 | −74 | 2 |
| 344 | Right Cingulate Gyrus, anterior division | 4.70 | 0 | 34 | 0 |
| 288 | Right Middle Frontal Gyrus | 3.57 | 26 | 18 | 44 |
| 232 | Right Caudate | 4.63 | 14 | −6 | 18 |
| 224 | Right Temporal Fusiform Cortex, posterior division | 3.25 | 40 | −12 | −34 |
| | Right Inferior Temporal Gyrus, posterior division | 3.21 | 44 | −16 | −30 |
| 224 | Left Temporal Pole | 3.42 | −32 | 8 | −26 |
| 224 | Right Lateral Occipital Cortex, superior division | 3.24 | 42 | −58 | 54 |
| 200 | Left Inferior Temporal Gyrus, posterior division | 3.23 | −58 | −44 | −26 |
| | Left Inferior Temporal Gyrus, temporooccipital part | 3.28 | −58 | −50 | −24 |
| 200 | Left Frontal Pole | 3.42 | −20 | 68 | −2 |
| 192 | Right Frontal Medial Cortex | 3.76 | 2 | 50 | −14 |
| 160 | Right Inferior Temporal Gyrus, anterior division | 4.07 | 40 | 0 | −42 |
| 160 | Right Frontal Orbital Cortex | 3.72 | 36 | 32 | −18 |
| 152 | Right Frontal Orbital Cortex | 3.30 | 26 | 12 | −24 |
| | Right Temporal Pole | 3.76 | 28 | 8 | −26 |
| 136 | Right Subcallosal Cortex | 3.35 | 0 | 12 | −16 |
| 120 | Right Frontal Pole | 2.86 | 10 | 74 | 4 |
| 104 | Right Parahippocampal Gyrus, anterior division | 3.05 | 32 | −16 | −32 |
| 104 | Right Middle Temporal Gyrus, posterior division | 3.13 | 66 | −34 | −12 |
| 104 | Right Middle Temporal Gyrus, posterior division | 3.69 | 70 | −24 | −14 |
| 96 | Left Precuneus Cortex | 3.05 | −8 | −64 | 28 |
| 88 | Left Brain-Stem | 4.59 | −10 | −38 | −40 |
| 88 | Left Brain-Stem | 3.86 | −6 | −36 | −10 |
| 80 | Right Inferior Temporal Gyrus, posterior division | 4.00 | 52 | −16 | −38 |
| 80 | Right Parahippocampal Gyrus, anterior division | 3.64 | 18 | −18 | −22 |

| Cluster Volume ($mm^3$) | Region | $t$ | $x$ | $y$ | $z$ |
| --- | --- | --- | --- | --- | --- |
| 72 | Right Subcallosal Cortex | 3.05 | 0 | 30 | −26 |
| 72 | Left Inferior Temporal Gyrus, posterior division | 2.87 | −48 | −40 | −22 |
| | Left Inferior Temporal Gyrus, temporooccipital part | 2.91 | −50 | −46 | −20 |
| 72 | Right Lateral Occipital Cortex, superior division | 3.09 | 36 | −72 | 54 |
| 64 | Right Frontal Pole | 3.13 | 16 | 64 | −16 |
| 64 | Left Frontal Pole | 2.90 | −46 | 36 | 14 |
| 64 | Left Superior Frontal Gyrus | 2.94 | −24 | 18 | 54 |
| 56 | Left Frontal Orbital Cortex | 3.15 | −44 | 32 | −18 |
| 48 | Right Inferior Temporal Gyrus, anterior division | 2.91 | 46 | 4 | −46 |
| 48 | Right Inferior Temporal Gyrus, posterior division | 2.98 | 48 | −34 | −20 |
| 48 | Left Lateral Occipital Cortex, inferior division | 3.02 | −40 | −78 | −20 |
| 48 | Right Brain-Stem | 2.96 | 2 | −30 | −16 |
| 48 | Right Amygdala | 3.38 | 22 | −14 | −12 |
| 48 | Left Frontal Pole | 2.93 | −20 | 70 | −8 |
| 48 | Right Thalamus | 3.25 | 6 | −14 | 12 |
| 48 | Right Superior Frontal Gyrus | 3.13 | 20 | 26 | 42 |
| 40 | Right Brain-Stem | 3.37 | 10 | −14 | −36 |
| 40 | Left Brain-Stem | 2.92 | −8 | −28 | −30 |
| 40 | Right Brain-Stem | 3.30 | 0 | −18 | −30 |
| 40 | Left Hippocampus | 3.11 | −22 | −12 | −24 |
| 40 | Left Inferior Temporal Gyrus, posterior division | 2.92 | −54 | −42 | −16 |
| 40 | Left Middle Temporal Gyrus, posterior division | 2.79 | −66 | −16 | −18 |
| 40 | Right Frontal Medial Cortex | 2.70 | 4 | 44 | −12 |
| 40 | Left Lateral Occipital Cortex, superior division | 2.65 | −38 | −88 | 22 |
| 40 | Right Lateral Occipital Cortex, superior division | 2.79 | 48 | −76 | 30 |
| 40 | Right Cingulate Gyrus, posterior division | 2.97 | 0 | −26 | 34 |
| 40 | Right Middle Frontal Gyrus | 3.11 | 42 | 18 | 42 |
| 40 | Right Middle Frontal Gyrus | 3.41 | 36 | 22 | 52 |
| 32 | Left Temporal Fusiform Cortex, anterior division | 3.29 | −28 | −6 | −48 |
| 32 | Right Hippocampus | 4.43 | 24 | −26 | −8 |
| 32 | Left Frontal Pole | 2.97 | −10 | 74 | 4 |
| 32 | Left Thalamus | 3.03 | −4 | −16 | 12 |
| 24 | Right Inferior Temporal Gyrus, anterior division | 2.90 | 56 | −6 | −38 |
| 24 | Right Parahippocampal Gyrus, anterior division | 2.98 | 22 | −10 | −32 |

| **Cluster Volume ($mm^3$)** | **Region** | ***t*** | ***x*** | ***y*** | ***z*** |
| --- | --- | --- | --- | --- | --- |
| 24 | Left Inferior Temporal Gyrus, posterior division | 2.78 | −50 | −20 | −30 |
| 24 | Left Parahippocampal Gyrus, posterior division | 2.91 | −32 | −26 | −20 |
| 24 | Left Frontal Medial Cortex | 2.65 | −4 | 40 | −18 |
| 24 | Left Frontal Pole | 2.82 | −32 | 42 | −18 |
| 24 | Right Middle Temporal Gyrus, temporooccipital part | 2.96 | 66 | −48 | −12 |
| 24 | Left Amygdala | 3.64 | −22 | −14 | −12 |
| 24 | Right Paracingulate Gyrus | 2.73 | 2 | 38 | −8 |
| 24 | Right Middle Temporal Gyrus, temporooccipital part | 2.61 | 64 | −56 | −6 |
| 24 | Left Thalamus | 2.82 | −20 | −30 | −2 |
| 24 | Right Middle Temporal Gyrus, temporooccipital part | 2.74 | 58 | −56 | 2 |
| 24 | Left Thalamus | 2.95 | −18 | −26 | 8 |
| 16 | Left Brain-Stem | 2.58 | −6 | −32 | −42 |
| 16 | Right Brain-Stem | 2.48 | 10 | −24 | −42 |
| 16 | Left Brain-Stem | 2.71 | −2 | −24 | −40 |
| 16 | Right Middle Temporal Gyrus, anterior division | 2.64 | 54 | 2 | −36 |
| 16 | Left Brain-Stem | 3.16 | −14 | −20 | −36 |
| 16 | Right Temporal Pole | 2.98 | 36 | 18 | −32 |
| 16 | Right Inferior Temporal Gyrus, posterior division | 2.74 | 46 | −22 | −30 |
| 16 | Right Brain-Stem | 2.57 | 10 | −28 | −28 |
| 16 | Left Temporal Fusiform Cortex, posterior division | 3.01 | −42 | −38 | −26 |
| 16 | Left Frontal Orbital Cortex | 2.83 | −12 | 22 | −26 |
| 16 | Left Frontal Medial Cortex | 2.61 | −2 | 36 | −22 |
| 16 | Left Temporal Occipital Fusiform Cortex | 2.48 | −38 | −62 | −20 |
| 16 | Left Frontal Pole | 2.78 | −20 | 50 | −20 |
| 16 | Right Frontal Medial Cortex | 2.68 | 2 | 32 | −16 |
| 16 | Left Inferior Temporal Gyrus, temporooccipital part | 3.38 | −52 | −50 | −12 |
| 16 | Right Frontal Pole | 2.62 | 40 | 36 | −10 |
| 16 | Right Brain-Stem | 3.01 | 10 | −28 | −8 |
| 16 | Right Subcallosal Cortex | 2.48 | 0 | 18 | −6 |
| 16 | Right Caudate | 2.73 | 12 | 12 | 2 |
| 16 | Left Putamen | 2.85 | −22 | 0 | 10 |
| 16 | Right Frontal Pole | 2.55 | 14 | 72 | 14 |
| 16 | Left Lateral Occipital Cortex, superior division | 2.83 | −44 | −64 | 16 |
| 16 | Right Cingulate Gyrus, posterior division | 2.75 | 8 | −50 | 22 |

| Cluster Volume ($mm^3$) | Region | $t$ | $x$ | $y$ | $z$ |
| --- | --- | --- | --- | --- | --- |
| 16 | Left Caudate | 2.71 | −14 | −12 | 20 |
| 16 | Right Lateral Occipital Cortex, superior division | 2.59 | 44 | −74 | 26 |
| 16 | Right Middle Frontal Gyrus | 2.95 | 44 | 30 | 28 |
| 16 | Right Cingulate Gyrus, anterior division | 2.65 | 2 | −4 | 30 |
| 16 | Right Cingulate Gyrus, posterior division | 2.85 | 6 | −32 | 34 |
| 16 | Right Middle Frontal Gyrus | 2.65 | 48 | 30 | 40 |
| 16 | Left Middle Frontal Gyrus | 2.91 | −30 | 8 | 56 |
| 8 | Left Brain-Stem | 3.28 | −4 | −40 | −48 |
| 8 | Left Temporal Pole | 2.45 | −36 | 10 | −46 |
| 8 | Left Temporal Fusiform Cortex, anterior division | 2.48 | −28 | −8 | −42 |
| 8 | Left Temporal Pole | 2.60 | −26 | 2 | −42 |
| 8 | Right Brain-Stem | 2.49 | 12 | −28 | −36 |
| 8 | Left Temporal Pole | 2.60 | −36 | 8 | −36 |
| 8 | Right Inferior Temporal Gyrus, posterior division | 2.48 | 56 | −12 | −30 |
| 8 | Left Temporal Pole | 2.58 | −28 | 4 | −30 |
| 8 | Right Frontal Orbital Cortex | 2.93 | 18 | 10 | −26 |
| 8 | Left Frontal Orbital Cortex | 2.44 | −16 | 26 | −24 |
| 8 | Right Temporal Occipital Fusiform Cortex | 2.48 | 44 | −56 | −22 |
| 8 | Left Amygdala | 2.47 | −26 | −4 | −22 |
| 8 | Right Frontal Pole | 2.72 | 18 | 58 | −22 |
| 8 | Right Brain-Stem | 2.52 | 6 | −34 | −20 |
| 8 | Right Frontal Pole | 2.98 | 12 | 36 | −20 |
| 8 | Right Inferior Temporal Gyrus, temporooccipital part | 2.69 | 64 | −50 | −18 |
| 8 | Right Frontal Orbital Cortex | 2.81 | 14 | 30 | −18 |
| 8 | Right Temporal Occipital Fusiform Cortex | 2.71 | 30 | −50 | −16 |
| 8 | Right Inferior Temporal Gyrus, temporooccipital part | 2.90 | 66 | −40 | −16 |
| 8 | Left Middle Temporal Gyrus, posterior division | 2.46 | −60 | −12 | −16 |
| 8 | Right Frontal Pole | 2.51 | 4 | 66 | −16 |
| 8 | Left Temporal Occipital Fusiform Cortex | 2.51 | −32 | −56 | −14 |
| 8 | Left Middle Temporal Gyrus, temporooccipital part | 2.45 | −60 | −46 | −12 |
| 8 | Right Brain-Stem | 2.84 | 8 | −34 | −10 |
| 8 | Right Paracingulate Gyrus | 2.51 | 6 | 34 | −10 |
| 8 | Left Insular Cortex | 2.52 | −44 | 10 | −6 |
| 8 | Right Frontal Pole | 2.65 | 36 | 52 | −6 |

| **Cluster Volume ($mm^3$)** | **Region** | ***t*** | ***x*** | ***y*** | ***z*** |
| --- | --- | --- | --- | --- | --- |
| 8 | Left Caudate | 2.84 | −10 | 8 | 2 |
| 8 | Left Cingulate Gyrus, anterior division | 2.48 | −4 | 40 | 6 |
| 8 | Right Frontal Pole | 2.45 | 42 | 54 | 6 |
| 8 | Right Angular Gyrus | 2.45 | 50 | −56 | 14 |
| 8 | Left Cingulate Gyrus, anterior division | 2.50 | −6 | 32 | 16 |
| 8 | Right Thalamus | 2.62 | 16 | −22 | 18 |
| 8 | Left Caudate | 2.90 | −14 | −6 | 20 |
| 8 | Left Lateral Occipital Cortex, superior division | 2.50 | −48 | −80 | 24 |
| 8 | Right Lateral Occipital Cortex, superior division | 2.47 | 40 | −74 | 26 |
| 8 | Right Lateral Occipital Cortex, superior division | 2.68 | 42 | −76 | 30 |
| 8 | Left Middle Frontal Gyrus | 2.46 | −40 | 28 | 30 |
| 8 | Left Frontal Pole | 2.76 | −14 | 52 | 30 |
| 8 | Right Cingulate Gyrus, posterior division | 2.73 | 12 | −38 | 34 |
| 8 | Left Superior Frontal Gyrus | 2.61 | −18 | 34 | 36 |
| 8 | Right Precuneus Cortex | 2.46 | 12 | −64 | 38 |
| 8 | Right Angular Gyrus | 2.49 | 48 | −56 | 40 |
| 8 | Left Lateral Occipital Cortex, superior division | 2.66 | −26 | −78 | 48 |
| 8 | Right Middle Frontal Gyrus | 2.57 | 36 | 10 | 54 |

### NLE-Only Prospective-Longitudinal Models

#### Table S19

*Robust Prospective Regression of Follow-Up General Distress on Negative Life Events*

| Predictor | $\beta$ | $SE$ | 95% CI | $t$ | Robust $df$ | $p$ | Partial $R^2$ | $BF_{10}$ | Credible ($BF_{10} \geq 3$, nominal $N$) |
|---|---|---|---|---|---|---|---|---|---|
| *Focal effects* | | | | | | | | | |
| NLE | 0.12 | 0.06 | [−0.00, 0.24] | 1.92 | 191–213 | .06 | .02 | 0.43–0.45 | Does not meet |
| *Control terms* | | | | | | | | | |
| General Distress, baseline | 0.66 | 0.05 | [0.56, 0.76] | 13.54 | 191–213 | < .001 | .46–.49 | >1000 | Meets |
| Intercept | −0.07 | 0.05 | [−0.17, 0.04] | −1.22 | 191–213 | .22 | .01 | | — |

*Note.* $N = 216$ prospective-longitudinal sample (listwise deletion). Robust $df$, partial $R^2$ and $BF_{10}$ are reported for the nominal sample size (216), the sum of the robustness weights (194.1) and the Kish effective sample size (209.8). Intercept $BF_{10}$ is uninterpretable in fully standardized models. It merits comment that the OLS fit of the same model yielded a highly significant association ($t = 3.79$, partial $R^2 = .06$, $p < .001$). Variables were z-scored over each variable's non-missing cases in the full sample. Abbreviations—$\beta$, standardized robust regression coefficient; $BF_{10}$, Bayes factor; CI, confidence interval; $df$, residual degrees of freedom (N minus estimated coefficients) rounded to the nearest integer; NLE, negative life events; OLS, ordinary least squares; partial $R^2$, squared partial correlation, $t^2 / (t^2 + df)$; $SE$, robust standard error; $t$, Student's $t$.

#### Table S20

*Robust Prospective Regression of Follow-Up Anxious Arousal on Negative Life Events*

| Predictor | $\beta$ | $SE$ | 95% CI | $t$ | Robust $df$ | $p$ | Partial $R^2$ | $BF_{10}$ | Credible ($BF_{10} \geq 3$, nominal $N$) |
|---|---|---|---|---|---|---|---|---|---|
| *Focal effects* | | | | | | | | | |
| NLE | 0.03 | 0.04 | [−0.05, 0.11] | 0.79 | 180–213 | .43 | .00 | 0.09–0.10 | Does not meet |
| *Control terms* | | | | | | | | | |
| Anxious Arousal, baseline | 0.51 | 0.04 | [0.43, 0.59] | 12.21 | 180–213 | < .001 | .41–.45 | >1000 | Meets |
| Intercept | −0.16 | 0.04 | [−0.24, −0.08] | −4.00 | 180–213 | < .001 | .07–.08 | | — |

*Note.* $N = 216$ prospective-longitudinal sample (listwise deletion). Robust $df$, partial $R^2$ and $BF_{10}$ are reported for the nominal sample size (216), the sum of the robustness weights (183.3) and the Kish effective sample size (199.0). Intercept $BF_{10}$ is uninterpretable in fully standardized models. It merits comment that the OLS fit of the same model yielded a weakly significant association ($t = 2.06$, partial $R^2 = .02$, $p = .04$). Variables were z-scored over each variable's non-missing cases in the full sample. Abbreviations—$\beta$, standardized robust regression coefficient; $BF_{10}$, Bayes factor; CI, confidence interval; $df$, residual degrees of freedom (N minus estimated coefficients) rounded to the nearest integer; NLE, negative life events; OLS, ordinary least squares; partial $R^2$, squared partial correlation, $t^2 / (t^2 + df)$; $SE$, robust standard error; $t$, Student's $t$.

#### Table S21

*Robust Prospective Regression of Follow-Up Anhedonia on Negative Life Events*

| Predictor | $\beta$ | $SE$ | 95% CI | $t$ | Robust $df$ | $p$ | Partial $R^2$ | $BF_{10}$ | Credible ($BF_{10} \geq 3$, nominal $N$) |
|---|---|---|---|---|---|---|---|---|---|
| *Focal effects* | | | | | | | | | |
| NLE | 0.02 | 0.05 | [−0.09, 0.13] | 0.39 | 194–213 | .69 | .00 | 0.07–0.08 | Does not meet |
| *Control terms* | | | | | | | | | |
| Anhedonia, baseline | 0.70 | 0.06 | [0.59, 0.81] | 12.62 | 194–213 | < .001 | .43–.45 | >1000 | Meets |
| Intercept | −0.02 | 0.05 | [−0.12, 0.09] | −0.35 | 194–213 | .72 | .00 | | — |

*Note.* $N = 216$ prospective-longitudinal sample (listwise deletion). Robust $df$, partial $R^2$ and $BF_{10}$ are reported for the nominal sample size (216), the sum of the robustness weights (197.1) and the Kish effective sample size (212.4). Intercept $BF_{10}$ is uninterpretable in fully standardized models. It merits comment that the OLS fit of the same model yielded a nil association ($t = 0.82$, partial $R^2 = .00$, $p = .42$). Variables were z-scored over each variable's non-missing cases in the full sample. Abbreviations—$\beta$, standardized robust regression coefficient; $BF_{10}$, Bayes factor; CI, confidence interval; $df$, residual degrees of freedom (N minus estimated coefficients) rounded to the nearest integer; NLE, negative life events; OLS, ordinary least squares; partial $R^2$, squared partial correlation, $t^2 / (t^2 + df)$; $SE$, robust standard error; $t$, Student's $t$.

### Cross-Sectional Models, Primary Outcomes

#### Table S22

*Robust Cross-Sectional Regression of Baseline General Distress on Central Nucleus of the Amygdala (Ce) Threat Reactivity*

| Predictor | $\beta$ | $SE$ | 95% CI | $t$ | Robust $df$ | $p$ | Partial $R^2$ | $BF_{10}$ | Credible ($BF_{10} \geq 3$, nominal $N$) |
| --- | --- | --- | --- | --- | --- | --- | --- | --- | --- |
| *Focal effects* | | | | | | | | | |
| UT-Sustained | −0.08 | 0.07 | [−0.21, 0.05] | −1.14 | 197–217 | .26 | .01 | 0.13–0.14 | Does not meet |
| CT-Phasic | 0.11 | 0.07 | [−0.03, 0.25] | 1.49 | 197–217 | .14 | .01 | 0.20–0.21 | Does not meet |
| *Control terms* | | | | | | | | | |
| Intercept | −0.08 | 0.07 | [−0.22, 0.06] | −1.18 | 197–217 | .24 | .01 | | — |

*Note.* $N = 220$ cross-sectional sample (listwise deletion). Robust $df$, partial $R^2$ and $BF_{10}$ are reported for the nominal sample size (220), the sum of the robustness weights (200.0) and the Kish effective sample size (215.4). Intercept $BF_{10}$ is uninterpretable in fully standardized models. Variables were z-scored over each variable's non-missing cases in the full sample. Abbreviations—$\beta$, standardized robust regression coefficient; $BF_{10}$, Bayes factor; Ce, central nucleus of the amygdala; CI, confidence interval; CT-Phasic, phasic hemodynamic response to certain-and-imminent threat; $df$, residual degrees of freedom (N minus estimated coefficients) rounded to the nearest integer; partial $R^2$, squared partial correlation, $t^2 / (t^2 + df)$; $SE$, robust standard error; $t$, Student's $t$; UT-Sustained, sustained hemodynamic response to uncertain-and-distal threat.

**Table S23**
*Robust Cross-Sectional Regression of Baseline Anxious Arousal on Central Nucleus of the Amygdala (Ce) Threat Reactivity*

| Predictor | $\beta$ | $SE$ | 95% CI | $t$ | Robust $df$ | $p$ | Partial $R^2$ | $BF_{10}$ | Credible ($BF_{10} \geq 3$, nominal $N$) |
| --- | --- | --- | --- | --- | --- | --- | --- | --- | --- |
| *Focal effects* | | | | | | | | | |
| UT-Sustained | −0.03 | 0.04 | [−0.11, 0.05] | −0.72 | 179–217 | .47 | .00 | 0.09–0.10 | Does not meet |
| CT-Phasic | 0.02 | 0.04 | [−0.05, 0.09] | 0.55 | 179–217 | .58 | .00 | 0.08–0.09 | Does not meet |
| *Control terms* | | | | | | | | | |
| Intercept | −0.29 | 0.06 | [−0.40, −0.17] | −4.85 | 179–217 | < .001 | .10–.12 | | — |

*Note.* $N$ = 220 cross-sectional sample (listwise deletion). Robust $df$, partial $R^2$ and $BF_{10}$ are reported for the nominal sample size (220), the sum of the robustness weights (181.7) and the Kish effective sample size (198.0). Intercept $BF_{10}$ is uninterpretable in fully standardized models. Variables were z-scored over each variable's non-missing cases in the full sample. Abbreviations—$\beta$, standardized robust regression coefficient; $BF_{10}$, Bayes factor; Ce, central nucleus of the amygdala; CI, confidence interval; CT-Phasic, phasic hemodynamic response to certain-and-imminent threat; $df$, residual degrees of freedom (N minus estimated coefficients) rounded to the nearest integer; partial $R^2$, squared partial correlation, $t^2 / (t^2 + df)$; $SE$, robust standard error; $t$, Student's $t$; UT-Sustained, sustained hemodynamic response to uncertain-and-distal threat.

**Table S24**

*Robust Cross-Sectional Regression of Baseline Anhedonia on Central Nucleus of the Amygdala (Ce) Threat Reactivity*

| Predictor | $\beta$ | *SE* | 95% CI | $t$ | Robust *df* | $p$ | Partial $R^2$ | $BF_{10}$ | Credible ($BF_{10} \geq 3$, nominal $N$) |
| --- | --- | --- | --- | --- | --- | --- | --- | --- | --- |
| *Focal effects* | | | | | | | | | |
| UT-Sustained | −0.04 | 0.07 | [−0.18, 0.10] | −0.55 | 199–217 | .58 | .00 | 0.08 | Does not meet |
| CT-Phasic | 0.18 | 0.08 | [0.02, 0.33] | 2.22 | 199–217 | .03 | .02 | 0.80–0.83 | Does not meet |
| *Control terms* | | | | | | | | | |
| Intercept | −0.01 | 0.07 | [−0.14, 0.13] | −0.11 | 199–217 | .91 | .00 | | — |

*Note.* $N = 220$ cross-sectional sample (listwise deletion). Robust *df*, partial $R^2$ and $BF_{10}$ are reported for the nominal sample size (220), the sum of the robustness weights (202.2) and the Kish effective sample size (217.5). Intercept $BF_{10}$ is uninterpretable in fully standardized models. Variables were z-scored over each variable's non-missing cases in the full sample. Abbreviations—$\beta$, standardized robust regression coefficient; $BF_{10}$, Bayes factor; Ce, central nucleus of the amygdala; CI, confidence interval; CT-Phasic, phasic hemodynamic response to certain-and-imminent threat; *df*, residual degrees of freedom (N minus estimated coefficients) rounded to the nearest integer; partial $R^2$, squared partial correlation, $t^2 / (t^2 + df)$; *SE*, robust standard error; $t$, Student's $t$; UT-Sustained, sustained hemodynamic response to uncertain-and-distal threat.

**Table S25**
*Robust Cross-Sectional Regression of Baseline General Distress on Bed Nucleus of the Stria Terminalis (BST) Threat Reactivity*

| Predictor | $\beta$ | $SE$ | 95% CI | $t$ | Robust $df$ | $p$ | Partial $R^2$ | $BF_{10}$ | Credible ($BF_{10} \geq 3$, nominal $N$) |
| --- | --- | --- | --- | --- | --- | --- | --- | --- | --- |
| *Focal effects* | | | | | | | | | |
| UT-Sustained | −0.07 | 0.07 | [−0.21, 0.08] | −0.91 | 197–217 | .37 | .00 | 0.10–0.11 | Does not meet |
| CT-Phasic | 0.01 | 0.07 | [−0.12, 0.15] | 0.17 | 197–217 | .87 | .00 | 0.07 | Does not meet |
| *Control terms* | | | | | | | | | |
| Intercept | −0.08 | 0.07 | [−0.22, 0.06] | −1.10 | 197–217 | .27 | .01 | | — |

*Note.* $N = 220$ cross-sectional sample (listwise deletion). Robust $df$, partial $R^2$ and $BF_{10}$ are reported for the nominal sample size (220), the sum of the robustness weights (200.5) and the Kish effective sample size (215.7). Intercept $BF_{10}$ is uninterpretable in fully standardized models. Variables were z-scored over each variable's non-missing cases in the full sample. Abbreviations—$\beta$, standardized robust regression coefficient; $BF_{10}$, Bayes factor; BST, bed nucleus of the stria terminalis; CI, confidence interval; CT-Phasic, phasic hemodynamic response to certain-and-imminent threat; $df$, residual degrees of freedom (N minus estimated coefficients) rounded to the nearest integer; partial $R^2$, squared partial correlation, $t^2 / (t^2 + df)$; $SE$, robust standard error; $t$, Student's $t$; UT-Sustained, sustained hemodynamic response to uncertain-and-distal threat.

**Table S26**
*Robust Cross-Sectional Regression of Baseline Anxious Arousal on Bed Nucleus of the Stria Terminalis (BST) Threat Reactivity*

| Predictor | $\beta$ | $SE$ | 95% CI | $t$ | Robust $df$ | $p$ | Partial $R^2$ | $BF_{10}$ | Credible ($BF_{10} \geq 3$, nominal $N$) |
|---|---|---|---|---|---|---|---|---|---|
| *Focal effects* | | | | | | | | | |
| UT-Sustained | 0.03 | 0.04 | [−0.06, 0.11] | 0.62 | 178–217 | .54 | .00 | 0.08–0.09 | Does not meet |
| CT-Phasic | −0.03 | 0.04 | [−0.11, 0.06] | −0.61 | 178–217 | .54 | .00 | 0.08–0.09 | Does not meet |
| *Control terms* | | | | | | | | | |
| Intercept | −0.29 | 0.06 | [−0.41, −0.17] | −4.86 | 178–217 | < .001 | .10–.12 | | — |

*Note.* $N = 220$ cross-sectional sample (listwise deletion). Robust $df$, partial $R^2$ and $BF_{10}$ are reported for the nominal sample size (220), the sum of the robustness weights (181.3) and the Kish effective sample size (197.6). Intercept $BF_{10}$ is uninterpretable in fully standardized models. Variables were z-scored over each variable's non-missing cases in the full sample. Abbreviations—$\beta$, standardized robust regression coefficient; $BF_{10}$, Bayes factor; BST, bed nucleus of the stria terminalis; CI, confidence interval; CT-Phasic, phasic hemodynamic response to certain-and-imminent threat; $df$, residual degrees of freedom (N minus estimated coefficients) rounded to the nearest integer; partial $R^2$, squared partial correlation, $t^2 / (t^2 + df)$; $SE$, robust standard error; $t$, Student's $t$; UT-Sustained, sustained hemodynamic response to uncertain-and-distal threat.

#### Table S27

*Robust Cross-Sectional Regression of Baseline Anhedonia on Bed Nucleus of the Stria Terminalis (BST) Threat Reactivity*

| Predictor | $\beta$ | $SE$ | 95% CI | $t$ | Robust $df$ | $p$ | Partial $R^2$ | $BF_{10}$ | Credible ($BF_{10} \geq 3$, nominal $N$) |
| --- | --- | --- | --- | --- | --- | --- | --- | --- | --- |
| *Focal effects* | | | | | | | | | |
| UT-Sustained | −0.03 | 0.07 | [−0.17, 0.12] | −0.36 | 200–217 | .72 | .00 | 0.07 | Does not meet |
| CT-Phasic | 0.00 | 0.07 | [−0.14, 0.14] | 0.02 | 200–217 | .98 | .00 | 0.07 | Does not meet |
| *Control terms* | | | | | | | | | |
| Intercept | 0.00 | 0.07 | [−0.14, 0.14] | −0.04 | 200–217 | .97 | .00 | | — |

*Note.* $N = 220$ cross-sectional sample (listwise deletion). Robust $df$, partial $R^2$ and $BF_{10}$ are reported for the nominal sample size (220), the sum of the robustness weights (203.4) and the Kish effective sample size (218.0). Intercept $BF_{10}$ is uninterpretable in fully standardized models. Variables were z-scored over each variable's non-missing cases in the full sample. Abbreviations—$\beta$, standardized robust regression coefficient; $BF_{10}$, Bayes factor; BST, bed nucleus of the stria terminalis; CI, confidence interval; CT-Phasic, phasic hemodynamic response to certain-and-imminent threat; $df$, residual degrees of freedom (N minus estimated coefficients) rounded to the nearest integer; partial $R^2$, squared partial correlation, $t^2 / (t^2 + df)$; $SE$, robust standard error; $t$, Student's $t$; UT-Sustained, sustained hemodynamic response to uncertain-and-distal threat.

#### Table S28

*Robust Cross-Sectional Regression of Baseline General Distress on Periaqueductal Gray (PAG) Threat Reactivity*

| Predictor | $\beta$ | *SE* | 95% CI | $t$ | Robust *df* | $p$ | Partial $R^2$ | $BF_{10}$ | Credible ($BF_{10} \geq 3$, nominal $N$) |
| --- | --- | --- | --- | --- | --- | --- | --- | --- | --- |
| *Focal effects* | | | | | | | | | |
| UT-Sustained | −0.05 | 0.06 | [−0.16, 0.07] | −0.76 | 198–217 | .45 | .00 | 0.09 | Does not meet |
| CT-Phasic | 0.01 | 0.06 | [−0.11, 0.12] | 0.14 | 198–217 | .89 | .00 | 0.07 | Does not meet |
| *Control terms* | | | | | | | | | |
| Intercept | −0.08 | 0.07 | [−0.22, 0.06] | −1.15 | 198–217 | .25 | .01 | | — |

*Note.* $N$ = 220 cross-sectional sample (listwise deletion). Robust *df*, partial $R^2$ and $BF_{10}$ are reported for the nominal sample size (220), the sum of the robustness weights (200.6) and the Kish effective sample size (215.6). Intercept $BF_{10}$ is uninterpretable in fully standardized models. Variables were z-scored over each variable's non-missing cases in the full sample. Abbreviations—$\beta$, standardized robust regression coefficient; $BF_{10}$, Bayes factor; CI, confidence interval; CT-Phasic, phasic hemodynamic response to certain-and-imminent threat; *df*, residual degrees of freedom (N minus estimated coefficients) rounded to the nearest integer; PAG, periaqueductal gray; partial $R^2$, squared partial correlation, $t^2 / (t^2 + df)$; *SE*, robust standard error; $t$, Student's $t$; UT-Sustained, sustained hemodynamic response to uncertain-and-distal threat.

#### Table S29

*Robust Cross-Sectional Regression of Baseline Anxious Arousal on Periaqueductal Gray (PAG) Threat Reactivity*

| Predictor | $\beta$ | $SE$ | 95% CI | $t$ | Robust $df$ | $p$ | Partial $R^2$ | $BF_{10}$ | Credible ($BF_{10} \geq 3$, nominal $N$) |
|---|---|---|---|---|---|---|---|---|---|
| *Focal effects* | | | | | | | | | |
| UT-Sustained | −0.10 | 0.05 | [−0.19, −0.01] | −2.21 | 180–217 | .03 | .02–.03 | 0.77–0.85 | Does not meet |
| CT-Phasic | 0.09 | 0.04 | [0.02, 0.17] | 2.53 | 180–217 | .01 | .03 | 1.67–1.84 | Does not meet |
| *Control terms* | | | | | | | | | |
| Intercept | −0.28 | 0.06 | [−0.39, −0.16] | −4.74 | 180–217 | < .001 | .09–.11 | | — |

*Note.* $N = 220$ cross-sectional sample (listwise deletion). Robust $df$, partial $R^2$ and $BF_{10}$ are reported for the nominal sample size (220), the sum of the robustness weights (182.8) and the Kish effective sample size (199.1). Intercept $BF_{10}$ is uninterpretable in fully standardized models. Variables were z-scored over each variable's non-missing cases in the full sample. Abbreviations—$\beta$, standardized robust regression coefficient; $BF_{10}$, Bayes factor; CI, confidence interval; CT-Phasic, phasic hemodynamic response to certain-and-imminent threat; $df$, residual degrees of freedom (N minus estimated coefficients) rounded to the nearest integer; PAG, periaqueductal gray; partial $R^2$, squared partial correlation, $t^2 / (t^2 + df)$; $SE$, robust standard error; $t$, Student's $t$; UT-Sustained, sustained hemodynamic response to uncertain-and-distal threat.

**Table S30**

*Robust Cross-Sectional Regression of Baseline Anhedonia on Periaqueductal Gray (PAG) Threat Reactivity*

| Predictor | $\beta$ | *SE* | 95% CI | $t$ | Robust *df* | $p$ | Partial $R^2$ | $BF_{10}$ | Credible ($BF_{10} \geq 3$, nominal $N$) |
|---|---|---|---|---|---|---|---|---|---|
| *Focal effects* | | | | | | | | | |
| UT-Sustained | 0.03 | 0.07 | [−0.10, 0.16] | 0.47 | 200–217 | .64 | .00 | 0.08 | Does not meet |
| CT-Phasic | −0.02 | 0.07 | [−0.17, 0.12] | −0.30 | 200–217 | .77 | .00 | 0.07 | Does not meet |
| *Control terms* | | | | | | | | | |
| Intercept | 0.00 | 0.07 | [−0.14, 0.14] | −0.04 | 200–217 | .97 | .00 | | — |

*Note.* $N = 220$ cross-sectional sample (listwise deletion). Robust *df*, partial $R^2$ and $BF_{10}$ are reported for the nominal sample size (220), the sum of the robustness weights (203.5) and the Kish effective sample size (218.0). Intercept $BF_{10}$ is uninterpretable in fully standardized models. Variables were z-scored over each variable's non-missing cases in the full sample. Abbreviations—$\beta$, standardized robust regression coefficient; $BF_{10}$, Bayes factor; CI, confidence interval; CT-Phasic, phasic hemodynamic response to certain-and-imminent threat; *df*, residual degrees of freedom (N minus estimated coefficients) rounded to the nearest integer; PAG, periaqueductal gray; partial $R^2$, squared partial correlation, $t^2 / (t^2 + df)$; *SE*, robust standard error; $t$, Student's $t$; UT-Sustained, sustained hemodynamic response to uncertain-and-distal threat.

**Table S31**

*Robust Cross-Sectional Regression of Baseline General Distress on Frontocortical Composite Threat Reactivity*

| Predictor | $\beta$ | *SE* | 95% CI | $t$ | Robust *df* | $p$ | Partial $R^2$ | $BF_{10}$ | Credible ($BF_{10} \geq 3$, nominal $N$) |
|---|---|---|---|---|---|---|---|---|---|
| *Focal effects* | | | | | | | | | |
| UT-Sustained | 0.05 | 0.08 | [−0.11, 0.22] | 0.65 | 198–217 | .52 | .00 | 0.08–0.09 | Does not meet |
| CT-Phasic | −0.13 | 0.08 | [−0.29, 0.03] | −1.58 | 198–217 | .12 | .01 | 0.24–0.25 | Does not meet |
| *Control terms* | | | | | | | | | |
| Intercept | −0.07 | 0.07 | [−0.21, 0.06] | −1.08 | 198–217 | .28 | .01 | | — |

*Note.* $N = 220$ cross-sectional sample (listwise deletion). Robust *df*, partial $R^2$ and $BF_{10}$ are reported for the nominal sample size (220), the sum of the robustness weights (200.7) and the Kish effective sample size (215.8). Intercept $BF_{10}$ is uninterpretable in fully standardized models. Variables were z-scored over each variable's non-missing cases in the full sample. Abbreviations—$\beta$, standardized robust regression coefficient; $BF_{10}$, Bayes factor; CI, confidence interval; CT-Phasic, phasic hemodynamic response to certain-and-imminent threat; *df*, residual degrees of freedom (N minus estimated coefficients) rounded to the nearest integer; partial $R^2$, squared partial correlation, $t^2 / (t^2 + df)$; *SE*, robust standard error; $t$, Student's $t$; UT-Sustained, sustained hemodynamic response to uncertain-and-distal threat.

**Table S32**
*Robust Cross-Sectional Regression of Baseline Anxious Arousal on Frontocortical Composite Threat Reactivity*

| Predictor | $\beta$ | $SE$ | 95% CI | $t$ | Robust $df$ | $p$ | Partial $R^2$ | $BF_{10}$ | Credible ($BF_{10} \geq 3$, nominal $N$) |
|---|---|---|---|---|---|---|---|---|---|
| *Focal effects* | | | | | | | | | |
| UT-Sustained | 0.04 | 0.04 | [−0.05, 0.12] | 0.82 | 179–217 | .41 | .00 | 0.09–0.10 | Does not meet |
| CT-Phasic | −0.03 | 0.04 | [−0.12, 0.05] | −0.77 | 179–217 | .44 | .00 | 0.09–0.10 | Does not meet |
| *Control terms* | | | | | | | | | |
| Intercept | −0.28 | 0.06 | [−0.40, −0.17] | −4.82 | 179–217 | < .001 | .10–.12 | | — |

*Note.* $N = 220$ cross-sectional sample (listwise deletion). Robust $df$, partial $R^2$ and $BF_{10}$ are reported for the nominal sample size (220), the sum of the robustness weights (181.8) and the Kish effective sample size (198.3). Intercept $BF_{10}$ is uninterpretable in fully standardized models. Variables were z-scored over each variable's non-missing cases in the full sample. Abbreviations—$\beta$, standardized robust regression coefficient; $BF_{10}$, Bayes factor; CI, confidence interval; CT-Phasic, phasic hemodynamic response to certain-and-imminent threat; $df$, residual degrees of freedom (N minus estimated coefficients) rounded to the nearest integer; partial $R^2$, squared partial correlation, $t^2 / (t^2 + df)$; $SE$, robust standard error; $t$, Student's $t$; UT-Sustained, sustained hemodynamic response to uncertain-and-distal threat.

**Table S33**

*Robust Cross-Sectional Regression of Baseline Anhedonia on Frontocortical Composite Threat Reactivity*

| Predictor | $\beta$ | $SE$ | 95% CI | $t$ | Robust $df$ | $p$ | Partial $R^2$ | $BF_{10}$ | Credible ($BF_{10} \geq 3$, nominal $N$) |
|---|---|---|---|---|---|---|---|---|---|
| *Focal effects* | | | | | | | | | |
| UT-Sustained | 0.09 | 0.09 | [−0.09, 0.27] | 0.94 | 200–217 | .35 | .00 | 0.11 | Does not meet |
| CT-Phasic | −0.17 | 0.09 | [−0.35, 0.02] | −1.79 | 200–217 | .07 | .01–.02 | 0.34–0.35 | Does not meet |
| *Control terms* | | | | | | | | | |
| Intercept | 0.00 | 0.07 | [−0.14, 0.14] | 0.02 | 200–217 | .99 | .00 | | — |

*Note.* $N$ = 220 cross-sectional sample (listwise deletion). Robust $df$, partial $R^2$ and $BF_{10}$ are reported for the nominal sample size (220), the sum of the robustness weights (202.9) and the Kish effective sample size (217.8). Intercept $BF_{10}$ is uninterpretable in fully standardized models. Variables were z-scored over each variable's non-missing cases in the full sample. Abbreviations—$\beta$, standardized robust regression coefficient; $BF_{10}$, Bayes factor; CI, confidence interval; CT-Phasic, phasic hemodynamic response to certain-and-imminent threat; $df$, residual degrees of freedom (N minus estimated coefficients) rounded to the nearest integer; partial $R^2$, squared partial correlation, $t^2 / (t^2 + df)$; $SE$, robust standard error; $t$, Student's $t$; UT-Sustained, sustained hemodynamic response to uncertain-and-distal threat.

**Table S34**
*Robust Cross-Sectional Regression of Baseline General Distress on Whole-Brain NA Signature Threat Reactivity*

| Predictor | $\beta$ | $SE$ | 95% CI | $t$ | Robust $df$ | $p$ | Partial $R^2$ | $BF_{10}$ | Credible ($BF_{10} \geq 3$, nominal $N$) |
|---|---|---|---|---|---|---|---|---|---|
| *Focal effects* | | | | | | | | | |
| UT-Sustained | 0.05 | 0.07 | [−0.09, 0.19] | 0.68 | 197–217 | .49 | .00 | 0.09 | Does not meet |
| CT-Phasic | 0.01 | 0.07 | [−0.13, 0.16] | 0.19 | 197–217 | .85 | .00 | 0.07 | Does not meet |
| *Control terms* | | | | | | | | | |
| Intercept | −0.08 | 0.07 | [−0.22, 0.06] | −1.10 | 197–217 | .27 | .01 | | — |

*Note.* $N$ = 220 cross-sectional sample (listwise deletion). Robust $df$, partial $R^2$ and $BF_{10}$ are reported for the nominal sample size (220), the sum of the robustness weights (199.8) and the Kish effective sample size (215.5). Intercept $BF_{10}$ is uninterpretable in fully standardized models. Variables were z-scored over each variable's non-missing cases in the full sample. Abbreviations—$\beta$, standardized robust regression coefficient; $BF_{10}$, Bayes factor; CI, confidence interval; CT-Phasic, phasic hemodynamic response to certain-and-imminent threat; $df$, residual degrees of freedom (N minus estimated coefficients) rounded to the nearest integer; NA, negative affect; partial $R^2$, squared partial correlation, $t^2 / (t^2 + df)$; $SE$, robust standard error; $t$, Student's $t$; UT-Sustained, sustained hemodynamic response to uncertain-and-distal threat.

**Table S35**
*Robust Cross-Sectional Regression of Baseline Anxious Arousal on Whole-Brain NA Signature Threat Reactivity*

| Predictor | $\beta$ | *SE* | 95% CI | $t$ | Robust *df* | $p$ | Partial $R^2$ | $BF_{10}$ | Credible ($BF_{10} \geq 3$, nominal $N$) |
| --- | --- | --- | --- | --- | --- | --- | --- | --- | --- |
| *Focal effects* | | | | | | | | | |
| UT-Sustained | 0.02 | 0.05 | [−0.07, 0.11] | 0.46 | 177–217 | .65 | .00 | 0.07–0.08 | Does not meet |
| CT-Phasic | −0.06 | 0.04 | [−0.13, 0.02] | −1.42 | 177–217 | .16 | .01 | 0.18–0.20 | Does not meet |
| *Control terms* | | | | | | | | | |
| Intercept | −0.30 | 0.06 | [−0.41, −0.18] | −4.97 | 177–217 | < .001 | .10–.12 | | — |

*Note.* $N = 220$ cross-sectional sample (listwise deletion). Robust *df*, partial $R^2$ and $BF_{10}$ are reported for the nominal sample size (220), the sum of the robustness weights (180.5) and the Kish effective sample size (196.7). Intercept $BF_{10}$ is uninterpretable in fully standardized models. Variables were z-scored over each variable's non-missing cases in the full sample. Abbreviations—$\beta$, standardized robust regression coefficient; $BF_{10}$, Bayes factor; CI, confidence interval; CT-Phasic, phasic hemodynamic response to certain-and-imminent threat; *df*, residual degrees of freedom (N minus estimated coefficients) rounded to the nearest integer; NA, negative affect; partial $R^2$, squared partial correlation, $t^2 / (t^2 + df)$; *SE*, robust standard error; $t$, Student's $t$; UT-Sustained, sustained hemodynamic response to uncertain-and-distal threat.

#### Table S36

*Robust Cross-Sectional Regression of Baseline Anhedonia on Whole-Brain NA Signature Threat Reactivity*

| Predictor | $\beta$ | $SE$ | 95% CI | $t$ | Robust $df$ | $p$ | Partial $R^2$ | $BF_{10}$ | Credible ($BF_{10} \geq 3$, nominal $N$) |
| --- | --- | --- | --- | --- | --- | --- | --- | --- | --- |
| *Focal effects* | | | | | | | | | |
| UT-Sustained | 0.02 | 0.08 | [−0.12, 0.17] | 0.31 | 200–217 | .76 | .00 | 0.07 | Does not meet |
| CT-Phasic | −0.03 | 0.07 | [−0.17, 0.11] | −0.39 | 200–217 | .70 | .00 | 0.07–0.08 | Does not meet |
| *Control terms* | | | | | | | | | |
| Intercept | 0.00 | 0.07 | [−0.14, 0.14] | −0.04 | 200–217 | .97 | .00 | | — |

*Note.* $N$ = 220 cross-sectional sample (listwise deletion). Robust $df$, partial $R^2$ and $BF_{10}$ are reported for the nominal sample size (220), the sum of the robustness weights (203.3) and the Kish effective sample size (217.9). Intercept $BF_{10}$ is uninterpretable in fully standardized models. Variables were z-scored over each variable's non-missing cases in the full sample. Abbreviations—$\beta$, standardized robust regression coefficient; $BF_{10}$, Bayes factor; CI, confidence interval; CT-Phasic, phasic hemodynamic response to certain-and-imminent threat; $df$, residual degrees of freedom (N minus estimated coefficients) rounded to the nearest integer; NA, negative affect; partial $R^2$, squared partial correlation, $t^2 / (t^2 + df)$; $SE$, robust standard error; $t$, Student's $t$; UT-Sustained, sustained hemodynamic response to uncertain-and-distal threat.

### Credible Prospective-Longitudinal Model: Frontocortical Composite and General Distress

#### Table S37

*Robust Prospective Regression of Follow-Up General Distress on Frontocortical Composite Threat Reactivity, Moderated by Negative Life Events*

| Predictor | $\beta$ | $SE$ | 95% CI | $t$ | Robust $df$ | $p$ | Partial $R^2$ | $BF_{10}$ | Credible ($BF_{10} \geq 3$, nominal $N$) |
| --- | --- | --- | --- | --- | --- | --- | --- | --- | --- |
| *Focal effects* | | | | | | | | | |
| UT-Sustained | 0.13 | 0.06 | [0.01, 0.26] | 2.12 | 187–209 | .04 | .02 | 0.64–0.67 | Does not meet |
| CT-Phasic | −0.16 | 0.06 | [−0.27, −0.05] | −2.77 | 187–209 | .006 | .04 | 3.19–3.37 | Meets |
| UT-Sustained × NLE | 0.04 | 0.07 | [−0.09, 0.17] | 0.58 | 187–209 | .56 | .00 | 0.08–0.09 | Does not meet |
| CT-Phasic × NLE | 0.04 | 0.04 | [−0.05, 0.13] | 0.87 | 187–209 | .38 | .00 | 0.10 | Does not meet |
| *Control terms* | | | | | | | | | |
| NLE | 0.14 | 0.06 | [0.01, 0.26] | 2.14 | 187–209 | .03 | .02 | 0.68–0.71 | Does not meet |
| General Distress, baseline | 0.65 | 0.05 | [0.55, 0.75] | 12.61 | 187–209 | < .001 | .43–.46 | >1000 | Meets |
| Intercept | −0.06 | 0.05 | [−0.16, 0.04] | −1.13 | 187–209 | .26 | .01 | | — |

*Note.* $N$ = 216 prospective-longitudinal sample (listwise deletion). Robust $df$, partial $R^2$ and $BF_{10}$ are reported for the nominal sample size (216), the sum of the robustness weights (194.4) and the Kish effective sample size (209.3). Intercept $BF_{10}$ is uninterpretable in fully standardized models. Variables were z-scored over each variable's non-missing cases in the full sample. Abbreviations—$\beta$, standardized robust regression coefficient; $BF_{10}$, Bayes factor; CI, confidence interval; CT-Phasic, phasic hemodynamic response to certain-and-imminent threat; $df$, residual degrees of freedom (N minus estimated coefficients) rounded to the nearest integer; NLE, negative life events; partial $R^2$, squared partial correlation, $t^2 / (t^2 + df)$; $SE$, robust standard error; $t$, Student's $t$; UT-Sustained, sustained hemodynamic response to uncertain-and-distal threat.

#### Frontocortical Composite and General Distress: Partial-Regression Figure

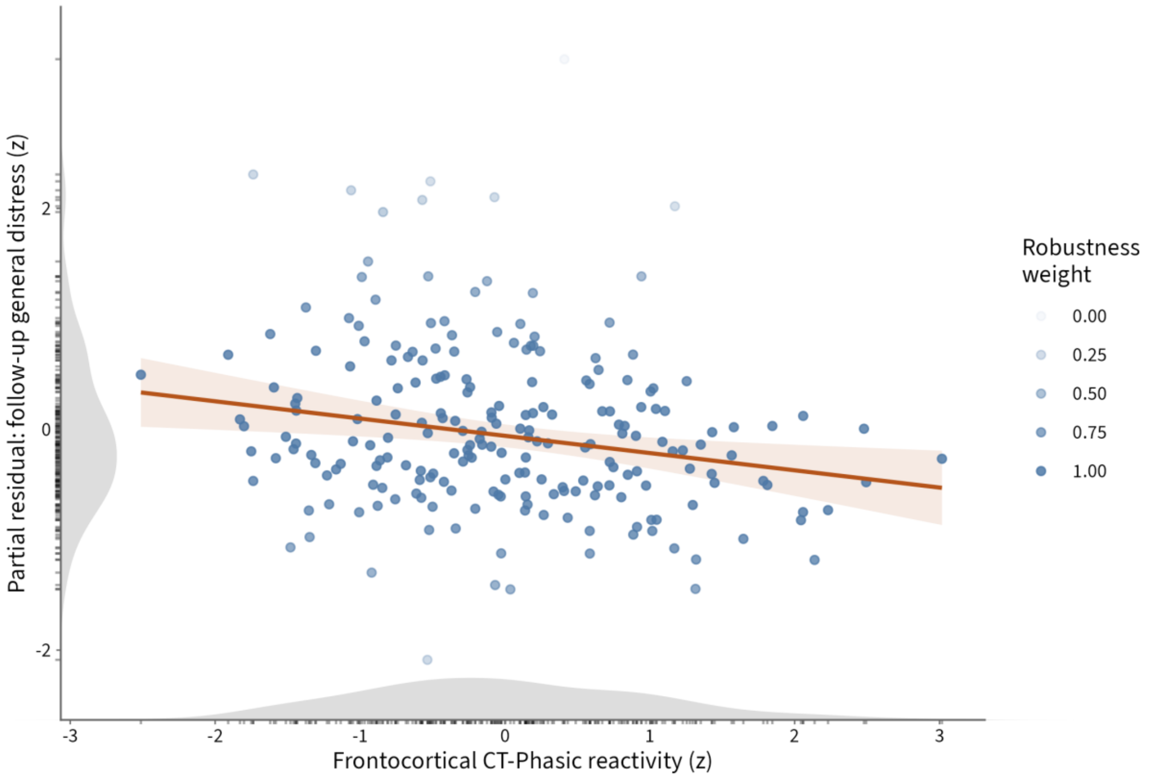


**Supplementary Figure S4. Partial-regression for the frontocortical CT-Phasic association with general distress.** Greater phasic frontocortical reactivity to certain-and-imminent threat was associated with a more favorable longitudinal course of general-distress symptoms, adjusting for baseline general distress, UT-Sustained reactivity, NLE exposure, and the NLE interactions ($N = 216$; $\beta = -0.16$, $t(187–209) = -2.77$, $p = .006$, $BF_{10} = 3.19–3.37$). $BF_{10}$ and *df* are reported as ranges across three sample-size estimates: nominal, sum of robustness weights, and Kish effective sample size. The regression slope depicts the partial association at average NLE (±95% CI). Opacity depicts the degree to which each case contributed to the fit (near-transparent: zero-weighted; opaque: full-weighted). Data are plotted for the full range of each variable (“autoscaled”). Abbreviations—$BF_{10}$, Bayes factor; CI, confidence interval; CT-Phasic, phasic hemodynamic response to certain-and-imminent threat; *df*, degrees of freedom; NLE, negative life events; UT-Sustained, sustained hemodynamic response to uncertain-and-distal threat.

### Robustness Tests: Frontocortical Composite and General Distress

#### Table S38

*Robustness of* Credible *General-Distress Associations, Main Effects (Frontocortical Composite)*

| | Full Sample | | | Bad-Leverage Cases Dropped | | | | Bad-Leverage and Vertical Outliers Dropped | | | | |
|---|---|---|---|---|---|---|---|---|---|---|---|---|
| Effect | $\beta$ | $p$ | $BF_{10}$ | $n$ | $\beta$ | $p$ | $BF_{10}$ | $n$ | $\beta$ | $p$ | $BF_{10}$ | Robustness Verdict |
| Frontocortical CT-Phasic → General Distress at follow-up | −0.16 | .006 | 3.19 | 208 | −0.16 | .002 | 7.73 | 207 | −0.16 | .002 | 8.26 | Robust |

Note. MM -robust regression is more resistant to predictor ($x$) and outcome ($y$) outliers than either ordinary least squares (OLS) regression or Tukey biweight robust regression (M estimator), but it is an imperfect safeguard (Yohai, 1987). A case that is extreme on the predictors can still exert an undue influence on model fit. Therefore, a two-stage refit was used to test whether credible effects survive the exclusion of a limited number of influential observations. In Stage 1, bad-leverage cases were excluded (<6%) and the robust regression was refit. Bad-leverage cases are extreme on the predictors ($x$) and poorly fitted by the model. In Stage 2, both bad-leverage cases and vertical outliers (y) were excluded (<12%) and the model was again refit. Vertical outliers are poorly fitted but not extreme on the predictors. At each stage, Bayesian credibility was re-evaluated at the nominal sample size. Effects were classified as "robust" if they remained credible after both refits, "marginal" if they remained credible after the first refit but not the second, and "fragile" if they were not credible after the first refit. $N$ = 216 prospective-longitudinal sample (listwise deletion). Variables were z-scored over each variable’s non-missing cases in the full sample. Statistics are reported at the nominal sample size. Abbreviations—$\beta$, standardized robust regression coefficient; $BF_{10}$, Bayes factor; CT-Phasic, phasic hemodynamic response to certain-and-imminent threat; n, number of cases retained.

#### Prospective-Longitudinal Models Without a Credible Brain Association, Primary Outcomes

##### Table S39

*Robust Prospective Regression of Follow-Up General Distress on Central Nucleus of the Amygdala (Ce) Threat Reactivity, Moderated by Negative Life Events*

| Predictor | $\beta$ | $SE$ | 95% CI | $t$ | Robust $df$ | $p$ | Partial $R^2$ | $BF_{10}$ | Credible ($BF_{10} \geq 3$, nominal $N$) |
| --- | --- | --- | --- | --- | --- | --- | --- | --- | --- |
| *Focal effects* | | | | | | | | | |
| UT-Sustained | −0.04 | 0.05 | [−0.14, 0.06] | −0.83 | 186–209 | .41 | .00 | 0.10 | Does not meet |
| CT-Phasic | 0.00 | 0.06 | [−0.12, 0.12] | −0.02 | 186–209 | .98 | .00 | 0.07 | Does not meet |
| UT-Sustained × NLE | 0.09 | 0.06 | [−0.03, 0.21] | 1.43 | 186–209 | .15 | .01 | 0.19–0.20 | Does not meet |
| CT-Phasic × NLE | −0.01 | 0.10 | [−0.21, 0.18] | −0.15 | 186–209 | .88 | .00 | 0.07 | Does not meet |
| *Control terms* | | | | | | | | | |
| NLE | 0.13 | 0.06 | [0.01, 0.25] | 2.15 | 186–209 | .03 | .02 | 0.68–0.72 | Does not meet |
| General Distress, baseline | 0.66 | 0.05 | [0.56, 0.75] | 13.88 | 186–209 | < .001 | .48–.51 | >1000 | Meets |
| Intercept | −0.08 | 0.05 | [−0.18, 0.03] | −1.41 | 186–209 | .16 | .01 | | — |

*Note.* $N = 216$ prospective-longitudinal sample (listwise deletion). Robust $df$, partial $R^2$ and $BF_{10}$ are reported for the nominal sample size (216), the sum of the robustness weights (193.5) and the Kish effective sample size (209.4). Intercept $BF_{10}$ is uninterpretable in fully standardized models. Variables were z-scored over each variable's non-missing cases in the full sample. Abbreviations—$\beta$, standardized robust regression coefficient; $BF_{10}$, Bayes factor; Ce, central nucleus of the amygdala; CI, confidence interval; CT-Phasic, phasic hemodynamic response to certain-and-imminent threat; $df$, residual degrees of freedom (N minus estimated coefficients) rounded to the nearest integer; NLE, negative life events; partial $R^2$, squared partial correlation, $t^2 / (t^2 + df)$; $SE$, robust standard error; $t$, Student's $t$; UT-Sustained, sustained hemodynamic response to uncertain-and-distal threat.

**Table S40**
*Robust Prospective Regression of Follow-Up Anxious Arousal on Central Nucleus of the Amygdala (Ce) Threat Reactivity, Moderated by Negative Life Events*

| Predictor | $\beta$ | $SE$ | 95% CI | $t$ | Robust $df$ | $p$ | Partial $R^2$ | $BF_{10}$ | Credible ($BF_{10} \geq 3$, nominal $N$) |
| --- | --- | --- | --- | --- | --- | --- | --- | --- | --- |
| *Focal effects* | | | | | | | | | |
| UT-Sustained | −0.02 | 0.03 | [−0.09, 0.04] | −0.70 | 176–209 | .49 | .00 | 0.09 | Does not meet |
| CT-Phasic | 0.05 | 0.04 | [−0.02, 0.12] | 1.35 | 176–209 | .18 | .01 | 0.17–0.18 | Does not meet |
| UT-Sustained × NLE | 0.03 | 0.04 | [−0.05, 0.11] | 0.76 | 176–209 | .45 | .00 | 0.09–0.10 | Does not meet |
| CT-Phasic × NLE | −0.05 | 0.05 | [−0.16, 0.05] | −1.01 | 176–209 | .31 | .00–.01 | 0.11–0.12 | Does not meet |
| *Control terms* | | | | | | | | | |
| NLE | 0.03 | 0.04 | [−0.05, 0.10] | 0.69 | 176–209 | .49 | .00 | 0.09 | Does not meet |
| Anxious Arousal, baseline | 0.50 | 0.04 | [0.42, 0.59] | 12.07 | 176–209 | < .001 | .41–.45 | >1000 | Meets |
| Intercept | −0.17 | 0.04 | [−0.24, −0.09] | −4.26 | 176–209 | < .001 | .08–.09 | | — |

*Note.* $N$ = 216 prospective-longitudinal sample (listwise deletion). Robust $df$, partial $R^2$ and $BF_{10}$ are reported for the nominal sample size (216), the sum of the robustness weights (183.1) and the Kish effective sample size (198.4). Intercept $BF_{10}$ is uninterpretable in fully standardized models. Variables were z-scored over each variable's non-missing cases in the full sample. Abbreviations—$\beta$, standardized robust regression coefficient; $BF_{10}$, Bayes factor; Ce, central nucleus of the amygdala; CI, confidence interval; CT-Phasic, phasic hemodynamic response to certain-and-imminent threat; $df$, residual degrees of freedom (N minus estimated coefficients) rounded to the nearest integer; NLE, negative life events; partial $R^2$, squared partial correlation, $t^2 / (t^2 + df)$; $SE$, robust standard error; $t$, Student's $t$; UT-Sustained, sustained hemodynamic response to uncertain-and-distal threat.

**Table S41**
*Robust Prospective Regression of Follow-Up Anhedonia on Central Nucleus of the Amygdala (Ce) Threat Reactivity, Moderated by Negative Life Events*

| Predictor | $\beta$ | *SE* | 95% CI | $t$ | Robust *df* | $p$ | Partial $R^2$ | $BF_{10}$ | Credible ($BF_{10} \geq 3$, nominal $N$) |
|---|---|---|---|---|---|---|---|---|---|
| *Focal effects* | | | | | | | | | |
| UT-Sustained | 0.13 | 0.05 | [0.04, 0.22] | 2.71 | 191–209 | .007 | .03–.04 | 2.65–2.77 | Does not meet |
| CT-Phasic | −0.06 | 0.07 | [−0.19, 0.07] | −0.94 | 191–209 | .35 | .00 | 0.11 | Does not meet |
| UT-Sustained × NLE | 0.00 | 0.06 | [−0.11, 0.11] | 0.03 | 191–209 | .98 | .00 | 0.07 | Does not meet |
| CT-Phasic × NLE | −0.12 | 0.09 | [−0.29, 0.05] | −1.40 | 191–209 | .16 | .01 | 0.18–0.19 | Does not meet |
| *Control terms* | | | | | | | | | |
| NLE | −0.01 | 0.05 | [−0.11, 0.09] | −0.14 | 191–209 | .89 | .00 | 0.07 | Does not meet |
| Anhedonia, baseline | 0.70 | 0.05 | [0.59, 0.80] | 12.88 | 191–209 | < .001 | .44–.47 | >1000 | Meets |
| Intercept | −0.02 | 0.05 | [−0.12, 0.09] | −0.32 | 191–209 | .75 | .00 | | — |

*Note.* $N$ = 216 prospective-longitudinal sample (listwise deletion). Robust *df*, partial $R^2$ and $BF_{10}$ are reported for the nominal sample size (216), the sum of the robustness weights (197.9) and the Kish effective sample size (212.9). Intercept $BF_{10}$ is uninterpretable in fully standardized models. Variables were z-scored over each variable's non-missing cases in the full sample. Abbreviations—$\beta$, standardized robust regression coefficient; $BF_{10}$, Bayes factor; Ce, central nucleus of the amygdala; CI, confidence interval; CT-Phasic, phasic hemodynamic response to certain-and-imminent threat; *df*, residual degrees of freedom (N minus estimated coefficients) rounded to the nearest integer; NLE, negative life events; partial $R^2$, squared partial correlation, $t^2 / (t^2 + df)$; *SE*, robust standard error; $t$, Student's $t$; UT-Sustained, sustained hemodynamic response to uncertain-and-distal threat.

**Table S42**

*Robust Prospective Regression of Follow-Up General Distress on Bed Nucleus of the Stria Terminalis (BST) Threat Reactivity, Moderated by Negative Life Events*

| Predictor | $\beta$ | $SE$ | 95% CI | $t$ | Robust $df$ | $p$ | Partial $R^2$ | $BF_{10}$ | Credible ($BF_{10} \geq 3$, nominal $N$) |
|---|---|---|---|---|---|---|---|---|---|
| *Focal effects* | | | | | | | | | |
| UT-Sustained | −0.03 | 0.05 | [−0.12, 0.06] | −0.65 | 187–209 | .51 | .00 | 0.08–0.09 | Does not meet |
| CT-Phasic | 0.03 | 0.05 | [−0.08, 0.13] | 0.54 | 187–209 | .59 | .00 | 0.08 | Does not meet |
| UT-Sustained × NLE | 0.05 | 0.04 | [−0.04, 0.13] | 1.09 | 187–209 | .28 | .01 | 0.12–0.13 | Does not meet |
| CT-Phasic × NLE | 0.05 | 0.05 | [−0.04, 0.14] | 1.09 | 187–209 | .28 | .01 | 0.12–0.13 | Does not meet |
| *Control terms* | | | | | | | | | |
| NLE | 0.12 | 0.06 | [0.01, 0.23] | 2.12 | 187–209 | .04 | .02 | 0.64–0.68 | Does not meet |
| General Distress, baseline | 0.66 | 0.05 | [0.57, 0.75] | 13.84 | 187–209 | < .001 | .48–.51 | >1000 | Meets |
| Intercept | −0.07 | 0.05 | [−0.17, 0.03] | −1.32 | 187–209 | .19 | .01 | | — |

*Note.* $N$ = 216 prospective-longitudinal sample (listwise deletion). Robust $df$, partial $R^2$ and $BF_{10}$ are reported for the nominal sample size (216), the sum of the robustness weights (194.2) and the Kish effective sample size (209.6). Intercept $BF_{10}$ is uninterpretable in fully standardized models. Variables were z-scored over each variable's non-missing cases in the full sample. Abbreviations—$\beta$, standardized robust regression coefficient; $BF_{10}$, Bayes factor; BST, bed nucleus of the stria terminalis; CI, confidence interval; CT-Phasic, phasic hemodynamic response to certain-and-imminent threat; $df$, residual degrees of freedom (N minus estimated coefficients) rounded to the nearest integer; NLE, negative life events; partial $R^2$, squared partial correlation, $t^2 / (t^2 + df)$; $SE$, robust standard error; $t$, Student's $t$; UT-Sustained, sustained hemodynamic response to uncertain-and-distal threat.

**Table S43**
*Robust Prospective Regression of Follow-Up Anxious Arousal on Bed Nucleus of the Stria Terminalis (BST) Threat Reactivity, Moderated by Negative Life Events*

| Predictor | $\beta$ | $SE$ | 95% CI | $t$ | Robust $df$ | $p$ | Partial $R^2$ | $BF_{10}$ | Credible ($BF_{10} \geq 3$, nominal $N$) |
| --- | --- | --- | --- | --- | --- | --- | --- | --- | --- |
| *Focal effects* | | | | | | | | | |
| UT-Sustained | −0.02 | 0.03 | [−0.08, 0.04] | −0.52 | 178–209 | .60 | .00 | 0.08 | Does not meet |
| CT-Phasic | −0.01 | 0.03 | [−0.07, 0.06] | −0.20 | 178–209 | .84 | .00 | 0.07–0.08 | Does not meet |
| UT-Sustained × NLE | 0.05 | 0.05 | [−0.05, 0.15] | 1.02 | 178–209 | .31 | .00–.01 | 0.11–0.12 | Does not meet |
| CT-Phasic × NLE | −0.02 | 0.03 | [−0.08, 0.05] | −0.49 | 178–209 | .62 | .00 | 0.08 | Does not meet |
| *Control terms* | | | | | | | | | |
| NLE | 0.04 | 0.04 | [−0.04, 0.12] | 0.92 | 178–209 | .36 | .00 | 0.10–0.11 | Does not meet |
| Anxious Arousal, baseline | 0.51 | 0.04 | [0.43, 0.60] | 12.11 | 178–209 | < .001 | .41–.45 | >1000 | Meets |
| Intercept | −0.16 | 0.04 | [−0.24, −0.08] | −3.81 | 178–209 | < .001 | .06–.08 | | — |

*Note.* $N$ = 216 prospective-longitudinal sample (listwise deletion). Robust $df$, partial $R^2$ and $BF_{10}$ are reported for the nominal sample size (216), the sum of the robustness weights (184.5) and the Kish effective sample size (199.8). Intercept $BF_{10}$ is uninterpretable in fully standardized models. Variables were z-scored over each variable's non-missing cases in the full sample. Abbreviations—$\beta$, standardized robust regression coefficient; $BF_{10}$, Bayes factor; BST, bed nucleus of the stria terminalis; CI, confidence interval; CT-Phasic, phasic hemodynamic response to certain-and-imminent threat; $df$, residual degrees of freedom (N minus estimated coefficients) rounded to the nearest integer; NLE, negative life events; partial $R^2$, squared partial correlation, $t^2 / (t^2 + df)$; $SE$, robust standard error; $t$, Student's $t$; UT-Sustained, sustained hemodynamic response to uncertain-and-distal threat.

**Table S44**
*Robust Prospective Regression of Follow-Up Anhedonia on Bed Nucleus of the Stria Terminalis (BST) Threat Reactivity, Moderated by Negative Life Events*

| Predictor | $\beta$ | $SE$ | 95% CI | $t$ | Robust $df$ | $p$ | Partial $R^2$ | $BF_{10}$ | Credible ($BF_{10} \geq 3$, nominal $N$) |
|---|---|---|---|---|---|---|---|---|---|
| *Focal effects* | | | | | | | | | |
| UT-Sustained | 0.07 | 0.06 | [−0.04, 0.18] | 1.19 | 189–209 | .23 | .01 | 0.14–0.15 | Does not meet |
| CT-Phasic | 0.08 | 0.06 | [−0.04, 0.20] | 1.24 | 189–209 | .21 | .01 | 0.15 | Does not meet |
| UT-Sustained × NLE | 0.02 | 0.06 | [−0.09, 0.13] | 0.38 | 189–209 | .71 | .00 | 0.07–0.08 | Does not meet |
| CT-Phasic × NLE | 0.04 | 0.05 | [−0.07, 0.14] | 0.68 | 189–209 | .50 | .00 | 0.09 | Does not meet |
| *Control terms* | | | | | | | | | |
| NLE | 0.02 | 0.05 | [−0.08, 0.12] | 0.34 | 189–209 | .73 | .00 | 0.07–0.08 | Does not meet |
| Anhedonia, baseline | 0.71 | 0.06 | [0.60, 0.82] | 12.30 | 189–209 | < .001 | .42–.44 | >1000 | Meets |
| Intercept | −0.02 | 0.05 | [−0.13, 0.08] | −0.44 | 189–209 | .66 | .00 | | — |

*Note.* $N = 216$ prospective-longitudinal sample (listwise deletion). Robust $df$, partial $R^2$ and $BF_{10}$ are reported for the nominal sample size (216), the sum of the robustness weights (196.1) and the Kish effective sample size (211.6). Intercept $BF_{10}$ is uninterpretable in fully standardized models. Variables were z-scored over each variable's non-missing cases in the full sample. Abbreviations—$\beta$, standardized robust regression coefficient; $BF_{10}$, Bayes factor; BST, bed nucleus of the stria terminalis; CI, confidence interval; CT-Phasic, phasic hemodynamic response to certain-and-imminent threat; $df$, residual degrees of freedom (N minus estimated coefficients) rounded to the nearest integer; NLE, negative life events; partial $R^2$, squared partial correlation, $t^2 / (t^2 + df)$; $SE$, robust standard error; $t$, Student's $t$; UT-Sustained, sustained hemodynamic response to uncertain-and-distal threat.

#### Table S45

*Robust Prospective Regression of Follow-Up General Distress on Periaqueductal Gray (PAG) Threat Reactivity, Moderated by Negative Life Events*

| Predictor | $\beta$ | $SE$ | 95% CI | $t$ | Robust $df$ | $p$ | Partial $R^2$ | $BF_{10}$ | Credible ($BF_{10} \geq 3$, nominal $N$) |
| --- | --- | --- | --- | --- | --- | --- | --- | --- | --- |
| *Focal effects* | | | | | | | | | |
| UT-Sustained | 0.05 | 0.06 | [−0.06, 0.17] | 0.95 | 185–209 | .34 | .00 | 0.11 | Does not meet |
| CT-Phasic | −0.04 | 0.06 | [−0.16, 0.09] | −0.59 | 185–209 | .56 | .00 | 0.08–0.09 | Does not meet |
| UT-Sustained × NLE | 0.01 | 0.07 | [−0.12, 0.15] | 0.21 | 185–209 | .84 | .00 | 0.07 | Does not meet |
| CT-Phasic × NLE | 0.01 | 0.07 | [−0.13, 0.15] | 0.13 | 185–209 | .90 | .00 | 0.07 | Does not meet |
| *Control terms* | | | | | | | | | |
| NLE | 0.11 | 0.07 | [−0.03, 0.25] | 1.48 | 185–209 | .14 | .01 | 0.20–0.22 | Does not meet |
| General Distress, baseline | 0.66 | 0.05 | [0.56, 0.76] | 13.09 | 185–209 | < .001 | .45–.48 | >1000 | Meets |
| Intercept | −0.07 | 0.06 | [−0.18, 0.04] | −1.31 | 185–209 | .19 | .01 | | — |

*Note.* $N = 216$ prospective-longitudinal sample (listwise deletion). Robust $df$, partial $R^2$ and $BF_{10}$ are reported for the nominal sample size (216), the sum of the robustness weights (192.3) and the Kish effective sample size (208.7). Intercept $BF_{10}$ is uninterpretable in fully standardized models. Variables were z-scored over each variable's non-missing cases in the full sample. Abbreviations—$\beta$, standardized robust regression coefficient; $BF_{10}$, Bayes factor; CI, confidence interval; CT-Phasic, phasic hemodynamic response to certain-and-imminent threat; $df$, residual degrees of freedom (N minus estimated coefficients) rounded to the nearest integer; NLE, negative life events; PAG, periaqueductal gray; partial $R^2$, squared partial correlation, $t^2 / (t^2 + df)$; $SE$, robust standard error; $t$, Student's $t$; UT-Sustained, sustained hemodynamic response to uncertain-and-distal threat.

**Table S46**
*Robust Prospective Regression of Follow-Up Anxious Arousal on Periaqueductal Gray (PAG) Threat Reactivity, Moderated by Negative Life Events*

| Predictor | $\beta$ | $SE$ | 95% CI | $t$ | Robust $df$ | $p$ | Partial $R^2$ | $BF_{10}$ | Credible ($BF_{10} \geq 3$, nominal $N$) |
|---|---|---|---|---|---|---|---|---|---|
| *Focal effects* | | | | | | | | | |
| UT-Sustained | −0.01 | 0.04 | [−0.08, 0.06] | −0.22 | 177–209 | .83 | .00 | 0.07–0.08 | Does not meet |
| CT-Phasic | 0.00 | 0.03 | [−0.06, 0.06] | 0.01 | 177–209 | .99 | .00 | 0.07 | Does not meet |
| UT-Sustained × NLE | −0.05 | 0.04 | [−0.13, 0.03] | −1.22 | 177–209 | .22 | .01 | 0.14–0.15 | Does not meet |
| CT-Phasic × NLE | 0.01 | 0.03 | [−0.06, 0.07] | 0.16 | 177–209 | .87 | .00 | 0.07 | Does not meet |
| *Control terms* | | | | | | | | | |
| NLE | 0.05 | 0.04 | [−0.03, 0.14] | 1.23 | 177–209 | .22 | .01 | 0.15–0.16 | Does not meet |
| Anxious Arousal, baseline | 0.50 | 0.05 | [0.41, 0.59] | 10.82 | 177–209 | < .001 | .36–.40 | >1000 | Meets |
| Intercept | −0.16 | 0.04 | [−0.23, −0.09] | −4.37 | 177–209 | < .001 | .08–.10 | | — |

*Note.* $N = 216$ prospective-longitudinal sample (listwise deletion). Robust $df$, partial $R^2$ and $BF_{10}$ are reported for the nominal sample size (216), the sum of the robustness weights (184.4) and the Kish effective sample size (199.9). Intercept $BF_{10}$ is uninterpretable in fully standardized models. Variables were z-scored over each variable's non-missing cases in the full sample. Abbreviations—$\beta$, standardized robust regression coefficient; $BF_{10}$, Bayes factor; CI, confidence interval; CT-Phasic, phasic hemodynamic response to certain-and-imminent threat; $df$, residual degrees of freedom (N minus estimated coefficients) rounded to the nearest integer; NLE, negative life events; PAG, periaqueductal gray; partial $R^2$, squared partial correlation, $t^2 / (t^2 + df)$; $SE$, robust standard error; $t$, Student's $t$; UT-Sustained, sustained hemodynamic response to uncertain-and-distal threat.

**Table S47**
*Robust Prospective Regression of Follow-Up Anhedonia on Periaqueductal Gray (PAG) Threat Reactivity, Moderated by Negative Life Events*

| Predictor | $\beta$ | *SE* | 95% CI | $t$ | Robust $df$ | $p$ | Partial $R^2$ | $BF_{10}$ | Credible ($BF_{10} \geq 3$, nominal $N$) |
| --- | --- | --- | --- | --- | --- | --- | --- | --- | --- |
| *Focal effects* | | | | | | | | | |
| UT-Sustained | −0.02 | 0.06 | [−0.14, 0.10] | −0.35 | 190–209 | .73 | .00 | 0.07–0.08 | Does not meet |
| CT-Phasic | 0.06 | 0.06 | [−0.05, 0.17] | 1.08 | 190–209 | .28 | .01 | 0.12–0.13 | Does not meet |
| UT-Sustained × NLE | −0.09 | 0.07 | [−0.23, 0.06] | −1.19 | 190–209 | .24 | .01 | 0.14 | Does not meet |
| CT-Phasic × NLE | −0.03 | 0.05 | [−0.13, 0.07] | −0.56 | 190–209 | .58 | .00 | 0.08 | Does not meet |
| *Control terms* | | | | | | | | | |
| NLE | 0.06 | 0.07 | [−0.07, 0.19] | 0.88 | 190–209 | .38 | .00 | 0.10 | Does not meet |
| Anhedonia, baseline | 0.70 | 0.06 | [0.59, 0.81] | 12.59 | 190–209 | < .001 | .43–.45 | >1000 | Meets |
| Intercept | −0.01 | 0.05 | [−0.12, 0.10] | −0.21 | 190–209 | .83 | .00 | | — |

*Note.* $N$ = 216 prospective-longitudinal sample (listwise deletion). Robust $df$, partial $R^2$ and $BF_{10}$ are reported for the nominal sample size (216), the sum of the robustness weights (197.0) and the Kish effective sample size (212.5). Intercept $BF_{10}$ is uninterpretable in fully standardized models. Variables were z-scored over each variable's non-missing cases in the full sample. Abbreviations—$\beta$, standardized robust regression coefficient; $BF_{10}$, Bayes factor; CI, confidence interval; CT-Phasic, phasic hemodynamic response to certain-and-imminent threat; $df$, residual degrees of freedom (N minus estimated coefficients) rounded to the nearest integer; NLE, negative life events; PAG, periaqueductal gray; partial $R^2$, squared partial correlation, $t^2 / (t^2 + df)$; *SE*, robust standard error; $t$, Student's $t$; UT-Sustained, sustained hemodynamic response to uncertain-and-distal threat.

**Table S48**

*Robust Prospective Regression of Follow-Up Anxious Arousal on Frontocortical Composite Threat Reactivity, Moderated by Negative Life Events*

| Predictor | $\beta$ | *SE* | 95% CI | $t$ | Robust $df$ | $p$ | Partial $R^2$ | $BF_{10}$ | Credible ($BF_{10} \geq 3$, nominal $N$) |
|---|---|---|---|---|---|---|---|---|---|
| *Focal effects* | | | | | | | | | |
| UT-Sustained | 0.04 | 0.03 | [−0.02, 0.11] | 1.33 | 178–209 | .19 | .01 | 0.16–0.18 | Does not meet |
| CT-Phasic | −0.04 | 0.04 | [−0.11, 0.03] | −1.15 | 178–209 | .25 | .01 | 0.13–0.14 | Does not meet |
| UT-Sustained × NLE | 0.06 | 0.05 | [−0.04, 0.16] | 1.24 | 178–209 | .22 | .01 | 0.15–0.16 | Does not meet |
| CT-Phasic × NLE | −0.03 | 0.02 | [−0.08, 0.01] | −1.39 | 178–209 | .17 | .01 | 0.18–0.19 | Does not meet |
| *Control terms* | | | | | | | | | |
| NLE | 0.06 | 0.05 | [−0.03, 0.16] | 1.34 | 178–209 | .18 | .01 | 0.17–0.18 | Does not meet |
| Anxious Arousal, baseline | 0.50 | 0.04 | [0.42, 0.58] | 11.81 | 178–209 | < .001 | .40–.44 | >1000 | Meets |
| Intercept | −0.15 | 0.04 | [−0.22, −0.07] | −3.92 | 178–209 | < .001 | .07–.08 | | — |

*Note.* $N = 216$ prospective-longitudinal sample (listwise deletion). Robust $df$, partial $R^2$ and $BF_{10}$ are reported for the nominal sample size (216), the sum of the robustness weights (185.0) and the Kish effective sample size (200.2). Intercept $BF_{10}$ is uninterpretable in fully standardized models. Variables were z-scored over each variable's non-missing cases in the full sample. Abbreviations—$\beta$, standardized robust regression coefficient; $BF_{10}$, Bayes factor; CI, confidence interval; CT-Phasic, phasic hemodynamic response to certain-and-imminent threat; $df$, residual degrees of freedom (N minus estimated coefficients) rounded to the nearest integer; NLE, negative life events; partial $R^2$, squared partial correlation, $t^2 / (t^2 + df)$; *SE*, robust standard error; $t$, Student's $t$; UT-Sustained, sustained hemodynamic response to uncertain-and-distal threat.

**Table S49**

*Robust Prospective Regression of Follow-Up Anhedonia on Frontocortical Composite Threat Reactivity, Moderated by Negative Life Events*

| Predictor | $\beta$ | $SE$ | 95% CI | $t$ | Robust $df$ | $p$ | Partial $R^2$ | $BF_{10}$ | Credible ($BF_{10} \geq 3$, nominal $N$) |
|---|---|---|---|---|---|---|---|---|---|
| *Focal effects* | | | | | | | | | |
| UT-Sustained | 0.11 | 0.07 | [−0.03, 0.24] | 1.53 | 190–209 | .13 | .01 | 0.22–0.23 | Does not meet |
| CT-Phasic | −0.11 | 0.07 | [−0.25, 0.03] | −1.52 | 190–209 | .13 | .01 | 0.22–0.23 | Does not meet |
| UT-Sustained × NLE | 0.04 | 0.07 | [−0.10, 0.18] | 0.56 | 190–209 | .58 | .00 | 0.08 | Does not meet |
| CT-Phasic × NLE | −0.03 | 0.04 | [−0.11, 0.05] | −0.79 | 190–209 | .43 | .00 | 0.09–0.10 | Does not meet |
| *Control terms* | | | | | | | | | |
| NLE | 0.05 | 0.06 | [−0.07, 0.16] | 0.80 | 190–209 | .42 | .00 | 0.09–0.10 | Does not meet |
| Anhedonia, baseline | 0.70 | 0.06 | [0.58, 0.81] | 12.17 | 190–209 | < .001 | .41–.44 | >1000 | Meets |
| Intercept | −0.01 | 0.05 | [−0.12, 0.10] | −0.19 | 190–209 | .85 | .00 | | — |

*Note.* $N = 216$ prospective-longitudinal sample (listwise deletion). Robust $df$, partial $R^2$ and $BF_{10}$ are reported for the nominal sample size (216), the sum of the robustness weights (197.1) and the Kish effective sample size (212.2). Intercept $BF_{10}$ is uninterpretable in fully standardized models. Variables were z-scored over each variable's non-missing cases in the full sample. Abbreviations—$\beta$, standardized robust regression coefficient; $BF_{10}$, Bayes factor; CI, confidence interval; CT-Phasic, phasic hemodynamic response to certain-and-imminent threat; $df$, residual degrees of freedom (N minus estimated coefficients) rounded to the nearest integer; NLE, negative life events; partial $R^2$, squared partial correlation, $t^2 / (t^2 + df)$; $SE$, robust standard error; $t$, Student's $t$; UT-Sustained, sustained hemodynamic response to uncertain-and-distal threat.

**Table S50**

*Robust Prospective Regression of Follow-Up General Distress on Whole-Brain NA Signature Threat Reactivity, Moderated by Negative Life Events*

| Predictor | $\beta$ | *SE* | 95% CI | $t$ | Robust *df* | $p$ | Partial $R^2$ | $BF_{10}$ | Credible ($BF_{10} \geq 3$, nominal $N$) |
| --- | --- | --- | --- | --- | --- | --- | --- | --- | --- |
| *Focal effects* | | | | | | | | | |
| UT-Sustained | 0.05 | 0.05 | [−0.05, 0.14] | 0.90 | 188–209 | .37 | .00 | 0.10–0.11 | Does not meet |
| CT-Phasic | 0.06 | 0.05 | [−0.05, 0.17] | 1.11 | 188–209 | .27 | .01 | 0.13 | Does not meet |
| UT-Sustained × NLE | 0.07 | 0.05 | [−0.02, 0.17] | 1.56 | 188–209 | .12 | .01 | 0.23–0.24 | Does not meet |
| CT-Phasic × NLE | −0.06 | 0.06 | [−0.17, 0.05] | −1.09 | 188–209 | .28 | .01 | 0.12–0.13 | Does not meet |
| *Control terms* | | | | | | | | | |
| NLE | 0.13 | 0.06 | [0.01, 0.25] | 2.17 | 188–209 | .03 | .02 | 0.72–0.76 | Does not meet |
| General Distress, baseline | 0.66 | 0.05 | [0.56, 0.75] | 13.05 | 188–209 | < .001 | .45–.48 | >1000 | Meets |
| Intercept | −0.05 | 0.05 | [−0.16, 0.05] | −0.97 | 188–209 | .33 | .00–.01 | | — |

*Note.* $N$ = 216 prospective-longitudinal sample (listwise deletion). Robust *df*, partial $R^2$ and $BF_{10}$ are reported for the nominal sample size (216), the sum of the robustness weights (194.8) and the Kish effective sample size (210.1). Intercept $BF_{10}$ is uninterpretable in fully standardized models. Variables were z-scored over each variable's non-missing cases in the full sample. Abbreviations—$\beta$, standardized robust regression coefficient; $BF_{10}$, Bayes factor; CI, confidence interval; CT-Phasic, phasic hemodynamic response to certain-and-imminent threat; *df*, residual degrees of freedom (N minus estimated coefficients) rounded to the nearest integer; NA, negative affect; NLE, negative life events; partial $R^2$, squared partial correlation, $t^2 / (t^2 + df)$; *SE*, robust standard error; $t$, Student's $t$; UT-Sustained, sustained hemodynamic response to uncertain-and-distal threat.

**Table S51**
*Robust Prospective Regression of Follow-Up Anxious Arousal on Whole-Brain NA Signature Threat Reactivity, Moderated by Negative Life Events*

| Predictor | $\beta$ | *SE* | 95% CI | $t$ | Robust $df$ | $p$ | Partial $R^2$ | $BF_{10}$ | Credible ($BF_{10} \geq 3$, nominal $N$) |
|---|---|---|---|---|---|---|---|---|---|
| *Focal effects* | | | | | | | | | |
| UT-Sustained | 0.05 | 0.03 | [−0.01, 0.11] | 1.63 | 178–209 | .10 | .01 | 0.26–0.28 | Does not meet |
| CT-Phasic | 0.04 | 0.03 | [−0.01, 0.10] | 1.44 | 178–209 | .15 | .01 | 0.19–0.21 | Does not meet |
| UT-Sustained × NLE | −0.01 | 0.03 | [−0.07, 0.06] | −0.21 | 178–209 | .84 | .00 | 0.07–0.08 | Does not meet |
| CT-Phasic × NLE | −0.02 | 0.04 | [−0.09, 0.05] | −0.64 | 178–209 | .53 | .00 | 0.08–0.09 | Does not meet |
| *Control terms* | | | | | | | | | |
| NLE | 0.05 | 0.04 | [−0.04, 0.13] | 1.07 | 178–209 | .28 | .01 | 0.12–0.13 | Does not meet |
| Anxious Arousal, baseline | 0.51 | 0.04 | [0.43, 0.59] | 12.83 | 178–209 | < .001 | .44–.48 | >1000 | Meets |
| Intercept | −0.16 | 0.04 | [−0.23, −0.09] | −4.41 | 178–209 | < .001 | .09–.10 | | — |

*Note.* $N$ = 216 prospective-longitudinal sample (listwise deletion). Robust $df$, partial $R^2$ and $BF_{10}$ are reported for the nominal sample size (216), the sum of the robustness weights (184.9) and the Kish effective sample size (199.8). Intercept $BF_{10}$ is uninterpretable in fully standardized models. Variables were z-scored over each variable's non-missing cases in the full sample. Abbreviations—$\beta$, standardized robust regression coefficient; $BF_{10}$, Bayes factor; CI, confidence interval; CT-Phasic, phasic hemodynamic response to certain-and-imminent threat; $df$, residual degrees of freedom (N minus estimated coefficients) rounded to the nearest integer; NA, negative affect; NLE, negative life events; partial $R^2$, squared partial correlation, $t^2 / (t^2 + df)$; *SE*, robust standard error; $t$, Student's $t$; UT-Sustained, sustained hemodynamic response to uncertain-and-distal threat.

**Table S52**

*Robust Prospective Regression of Follow-Up Anhedonia on Whole-Brain NA Signature Threat Reactivity, Moderated by Negative Life Events*

| Predictor | $\beta$ | $SE$ | 95% CI | $t$ | Robust $df$ | $p$ | Partial $R^2$ | $BF_{10}$ | Credible ($BF_{10} \geq 3$, nominal $N$) |
|---|---|---|---|---|---|---|---|---|---|
| *Focal effects* | | | | | | | | | |
| UT-Sustained | 0.04 | 0.06 | [−0.09, 0.16] | 0.57 | 188–209 | .57 | .00 | 0.08 | Does not meet |
| CT-Phasic | 0.00 | 0.06 | [−0.11, 0.12] | 0.08 | 188–209 | .94 | .00 | 0.07 | Does not meet |
| UT-Sustained × NLE | 0.05 | 0.09 | [−0.13, 0.23] | 0.55 | 188–209 | .58 | .00 | 0.08 | Does not meet |
| CT-Phasic × NLE | −0.11 | 0.05 | [−0.22, 0.00] | −2.05 | 188–209 | .04 | .02 | 0.56–0.59 | Does not meet |
| *Control terms* | | | | | | | | | |
| NLE | 0.02 | 0.05 | [−0.08, 0.13] | 0.45 | 188–209 | .65 | .00 | 0.08 | Does not meet |
| Anhedonia, baseline | 0.72 | 0.06 | [0.61, 0.83] | 12.57 | 188–209 | < .001 | .43–.46 | >1000 | Meets |
| Intercept | −0.02 | 0.05 | [−0.12, 0.08] | −0.36 | 188–209 | .72 | .00 | | — |

*Note.* $N$ = 216 prospective-longitudinal sample (listwise deletion). Robust $df$, partial $R^2$ and $BF_{10}$ are reported for the nominal sample size (216), the sum of the robustness weights (194.5) and the Kish effective sample size (211.0). Intercept $BF_{10}$ is uninterpretable in fully standardized models. Variables were z-scored over each variable's non-missing cases in the full sample. Abbreviations—$\beta$, standardized robust regression coefficient; $BF_{10}$, Bayes factor; CI, confidence interval; CT-Phasic, phasic hemodynamic response to certain-and-imminent threat; $df$, residual degrees of freedom (N minus estimated coefficients) rounded to the nearest integer; NA, negative affect; NLE, negative life events; partial $R^2$, squared partial correlation, $t^2 / (t^2 + df)$; $SE$, robust standard error; $t$, Student's $t$; UT-Sustained, sustained hemodynamic response to uncertain-and-distal threat.

### Supplementary Note 1

Our primary analyses used the approximate adjusted fractional Bayes factor implemented in *bain*. For hypothesis testing, we used a zero-centered normal ($SD = \sqrt{N} \times SE$) Bayesian prior, computed using MM-robust coefficients and *SE*s. Readers may be more familiar with the Jeffreys–Zellner–Siow (JZS) prior implemented in *JASP* and the *BayesFactor* package, which uses a zero-centered Cauchy distribution (Rouder & Morey, 2012; van den Bergh et al., 2021). To explore sensitivity to the choice of prior, we recomputed Bayes factors for our lead model (**Supplementary Table S37**) and the “strongest” primary model without a credible association (**Supplementary Table S41**). The exact JZS Bayes factor requires a normal-errors likelihood, which cannot be combined with MM-robust estimation. We therefore retained *bain*’s normal approximation to the likelihood and replaced the normal prior with a zero-centered Cauchy with scale $r \times \sqrt{N} \times SE$ (i.e., the single-coefficient analogue of JZS). $BF_{10}$ was computed by numerical integration for $r = \sqrt{2}/4$ and $r = ½$, which correspond to the ‘medium’ and ‘wide’ settings in *BayesFactor* (version 0.9.12-4.7). For the phasic frontocortical association with general distress, the Cauchy priors yielded larger Bayes factors ($BF_{10}=5.58$ and 4.42) than our chosen primary prior ($BF_{10}=3.19$). The sustained Ce association with anhedonia was not credible under our primary prior ($BF_{10}=2.65$), but it was credible under the two Cauchy priors ($BF_{10}=4.67$ and 3.69). In sum, our conclusions regarding the frontocortical composite were robust across a range of plausible priors, whereas some ‘trend-level’ associations may be missed.

### Incremental Validity Test: Frontocortical Composite vs. Other Regions and General Distress

#### Table S53

*Robust Prospective Regression of Follow-Up General Distress on Threat Reactivity in Five Regions, Each Moderated by Negative Life Events*

| Predictor | $\beta$ | *SE* | 95% CI | $t$ | Robust *df* | $p$ | Partial $R^2$ | $BF_{10}$ | Credible ($BF_{10} \geq 3$, nominal $N$) |
| --- | --- | --- | --- | --- | --- | --- | --- | --- | --- |
| *Focal effects* | | | | | | | | | |
| Frontocortical UT-Sustained | 0.16 | 0.07 | [0.03, 0.29] | 2.37 | 171–193 | .02 | .03 | 1.12–1.18 | Does not meet |
| Frontocortical CT-Phasic | −0.21 | 0.07 | [−0.33, −0.08] | −3.13 | 171–193 | .002 | .05 | 9.21–9.70 | Meets |
| Ce UT-Sustained | −0.02 | 0.05 | [−0.11, 0.08] | −0.39 | 171–193 | .70 | .00 | 0.07–0.08 | Does not meet |
| Ce CT-Phasic | −0.02 | 0.06 | [−0.14, 0.09] | −0.42 | 171–193 | .67 | .00 | 0.07–0.08 | Does not meet |
| BST UT-Sustained | −0.05 | 0.05 | [−0.15, 0.04] | −1.07 | 171–193 | .29 | .01 | 0.12–0.13 | Does not meet |
| BST CT-Phasic | 0.06 | 0.05 | [−0.05, 0.17] | 1.09 | 171–193 | .28 | .01 | 0.12–0.13 | Does not meet |
| PAG UT-Sustained | 0.07 | 0.06 | [−0.05, 0.18] | 1.10 | 171–193 | .27 | .01 | 0.12–0.13 | Does not meet |
| PAG CT-Phasic | −0.02 | 0.06 | [−0.15, 0.10] | −0.38 | 171–193 | .71 | .00 | 0.07–0.08 | Does not meet |
| NA signature UT-Sustained | 0.03 | 0.05 | [−0.06, 0.13] | 0.65 | 171–193 | .51 | .00 | 0.08–0.09 | Does not meet |
| NA signature CT-Phasic | 0.09 | 0.05 | [−0.01, 0.19] | 1.79 | 171–193 | .07 | .02 | 0.34–0.36 | Does not meet |
| Frontocortical UT-Sustained × NLE | 0.04 | 0.07 | [−0.10, 0.19] | 0.55 | 171–193 | .58 | .00 | 0.08 | Does not meet |
| Frontocortical CT-Phasic × NLE | 0.01 | 0.10 | [−0.18, 0.20] | 0.08 | 171–193 | .93 | .00 | 0.07 | Does not meet |
| Ce UT-Sustained × NLE | 0.10 | 0.06 | [−0.02, 0.23] | 1.60 | 171–193 | .11 | .01 | 0.25–0.26 | Does not meet |
| Ce CT-Phasic × NLE | −0.05 | 0.08 | [−0.21, 0.11] | −0.61 | 171–193 | .55 | .00 | 0.08–0.09 | Does not meet |
| BST UT-Sustained × NLE | 0.01 | 0.05 | [−0.09, 0.10] | 0.10 | 171–193 | .92 | .00 | 0.07 | Does not meet |
| BST CT-Phasic × NLE | 0.10 | 0.07 | [−0.03, 0.23] | 1.53 | 171–193 | .13 | .01 | 0.22–0.23 | Does not meet |
| PAG UT-Sustained × NLE | 0.00 | 0.06 | [−0.13, 0.12] | −0.06 | 171–193 | .95 | .00 | 0.07 | Does not meet |
| PAG CT-Phasic × NLE | 0.04 | 0.07 | [−0.09, 0.18] | 0.63 | 171–193 | .53 | .00 | 0.08–0.09 | Does not meet |
| NA signature UT-Sustained × NLE | 0.05 | 0.05 | [−0.05, 0.15] | 1.06 | 171–193 | .29 | .01 | 0.12–0.13 | Does not meet |
| NA signature CT-Phasic × NLE | −0.12 | 0.09 | [−0.30, 0.05] | −1.36 | 171–193 | .17 | .01 | 0.17–0.18 | Does not meet |
| *Control terms* | | | | | | | | | |
| NLE | 0.14 | 0.07 | [−0.01, 0.28] | 1.88 | 171–193 | .06 | .02 | 0.40–0.42 | Does not meet |
| General Distress, baseline | 0.63 | 0.05 | [0.53, 0.73] | 12.61 | 171–193 | < .001 | .45–.48 | >1000 | Meets |
| Intercept | −0.07 | 0.06 | [−0.19, 0.04] | −1.23 | 171–193 | .22 | .01 | | — |

*Note.* $N = 216$ prospective-longitudinal sample (listwise deletion). Exploratory model, not preregistered, with all ten brain terms and their NLE interactions entered together. Coefficients are from MM-robust regression. Each variable was z-scored over its own non-missing cases ($N$ = 216–220). Robust *df*, partial $R^2$ and $BF_{10}$ are reported for the nominal sample size (216), the sum of the robustness weights (194.5) and the Kish effective sample size (208.7). Collinearity was acceptable (variance inflation factors < 2.72). Intercept $BF_{10}$ is uninterpretable in fully standardized models. Variables were z-scored over each variable's non-missing cases in the full sample. Abbreviations—$\beta$, standardized robust regression coefficient; $BF_{10}$, Bayes factor;

BST, bed nucleus of the stria terminalis; Ce, central nucleus of the amygdala; CI, confidence interval; CT-Phasic, phasic hemodynamic response to certain-and-imminent threat; $df$, residual degrees of freedom ($N$ minus estimated coefficients) rounded to the nearest integer; NA signature, whole-brain negative-affect signature; NLE, negative life events; PAG, periaqueductal gray; partial $R^2$, squared partial correlation, $t^2 / (t^2 + df)$; $SE$, robust standard error; $t$, Student's $t$; UT-Sustained, sustained hemodynamic response to uncertain-and-distal threat.

### Incremental Validity Tests: Frontocortical Composite vs. Neuroticism/Negative Emotionality and General Distress

#### Table S54

*Robust Prospective Regression of Follow-Up General Distress on Frontocortical Composite Threat Reactivity, Moderated by Negative Life Events and Adjusted for the Multiscale Neuroticism/Negative Emotionality Composite*

| Predictor | $\beta$ | *SE* | 95% CI | $t$ | Robust $df$ | $p$ | Partial $R^2$ | $BF_{10}$ | Credible ($BF_{10} \geq 3$, nominal $N$) |
|---|---|---|---|---|---|---|---|---|---|
| *Focal effects* | | | | | | | | | |
| UT-Sustained | 0.14 | 0.06 | [0.02, 0.27] | 2.35 | 186–208 | .02 | .03 | 1.08–1.13 | Does not meet |
| CT-Phasic | −0.18 | 0.06 | [−0.29, −0.06] | −3.05 | 186–208 | .003 | .04–.05 | 7.11–7.49 | Meets |
| UT-Sustained × NLE | 0.04 | 0.07 | [−0.08, 0.17] | 0.68 | 186–208 | .50 | .00 | 0.09 | Does not meet |
| CT-Phasic × NLE | 0.04 | 0.04 | [−0.04, 0.13] | 0.98 | 186–208 | .33 | .00–.01 | 0.11–0.12 | Does not meet |
| *Control terms* | | | | | | | | | |
| NLE | 0.13 | 0.06 | [0.00, 0.25] | 2.03 | 186–208 | .04 | .02 | 0.54–0.57 | Does not meet |
| General Distress, baseline | 0.53 | 0.07 | [0.39, 0.67] | 7.39 | 186–208 | < .001 | .21–.23 | >1000 | Meets |
| Multiscale N/NE | 0.17 | 0.07 | [0.03, 0.31] | 2.39 | 186–208 | .02 | .03 | 1.19–1.25 | Does not meet |
| Intercept | −0.06 | 0.05 | [−0.16, 0.04] | −1.21 | 186–208 | .23 | .01 | | — |

*Note.* $N = 216$ prospective-longitudinal sample (listwise deletion). Variables were z-scored over each variable’s non-missing cases in the full sample. Robust $df$, partial $R^2$ and $BF_{10}$ are reported for the nominal sample size (216), the sum of the robustness weights (194.3) and the Kish effective sample size (208.9). Intercept $BF_{10}$ is uninterpretable in fully standardized models. Abbreviations—$\beta$, standardized robust regression coefficient; $BF_{10}$, Bayes factor; CI, confidence interval; CT-Phasic, phasic hemodynamic response to certain-and-imminent threat; $df$, residual degrees of freedom (N minus estimated coefficients) rounded to the nearest integer; NLE, negative life events; N/NE, neuroticism/negative emotionality; partial $R^2$, squared partial correlation, $t^2 / (t^2 + df)$; *SE*, robust standard error; $t$, Student's $t$; UT-Sustained, sustained hemodynamic response to uncertain-and-distal threat.

#### Table S55

*Robust Prospective Regression of Follow-Up General Distress on Frontocortical Composite Threat Reactivity, Moderated by Negative Life Events and Adjusted for the Monoscale Neuroticism/Negative Emotionality Composite*

| Predictor | $\beta$ | $SE$ | 95% CI | $t$ | Robust $df$ | $p$ | Partial $R^2$ | $BF_{10}$ | Credible ($BF_{10} \geq 3$, nominal $N$) |
| --- | --- | --- | --- | --- | --- | --- | --- | --- | --- |
| *Focal effects* | | | | | | | | | |
| UT-Sustained | 0.14 | 0.06 | [0.03, 0.25] | 2.47 | 185–208 | .01 | .03 | 1.45–1.53 | Does not meet |
| CT-Phasic | −0.17 | 0.06 | [−0.28, −0.06] | −2.95 | 185–208 | .003 | .04 | 5.35–5.66 | Meets |
| UT-Sustained × NLE | 0.05 | 0.06 | [−0.07, 0.17] | 0.84 | 185–208 | .40 | .00 | 0.10 | Does not meet |
| CT-Phasic × NLE | 0.05 | 0.04 | [−0.04, 0.13] | 1.11 | 185–208 | .27 | .01 | 0.13 | Does not meet |
| *Control terms* | | | | | | | | | |
| NLE | 0.13 | 0.06 | [0.01, 0.25] | 2.09 | 185–208 | .04 | .02 | 0.60–0.63 | Does not meet |
| General Distress, baseline | 0.44 | 0.08 | [0.28, 0.59] | 5.53 | 185–208 | < .001 | .13–.14 | >1000 | Meets |
| Monoscale N/NE | 0.28 | 0.08 | [0.12, 0.44] | 3.47 | 185–208 | < .001 | .05–.06 | 27.92–29.51 | Meets |
| Intercept | −0.06 | 0.05 | [−0.15, 0.03] | −1.24 | 185–208 | .22 | .01 | | — |

*Note.* $N = 216$ prospective-longitudinal sample (listwise deletion). Robust $df$, partial $R^2$ and $BF_{10}$ are reported for the nominal sample size (216), the sum of the robustness weights (193.3) and the Kish effective sample size (208.3). Intercept $BF_{10}$ is uninterpretable in fully standardized models. Variables were z-scored over each variable's non-missing cases in the full sample. Abbreviations—$\beta$, standardized robust regression coefficient; $BF_{10}$, Bayes factor; BFI-2, Big Five Inventory–2; CI, confidence interval; CT-Phasic, phasic hemodynamic response to certain-and-imminent threat; $df$, residual degrees of freedom (N minus estimated coefficients) rounded to the nearest integer; NLE, negative life events; partial $R^2$, squared partial correlation, $t^2 / (t^2 + df)$; $SE$, robust standard error; $t$, Student's $t$; UT-Sustained, sustained hemodynamic response to uncertain-and-distal threat.

### Frontocortical Composite Regional-Decomposition

#### Table S56

*Prospective Associations Between Threat Reactivity in the Dorsolateral Prefrontal Cortex/Frontal Pole (dlPFC/FP) and General Distress Symptoms at Follow-Up, Moderated by Negative Life Events (NLE)*

| Predictor | $\beta$ | *SE* | 95% CI | $t$ | Robust $df$ | $p$ | Partial $R^2$ | $BF_{10}$ | Credible ($BF_{10} \geq 3$, nominal $N$) |
| --- | --- | --- | --- | --- | --- | --- | --- | --- | --- |
| *Focal effects* | | | | | | | | | |
| UT-Sustained | 0.08 | 0.06 | [−0.04, 0.20] | 1.27 | 187–209 | .21 | .01 | 0.15–0.16 | Does not meet |
| CT-Phasic | −0.14 | 0.05 | [−0.24, −0.04] | −2.76 | 187–209 | .006 | .04 | 3.08–3.25 | Meets |
| UT-Sustained × NLE | 0.08 | 0.05 | [−0.02, 0.19] | 1.57 | 187–209 | .12 | .01 | 0.23–0.25 | Does not meet |
| CT-Phasic × NLE | −0.08 | 0.05 | [−0.17, 0.02] | −1.63 | 187–209 | .10 | .01 | 0.26–0.27 | Does not meet |
| *Control terms* | | | | | | | | | |
| NLE | 0.13 | 0.06 | [0.01, 0.25] | 2.05 | 187–209 | .04 | .02 | 0.56–0.59 | Does not meet |
| General Distress, baseline | 0.65 | 0.05 | [0.55, 0.75] | 12.59 | 187–209 | < .001 | .43–.46 | >1000 | Meets |
| Intercept | −0.06 | 0.05 | [−0.16, 0.05] | −1.11 | 187–209 | .27 | .01 | | — |

*Note.* $N = 216$ prospective-longitudinal sample (listwise deletion). Variables were z-scored over each variable’s non-missing cases in the full sample. Robust $df$, partial $R^2$ and $BF_{10}$ are reported for the nominal sample size (216), the sum of the robustness weights (193.6) and the Kish effective sample size (209.1). Intercept $BF_{10}$ is uninterpretable in fully standardized models. Abbreviations—$\beta$, standardized robust regression coefficient; $BF_{10}$, Bayes factor; CI, confidence interval; CT-Phasic, phasic hemodynamic response to certain-and-imminent threat; $df$, residual degrees of freedom (N minus estimated coefficients) rounded to the nearest integer; dlPFC/FP, dorsolateral prefrontal cortex/frontal pole; NLE, negative life events; partial $R^2$, squared partial correlation, $t^2 / (t^2 + df)$; *SE*, robust standard error; $t$, Student's $t$; UT-Sustained, sustained hemodynamic response to uncertain-and-distal threat.

**Table S57**

*Prospective Associations Between Threat Reactivity in the Rostral Anterior Insula/Frontal Operculum (AI/FrO) and General Distress Symptoms at Follow-Up, Moderated by Negative Life Events (NLE)*

| Predictor | $\beta$ | $SE$ | 95% CI | $t$ | Robust $df$ | $p$ | Partial $R^2$ | $BF_{10}$ | Credible ($BF_{10} \geq 3$, nominal $N$) |
|---|---|---|---|---|---|---|---|---|---|
| *Focal effects* | | | | | | | | | |
| UT-Sustained | 0.07 | 0.07 | [−0.07, 0.21] | 0.96 | 187–209 | .34 | .00 | 0.11 | Does not meet |
| CT-Phasic | −0.08 | 0.07 | [−0.21, 0.05] | −1.22 | 187–209 | .23 | .01 | 0.14–0.15 | Does not meet |
| UT-Sustained × NLE | 0.03 | 0.08 | [−0.13, 0.19] | 0.35 | 187–209 | .73 | .00 | 0.07–0.08 | Does not meet |
| CT-Phasic × NLE | 0.03 | 0.06 | [−0.09, 0.15] | 0.49 | 187–209 | .63 | .00 | 0.08 | Does not meet |
| *Control terms* | | | | | | | | | |
| NLE | 0.12 | 0.07 | [−0.01, 0.26] | 1.82 | 187–209 | .07 | .02 | 0.36–0.38 | Does not meet |
| General Distress, baseline | 0.66 | 0.05 | [0.57, 0.76] | 13.65 | 187–209 | < .001 | .47–.50 | >1000 | Meets |
| Intercept | −0.07 | 0.05 | [−0.17, 0.04] | −1.22 | 187–209 | .22 | .01 | | — |

*Note.* $N$ = 216 prospective-longitudinal sample (listwise deletion). Variables were z-scored over each variable’s non-missing cases in the full sample. Robust $df$, partial $R^2$ and $BF_{10}$ are reported for the nominal sample size (216), the sum of the robustness weights (194.1) and the Kish effective sample size (209.4). Intercept $BF_{10}$ is uninterpretable in fully standardized models. Abbreviations—AI, anterior insula; $\beta$, standardized robust regression coefficient; $BF_{10}$, Bayes factor; CI, confidence interval; CT-Phasic, phasic hemodynamic response to certain-and-imminent threat; $df$, residual degrees of freedom (N minus estimated coefficients) rounded to the nearest integer; FrO, frontal operculum; NLE, negative life events; partial $R^2$, squared partial correlation, $t^2 / (t^2 + df)$; $SE$, robust standard error; $t$, Student's $t$; UT-Sustained, sustained hemodynamic response to uncertain-and-distal threat.

#### Table S58

*Prospective Associations Between Threat Reactivity in the Caudal Anterior Insula/Frontal Operculum (AI/FrO) and General Distress Symptoms at Follow-Up, Moderated by Negative Life Events (NLE)*

| Predictor | $\beta$ | $SE$ | 95% CI | $t$ | Robust $df$ | $p$ | Partial $R^2$ | $BF_{10}$ | Credible ($BF_{10} \geq 3$, nominal $N$) |
|---|---|---|---|---|---|---|---|---|---|
| *Focal effects* | | | | | | | | | |
| UT-Sustained | 0.08 | 0.06 | [−0.03, 0.19] | 1.37 | 187–209 | .17 | .01 | 0.17–0.18 | Does not meet |
| CT-Phasic | −0.10 | 0.05 | [−0.21, 0.00] | −1.94 | 187–209 | .05 | .02 | 0.45–0.47 | Does not meet |
| UT-Sustained × NLE | −0.01 | 0.07 | [−0.15, 0.13] | −0.15 | 187–209 | .88 | .00 | 0.07 | Does not meet |
| CT-Phasic × NLE | 0.06 | 0.05 | [−0.03, 0.15] | 1.25 | 187–209 | .21 | .01 | 0.15–0.16 | Does not meet |
| *Control terms* | | | | | | | | | |
| NLE | 0.12 | 0.06 | [0.00, 0.25] | 1.93 | 187–209 | .05 | .02 | 0.44–0.47 | Does not meet |
| General Distress, baseline | 0.65 | 0.05 | [0.55, 0.76] | 12.61 | 187–209 | < .001 | .43–.46 | >1000 | Meets |
| Intercept | −0.07 | 0.05 | [−0.17, 0.04] | −1.24 | 187–209 | .22 | .01 | | — |

*Note.* $N$ = 216 prospective-longitudinal sample (listwise deletion). Variables were z-scored over each variable’s non-missing cases in the full sample. Robust $df$, partial $R^2$ and $BF_{10}$ are reported for the nominal sample size (216), the sum of the robustness weights (194.4) and the Kish effective sample size (209.6). Intercept $BF_{10}$ is uninterpretable in fully standardized models. Abbreviations—AI, anterior insula; $\beta$, standardized robust regression coefficient; $BF_{10}$, Bayes factor; CI, confidence interval; CT-Phasic, phasic hemodynamic response to certain-and-imminent threat; $df$, residual degrees of freedom (N minus estimated coefficients) rounded to the nearest integer; FrO, frontal operculum; NLE, negative life events; partial $R^2$, squared partial correlation, $t^2 / (t^2 + df)$; $SE$, robust standard error; $t$, Student's $t$; UT-Sustained, sustained hemodynamic response to uncertain-and-distal threat.

**Table S59**

*Prospective Associations Between Threat Reactivity in the Midcingulate Cortex (MCC) and General Distress Symptoms at Follow-Up, Moderated by Negative Life Events (NLE)*

| Predictor | $\beta$ | *SE* | 95% CI | $t$ | Robust *df* | $p$ | Partial $R^2$ | $BF_{10}$ | Credible ($BF_{10} \geq 3$, nominal $N$) |
|---|---|---|---|---|---|---|---|---|---|
| *Focal effects* | | | | | | | | | |
| UT-Sustained | 0.14 | 0.05 | [0.04, 0.24] | 2.68 | 187–209 | .008 | .03–.04 | 2.45–2.58 | Does not meet |
| CT-Phasic | −0.13 | 0.05 | [−0.23, −0.03] | −2.56 | 187–209 | .01 | .03 | 1.78–1.88 | Does not meet |
| UT-Sustained × NLE | 0.02 | 0.06 | [−0.09, 0.14] | 0.42 | 187–209 | .68 | .00 | 0.07–0.08 | Does not meet |
| CT-Phasic × NLE | 0.09 | 0.04 | [0.00, 0.17] | 1.93 | 187–209 | .06 | .02 | 0.44–0.46 | Does not meet |
| *Control terms* | | | | | | | | | |
| NLE | 0.13 | 0.07 | [0.00, 0.26] | 1.89 | 187–209 | .06 | .02 | 0.40–0.43 | Does not meet |
| General Distress, baseline | 0.66 | 0.05 | [0.55, 0.76] | 12.31 | 187–209 | < .001 | .42–.45 | >1000 | Meets |
| Intercept | −0.06 | 0.05 | [−0.16, 0.05] | −1.07 | 187–209 | .29 | .01 | | — |

*Note.* $N$ = 216 prospective-longitudinal sample (listwise deletion). Variables were z-scored over each variable’s non-missing cases in the full sample. Robust *df*, partial $R^2$ and $BF_{10}$ are reported for the nominal sample size (216), the sum of the robustness weights (194.1) and the Kish effective sample size (209.0). Intercept $BF_{10}$ is uninterpretable in fully standardized models. Abbreviations—$\beta$, standardized robust regression coefficient; $BF_{10}$, Bayes factor; CI, confidence interval; CT-Phasic, phasic hemodynamic response to certain-and-imminent threat; *df*, residual degrees of freedom (N minus estimated coefficients) rounded to the nearest integer; MCC, midcingulate cortex; NLE, negative life events; partial $R^2$, squared partial correlation, $t^2 / (t^2 + df)$; *SE*, robust standard error; $t$, Student's $t$; UT-Sustained, sustained hemodynamic response to uncertain-and-distal threat.

#### dlPFC/FP and General Distress: Partial-Regression Figure

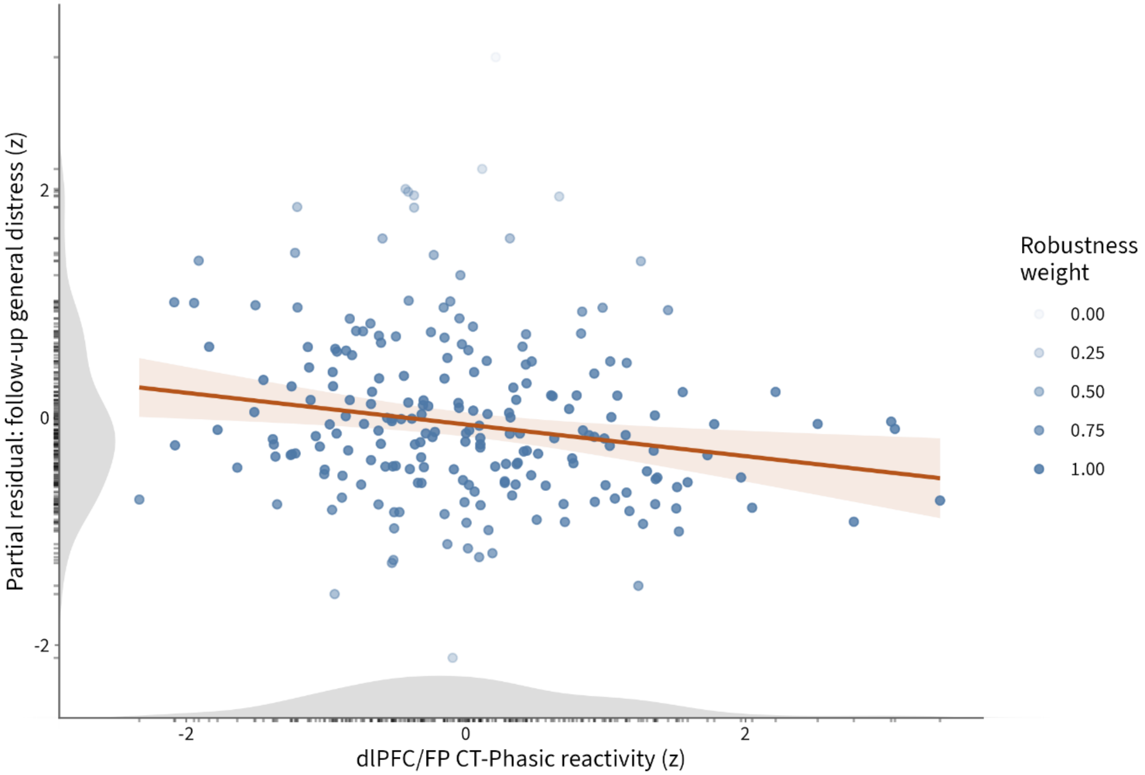


**Supplementary Figure S5. Partial-regression for the dlPFC/FP CT-Phasic association with general distress.** Greater phasic dlPFC/FP reactivity to certain-and-imminent threat was associated with a more favorable longitudinal course of general-distress symptoms, adjusting for baseline general distress, UT-Sustained reactivity, NLE exposure, and the NLE interactions ($N = 216$; $\beta = -0.14$, $t(187–209) = -2.76$, $p = .006$, $BF_{10} = 3.08–3.25$). $BF_{10}$ and *df* are reported as ranges across three sample-size estimates: nominal, sum of robustness weights, and Kish effective sample size. The regression slope depicts the partial association at average NLE (±95% CI). Opacity depicts the degree to which each case contributed to the fit (near-transparent: zero-weighted; opaque: full-weighted). Data are plotted for the full range of each variable (“autoscaled”). Abbreviations—$BF_{10}$, Bayes factor; CI, confidence interval; CT-Phasic, phasic hemodynamic response to certain-and-imminent threat; *df*, degrees of freedom; dlPFC/FP, dorsolateral prefrontal cortex/frontal pole; NLE, negative life events; UT-Sustained, sustained hemodynamic response to uncertain-and-distal threat.

### Robustness Tests: dlPFC/FP and General Distress

**Table S60**
*Robustness of* Credible *General-Distress Associations, Main Effects (dlPFC/FP)*

| | Full Sample | | | Bad-Leverage Cases Dropped | | | | Bad-Leverage and Vertical Outliers Dropped | | | | |
|---|---|---|---|---|---|---|---|---|---|---|---|---|
| Effect | $\beta$ | $p$ | $BF_{10}$ | $n$ | $\beta$ | $p$ | $BF_{10}$ | $n$ | $\beta$ | $p$ | $BF_{10}$ | Robustness Verdict |
| dlPFC/FP CT-Phasic → General Distress at follow-up | −0.14 | .006 | 3.08 | 208 | −0.15 | .002 | 8.20 | 205 | −0.15 | .003 | 7.04 | Robust |

*Note.* MM-robust regression is more resistant to predictor ($x$) and outcome ($y$) outliers than either ordinary least squares (OLS) regression or Tukey biweight robust regression (M estimator), but it is an imperfect safeguard (Yohai, 1987). A case that is extreme on the predictors can still exert an undue influence on model fit. Therefore, a two-stage refit was used to test whether credible effects survive the exclusion of a limited number of influential observations. In Stage 1, bad-leverage cases were excluded (<6%) and the robust regression was refit. Bad-leverage cases are extreme on the predictors ($x$) and poorly fitted by the model. In Stage 2, both bad-leverage cases *and* vertical outliers ($y$) were excluded (<12%) and the model was again refit. Vertical outliers are poorly fitted but not extreme on the predictors. At each stage, Bayesian credibility was re-evaluated at the nominal sample size. Effects were classified as "robust" if they remained credible after both refits, "marginal" if they remained credible after the first refit but not the second, and "fragile" if they were not credible after the first refit. $N$ = 216 prospective-longitudinal sample (listwise deletion). Variables were z-scored over each variable’s non-missing cases in the full sample. Statistics are reported at the nominal sample size. Abbreviations—$\beta$, standardized robust regression coefficient; $BF_{10}$, Bayes factor; CT-Phasic, phasic hemodynamic response to certain-and-imminent threat; dlPFC/FP, dorsolateral prefrontal cortex/frontal pole; $n$, number of cases retained.

#### dlPFC/FP and General Distress, Baseline General Distress Omitted from the Model

##### Table S61

*Prospective Associations Between Threat Reactivity in the Dorsolateral Prefrontal Cortex/Frontal Pole (dlPFC/FP) and General Distress Symptoms at Follow-Up, Moderated by Negative Life Events (NLE), Without Adjustment for Baseline General Distress*

| Predictor | $\beta$ | $SE$ | 95% CI | $t$ | Robust $df$ | $p$ | Partial $R^2$ | $BF_{10}$ | Credible ($BF_{10} \geq 3$, nominal $N$) |
| --- | --- | --- | --- | --- | --- | --- | --- | --- | --- |
| *Focal effects* | | | | | | | | | |
| UT-Sustained | 0.22 | 0.09 | [0.05, 0.39] | 2.57 | 188–210 | .01 | .03 | 1.85–1.95 | Does not meet |
| CT-Phasic | −0.23 | 0.07 | [−0.38, −0.09] | −3.12 | 188–210 | .002 | .04–.05 | 8.72–9.20 | Meets |
| UT-Sustained × NLE | 0.13 | 0.09 | [−0.04, 0.30] | 1.52 | 188–210 | .13 | .01 | 0.21–0.23 | Does not meet |
| CT-Phasic × NLE | −0.17 | 0.08 | [−0.32, −0.01] | −2.15 | 188–210 | .03 | .02 | 0.69–0.73 | Does not meet |
| *Control terms* | | | | | | | | | |
| NLE | 0.23 | 0.09 | [0.06, 0.40] | 2.65 | 188–210 | .009 | .03–.04 | 2.25–2.37 | Does not meet |
| Intercept | −0.08 | 0.08 | [−0.23, 0.07] | −1.01 | 188–210 | .32 | .00–.01 | | — |

*Note.* $N$ = 216 prospective-longitudinal sample (listwise deletion). Variables were z-scored over each variable’s non-missing cases in the full sample. Robust $df$, partial $R^2$ and $BF_{10}$ are reported for the nominal sample size (216), the sum of the robustness weights (194.3) and the Kish effective sample size (211.2). Intercept $BF_{10}$ is uninterpretable in fully standardized models. Abbreviations—$\beta$, standardized robust regression coefficient; $BF_{10}$, Bayes factor; CI, confidence interval; CT-Phasic, phasic hemodynamic response to certain-and-imminent threat; $df$, residual degrees of freedom (N minus estimated coefficients) rounded to the nearest integer; dlPFC/FP, dorsolateral prefrontal cortex/frontal pole; NLE, negative life events; partial $R^2$, squared partial correlation, $t^2 / (t^2 + df)$; $SE$, robust standard error; $t$, Student's $t$; UT-Sustained, sustained hemodynamic response to uncertain-and-distal threat.

### Supplementary Note 2

Leveraging the same robust analytic framework featured in the main report, we performed exploratory analyses of the remaining internalizing symptom dimensions assessed by the IDAS: Appetite Gain, Appetite Loss, Ill Temper, Insomnia, Lassitude, Social Anxiety, and Traumatic Intrusions. Given a lack of strong hypotheses, we refrain from interpreting these results in the main report. In brief, results revealed two associations that were credible and proved robust in follow-up fragility tests. First, heightened sustained frontocortical reactivity to uncertain-and-distal threat was associated with a less favorable longitudinal course of traumatic-intrusion symptoms across the 30-month follow-up ($t = 2.91$, $p = .004$, $BF_{10} = 4.69–5.12$) (**Supplementary Figure S6**). In follow-up analyses that considered each frontocortical region separately, only the midcingulate cortex (MCC) showed a credible and robust prospective association with future traumatic-intrusion symptoms ($t = 3.19$, $p = .002$, $BF_{10} = 11.15–12.19$) (**Supplementary Figure S7**). Second, among participants reporting above-average exposure to negative life events (NLEs), heightened phasic PAG reactivity to certain-and-imminent threat was associated with a more favorable course of social-anxiety symptoms ($t = -3.12$, $p = .002$, $BF_{10} = 8.91–9.50$; $+1$ *SD* slope: $p = .003$, $BF_{10} = 6.98–7.44$; $-1$ *SD* slope: $p = .12$, $BF_{10} = 0.24–0.25$) (**Supplementary Figure S8**). Two further interactions were credible but did not survive follow-up fragility testing. A key challenge for the future will be to assess the reproducibility of these preliminary discoveries.

### Exploratory Models

#### Table S62

*Cross-Sectional Associations Between Threat Reactivity in the Central Nucleus of the Amygdala (Ce) and Lassitude Symptoms at Baseline*

| Predictor | $\beta$ | $SE$ | 95% CI | $t$ | Robust $df$ | $p$ | Partial $R^2$ | $BF_{10}$ | Credible ($BF_{10} \geq 3$, nominal $N$) |
|---|---|---|---|---|---|---|---|---|---|
| *Focal effects* | | | | | | | | | |
| UT-Sustained | −0.15 | 0.07 | [−0.29, −0.01] | −2.08 | 199–217 | .04 | .02 | 0.59–0.61 | Does not meet |
| CT-Phasic | 0.08 | 0.07 | [−0.05, 0.22] | 1.20 | 199–217 | .23 | .01 | 0.14 | Does not meet |
| *Control terms* | | | | | | | | | |
| Intercept | −0.05 | 0.07 | [−0.19, 0.09] | −0.68 | 199–217 | .50 | .00 | | — |

*Note.* $N = 220$ cross-sectional sample (listwise deletion). Variables were z-scored over each variable’s non-missing cases in the full sample. Robust $df$, partial $R^2$ and $BF_{10}$ are reported for the nominal sample size (220), the sum of the robustness weights (202.4) and the Kish effective sample size (217.1). Intercept $BF_{10}$ is uninterpretable in fully standardized models. Abbreviations—$\beta$, standardized robust regression coefficient; $BF_{10}$, Bayes factor; Ce, central nucleus of the amygdala; CI, confidence interval; CT-Phasic, phasic hemodynamic response to certain-and-imminent threat; $df$, residual degrees of freedom (N minus estimated coefficients) rounded to the nearest integer; partial $R^2$, squared partial correlation, $t^2 / (t^2 + df)$; $SE$, robust standard error; $t$, Student's $t$; UT-Sustained, sustained hemodynamic response to uncertain-and-distal threat.

**Table S63**

*Cross-Sectional Associations Between Threat Reactivity in the Central Nucleus of the Amygdala (Ce) and Insomnia Symptoms at Baseline*

| Predictor | $\beta$ | $SE$ | 95% CI | $t$ | Robust $df$ | $p$ | Partial $R^2$ | $BF_{10}$ | Credible ($BF_{10} \geq 3$, nominal $N$) |
| --- | --- | --- | --- | --- | --- | --- | --- | --- | --- |
| *Focal effects* | | | | | | | | | |
| UT-Sustained | 0.00 | 0.06 | [−0.12, 0.11] | −0.03 | 194–217 | .98 | .00 | 0.07 | Does not meet |
| CT-Phasic | 0.11 | 0.07 | [−0.03, 0.25] | 1.59 | 194–217 | .11 | .01 | 0.24–0.25 | Does not meet |
| *Control terms* | | | | | | | | | |
| Intercept | −0.13 | 0.07 | [−0.26, 0.00] | −2.01 | 194–217 | .05 | .02 | | — |

*Note.* $N = 220$ cross-sectional sample (listwise deletion). Variables were z-scored over each variable’s non-missing cases in the full sample. Robust $df$, partial $R^2$ and $BF_{10}$ are reported for the nominal sample size (220), the sum of the robustness weights (197.4) and the Kish effective sample size (212.3). Intercept $BF_{10}$ is uninterpretable in fully standardized models. Abbreviations—$\beta$, standardized robust regression coefficient; $BF_{10}$, Bayes factor; Ce, central nucleus of the amygdala; CI, confidence interval; CT-Phasic, phasic hemodynamic response to certain-and-imminent threat; $df$, residual degrees of freedom (N minus estimated coefficients) rounded to the nearest integer; partial $R^2$, squared partial correlation, $t^2 / (t^2 + df)$; $SE$, robust standard error; $t$, Student's $t$; UT-Sustained, sustained hemodynamic response to uncertain-and-distal threat.

**Table S64**

*Cross-Sectional Associations Between Threat Reactivity in the Central Nucleus of the Amygdala (Ce) and Appetite Loss Symptoms at Baseline*

| Predictor | $\beta$ | *SE* | 95% CI | $t$ | Robust $df$ | $p$ | Partial $R^2$ | $BF_{10}$ | Credible ($BF_{10} \geq 3$, nominal $N$) |
| --- | --- | --- | --- | --- | --- | --- | --- | --- | --- |
| *Focal effects* | | | | | | | | | |
| UT-Sustained | 0.01 | 0.06 | [−0.11, 0.12] | 0.09 | 183–217 | .93 | .00 | 0.07 | Does not meet |
| CT-Phasic | 0.05 | 0.06 | [−0.06, 0.16] | 0.90 | 183–217 | .37 | .00 | 0.10–0.11 | Does not meet |
| *Control terms* | | | | | | | | | |
| Intercept | −0.25 | 0.09 | [−0.42, −0.07] | −2.73 | 183–217 | .007 | .03–.04 | | — |

*Note.* $N$ = 220 cross-sectional sample (listwise deletion). Variables were z-scored over each variable’s non-missing cases in the full sample. Robust $df$, partial $R^2$ and $BF_{10}$ are reported for the nominal sample size (220), the sum of the robustness weights (185.6) and the Kish effective sample size (204.1). Intercept $BF_{10}$ is uninterpretable in fully standardized models. Abbreviations—$\beta$, standardized robust regression coefficient; $BF_{10}$, Bayes factor; Ce, central nucleus of the amygdala; CI, confidence interval; CT-Phasic, phasic hemodynamic response to certain-and-imminent threat; $df$, residual degrees of freedom (N minus estimated coefficients) rounded to the nearest integer; partial $R^2$, squared partial correlation, $t^2 / (t^2 + df)$; *SE*, robust standard error; $t$, Student's $t$; UT-Sustained, sustained hemodynamic response to uncertain-and-distal threat.

#### Table S65

*Cross-Sectional Associations Between Threat Reactivity in the Central Nucleus of the Amygdala (Ce) and Appetite Gain Symptoms at Baseline*

| Predictor | $\beta$ | *SE* | 95% CI | $t$ | Robust $df$ | $p$ | Partial $R^2$ | $BF_{10}$ | Credible ($BF_{10} \geq 3$, nominal $N$) |
|---|---|---|---|---|---|---|---|---|---|
| *Focal effects* | | | | | | | | | |
| UT-Sustained | −0.04 | 0.07 | [−0.18, 0.09] | −0.64 | 195–217 | .52 | .00 | 0.08–0.09 | Does not meet |
| CT-Phasic | −0.04 | 0.06 | [−0.16, 0.08] | −0.71 | 195–217 | .48 | .00 | 0.09 | Does not meet |
| *Control terms* | | | | | | | | | |
| Intercept | −0.10 | 0.08 | [−0.25, 0.05] | −1.35 | 195–217 | .18 | .01 | | — |

*Note.* $N = 220$ cross-sectional sample (listwise deletion). Variables were z-scored over each variable’s non-missing cases in the full sample. Robust $df$, partial $R^2$ and $BF_{10}$ are reported for the nominal sample size (220), the sum of the robustness weights (198.4) and the Kish effective sample size (214.5). Intercept $BF_{10}$ is uninterpretable in fully standardized models. Abbreviations—$\beta$, standardized robust regression coefficient; $BF_{10}$, Bayes factor; Ce, central nucleus of the amygdala; CI, confidence interval; CT-Phasic, phasic hemodynamic response to certain-and-imminent threat; $df$, residual degrees of freedom (N minus estimated coefficients) rounded to the nearest integer; partial $R^2$, squared partial correlation, $t^2 / (t^2 + df)$; *SE*, robust standard error; $t$, Student's $t$; UT-Sustained, sustained hemodynamic response to uncertain-and-distal threat.

**Table S66**

*Cross-Sectional Associations Between Threat Reactivity in the Central Nucleus of the Amygdala (Ce) and Ill Temper Symptoms at Baseline*

| Predictor | $\beta$ | $SE$ | 95% CI | $t$ | Robust $df$ | $p$ | Partial $R^2$ | $BF_{10}$ | Credible ($BF_{10} \geq 3$, nominal $N$) |
|---|---|---|---|---|---|---|---|---|---|
| *Focal effects* | | | | | | | | | |
| UT-Sustained | 0.05 | 0.06 | [−0.06, 0.16] | 0.88 | 191–217 | .38 | .00 | 0.10–0.11 | Does not meet |
| CT-Phasic | −0.04 | 0.06 | [−0.17, 0.08] | −0.67 | 191–217 | .50 | .00 | 0.08–0.09 | Does not meet |
| *Control terms* | | | | | | | | | |
| Intercept | −0.18 | 0.07 | [−0.32, −0.03] | −2.38 | 191–217 | .02 | .03 | | — |

*Note.* $N = 220$ cross-sectional sample (listwise deletion). Variables were z-scored over each variable’s non-missing cases in the full sample. Robust $df$, partial $R^2$ and $BF_{10}$ are reported for the nominal sample size (220), the sum of the robustness weights (194.2) and the Kish effective sample size (209.8). Intercept $BF_{10}$ is uninterpretable in fully standardized models. Abbreviations—$\beta$, standardized robust regression coefficient; $BF_{10}$, Bayes factor; Ce, central nucleus of the amygdala; CI, confidence interval; CT-Phasic, phasic hemodynamic response to certain-and-imminent threat; $df$, residual degrees of freedom (N minus estimated coefficients) rounded to the nearest integer; partial $R^2$, squared partial correlation, $t^2 / (t^2 + df)$; $SE$, robust standard error; $t$, Student's $t$; UT-Sustained, sustained hemodynamic response to uncertain-and-distal threat.

**Table S67**

*Cross-Sectional Associations Between Threat Reactivity in the Central Nucleus of the Amygdala (Ce) and Social Anxiety Symptoms at Baseline*

| Predictor | $\beta$ | *SE* | 95% CI | $t$ | Robust *df* | $p$ | Partial $R^2$ | $BF_{10}$ | Credible ($BF_{10} \geq 3$, nominal $N$) |
|---|---|---|---|---|---|---|---|---|---|
| *Focal effects* | | | | | | | | | |
| UT-Sustained | −0.09 | 0.06 | [−0.21, 0.03] | −1.50 | 194–217 | .13 | .01 | 0.21–0.22 | Does not meet |
| CT-Phasic | 0.08 | 0.07 | [−0.05, 0.22] | 1.23 | 194–217 | .22 | .01 | 0.14–0.15 | Does not meet |
| *Control terms* | | | | | | | | | |
| Intercept | −0.12 | 0.08 | [−0.27, 0.03] | −1.55 | 194–217 | .12 | .01 | | — |

*Note.* $N = 220$ cross-sectional sample (listwise deletion). Variables were z-scored over each variable’s non-missing cases in the full sample. Robust *df*, partial $R^2$ and $BF_{10}$ are reported for the nominal sample size (220), the sum of the robustness weights (197.5) and the Kish effective sample size (213.6). Intercept $BF_{10}$ is uninterpretable in fully standardized models. Abbreviations—$\beta$, standardized robust regression coefficient; $BF_{10}$, Bayes factor; Ce, central nucleus of the amygdala; CI, confidence interval; CT-Phasic, phasic hemodynamic response to certain-and-imminent threat; *df*, residual degrees of freedom (N minus estimated coefficients) rounded to the nearest integer; partial $R^2$, squared partial correlation, $t^2 / (t^2 + df)$; *SE*, robust standard error; $t$, Student's $t$; UT-Sustained, sustained hemodynamic response to uncertain-and-distal threat.

**Table S68**

*Cross-Sectional Associations Between Threat Reactivity in the Central Nucleus of the Amygdala (Ce) and Traumatic Intrusions at Baseline*

| Predictor | $\beta$ | *SE* | 95% CI | $t$ | Robust $df$ | $p$ | Partial $R^2$ | $BF_{10}$ | Credible ($BF_{10} \geq 3$, nominal $N$) |
|---|---|---|---|---|---|---|---|---|---|
| *Focal effects* | | | | | | | | | |
| UT-Sustained | −0.02 | 0.06 | [−0.14, 0.10] | −0.36 | 183–217 | .72 | .00 | 0.07–0.08 | Does not meet |
| CT-Phasic | 0.02 | 0.05 | [−0.08, 0.13] | 0.41 | 183–217 | .68 | .00 | 0.07–0.08 | Does not meet |
| *Control terms* | | | | | | | | | |
| Intercept | −0.26 | 0.08 | [−0.41, −0.11] | −3.31 | 183–217 | .001 | .05–.06 | | — |

*Note.* $N = 220$ cross-sectional sample (listwise deletion). Variables were z-scored over each variable’s non-missing cases in the full sample. Robust $df$, partial $R^2$ and $BF_{10}$ are reported for the nominal sample size (220), the sum of the robustness weights (185.8) and the Kish effective sample size (202.1). Intercept $BF_{10}$ is uninterpretable in fully standardized models. Abbreviations—$\beta$, standardized robust regression coefficient; $BF_{10}$, Bayes factor; Ce, central nucleus of the amygdala; CI, confidence interval; CT-Phasic, phasic hemodynamic response to certain-and-imminent threat; $df$, residual degrees of freedom (N minus estimated coefficients) rounded to the nearest integer; partial $R^2$, squared partial correlation, $t^2 / (t^2 + df)$; *SE*, robust standard error; $t$, Student's $t$; UT-Sustained, sustained hemodynamic response to uncertain-and-distal threat.

**Table S69**

*Cross-Sectional Associations Between Threat Reactivity in the Bed Nucleus of the Stria Terminalis (BST) and Lassitude Symptoms at Baseline*

| Predictor | $\beta$ | $SE$ | 95% CI | $t$ | Robust $df$ | $p$ | Partial $R^2$ | $BF_{10}$ | Credible ($BF_{10} \geq 3$, nominal $N$) |
|---|---|---|---|---|---|---|---|---|---|
| *Focal effects* | | | | | | | | | |
| UT-Sustained | −0.14 | 0.07 | [−0.28, 0.01] | −1.84 | 200–217 | .07 | .02 | 0.37–0.39 | Does not meet |
| CT-Phasic | 0.02 | 0.07 | [−0.11, 0.16] | 0.33 | 200–217 | .74 | .00 | 0.07 | Does not meet |
| *Control terms* | | | | | | | | | |
| Intercept | −0.05 | 0.07 | [−0.19, 0.09] | −0.74 | 200–217 | .46 | .00 | | — |

*Note.* $N = 220$ cross-sectional sample (listwise deletion). Variables were z-scored over each variable’s non-missing cases in the full sample. Robust $df$, partial $R^2$ and $BF_{10}$ are reported for the nominal sample size (220), the sum of the robustness weights (202.7) and the Kish effective sample size (217.0). Intercept $BF_{10}$ is uninterpretable in fully standardized models. Abbreviations—$\beta$, standardized robust regression coefficient; $BF_{10}$, Bayes factor; BST, bed nucleus of the stria terminalis; CI, confidence interval; CT-Phasic, phasic hemodynamic response to certain-and-imminent threat; $df$, residual degrees of freedom (N minus estimated coefficients) rounded to the nearest integer; partial $R^2$, squared partial correlation, $t^2 / (t^2 + df)$; $SE$, robust standard error; $t$, Student's $t$; UT-Sustained, sustained hemodynamic response to uncertain-and-distal threat.

#### Table S70

*Cross-Sectional Associations Between Threat Reactivity in the Bed Nucleus of the Stria Terminalis (BST) and Insomnia Symptoms at Baseline*

| Predictor | $\beta$ | $SE$ | 95% CI | $t$ | Robust $df$ | $p$ | Partial $R^2$ | $BF_{10}$ | Credible ($BF_{10} \geq 3$, nominal $N$) |
|---|---|---|---|---|---|---|---|---|---|
| *Focal effects* | | | | | | | | | |
| UT-Sustained | −0.02 | 0.06 | [−0.14, 0.09] | −0.43 | 194–217 | .67 | .00 | 0.07–0.08 | Does not meet |
| CT-Phasic | −0.05 | 0.06 | [−0.16, 0.06] | −0.90 | 194–217 | .37 | .00 | 0.10–0.11 | Does not meet |
| *Control terms* | | | | | | | | | |
| Intercept | −0.14 | 0.07 | [−0.27, −0.01] | −2.05 | 194–217 | .04 | .02 | | — |

*Note.* $N = 220$ cross-sectional sample (listwise deletion). Variables were z-scored over each variable’s non-missing cases in the full sample. Robust $df$, partial $R^2$ and $BF_{10}$ are reported for the nominal sample size (220), the sum of the robustness weights (197.4) and the Kish effective sample size (212.4). Intercept $BF_{10}$ is uninterpretable in fully standardized models. Abbreviations—$\beta$, standardized robust regression coefficient; $BF_{10}$, Bayes factor; BST, bed nucleus of the stria terminalis; CI, confidence interval; CT-Phasic, phasic hemodynamic response to certain-and-imminent threat; $df$, residual degrees of freedom (N minus estimated coefficients) rounded to the nearest integer; partial $R^2$, squared partial correlation, $t^2 / (t^2 + df)$; $SE$, robust standard error; $t$, Student's $t$; UT-Sustained, sustained hemodynamic response to uncertain-and-distal threat.

**Table S71**

*Cross-Sectional Associations Between Threat Reactivity in the Bed Nucleus of the Stria Terminalis (BST) and Appetite Loss Symptoms at Baseline*

| Predictor | $\beta$ | $SE$ | 95% CI | $t$ | Robust $df$ | $p$ | Partial $R^2$ | $BF_{10}$ | Credible ($BF_{10} \geq 3$, nominal $N$) |
| --- | --- | --- | --- | --- | --- | --- | --- | --- | --- |
| *Focal effects* | | | | | | | | | |
| UT-Sustained | −0.02 | 0.05 | [−0.12, 0.09] | −0.31 | 182–217 | .76 | .00 | 0.07–0.08 | Does not meet |
| CT-Phasic | −0.02 | 0.07 | [−0.15, 0.10] | −0.37 | 182–217 | .71 | .00 | 0.07–0.08 | Does not meet |
| *Control terms* | | | | | | | | | |
| Intercept | −0.24 | 0.09 | [−0.43, −0.06] | −2.61 | 182–217 | .010 | .03–.04 | | — |

*Note.* $N = 220$ cross-sectional sample (listwise deletion). Variables were z-scored over each variable’s non-missing cases in the full sample. Robust $df$, partial $R^2$ and $BF_{10}$ are reported for the nominal sample size (220), the sum of the robustness weights (185.1) and the Kish effective sample size (204.0). Intercept $BF_{10}$ is uninterpretable in fully standardized models. Abbreviations—$\beta$, standardized robust regression coefficient; $BF_{10}$, Bayes factor; BST, bed nucleus of the stria terminalis; CI, confidence interval; CT-Phasic, phasic hemodynamic response to certain-and-imminent threat; $df$, residual degrees of freedom (N minus estimated coefficients) rounded to the nearest integer; partial $R^2$, squared partial correlation, $t^2 / (t^2 + df)$; $SE$, robust standard error; $t$, Student's $t$; UT-Sustained, sustained hemodynamic response to uncertain-and-distal threat.

**Table S72**

*Cross-Sectional Associations Between Threat Reactivity in the Bed Nucleus of the Stria Terminalis (BST) and Appetite Gain Symptoms at Baseline*

| Predictor | $\beta$ | *SE* | 95% CI | $t$ | Robust $df$ | $p$ | Partial $R^2$ | $BF_{10}$ | Credible ($BF_{10} \geq 3$, nominal $N$) |
|---|---|---|---|---|---|---|---|---|---|
| *Focal effects* | | | | | | | | | |
| UT-Sustained | −0.06 | 0.08 | [−0.21, 0.08] | −0.86 | 195–217 | .39 | .00 | 0.10 | Does not meet |
| CT-Phasic | −0.02 | 0.08 | [−0.18, 0.14] | −0.25 | 195–217 | .80 | .00 | 0.07 | Does not meet |
| *Control terms* | | | | | | | | | |
| Intercept | −0.11 | 0.08 | [−0.26, 0.04] | −1.39 | 195–217 | .17 | .01 | | — |

*Note.* $N = 220$ cross-sectional sample (listwise deletion). Variables were z-scored over each variable’s non-missing cases in the full sample. Robust $df$, partial $R^2$ and $BF_{10}$ are reported for the nominal sample size (220), the sum of the robustness weights (197.9) and the Kish effective sample size (214.0). Intercept $BF_{10}$ is uninterpretable in fully standardized models. Abbreviations—$\beta$, standardized robust regression coefficient; $BF_{10}$, Bayes factor; BST, bed nucleus of the stria terminalis; CI, confidence interval; CT-Phasic, phasic hemodynamic response to certain-and-imminent threat; $df$, residual degrees of freedom (N minus estimated coefficients) rounded to the nearest integer; partial $R^2$, squared partial correlation, $t^2 / (t^2 + df)$; *SE*, robust standard error; $t$, Student's $t$; UT-Sustained, sustained hemodynamic response to uncertain-and-distal threat.

**Table S73**

*Cross-Sectional Associations Between Threat Reactivity in the Bed Nucleus of the Stria Terminalis (BST) and Ill Temper Symptoms at Baseline*

| Predictor | $\beta$ | $SE$ | 95% CI | $t$ | Robust $df$ | $p$ | Partial $R^2$ | $BF_{10}$ | Credible ($BF_{10} \geq 3$, nominal $N$) |
|---|---|---|---|---|---|---|---|---|---|
| *Focal effects* | | | | | | | | | |
| UT-Sustained | −0.04 | 0.07 | [−0.17, 0.10] | −0.54 | 191–217 | .59 | .00 | 0.08 | Does not meet |
| CT-Phasic | 0.05 | 0.07 | [−0.09, 0.18] | 0.67 | 191–217 | .51 | .00 | 0.08–0.09 | Does not meet |
| *Control terms* | | | | | | | | | |
| Intercept | −0.17 | 0.08 | [−0.32, −0.02] | −2.23 | 191–217 | .03 | .02–.03 | | — |

*Note.* $N = 220$ cross-sectional sample (listwise deletion). Variables were z-scored over each variable’s non-missing cases in the full sample. Robust $df$, partial $R^2$ and $BF_{10}$ are reported for the nominal sample size (220), the sum of the robustness weights (194.3) and the Kish effective sample size (210.0). Intercept $BF_{10}$ is uninterpretable in fully standardized models. Abbreviations—$\beta$, standardized robust regression coefficient; $BF_{10}$, Bayes factor; BST, bed nucleus of the stria terminalis; CI, confidence interval; CT-Phasic, phasic hemodynamic response to certain-and-imminent threat; $df$, residual degrees of freedom (N minus estimated coefficients) rounded to the nearest integer; partial $R^2$, squared partial correlation, $t^2 / (t^2 + df)$; $SE$, robust standard error; $t$, Student's $t$; UT-Sustained, sustained hemodynamic response to uncertain-and-distal threat.

**Table S74**

*Cross-Sectional Associations Between Threat Reactivity in the Bed Nucleus of the Stria Terminalis (BST) and Social Anxiety Symptoms at Baseline*

| Predictor | $\beta$ | *SE* | 95% CI | $t$ | Robust *df* | $p$ | Partial $R^2$ | $BF_{10}$ | Credible ($BF_{10} \geq 3$, nominal $N$) |
| --- | --- | --- | --- | --- | --- | --- | --- | --- | --- |
| *Focal effects* | | | | | | | | | |
| UT-Sustained | −0.04 | 0.07 | [−0.18, 0.10] | −0.59 | 195–217 | .56 | .00 | 0.08 | Does not meet |
| CT-Phasic | −0.02 | 0.07 | [−0.16, 0.13] | −0.24 | 195–217 | .81 | .00 | 0.07 | Does not meet |
| *Control terms* | | | | | | | | | |
| Intercept | −0.12 | 0.08 | [−0.26, 0.03] | −1.53 | 195–217 | .13 | .01 | | — |

*Note.* $N = 220$ cross-sectional sample (listwise deletion). Variables were z-scored over each variable’s non-missing cases in the full sample. Robust *df*, partial $R^2$ and $BF_{10}$ are reported for the nominal sample size (220), the sum of the robustness weights (198.3) and the Kish effective sample size (213.9). Intercept $BF_{10}$ is uninterpretable in fully standardized models. Abbreviations—$\beta$, standardized robust regression coefficient; $BF_{10}$, Bayes factor; BST, bed nucleus of the stria terminalis; CI, confidence interval; CT-Phasic, phasic hemodynamic response to certain-and-imminent threat; *df*, residual degrees of freedom (N minus estimated coefficients) rounded to the nearest integer; partial $R^2$, squared partial correlation, $t^2 / (t^2 + df)$; *SE*, robust standard error; $t$, Student's $t$; UT-Sustained, sustained hemodynamic response to uncertain-and-distal threat.

**Table S75**
*Cross-Sectional Associations Between Threat Reactivity in the Bed Nucleus of the Stria Terminalis (BST) and Traumatic Intrusions at Baseline*

| Predictor | $\beta$ | $SE$ | 95% CI | $t$ | Robust $df$ | $p$ | Partial $R^2$ | $BF_{10}$ | Credible ($BF_{10} \geq 3$, nominal $N$) |
|---|---|---|---|---|---|---|---|---|---|
| *Focal effects* | | | | | | | | | |
| UT-Sustained | −0.09 | 0.06 | [−0.20, 0.02] | −1.66 | 183–217 | .10 | .01 | 0.27–0.29 | Does not meet |
| CT-Phasic | 0.00 | 0.04 | [−0.08, 0.08] | 0.11 | 183–217 | .91 | .00 | 0.07 | Does not meet |
| *Control terms* | | | | | | | | | |
| Intercept | −0.26 | 0.08 | [−0.40, −0.11] | −3.42 | 183–217 | < .001 | .05–.06 | | — |

*Note.* $N = 220$ cross-sectional sample (listwise deletion). Variables were z-scored over each variable’s non-missing cases in the full sample. Robust $df$, partial $R^2$ and $BF_{10}$ are reported for the nominal sample size (220), the sum of the robustness weights (185.8) and the Kish effective sample size (202.2). Intercept $BF_{10}$ is uninterpretable in fully standardized models. Abbreviations—$\beta$, standardized robust regression coefficient; $BF_{10}$, Bayes factor; BST, bed nucleus of the stria terminalis; CI, confidence interval; CT-Phasic, phasic hemodynamic response to certain-and-imminent threat; $df$, residual degrees of freedom (N minus estimated coefficients) rounded to the nearest integer; partial $R^2$, squared partial correlation, $t^2 / (t^2 + df)$; $SE$, robust standard error; $t$, Student's $t$; UT-Sustained, sustained hemodynamic response to uncertain-and-distal threat.

**Table S76**

*Cross-Sectional Associations Between Threat Reactivity in the Periaqueductal Gray (PAG) and Lassitude Symptoms at Baseline*

| Predictor | $\beta$ | $SE$ | 95% CI | $t$ | Robust $df$ | $p$ | Partial $R^2$ | $BF_{10}$ | Credible ($BF_{10} \geq 3$, nominal $N$) |
| --- | --- | --- | --- | --- | --- | --- | --- | --- | --- |
| *Focal effects* | | | | | | | | | |
| UT-Sustained | 0.06 | 0.07 | [−0.07, 0.19] | 0.91 | 200–217 | .36 | .00 | 0.10–0.11 | Does not meet |
| CT-Phasic | −0.05 | 0.06 | [−0.17, 0.06] | −0.88 | 200–217 | .38 | .00 | 0.10 | Does not meet |
| *Control terms* | | | | | | | | | |
| Intercept | −0.05 | 0.07 | [−0.19, 0.09] | −0.72 | 200–217 | .47 | .00 | | — |

*Note.* $N$ = 220 cross-sectional sample (listwise deletion). Variables were z-scored over each variable’s non-missing cases in the full sample. Robust $df$, partial $R^2$ and $BF_{10}$ are reported for the nominal sample size (220), the sum of the robustness weights (202.6) and the Kish effective sample size (217.1). Intercept $BF_{10}$ is uninterpretable in fully standardized models. Abbreviations—$\beta$, standardized robust regression coefficient; $BF_{10}$, Bayes factor; CI, confidence interval; CT-Phasic, phasic hemodynamic response to certain-and-imminent threat; $df$, residual degrees of freedom (N minus estimated coefficients) rounded to the nearest integer; PAG, periaqueductal gray; partial $R^2$, squared partial correlation, $t^2 / (t^2 + df)$; $SE$, robust standard error; $t$, Student's $t$; UT-Sustained, sustained hemodynamic response to uncertain-and-distal threat.

**Table S77**
*Cross-Sectional Associations Between Threat Reactivity in the Periaqueductal Gray (PAG) and Insomnia Symptoms at Baseline*

| Predictor | $\beta$ | $SE$ | 95% CI | $t$ | Robust $df$ | $p$ | Partial $R^2$ | $BF_{10}$ | Credible ($BF_{10} \geq 3$, nominal $N$) |
| --- | --- | --- | --- | --- | --- | --- | --- | --- | --- |
| *Focal effects* | | | | | | | | | |
| UT-Sustained | 0.01 | 0.06 | [−0.11, 0.14] | 0.22 | 195–217 | .83 | .00 | 0.07 | Does not meet |
| CT-Phasic | −0.01 | 0.06 | [−0.13, 0.10] | −0.19 | 195–217 | .85 | .00 | 0.07 | Does not meet |
| *Control terms* | | | | | | | | | |
| Intercept | −0.13 | 0.07 | [−0.26, 0.00] | −1.99 | 195–217 | .05 | .02 | | — |

*Note.* $N$ = 220 cross-sectional sample (listwise deletion). Variables were z-scored over each variable’s non-missing cases in the full sample. Robust $df$, partial $R^2$ and $BF_{10}$ are reported for the nominal sample size (220), the sum of the robustness weights (197.6) and the Kish effective sample size (212.5). Intercept $BF_{10}$ is uninterpretable in fully standardized models. Abbreviations—$\beta$, standardized robust regression coefficient; $BF_{10}$, Bayes factor; CI, confidence interval; CT-Phasic, phasic hemodynamic response to certain-and-imminent threat; $df$, residual degrees of freedom (N minus estimated coefficients) rounded to the nearest integer; PAG, periaqueductal gray; partial $R^2$, squared partial correlation, $t^2 / (t^2 + df)$; $SE$, robust standard error; $t$, Student's $t$; UT-Sustained, sustained hemodynamic response to uncertain-and-distal threat.

**Table S78**
*Cross-Sectional Associations Between Threat Reactivity in the Periaqueductal Gray (PAG) and Appetite Loss Symptoms at Baseline*

| Predictor | $\beta$ | $SE$ | 95% CI | $t$ | Robust $df$ | $p$ | Partial $R^2$ | $BF_{10}$ | Credible ($BF_{10} \geq 3$, nominal $N$) |
|---|---|---|---|---|---|---|---|---|---|
| *Focal effects* | | | | | | | | | |
| UT-Sustained | −0.06 | 0.06 | [−0.17, 0.06] | −0.98 | 183–217 | .33 | .00–.01 | 0.11–0.12 | Does not meet |
| CT-Phasic | 0.02 | 0.05 | [−0.08, 0.12] | 0.38 | 183–217 | .70 | .00 | 0.07–0.08 | Does not meet |
| *Control terms* | | | | | | | | | |
| Intercept | −0.24 | 0.09 | [−0.42, −0.07] | −2.69 | 183–217 | .008 | .03–.04 | | — |

*Note.* $N = 220$ cross-sectional sample (listwise deletion). Variables were z-scored over each variable’s non-missing cases in the full sample. Robust $df$, partial $R^2$ and $BF_{10}$ are reported for the nominal sample size (220), the sum of the robustness weights (186.1) and the Kish effective sample size (204.6). Intercept $BF_{10}$ is uninterpretable in fully standardized models. Abbreviations—$\beta$, standardized robust regression coefficient; $BF_{10}$, Bayes factor; CI, confidence interval; CT-Phasic, phasic hemodynamic response to certain-and-imminent threat; $df$, residual degrees of freedom (N minus estimated coefficients) rounded to the nearest integer; PAG, periaqueductal gray; partial $R^2$, squared partial correlation, $t^2 / (t^2 + df)$; $SE$, robust standard error; $t$, Student's $t$; UT-Sustained, sustained hemodynamic response to uncertain-and-distal threat.

**Table S79**

*Cross-Sectional Associations Between Threat Reactivity in the Periaqueductal Gray (PAG) and Appetite Gain Symptoms at Baseline*

| Predictor | $\beta$ | *SE* | 95% CI | $t$ | Robust $df$ | $p$ | Partial $R^2$ | $BF_{10}$ | Credible ($BF_{10} \geq 3$, nominal $N$) |
| --- | --- | --- | --- | --- | --- | --- | --- | --- | --- |
| *Focal effects* | | | | | | | | | |
| UT-Sustained | 0.00 | 0.07 | [−0.13, 0.14] | 0.01 | 195–217 | .99 | .00 | 0.07 | Does not meet |
| CT-Phasic | −0.08 | 0.07 | [−0.21, 0.06] | −1.09 | 195–217 | .28 | .01 | 0.12–0.13 | Does not meet |
| *Control terms* | | | | | | | | | |
| Intercept | −0.11 | 0.08 | [−0.26, 0.04] | −1.42 | 195–217 | .16 | .01 | | — |

*Note.* $N = 220$ cross-sectional sample (listwise deletion). Variables were z-scored over each variable’s non-missing cases in the full sample. Robust $df$, partial $R^2$ and $BF_{10}$ are reported for the nominal sample size (220), the sum of the robustness weights (197.8) and the Kish effective sample size (214.0). Intercept $BF_{10}$ is uninterpretable in fully standardized models. Abbreviations—$\beta$, standardized robust regression coefficient; $BF_{10}$, Bayes factor; CI, confidence interval; CT-Phasic, phasic hemodynamic response to certain-and-imminent threat; $df$, residual degrees of freedom (N minus estimated coefficients) rounded to the nearest integer; PAG, periaqueductal gray; partial $R^2$, squared partial correlation, $t^2 / (t^2 + df)$; *SE*, robust standard error; $t$, Student's $t$; UT-Sustained, sustained hemodynamic response to uncertain-and-distal threat.

**Table S80**
*Cross-Sectional Associations Between Threat Reactivity in the Periaqueductal Gray (PAG) and Ill Temper Symptoms at Baseline*

| Predictor | $\beta$ | $SE$ | 95% CI | $t$ | Robust $df$ | $p$ | Partial $R^2$ | $BF_{10}$ | Credible ($BF_{10} \geq 3$, nominal $N$) |
| --- | --- | --- | --- | --- | --- | --- | --- | --- | --- |
| *Focal effects* | | | | | | | | | |
| UT-Sustained | −0.02 | 0.07 | [−0.15, 0.12] | −0.22 | 190–217 | .82 | .00 | 0.07 | Does not meet |
| CT-Phasic | −0.07 | 0.06 | [−0.18, 0.04] | −1.21 | 190–217 | .23 | .01 | 0.14–0.15 | Does not meet |
| *Control terms* | | | | | | | | | |
| Intercept | −0.18 | 0.08 | [−0.33, −0.02] | −2.21 | 190–217 | .03 | .02–.03 | | — |

*Note.* $N = 220$ cross-sectional sample (listwise deletion). Variables were z-scored over each variable’s non-missing cases in the full sample. Robust $df$, partial $R^2$ and $BF_{10}$ are reported for the nominal sample size (220), the sum of the robustness weights (193.1) and the Kish effective sample size (209.4). Intercept $BF_{10}$ is uninterpretable in fully standardized models. Abbreviations—$\beta$, standardized robust regression coefficient; $BF_{10}$, Bayes factor; CI, confidence interval; CT-Phasic, phasic hemodynamic response to certain-and-imminent threat; $df$, residual degrees of freedom (N minus estimated coefficients) rounded to the nearest integer; PAG, periaqueductal gray; partial $R^2$, squared partial correlation, $t^2 / (t^2 + df)$; $SE$, robust standard error; $t$, Student's $t$; UT-Sustained, sustained hemodynamic response to uncertain-and-distal threat.

**Table S81**
*Cross-Sectional Associations Between Threat Reactivity in the Periaqueductal Gray (PAG) and Social Anxiety Symptoms at Baseline*

| Predictor | $\beta$ | $SE$ | 95% CI | $t$ | Robust $df$ | $p$ | Partial $R^2$ | $BF_{10}$ | Credible ($BF_{10} \geq 3$, nominal $N$) |
| --- | --- | --- | --- | --- | --- | --- | --- | --- | --- |
| *Focal effects* | | | | | | | | | |
| UT-Sustained | −0.08 | 0.07 | [−0.21, 0.05] | −1.24 | 195–217 | .22 | .01 | 0.14–0.15 | Does not meet |
| CT-Phasic | 0.10 | 0.06 | [−0.02, 0.22] | 1.57 | 195–217 | .12 | .01 | 0.23–0.25 | Does not meet |
| *Control terms* | | | | | | | | | |
| Intercept | −0.12 | 0.07 | [−0.27, 0.03] | −1.59 | 195–217 | .11 | .01 | | — |

*Note.* $N = 220$ cross-sectional sample (listwise deletion). Variables were z-scored over each variable’s non-missing cases in the full sample. Robust $df$, partial $R^2$ and $BF_{10}$ are reported for the nominal sample size (220), the sum of the robustness weights (198.2) and the Kish effective sample size (213.7). Intercept $BF_{10}$ is uninterpretable in fully standardized models. Abbreviations—$\beta$, standardized robust regression coefficient; $BF_{10}$, Bayes factor; CI, confidence interval; CT-Phasic, phasic hemodynamic response to certain-and-imminent threat; $df$, residual degrees of freedom (N minus estimated coefficients) rounded to the nearest integer; PAG, periaqueductal gray; partial $R^2$, squared partial correlation, $t^2 / (t^2 + df)$; $SE$, robust standard error; $t$, Student's $t$; UT-Sustained, sustained hemodynamic response to uncertain-and-distal threat.

**Table S82**

*Cross-Sectional Associations Between Threat Reactivity in the Periaqueductal Gray (PAG) and Traumatic Intrusions at Baseline*

| Predictor | $\beta$ | *SE* | 95% CI | $t$ | Robust $df$ | $p$ | Partial $R^2$ | $BF_{10}$ | Credible ($BF_{10} \geq 3$, nominal $N$) |
|---|---|---|---|---|---|---|---|---|---|
| *Focal effects* | | | | | | | | | |
| UT-Sustained | −0.07 | 0.05 | [−0.17, 0.03] | −1.41 | 183–217 | .16 | .01 | 0.18–0.20 | Does not meet |
| CT-Phasic | −0.01 | 0.05 | [−0.10, 0.08] | −0.24 | 183–217 | .81 | .00 | 0.07–0.08 | Does not meet |
| *Control terms* | | | | | | | | | |
| Intercept | −0.26 | 0.08 | [−0.41, −0.11] | −3.37 | 183–217 | < .001 | .05–.06 | | — |

*Note.* $N = 220$ cross-sectional sample (listwise deletion). Variables were z-scored over each variable’s non-missing cases in the full sample. Robust $df$, partial $R^2$ and $BF_{10}$ are reported for the nominal sample size (220), the sum of the robustness weights (185.8) and the Kish effective sample size (202.2). Intercept $BF_{10}$ is uninterpretable in fully standardized models. Abbreviations—$\beta$, standardized robust regression coefficient; $BF_{10}$, Bayes factor; CI, confidence interval; CT-Phasic, phasic hemodynamic response to certain-and-imminent threat; $df$, residual degrees of freedom (N minus estimated coefficients) rounded to the nearest integer; PAG, periaqueductal gray; partial $R^2$, squared partial correlation, $t^2 / (t^2 + df)$; *SE*, robust standard error; $t$, Student's $t$; UT-Sustained, sustained hemodynamic response to uncertain-and-distal threat.

**Table S83**

*Cross-Sectional Associations Between Threat Reactivity in the Frontocortical Composite and Lassitude Symptoms at Baseline*

| Predictor | $\beta$ | $SE$ | 95% CI | $t$ | Robust $df$ | $p$ | Partial $R^2$ | $BF_{10}$ | Credible ($BF_{10} \geq 3$, nominal $N$) |
|---|---|---|---|---|---|---|---|---|---|
| *Focal effects* | | | | | | | | | |
| UT-Sustained | 0.03 | 0.08 | [−0.13, 0.20] | 0.36 | 200–217 | .72 | .00 | 0.07 | Does not meet |
| CT-Phasic | −0.11 | 0.09 | [−0.29, 0.06] | −1.25 | 200–217 | .21 | .01 | 0.15 | Does not meet |
| *Control terms* | | | | | | | | | |
| Intercept | −0.05 | 0.07 | [−0.19, 0.09] | −0.72 | 200–217 | .47 | .00 | | — |

*Note.* $N$ = 220 cross-sectional sample (listwise deletion). Variables were z-scored over each variable’s non-missing cases in the full sample. Robust $df$, partial $R^2$ and $BF_{10}$ are reported for the nominal sample size (220), the sum of the robustness weights (202.7) and the Kish effective sample size (217.0). Intercept $BF_{10}$ is uninterpretable in fully standardized models. Abbreviations—$\beta$, standardized robust regression coefficient; $BF_{10}$, Bayes factor; CI, confidence interval; CT-Phasic, phasic hemodynamic response to certain-and-imminent threat; $df$, residual degrees of freedom (N minus estimated coefficients) rounded to the nearest integer; partial $R^2$, squared partial correlation, $t^2 / (t^2 + df)$; $SE$, robust standard error; $t$, Student's $t$; UT-Sustained, sustained hemodynamic response to uncertain-and-distal threat.

**Table S84**

*Cross-Sectional Associations Between Threat Reactivity in the Frontocortical Composite and Insomnia Symptoms at Baseline*

| Predictor | $\beta$ | $SE$ | 95% CI | $t$ | Robust $df$ | $p$ | Partial $R^2$ | $BF_{10}$ | Credible ($BF_{10} \geq 3$, nominal $N$) |
|---|---|---|---|---|---|---|---|---|---|
| *Focal effects* | | | | | | | | | |
| UT-Sustained | 0.02 | 0.07 | [−0.13, 0.17] | 0.26 | 195–217 | .80 | .00 | 0.07 | Does not meet |
| CT-Phasic | −0.16 | 0.08 | [−0.32, 0.01] | −1.85 | 195–217 | .07 | .02 | 0.37–0.39 | Does not meet |
| *Control terms* | | | | | | | | | |
| Intercept | −0.12 | 0.07 | [−0.25, 0.01] | −1.87 | 195–217 | .06 | .02 | | — |

*Note.* $N$ = 220 cross-sectional sample (listwise deletion). Variables were z-scored over each variable’s non-missing cases in the full sample. Robust $df$, partial $R^2$ and $BF_{10}$ are reported for the nominal sample size (220), the sum of the robustness weights (198.1) and the Kish effective sample size (212.9). Intercept $BF_{10}$ is uninterpretable in fully standardized models. Abbreviations—$\beta$, standardized robust regression coefficient; $BF_{10}$, Bayes factor; CI, confidence interval; CT-Phasic, phasic hemodynamic response to certain-and-imminent threat; $df$, residual degrees of freedom (N minus estimated coefficients) rounded to the nearest integer; partial $R^2$, squared partial correlation, $t^2 / (t^2 + df)$; $SE$, robust standard error; $t$, Student's $t$; UT-Sustained, sustained hemodynamic response to uncertain-and-distal threat.

**Table S85**
*Cross-Sectional Associations Between Threat Reactivity in the Frontocortical Composite and Appetite Loss Symptoms at Baseline*

| Predictor | $\beta$ | *SE* | 95% CI | $t$ | Robust *df* | $p$ | Partial $R^2$ | $BF_{10}$ | Credible ($BF_{10} \geq 3$, nominal $N$) |
|---|---|---|---|---|---|---|---|---|---|
| *Focal effects* | | | | | | | | | |
| UT-Sustained | 0.06 | 0.06 | [−0.05, 0.17] | 1.06 | 183–217 | .29 | .01 | 0.12–0.13 | Does not meet |
| CT-Phasic | −0.14 | 0.08 | [−0.29, 0.01] | −1.78 | 183–217 | .08 | .01–.02 | 0.33–0.36 | Does not meet |
| *Control terms* | | | | | | | | | |
| Intercept | −0.23 | 0.09 | [−0.41, −0.06] | −2.67 | 183–217 | .008 | .03–.04 | | — |

*Note.* $N = 220$ cross-sectional sample (listwise deletion). Variables were z-scored over each variable’s non-missing cases in the full sample. Robust *df*, partial $R^2$ and $BF_{10}$ are reported for the nominal sample size (220), the sum of the robustness weights (186.0) and the Kish effective sample size (204.8). Intercept $BF_{10}$ is uninterpretable in fully standardized models. Abbreviations—$\beta$, standardized robust regression coefficient; $BF_{10}$, Bayes factor; CI, confidence interval; CT-Phasic, phasic hemodynamic response to certain-and-imminent threat; *df*, residual degrees of freedom (N minus estimated coefficients) rounded to the nearest integer; partial $R^2$, squared partial correlation, $t^2 / (t^2 + df)$; *SE*, robust standard error; $t$, Student's $t$; UT-Sustained, sustained hemodynamic response to uncertain-and-distal threat.

#### Table S86

*Cross-Sectional Associations Between Threat Reactivity in the Frontocortical Composite and Appetite Gain Symptoms at Baseline*

| Predictor | $\beta$ | $SE$ | 95% CI | $t$ | Robust $df$ | $p$ | Partial $R^2$ | $BF_{10}$ | Credible ($BF_{10} \geq 3$, nominal $N$) |
| --- | --- | --- | --- | --- | --- | --- | --- | --- | --- |
| *Focal effects* | | | | | | | | | |
| UT-Sustained | 0.08 | 0.09 | [−0.10, 0.25] | 0.88 | 195–217 | .38 | .00 | 0.10 | Does not meet |
| CT-Phasic | −0.14 | 0.11 | [−0.35, 0.08] | −1.26 | 195–217 | .21 | .01 | 0.15–0.16 | Does not meet |
| *Control terms* | | | | | | | | | |
| Intercept | −0.11 | 0.08 | [−0.25, 0.04] | −1.40 | 195–217 | .16 | .01 | | — |

*Note.* $N = 220$ cross-sectional sample (listwise deletion). Variables were z-scored over each variable’s non-missing cases in the full sample. Robust $df$, partial $R^2$ and $BF_{10}$ are reported for the nominal sample size (220), the sum of the robustness weights (198.3) and the Kish effective sample size (214.3). Intercept $BF_{10}$ is uninterpretable in fully standardized models. Abbreviations—$\beta$, standardized robust regression coefficient; $BF_{10}$, Bayes factor; CI, confidence interval; CT-Phasic, phasic hemodynamic response to certain-and-imminent threat; $df$, residual degrees of freedom (N minus estimated coefficients) rounded to the nearest integer; partial $R^2$, squared partial correlation, $t^2 / (t^2 + df)$; $SE$, robust standard error; $t$, Student's $t$; UT-Sustained, sustained hemodynamic response to uncertain-and-distal threat.

**Table S87**
*Cross-Sectional Associations Between Threat Reactivity in the Frontocortical Composite and Ill Temper Symptoms at Baseline*

| Predictor | $\beta$ | $SE$ | 95% CI | $t$ | Robust $df$ | $p$ | Partial $R^2$ | $BF_{10}$ | Credible ($BF_{10} \geq 3$, nominal $N$) |
|---|---|---|---|---|---|---|---|---|---|
| *Focal effects* | | | | | | | | | |
| UT-Sustained | 0.01 | 0.07 | [−0.12, 0.14] | 0.09 | 191–217 | .93 | .00 | 0.07 | Does not meet |
| CT-Phasic | −0.08 | 0.07 | [−0.22, 0.05] | −1.21 | 191–217 | .23 | .01 | 0.14–0.15 | Does not meet |
| *Control terms* | | | | | | | | | |
| Intercept | −0.17 | 0.08 | [−0.32, −0.03] | −2.30 | 191–217 | .02 | .02–.03 | | — |

*Note.* $N = 220$ cross-sectional sample (listwise deletion). Variables were z-scored over each variable’s non-missing cases in the full sample. Robust $df$, partial $R^2$ and $BF_{10}$ are reported for the nominal sample size (220), the sum of the robustness weights (193.8) and the Kish effective sample size (209.7). Intercept $BF_{10}$ is uninterpretable in fully standardized models. Abbreviations—$\beta$, standardized robust regression coefficient; $BF_{10}$, Bayes factor; CI, confidence interval; CT-Phasic, phasic hemodynamic response to certain-and-imminent threat; $df$, residual degrees of freedom (N minus estimated coefficients) rounded to the nearest integer; partial $R^2$, squared partial correlation, $t^2 / (t^2 + df)$; $SE$, robust standard error; $t$, Student's $t$; UT-Sustained, sustained hemodynamic response to uncertain-and-distal threat.

**Table S88**

*Cross-Sectional Associations Between Threat Reactivity in the Frontocortical Composite and Social Anxiety Symptoms at Baseline*

| Predictor | $\beta$ | *SE* | 95% CI | $t$ | Robust *df* | $p$ | Partial $R^2$ | $BF_{10}$ | Credible ($BF_{10} \geq 3$, nominal $N$) |
| --- | --- | --- | --- | --- | --- | --- | --- | --- | --- |
| *Focal effects* | | | | | | | | | |
| UT-Sustained | 0.07 | 0.08 | [−0.09, 0.22] | 0.84 | 195–217 | .40 | .00 | 0.10 | Does not meet |
| CT-Phasic | −0.10 | 0.09 | [−0.27, 0.07] | −1.12 | 195–217 | .26 | .01 | 0.13 | Does not meet |
| *Control terms* | | | | | | | | | |
| Intercept | −0.11 | 0.08 | [−0.26, 0.04] | −1.50 | 195–217 | .14 | .01 | | — |

*Note.* $N = 220$ cross-sectional sample (listwise deletion). Variables were z-scored over each variable’s non-missing cases in the full sample. Robust *df*, partial $R^2$ and $BF_{10}$ are reported for the nominal sample size (220), the sum of the robustness weights (198.4) and the Kish effective sample size (214.0). Intercept $BF_{10}$ is uninterpretable in fully standardized models. Abbreviations—$\beta$, standardized robust regression coefficient; $BF_{10}$, Bayes factor; CI, confidence interval; CT-Phasic, phasic hemodynamic response to certain-and-imminent threat; *df*, residual degrees of freedom (N minus estimated coefficients) rounded to the nearest integer; partial $R^2$, squared partial correlation, $t^2 / (t^2 + df)$; *SE*, robust standard error; $t$, Student's $t$; UT-Sustained, sustained hemodynamic response to uncertain-and-distal threat.

**Table S89**

*Cross-Sectional Associations Between Threat Reactivity in the Frontocortical Composite and Traumatic Intrusions at Baseline*

| Predictor | $\beta$ | *SE* | 95% CI | $t$ | Robust $df$ | $p$ | Partial $R^2$ | $BF_{10}$ | Credible ($BF_{10} \geq 3$, nominal $N$) |
|---|---|---|---|---|---|---|---|---|---|
| *Focal effects* | | | | | | | | | |
| UT-Sustained | −0.07 | 0.06 | [−0.18, 0.04] | −1.30 | 183–217 | .20 | .01 | 0.16–0.17 | Does not meet |
| CT-Phasic | −0.02 | 0.07 | [−0.14, 0.11] | −0.24 | 183–217 | .81 | .00 | 0.07–0.08 | Does not meet |
| *Control terms* | | | | | | | | | |
| Intercept | −0.26 | 0.07 | [−0.41, −0.11] | −3.48 | 183–217 | < .001 | .05–.06 | | — |

*Note.* $N = 220$ cross-sectional sample (listwise deletion). Variables were z-scored over each variable’s non-missing cases in the full sample. Robust $df$, partial $R^2$ and $BF_{10}$ are reported for the nominal sample size (220), the sum of the robustness weights (185.7) and the Kish effective sample size (201.8). Intercept $BF_{10}$ is uninterpretable in fully standardized models. Abbreviations—$\beta$, standardized robust regression coefficient; $BF_{10}$, Bayes factor; CI, confidence interval; CT-Phasic, phasic hemodynamic response to certain-and-imminent threat; $df$, residual degrees of freedom (N minus estimated coefficients) rounded to the nearest integer; partial $R^2$, squared partial correlation, $t^2 / (t^2 + df)$; *SE*, robust standard error; $t$, Student's $t$; UT-Sustained, sustained hemodynamic response to uncertain-and-distal threat.

**Table S90**

*Cross-Sectional Associations Between Whole-Brain NA Signature Threat Reactivity and Lassitude Symptoms at Baseline*

| Predictor | $\beta$ | $SE$ | 95% CI | $t$ | Robust $df$ | $p$ | Partial $R^2$ | $BF_{10}$ | Credible ($BF_{10} \geq 3$, nominal $N$) |
|---|---|---|---|---|---|---|---|---|---|
| *Focal effects* | | | | | | | | | |
| UT-Sustained | 0.12 | 0.07 | [−0.01, 0.26] | 1.80 | 200–217 | .07 | .01–.02 | 0.34–0.35 | Does not meet |
| CT-Phasic | −0.03 | 0.08 | [−0.19, 0.13] | −0.35 | 200–217 | .73 | .00 | 0.07 | Does not meet |
| *Control terms* | | | | | | | | | |
| Intercept | −0.05 | 0.07 | [−0.19, 0.09] | −0.69 | 200–217 | .49 | .00 | | — |

*Note.* $N$ = 220 cross-sectional sample (listwise deletion). Variables were z-scored over each variable’s non-missing cases in the full sample. Robust $df$, partial $R^2$ and $BF_{10}$ are reported for the nominal sample size (220), the sum of the robustness weights (202.7) and the Kish effective sample size (217.1). Intercept $BF_{10}$ is uninterpretable in fully standardized models. Abbreviations—$\beta$, standardized robust regression coefficient; $BF_{10}$, Bayes factor; CI, confidence interval; CT-Phasic, phasic hemodynamic response to certain-and-imminent threat; $df$, residual degrees of freedom (N minus estimated coefficients) rounded to the nearest integer; NA, negative affect; partial $R^2$, squared partial correlation, $t^2 / (t^2 + df)$; $SE$, robust standard error; $t$, Student's $t$; UT-Sustained, sustained hemodynamic response to uncertain-and-distal threat.

**Table S91**
*Cross-Sectional Associations Between Whole-Brain NA Signature Threat Reactivity and Insomnia Symptoms at Baseline*

| Predictor | $\beta$ | $SE$ | 95% CI | $t$ | Robust $df$ | $p$ | Partial $R^2$ | $BF_{10}$ | Credible ($BF_{10} \geq 3$, nominal $N$) |
|---|---|---|---|---|---|---|---|---|---|
| *Focal effects* | | | | | | | | | |
| UT-Sustained | 0.06 | 0.08 | [−0.09, 0.21] | 0.79 | 195–217 | .43 | .00 | 0.09–0.10 | Does not meet |
| CT-Phasic | −0.04 | 0.07 | [−0.18, 0.09] | −0.66 | 195–217 | .51 | .00 | 0.08–0.09 | Does not meet |
| *Control terms* | | | | | | | | | |
| Intercept | −0.13 | 0.07 | [−0.26, 0.00] | −2.01 | 195–217 | .05 | .02 | | — |

*Note.* $N = 220$ cross-sectional sample (listwise deletion). Variables were z-scored over each variable’s non-missing cases in the full sample. Robust $df$, partial $R^2$ and $BF_{10}$ are reported for the nominal sample size (220), the sum of the robustness weights (197.6) and the Kish effective sample size (212.5). Intercept $BF_{10}$ is uninterpretable in fully standardized models. Abbreviations—$\beta$, standardized robust regression coefficient; $BF_{10}$, Bayes factor; CI, confidence interval; CT-Phasic, phasic hemodynamic response to certain-and-imminent threat; $df$, residual degrees of freedom (N minus estimated coefficients) rounded to the nearest integer; NA, negative affect; partial $R^2$, squared partial correlation, $t^2 / (t^2 + df)$; $SE$, robust standard error; $t$, Student's $t$; UT-Sustained, sustained hemodynamic response to uncertain-and-distal threat.

**Table S92**

*Cross-Sectional Associations Between Whole-Brain NA Signature Threat Reactivity and Appetite Loss Symptoms at Baseline*

| Predictor | $\beta$ | $SE$ | 95% CI | $t$ | Robust $df$ | $p$ | Partial $R^2$ | $BF_{10}$ | Credible ($BF_{10} \geq 3$, nominal $N$) |
|---|---|---|---|---|---|---|---|---|---|
| *Focal effects* | | | | | | | | | |
| UT-Sustained | 0.11 | 0.07 | [−0.02, 0.24] | 1.62 | 183–217 | .11 | .01 | 0.25–0.27 | Does not meet |
| CT-Phasic | −0.06 | 0.06 | [−0.18, 0.05] | −1.07 | 183–217 | .28 | .01 | 0.12–0.13 | Does not meet |
| *Control terms* | | | | | | | | | |
| Intercept | −0.24 | 0.09 | [−0.41, −0.06] | −2.70 | 183–217 | .008 | .03–.04 | | — |

*Note.* $N = 220$ cross-sectional sample (listwise deletion). Variables were z-scored over each variable’s non-missing cases in the full sample. Robust $df$, partial $R^2$ and $BF_{10}$ are reported for the nominal sample size (220), the sum of the robustness weights (186.3) and the Kish effective sample size (204.8). Intercept $BF_{10}$ is uninterpretable in fully standardized models. Abbreviations—$\beta$, standardized robust regression coefficient; $BF_{10}$, Bayes factor; CI, confidence interval; CT-Phasic, phasic hemodynamic response to certain-and-imminent threat; $df$, residual degrees of freedom (N minus estimated coefficients) rounded to the nearest integer; NA, negative affect; partial $R^2$, squared partial correlation, $t^2 / (t^2 + df)$; $SE$, robust standard error; $t$, Student's $t$; UT-Sustained, sustained hemodynamic response to uncertain-and-distal threat.

#### Table S93

*Cross-Sectional Associations Between Whole-Brain NA Signature Threat Reactivity and Appetite Gain Symptoms at Baseline*

| Predictor | $\beta$ | *SE* | 95% CI | $t$ | Robust *df* | $p$ | Partial $R^2$ | $BF_{10}$ | Credible ($BF_{10} \geq 3$, nominal $N$) |
| --- | --- | --- | --- | --- | --- | --- | --- | --- | --- |
| *Focal effects* | | | | | | | | | |
| UT-Sustained | −0.14 | 0.10 | [−0.32, 0.05] | −1.44 | 194–217 | .15 | .01 | 0.19–0.20 | Does not meet |
| CT-Phasic | 0.00 | 0.10 | [−0.20, 0.19] | −0.04 | 194–217 | .97 | .00 | 0.07 | Does not meet |
| *Control terms* | | | | | | | | | |
| Intercept | −0.11 | 0.08 | [−0.26, 0.04] | −1.44 | 194–217 | .15 | .01 | | — |

*Note.* $N = 220$ cross-sectional sample (listwise deletion). Variables were z-scored over each variable’s non-missing cases in the full sample. Robust *df*, partial $R^2$ and $BF_{10}$ are reported for the nominal sample size (220), the sum of the robustness weights (197.1) and the Kish effective sample size (213.7). Intercept $BF_{10}$ is uninterpretable in fully standardized models. Abbreviations—$\beta$, standardized robust regression coefficient; $BF_{10}$, Bayes factor; CI, confidence interval; CT-Phasic, phasic hemodynamic response to certain-and-imminent threat; *df*, residual degrees of freedom (N minus estimated coefficients) rounded to the nearest integer; NA, negative affect; partial $R^2$, squared partial correlation, $t^2 / (t^2 + df)$; *SE*, robust standard error; $t$, Student's $t$; UT-Sustained, sustained hemodynamic response to uncertain-and-distal threat.

**Table S94**

*Cross-Sectional Associations Between Whole-Brain NA Signature Threat Reactivity and Ill Temper Symptoms at Baseline*

| Predictor | $\beta$ | *SE* | 95% CI | $t$ | Robust $df$ | $p$ | Partial $R^2$ | $BF_{10}$ | Credible ($BF_{10} \geq 3$, nominal $N$) |
|---|---|---|---|---|---|---|---|---|---|
| *Focal effects* | | | | | | | | | |
| UT-Sustained | 0.04 | 0.08 | [−0.12, 0.21] | 0.53 | 190–217 | .59 | .00 | 0.08 | Does not meet |
| CT-Phasic | −0.04 | 0.07 | [−0.18, 0.10] | −0.50 | 190–217 | .62 | .00 | 0.08 | Does not meet |
| *Control terms* | | | | | | | | | |
| Intercept | −0.18 | 0.08 | [−0.33, −0.03] | −2.35 | 190–217 | .02 | .02–.03 | | — |

*Note.* $N = 220$ cross-sectional sample (listwise deletion). Variables were z-scored over each variable’s non-missing cases in the full sample. Robust $df$, partial $R^2$ and $BF_{10}$ are reported for the nominal sample size (220), the sum of the robustness weights (193.3) and the Kish effective sample size (209.4). Intercept $BF_{10}$ is uninterpretable in fully standardized models. Abbreviations—$\beta$, standardized robust regression coefficient; $BF_{10}$, Bayes factor; CI, confidence interval; CT-Phasic, phasic hemodynamic response to certain-and-imminent threat; $df$, residual degrees of freedom (N minus estimated coefficients) rounded to the nearest integer; NA, negative affect; partial $R^2$, squared partial correlation, $t^2 / (t^2 + df)$; *SE*, robust standard error; $t$, Student's $t$; UT-Sustained, sustained hemodynamic response to uncertain-and-distal threat.

**Table S95**

*Cross-Sectional Associations Between Whole-Brain NA Signature Threat Reactivity and Social Anxiety Symptoms at Baseline*

| Predictor | $\beta$ | *SE* | 95% CI | $t$ | Robust $df$ | $p$ | Partial $R^2$ | $BF_{10}$ | Credible ($BF_{10} \geq 3$, nominal $N$) |
|---|---|---|---|---|---|---|---|---|---|
| *Focal effects* | | | | | | | | | |
| UT-Sustained | −0.02 | 0.06 | [−0.15, 0.10] | −0.37 | 195–217 | .71 | .00 | 0.07–0.08 | Does not meet |
| CT-Phasic | 0.10 | 0.08 | [−0.05, 0.25] | 1.24 | 195–217 | .22 | .01 | 0.15 | Does not meet |
| *Control terms* | | | | | | | | | |
| Intercept | −0.11 | 0.08 | [−0.26, 0.04] | −1.45 | 195–217 | .15 | .01 | | — |

*Note.* $N$ = 220 cross-sectional sample (listwise deletion). Variables were z-scored over each variable’s non-missing cases in the full sample. Robust $df$, partial $R^2$ and $BF_{10}$ are reported for the nominal sample size (220), the sum of the robustness weights (198.0) and the Kish effective sample size (214.0). Intercept $BF_{10}$ is uninterpretable in fully standardized models. Abbreviations—$\beta$, standardized robust regression coefficient; $BF_{10}$, Bayes factor; CI, confidence interval; CT-Phasic, phasic hemodynamic response to certain-and-imminent threat; $df$, residual degrees of freedom (N minus estimated coefficients) rounded to the nearest integer; NA, negative affect; partial $R^2$, squared partial correlation, $t^2 / (t^2 + df)$; *SE*, robust standard error; $t$, Student's $t$; UT-Sustained, sustained hemodynamic response to uncertain-and-distal threat.

**Table S96**

*Cross-Sectional Associations Between Whole-Brain NA Signature Threat Reactivity and Traumatic Intrusions at Baseline*

| Predictor | $\beta$ | *SE* | 95% CI | $t$ | Robust *df* | $p$ | Partial $R^2$ | $BF_{10}$ | Credible ($BF_{10} \geq 3$, nominal $N$) |
| --- | --- | --- | --- | --- | --- | --- | --- | --- | --- |
| *Focal effects* | | | | | | | | | |
| UT-Sustained | −0.03 | 0.06 | [−0.15, 0.09] | −0.49 | 181–217 | .62 | .00 | 0.08 | Does not meet |
| CT-Phasic | 0.06 | 0.06 | [−0.05, 0.16] | 1.01 | 181–217 | .31 | .00–.01 | 0.11–0.12 | Does not meet |
| *Control terms* | | | | | | | | | |
| Intercept | −0.27 | 0.08 | [−0.42, −0.12] | −3.51 | 181–217 | < .001 | .05–.06 | | — |

*Note.* $N = 220$ cross-sectional sample (listwise deletion). Variables were z-scored over each variable’s non-missing cases in the full sample. Robust *df*, partial $R^2$ and $BF_{10}$ are reported for the nominal sample size (220), the sum of the robustness weights (184.5) and the Kish effective sample size (200.9). Intercept $BF_{10}$ is uninterpretable in fully standardized models. Abbreviations—$\beta$, standardized robust regression coefficient; $BF_{10}$, Bayes factor; CI, confidence interval; CT-Phasic, phasic hemodynamic response to certain-and-imminent threat; *df*, residual degrees of freedom (N minus estimated coefficients) rounded to the nearest integer; NA, negative affect; partial $R^2$, squared partial correlation, $t^2 / (t^2 + df)$; *SE*, robust standard error; $t$, Student's $t$; UT-Sustained, sustained hemodynamic response to uncertain-and-distal threat.

#### Table S97

*Prospective Associations Between Threat Reactivity in the Central Nucleus of the Amygdala (Ce) and Lassitude Symptoms at Follow-Up, Moderated by Negative Life Events (NLE)*

| Predictor | $\beta$ | $SE$ | 95% CI | $t$ | Robust $df$ | $p$ | Partial $R^2$ | $BF_{10}$ | Credible ($BF_{10} \geq 3$, nominal $N$) |
|---|---|---|---|---|---|---|---|---|---|
| *Focal effects* | | | | | | | | | |
| UT-Sustained | 0.02 | 0.05 | [−0.08, 0.12] | 0.39 | 186–209 | .70 | .00 | 0.07–0.08 | Does not meet |
| CT-Phasic | −0.02 | 0.07 | [−0.15, 0.11] | −0.32 | 186–209 | .75 | .00 | 0.07–0.08 | Does not meet |
| UT-Sustained × NLE | 0.02 | 0.06 | [−0.09, 0.14] | 0.40 | 186–209 | .69 | .00 | 0.07–0.08 | Does not meet |
| CT-Phasic × NLE | −0.05 | 0.11 | [−0.25, 0.16] | −0.43 | 186–209 | .67 | .00 | 0.07–0.08 | Does not meet |
| *Control terms* | | | | | | | | | |
| NLE | 0.16 | 0.06 | [0.04, 0.29] | 2.55 | 186–209 | .01 | .03 | 1.77–1.87 | Does not meet |
| Lassitude, baseline | 0.67 | 0.06 | [0.55, 0.78] | 11.63 | 186–209 | < .001 | .39–.42 | >1000 | Meets |
| Intercept | −0.04 | 0.06 | [−0.16, 0.07] | −0.73 | 186–209 | .46 | .00 | | — |

*Note.* $N$ = 216 prospective-longitudinal sample (listwise deletion). Variables were z-scored over each variable’s non-missing cases in the full sample. Robust $df$, partial $R^2$ and $BF_{10}$ are reported for the nominal sample size (216), the sum of the robustness weights (193.3) and the Kish effective sample size (210.9). Intercept $BF_{10}$ is uninterpretable in fully standardized models. Abbreviations—$\beta$, standardized robust regression coefficient; $BF_{10}$, Bayes factor; Ce, central nucleus of the amygdala; CI, confidence interval; CT-Phasic, phasic hemodynamic response to certain-and-imminent threat; $df$, residual degrees of freedom (N minus estimated coefficients) rounded to the nearest integer; NLE, negative life events; partial $R^2$, squared partial correlation, $t^2 / (t^2 + df)$; $SE$, robust standard error; $t$, Student's $t$; UT-Sustained, sustained hemodynamic response to uncertain-and-distal threat.

**Table S98**

*Prospective Associations Between Threat Reactivity in the Central Nucleus of the Amygdala (Ce) and Insomnia Symptoms at Follow-Up, Moderated by Negative Life Events (NLE)*

| Predictor | $\beta$ | $SE$ | 95% CI | $t$ | Robust $df$ | $p$ | Partial $R^2$ | $BF_{10}$ | Credible ($BF_{10} \geq 3$, nominal $N$) |
| --- | --- | --- | --- | --- | --- | --- | --- | --- | --- |
| *Focal effects* | | | | | | | | | |
| UT-Sustained | −0.02 | 0.06 | [−0.13, 0.09] | −0.36 | 187–209 | .72 | .00 | 0.07–0.08 | Does not meet |
| CT-Phasic | 0.00 | 0.06 | [−0.12, 0.11] | −0.05 | 187–209 | .96 | .00 | 0.07 | Does not meet |
| UT-Sustained × NLE | 0.08 | 0.08 | [−0.09, 0.24] | 0.90 | 187–209 | .37 | .00 | 0.10–0.11 | Does not meet |
| CT-Phasic × NLE | 0.05 | 0.07 | [−0.09, 0.18] | 0.68 | 187–209 | .49 | .00 | 0.09 | Does not meet |
| *Control terms* | | | | | | | | | |
| NLE | 0.15 | 0.07 | [0.00, 0.29] | 2.00 | 187–209 | .05 | .02 | 0.50–0.53 | Does not meet |
| Insomnia, baseline | 0.48 | 0.05 | [0.39, 0.58] | 9.86 | 187–209 | < .001 | .32–.34 | >1000 | Meets |
| Intercept | −0.09 | 0.06 | [−0.20, 0.02] | −1.59 | 187–209 | .11 | .01 | | — |

*Note.* $N$ = 216 prospective-longitudinal sample (listwise deletion). Variables were z-scored over each variable’s non-missing cases in the full sample. Robust $df$, partial $R^2$ and $BF_{10}$ are reported for the nominal sample size (216), the sum of the robustness weights (194.0) and the Kish effective sample size (209.7). Intercept $BF_{10}$ is uninterpretable in fully standardized models. Abbreviations—$\beta$, standardized robust regression coefficient; $BF_{10}$, Bayes factor; Ce, central nucleus of the amygdala; CI, confidence interval; CT-Phasic, phasic hemodynamic response to certain-and-imminent threat; $df$, residual degrees of freedom (N minus estimated coefficients) rounded to the nearest integer; NLE, negative life events; partial $R^2$, squared partial correlation, $t^2 / (t^2 + df)$; $SE$, robust standard error; $t$, Student's $t$; UT-Sustained, sustained hemodynamic response to uncertain-and-distal threat.

**Table S99**

*Prospective Associations Between Threat Reactivity in the Central Nucleus of the Amygdala (Ce) and Appetite Loss Symptoms at Follow-Up, Moderated by Negative Life Events (NLE)*

| Predictor | $\beta$ | $SE$ | 95% CI | $t$ | Robust $df$ | $p$ | Partial $R^2$ | $BF_{10}$ | Credible ($BF_{10} \geq 3$, nominal $N$) |
| --- | --- | --- | --- | --- | --- | --- | --- | --- | --- |
| *Focal effects* | | | | | | | | | |
| UT-Sustained | −0.06 | 0.05 | [−0.17, 0.05] | −1.09 | 173–209 | .28 | .01 | 0.12–0.14 | Does not meet |
| CT-Phasic | 0.11 | 0.06 | [0.00, 0.22] | 1.94 | 173–209 | .05 | .02 | 0.44–0.49 | Does not meet |
| UT-Sustained × NLE | −0.04 | 0.07 | [−0.17, 0.10] | −0.54 | 173–209 | .59 | .00 | 0.08–0.09 | Does not meet |
| CT-Phasic × NLE | 0.05 | 0.07 | [−0.09, 0.19] | 0.66 | 173–209 | .51 | .00 | 0.08–0.09 | Does not meet |
| *Control terms* | | | | | | | | | |
| NLE | 0.07 | 0.06 | [−0.06, 0.19] | 1.06 | 173–209 | .29 | .01 | 0.12–0.13 | Does not meet |
| Appetite Loss, baseline | 0.47 | 0.10 | [0.28, 0.65] | 4.85 | 173–209 | < .001 | .10–.12 | >1000 | Meets |
| Intercept | −0.17 | 0.10 | [−0.36, 0.02] | −1.78 | 173–209 | .08 | .01–.02 | | — |

*Note.* $N$ = 216 prospective-longitudinal sample (listwise deletion). Variables were z-scored over each variable’s non-missing cases in the full sample. Robust $df$, partial $R^2$ and $BF_{10}$ are reported for the nominal sample size (216), the sum of the robustness weights (179.6) and the Kish effective sample size (198.6). Intercept $BF_{10}$ is uninterpretable in fully standardized models. Abbreviations—$\beta$, standardized robust regression coefficient; $BF_{10}$, Bayes factor; Ce, central nucleus of the amygdala; CI, confidence interval; CT-Phasic, phasic hemodynamic response to certain-and-imminent threat; $df$, residual degrees of freedom (N minus estimated coefficients) rounded to the nearest integer; NLE, negative life events; partial $R^2$, squared partial correlation, $t^2 / (t^2 + df)$; $SE$, robust standard error; $t$, Student's $t$; UT-Sustained, sustained hemodynamic response to uncertain-and-distal threat.

**Table S100**

*Prospective Associations Between Threat Reactivity in the Central Nucleus of the Amygdala (Ce) and Appetite Gain Symptoms at Follow-Up, Moderated by Negative Life Events (NLE)*

| Predictor | $\beta$ | $SE$ | 95% CI | $t$ | Robust $df$ | $p$ | Partial $R^2$ | $BF_{10}$ | Credible ($BF_{10} \geq 3$, nominal $N$) |
|---|---|---|---|---|---|---|---|---|---|
| *Focal effects* | | | | | | | | | |
| UT-Sustained | −0.13 | 0.06 | [−0.25, −0.02] | −2.36 | 186–209 | .02 | .03 | 1.11–1.18 | Does not meet |
| CT-Phasic | 0.11 | 0.05 | [0.00, 0.21] | 1.98 | 186–209 | .05 | .02 | 0.49–0.51 | Does not meet |
| UT-Sustained × NLE | 0.03 | 0.06 | [−0.10, 0.15] | 0.43 | 186–209 | .67 | .00 | 0.07–0.08 | Does not meet |
| CT-Phasic × NLE | 0.06 | 0.07 | [−0.07, 0.20] | 0.88 | 186–209 | .38 | .00 | 0.10–0.11 | Does not meet |
| *Control terms* | | | | | | | | | |
| NLE | 0.14 | 0.06 | [0.02, 0.25] | 2.35 | 186–209 | .02 | .03 | 1.08–1.14 | Does not meet |
| Appetite Gain, baseline | 0.50 | 0.06 | [0.39, 0.62] | 8.30 | 186–209 | < .001 | .25–.27 | >1000 | Meets |
| Intercept | −0.09 | 0.06 | [−0.21, 0.03] | −1.48 | 186–209 | .14 | .01 | | — |

*Note.* $N = 216$ prospective-longitudinal sample (listwise deletion). Variables were z-scored over each variable’s non-missing cases in the full sample. Robust $df$, partial $R^2$ and $BF_{10}$ are reported for the nominal sample size (216), the sum of the robustness weights (192.6) and the Kish effective sample size (208.3). Intercept $BF_{10}$ is uninterpretable in fully standardized models. Abbreviations—$\beta$, standardized robust regression coefficient; $BF_{10}$, Bayes factor; Ce, central nucleus of the amygdala; CI, confidence interval; CT-Phasic, phasic hemodynamic response to certain-and-imminent threat; $df$, residual degrees of freedom (N minus estimated coefficients) rounded to the nearest integer; NLE, negative life events; partial $R^2$, squared partial correlation, $t^2 / (t^2 + df)$; $SE$, robust standard error; $t$, Student's $t$; UT-Sustained, sustained hemodynamic response to uncertain-and-distal threat.

#### Table S101

*Prospective Associations Between Threat Reactivity in the Central Nucleus of the Amygdala (Ce) and Ill Temper Symptoms at Follow-Up, Moderated by Negative Life Events (NLE)*

| Predictor | $\beta$ | *SE* | 95% CI | $t$ | Robust $df$ | $p$ | Partial $R^2$ | $BF_{10}$ | Credible ($BF_{10} \geq 3$, nominal $N$) |
|---|---|---|---|---|---|---|---|---|---|
| *Focal effects* | | | | | | | | | |
| UT-Sustained | −0.04 | 0.06 | [−0.15, 0.07] | −0.72 | 176–209 | .47 | .00 | 0.09–0.10 | Does not meet |
| CT-Phasic | 0.04 | 0.05 | [−0.06, 0.15] | 0.79 | 176–209 | .43 | .00 | 0.09–0.10 | Does not meet |
| UT-Sustained × NLE | 0.04 | 0.07 | [−0.10, 0.18] | 0.56 | 176–209 | .57 | .00 | 0.08–0.09 | Does not meet |
| CT-Phasic × NLE | 0.11 | 0.06 | [−0.02, 0.23] | 1.65 | 176–209 | .10 | .01–.02 | 0.27–0.29 | Does not meet |
| *Control terms* | | | | | | | | | |
| NLE | 0.16 | 0.06 | [0.03, 0.28] | 2.53 | 176–209 | .01 | .03–.04 | 1.65–1.80 | Does not meet |
| Ill Temper, baseline | 0.30 | 0.08 | [0.14, 0.47] | 3.57 | 176–209 | < .001 | .06–.07 | 39.88–43.37 | Meets |
| Intercept | −0.22 | 0.06 | [−0.35, −0.10] | −3.45 | 176–209 | < .001 | .05–.06 | | — |

*Note.* $N = 216$ prospective-longitudinal sample (listwise deletion). Variables were z-scored over each variable’s non-missing cases in the full sample. Robust $df$, partial $R^2$ and $BF_{10}$ are reported for the nominal sample size (216), the sum of the robustness weights (182.7) and the Kish effective sample size (197.3). Intercept $BF_{10}$ is uninterpretable in fully standardized models. Abbreviations—$\beta$, standardized robust regression coefficient; $BF_{10}$, Bayes factor; Ce, central nucleus of the amygdala; CI, confidence interval; CT-Phasic, phasic hemodynamic response to certain-and-imminent threat; $df$, residual degrees of freedom (N minus estimated coefficients) rounded to the nearest integer; NLE, negative life events; partial $R^2$, squared partial correlation, $t^2 / (t^2 + df)$; *SE*, robust standard error; $t$, Student's $t$; UT-Sustained, sustained hemodynamic response to uncertain-and-distal threat.

**Table S102**

*Prospective Associations Between Threat Reactivity in the Central Nucleus of the Amygdala (Ce) and Social Anxiety Symptoms at Follow-Up, Moderated by Negative Life Events (NLE)*

| Predictor | $\beta$ | $SE$ | 95% CI | $t$ | Robust $df$ | $p$ | Partial $R^2$ | $BF_{10}$ | Credible ($BF_{10} \geq 3$, nominal $N$) |
|---|---|---|---|---|---|---|---|---|---|
| *Focal effects* | | | | | | | | | |
| UT-Sustained | 0.02 | 0.04 | [−0.07, 0.10] | 0.39 | 184–209 | .70 | .00 | 0.07–0.08 | Does not meet |
| CT-Phasic | 0.02 | 0.05 | [−0.08, 0.11] | 0.32 | 184–209 | .75 | .00 | 0.07–0.08 | Does not meet |
| UT-Sustained × NLE | 0.07 | 0.05 | [−0.03, 0.16] | 1.31 | 184–209 | .19 | .01 | 0.16–0.17 | Does not meet |
| CT-Phasic × NLE | 0.01 | 0.06 | [−0.10, 0.13] | 0.22 | 184–209 | .83 | .00 | 0.07 | Does not meet |
| *Control terms* | | | | | | | | | |
| NLE | 0.13 | 0.05 | [0.02, 0.23] | 2.42 | 184–209 | .02 | .03 | 1.27–1.35 | Does not meet |
| Social Anxiety, baseline | 0.64 | 0.07 | [0.50, 0.78] | 8.78 | 184–209 | < .001 | .27–.29 | >1000 | Meets |
| Intercept | −0.10 | 0.05 | [−0.20, 0.01] | −1.76 | 184–209 | .08 | .01–.02 | | — |

*Note.* $N$ = 216 prospective-longitudinal sample (listwise deletion). Variables were z-scored over each variable’s non-missing cases in the full sample. Robust $df$, partial $R^2$ and $BF_{10}$ are reported for the nominal sample size (216), the sum of the robustness weights (191.4) and the Kish effective sample size (206.8). Intercept $BF_{10}$ is uninterpretable in fully standardized models. Abbreviations—$\beta$, standardized robust regression coefficient; $BF_{10}$, Bayes factor; Ce, central nucleus of the amygdala; CI, confidence interval; CT-Phasic, phasic hemodynamic response to certain-and-imminent threat; $df$, residual degrees of freedom (N minus estimated coefficients) rounded to the nearest integer; NLE, negative life events; partial $R^2$, squared partial correlation, $t^2 / (t^2 + df)$; $SE$, robust standard error; $t$, Student's $t$; UT-Sustained, sustained hemodynamic response to uncertain-and-distal threat.

**Table S103**

*Prospective Associations Between Threat Reactivity in the Central Nucleus of the Amygdala (Ce) and Traumatic Intrusions at Follow-Up, Moderated by Negative Life Events (NLE)*

| Predictor | $\beta$ | $SE$ | 95% CI | $t$ | Robust $df$ | $p$ | Partial $R^2$ | $BF_{10}$ | Credible ($BF_{10} \geq 3$, nominal $N$) |
|---|---|---|---|---|---|---|---|---|---|
| *Focal effects* | | | | | | | | | |
| UT-Sustained | 0.00 | 0.04 | [−0.09, 0.09] | 0.01 | 173–209 | .99 | .00 | 0.07 | Does not meet |
| CT-Phasic | 0.05 | 0.05 | [−0.04, 0.14] | 1.18 | 173–209 | .24 | .01 | 0.14–0.15 | Does not meet |
| UT-Sustained × NLE | 0.03 | 0.05 | [−0.07, 0.12] | 0.61 | 173–209 | .54 | .00 | 0.08–0.09 | Does not meet |
| CT-Phasic × NLE | 0.06 | 0.05 | [−0.05, 0.17] | 1.10 | 173–209 | .27 | .01 | 0.12–0.14 | Does not meet |
| *Control terms* | | | | | | | | | |
| NLE | 0.18 | 0.06 | [0.07, 0.30] | 3.14 | 173–209 | .002 | .04–.05 | 9.32–10.21 | Meets |
| Traumatic Intrusions, baseline | 0.28 | 0.06 | [0.16, 0.41] | 4.38 | 173–209 | < .001 | .08–.10 | >1000 | Meets |
| Intercept | −0.23 | 0.06 | [−0.35, −0.12] | −3.85 | 173–209 | < .001 | .07–.08 | | — |

*Note.* $N$ = 216 prospective-longitudinal sample (listwise deletion). Variables were z-scored over each variable’s non-missing cases in the full sample. Robust $df$, partial $R^2$ and $BF_{10}$ are reported for the nominal sample size (216), the sum of the robustness weights (180.0) and the Kish effective sample size (196.7). Intercept $BF_{10}$ is uninterpretable in fully standardized models. Abbreviations—$\beta$, standardized robust regression coefficient; $BF_{10}$, Bayes factor; Ce, central nucleus of the amygdala; CI, confidence interval; CT-Phasic, phasic hemodynamic response to certain-and-imminent threat; $df$, residual degrees of freedom (N minus estimated coefficients) rounded to the nearest integer; NLE, negative life events; partial $R^2$, squared partial correlation, $t^2 / (t^2 + df)$; $SE$, robust standard error; $t$, Student's $t$; UT-Sustained, sustained hemodynamic response to uncertain-and-distal threat.

**Table S104**

*Prospective Associations Between Threat Reactivity in the Bed Nucleus of the Stria Terminalis (BST) and Lassitude Symptoms at Follow-Up, Moderated by Negative Life Events (NLE)*

| Predictor | $\beta$ | $SE$ | 95% CI | $t$ | Robust $df$ | $p$ | Partial $R^2$ | $BF_{10}$ | Credible ($BF_{10} \geq 3$, nominal $N$) |
|---|---|---|---|---|---|---|---|---|---|
| *Focal effects* | | | | | | | | | |
| UT-Sustained | 0.01 | 0.05 | [−0.09, 0.11] | 0.14 | 187–209 | .89 | .00 | 0.07 | Does not meet |
| CT-Phasic | 0.01 | 0.05 | [−0.10, 0.11] | 0.15 | 187–209 | .88 | .00 | 0.07 | Does not meet |
| UT-Sustained × NLE | −0.08 | 0.07 | [−0.21, 0.05] | −1.19 | 187–209 | .24 | .01 | 0.14–0.15 | Does not meet |
| CT-Phasic × NLE | 0.07 | 0.05 | [−0.03, 0.17] | 1.31 | 187–209 | .19 | .01 | 0.16–0.17 | Does not meet |
| *Control terms* | | | | | | | | | |
| NLE | 0.16 | 0.06 | [0.03, 0.29] | 2.50 | 187–209 | .01 | .03 | 1.53–1.62 | Does not meet |
| Lassitude, baseline | 0.67 | 0.06 | [0.55, 0.78] | 11.44 | 187–209 | < .001 | .39–.41 | >1000 | Meets |
| Intercept | −0.04 | 0.06 | [−0.16, 0.07] | −0.72 | 187–209 | .47 | .00 | | — |

*Note.* $N = 216$ prospective-longitudinal sample (listwise deletion). Variables were z-scored over each variable’s non-missing cases in the full sample. Robust $df$, partial $R^2$ and $BF_{10}$ are reported for the nominal sample size (216), the sum of the robustness weights (193.8) and the Kish effective sample size (210.9). Intercept $BF_{10}$ is uninterpretable in fully standardized models. Abbreviations—$\beta$, standardized robust regression coefficient; $BF_{10}$, Bayes factor; BST, bed nucleus of the stria terminalis; CI, confidence interval; CT-Phasic, phasic hemodynamic response to certain-and-imminent threat; $df$, residual degrees of freedom (N minus estimated coefficients) rounded to the nearest integer; NLE, negative life events; partial $R^2$, squared partial correlation, $t^2 / (t^2 + df)$; $SE$, robust standard error; $t$, Student's $t$; UT-Sustained, sustained hemodynamic response to uncertain-and-distal threat.

**Table S105**

*Prospective Associations Between Threat Reactivity in the Bed Nucleus of the Stria Terminalis (BST) and Insomnia Symptoms at Follow-Up, Moderated by Negative Life Events (NLE)*

| Predictor | $\beta$ | *SE* | 95% CI | $t$ | Robust $df$ | $p$ | Partial $R^2$ | $BF_{10}$ | Credible ($BF_{10} \geq 3$, nominal $N$) |
|---|---|---|---|---|---|---|---|---|---|
| *Focal effects* | | | | | | | | | |
| UT-Sustained | 0.06 | 0.05 | [−0.04, 0.17] | 1.18 | 187–209 | .24 | .01 | 0.14 | Does not meet |
| CT-Phasic | −0.04 | 0.06 | [−0.16, 0.07] | −0.76 | 187–209 | .45 | .00 | 0.09–0.10 | Does not meet |
| UT-Sustained × NLE | 0.02 | 0.08 | [−0.13, 0.18] | 0.32 | 187–209 | .75 | .00 | 0.07–0.08 | Does not meet |
| CT-Phasic × NLE | 0.06 | 0.07 | [−0.07, 0.19] | 0.91 | 187–209 | .37 | .00 | 0.10–0.11 | Does not meet |
| *Control terms* | | | | | | | | | |
| NLE | 0.14 | 0.07 | [0.00, 0.27] | 2.02 | 187–209 | .05 | .02 | 0.52–0.55 | Does not meet |
| Insomnia, baseline | 0.48 | 0.05 | [0.37, 0.58] | 8.93 | 187–209 | < .001 | .28–.30 | >1000 | Meets |
| Intercept | −0.09 | 0.06 | [−0.20, 0.02] | −1.52 | 187–209 | .13 | .01 | | — |

*Note.* $N = 216$ prospective-longitudinal sample (listwise deletion). Variables were z-scored over each variable’s non-missing cases in the full sample. Robust $df$, partial $R^2$ and $BF_{10}$ are reported for the nominal sample size (216), the sum of the robustness weights (193.8) and the Kish effective sample size (209.2). Intercept $BF_{10}$ is uninterpretable in fully standardized models. Abbreviations—$\beta$, standardized robust regression coefficient; $BF_{10}$, Bayes factor; BST, bed nucleus of the stria terminalis; CI, confidence interval; CT-Phasic, phasic hemodynamic response to certain-and-imminent threat; $df$, residual degrees of freedom (N minus estimated coefficients) rounded to the nearest integer; NLE, negative life events; partial $R^2$, squared partial correlation, $t^2 / (t^2 + df)$; *SE*, robust standard error; $t$, Student's $t$; UT-Sustained, sustained hemodynamic response to uncertain-and-distal threat.

**Table S106**

*Prospective Associations Between Threat Reactivity in the Bed Nucleus of the Stria Terminalis (BST) and Appetite Loss Symptoms at Follow-Up, Moderated by Negative Life Events (NLE)*

| Predictor | $\beta$ | $SE$ | 95% CI | $t$ | Robust $df$ | $p$ | Partial $R^2$ | $BF_{10}$ | Credible ($BF_{10} \geq 3$, nominal $N$) |
|---|---|---|---|---|---|---|---|---|---|
| *Focal effects* | | | | | | | | | |
| UT-Sustained | 0.03 | 0.05 | [−0.06, 0.12] | 0.63 | 172–209 | .53 | .00 | 0.08–0.09 | Does not meet |
| CT-Phasic | 0.05 | 0.06 | [−0.08, 0.17] | 0.72 | 172–209 | .47 | .00 | 0.09–0.10 | Does not meet |
| UT-Sustained × NLE | 0.06 | 0.05 | [−0.03, 0.15] | 1.41 | 172–209 | .16 | .01 | 0.18–0.20 | Does not meet |
| CT-Phasic × NLE | −0.02 | 0.07 | [−0.17, 0.13] | −0.28 | 172–209 | .78 | .00 | 0.07–0.08 | Does not meet |
| *Control terms* | | | | | | | | | |
| NLE | 0.06 | 0.06 | [−0.06, 0.18] | 0.96 | 172–209 | .34 | .00–.01 | 0.11–0.12 | Does not meet |
| Appetite Loss, baseline | 0.46 | 0.08 | [0.30, 0.63] | 5.58 | 172–209 | < .001 | .13–.15 | >1000 | Meets |
| Intercept | −0.18 | 0.09 | [−0.36, 0.00] | −1.98 | 172–209 | .05 | .02 | | — |

*Note.* $N$ = 216 prospective-longitudinal sample (listwise deletion). Variables were z-scored over each variable’s non-missing cases in the full sample. Robust $df$, partial $R^2$ and $BF_{10}$ are reported for the nominal sample size (216), the sum of the robustness weights (179.4) and the Kish effective sample size (198.2). Intercept $BF_{10}$ is uninterpretable in fully standardized models. Abbreviations—$\beta$, standardized robust regression coefficient; $BF_{10}$, Bayes factor; BST, bed nucleus of the stria terminalis; CI, confidence interval; CT-Phasic, phasic hemodynamic response to certain-and-imminent threat; $df$, residual degrees of freedom (N minus estimated coefficients) rounded to the nearest integer; NLE, negative life events; partial $R^2$, squared partial correlation, $t^2 / (t^2 + df)$; $SE$, robust standard error; $t$, Student's $t$; UT-Sustained, sustained hemodynamic response to uncertain-and-distal threat.

**Table S107**

*Prospective Associations Between Threat Reactivity in the Bed Nucleus of the Stria Terminalis (BST) and Appetite Gain Symptoms at Follow-Up, Moderated by Negative Life Events (NLE)*

| Predictor | $\beta$ | $SE$ | 95% CI | $t$ | Robust $df$ | $p$ | Partial $R^2$ | $BF_{10}$ | Credible ($BF_{10} \geq 3$, nominal $N$) |
|---|---|---|---|---|---|---|---|---|---|
| *Focal effects* | | | | | | | | | |
| UT-Sustained | −0.12 | 0.05 | [−0.23, −0.02] | −2.33 | 186–209 | .02 | .03 | 1.02–1.08 | Does not meet |
| CT-Phasic | 0.07 | 0.06 | [−0.04, 0.18] | 1.19 | 186–209 | .23 | .01 | 0.14–0.15 | Does not meet |
| UT-Sustained × NLE | −0.04 | 0.05 | [−0.15, 0.06] | −0.81 | 186–209 | .42 | .00 | 0.09–0.10 | Does not meet |
| CT-Phasic × NLE | 0.05 | 0.05 | [−0.05, 0.15] | 0.98 | 186–209 | .33 | .00–.01 | 0.11–0.12 | Does not meet |
| *Control terms* | | | | | | | | | |
| NLE | 0.09 | 0.06 | [−0.03, 0.22] | 1.47 | 186–209 | .14 | .01 | 0.20–0.21 | Does not meet |
| Appetite Gain, baseline | 0.52 | 0.06 | [0.41, 0.63] | 9.11 | 186–209 | < .001 | .28–.31 | >1000 | Meets |
| Intercept | −0.08 | 0.06 | [−0.20, 0.03] | −1.38 | 186–209 | .17 | .01 | | — |

*Note.* $N$ = 216 prospective-longitudinal sample (listwise deletion). Variables were z-scored over each variable’s non-missing cases in the full sample. Robust $df$, partial $R^2$ and $BF_{10}$ are reported for the nominal sample size (216), the sum of the robustness weights (193.4) and the Kish effective sample size (208.9). Intercept $BF_{10}$ is uninterpretable in fully standardized models. Abbreviations—$\beta$, standardized robust regression coefficient; $BF_{10}$, Bayes factor; BST, bed nucleus of the stria terminalis; CI, confidence interval; CT-Phasic, phasic hemodynamic response to certain-and-imminent threat; $df$, residual degrees of freedom (N minus estimated coefficients) rounded to the nearest integer; NLE, negative life events; partial $R^2$, squared partial correlation, $t^2 / (t^2 + df)$; $SE$, robust standard error; $t$, Student's $t$; UT-Sustained, sustained hemodynamic response to uncertain-and-distal threat.

**Table S108**

*Prospective Associations Between Threat Reactivity in the Bed Nucleus of the Stria Terminalis (BST) and Ill Temper Symptoms at Follow-Up, Moderated by Negative Life Events (NLE)*

| Predictor | $\beta$ | $SE$ | 95% CI | $t$ | Robust $df$ | $p$ | Partial $R^2$ | $BF_{10}$ | Credible ($BF_{10} \geq 3$, nominal $N$) |
|---|---|---|---|---|---|---|---|---|---|
| *Focal effects* | | | | | | | | | |
| UT-Sustained | −0.01 | 0.05 | [−0.11, 0.10] | −0.14 | 177–209 | .89 | .00 | 0.07 | Does not meet |
| CT-Phasic | 0.03 | 0.06 | [−0.09, 0.15] | 0.53 | 177–209 | .60 | .00 | 0.08 | Does not meet |
| UT-Sustained × NLE | 0.04 | 0.06 | [−0.08, 0.15] | 0.64 | 177–209 | .52 | .00 | 0.08–0.09 | Does not meet |
| CT-Phasic × NLE | 0.12 | 0.09 | [−0.05, 0.29] | 1.38 | 177–209 | .17 | .01 | 0.18–0.19 | Does not meet |
| *Control terms* | | | | | | | | | |
| NLE | 0.15 | 0.10 | [−0.03, 0.34] | 1.60 | 177–209 | .11 | .01 | 0.25–0.27 | Does not meet |
| Ill Temper, baseline | 0.33 | 0.09 | [0.15, 0.50] | 3.70 | 177–209 | $< .001$ | .06–.07 | 62.75–67.99 | Meets |
| Intercept | −0.21 | 0.07 | [−0.35, −0.07] | −2.87 | 177–209 | .005 | .04 | | — |

*Note.* $N = 216$ prospective-longitudinal sample (listwise deletion). Variables were z-scored over each variable’s non-missing cases in the full sample. Robust $df$, partial $R^2$ and $BF_{10}$ are reported for the nominal sample size (216), the sum of the robustness weights (184.0) and the Kish effective sample size (198.8). Intercept $BF_{10}$ is uninterpretable in fully standardized models. Abbreviations—$\beta$, standardized robust regression coefficient; $BF_{10}$, Bayes factor; BST, bed nucleus of the stria terminalis; CI, confidence interval; CT-Phasic, phasic hemodynamic response to certain-and-imminent threat; $df$, residual degrees of freedom (N minus estimated coefficients) rounded to the nearest integer; NLE, negative life events; partial $R^2$, squared partial correlation, $t^2 / (t^2 + df)$; $SE$, robust standard error; $t$, Student's $t$; UT-Sustained, sustained hemodynamic response to uncertain-and-distal threat.

#### Table S109

*Prospective Associations Between Threat Reactivity in the Bed Nucleus of the Stria Terminalis (BST) and Social Anxiety Symptoms at Follow-Up, Moderated by Negative Life Events (NLE)*

| Predictor | $\beta$ | *SE* | 95% CI | $t$ | Robust *df* | $p$ | Partial $R^2$ | $BF_{10}$ | Credible ($BF_{10} \geq 3$, nominal $N$) |
|---|---|---|---|---|---|---|---|---|---|
| *Focal effects* | | | | | | | | | |
| UT-Sustained | 0.00 | 0.05 | [−0.10, 0.10] | 0.01 | 184–209 | .99 | .00 | 0.07 | Does not meet |
| CT-Phasic | 0.02 | 0.05 | [−0.07, 0.12] | 0.47 | 184–209 | .64 | .00 | 0.08 | Does not meet |
| UT-Sustained × NLE | 0.10 | 0.05 | [0.00, 0.19] | 1.92 | 184–209 | .06 | .02 | 0.43–0.46 | Does not meet |
| CT-Phasic × NLE | −0.01 | 0.04 | [−0.08, 0.06] | −0.26 | 184–209 | .80 | .00 | 0.07 | Does not meet |
| *Control terms* | | | | | | | | | |
| NLE | 0.13 | 0.05 | [0.03, 0.22] | 2.57 | 184–209 | .01 | .03 | 1.84–1.96 | Does not meet |
| Social Anxiety, baseline | 0.64 | 0.07 | [0.51, 0.77] | 9.39 | 184–209 | < .001 | .30–.32 | >1000 | Meets |
| Intercept | −0.08 | 0.05 | [−0.19, 0.02] | −1.58 | 184–209 | .12 | .01 | | — |

*Note.* $N = 216$ prospective-longitudinal sample (listwise deletion). Variables were z-scored over each variable’s non-missing cases in the full sample. Robust *df*, partial $R^2$ and $BF_{10}$ are reported for the nominal sample size (216), the sum of the robustness weights (191.4) and the Kish effective sample size (206.9). Intercept $BF_{10}$ is uninterpretable in fully standardized models. Abbreviations—$\beta$, standardized robust regression coefficient; $BF_{10}$, Bayes factor; BST, bed nucleus of the stria terminalis; CI, confidence interval; CT-Phasic, phasic hemodynamic response to certain-and-imminent threat; *df*, residual degrees of freedom (N minus estimated coefficients) rounded to the nearest integer; NLE, negative life events; partial $R^2$, squared partial correlation, $t^2 / (t^2 + df)$; *SE*, robust standard error; $t$, Student's $t$; UT-Sustained, sustained hemodynamic response to uncertain-and-distal threat.

**Table S110**

*Prospective Associations Between Threat Reactivity in the Bed Nucleus of the Stria Terminalis (BST) and Traumatic Intrusions at Follow-Up, Moderated by Negative Life Events (NLE)*

| Predictor | $\beta$ | $SE$ | 95% CI | $t$ | Robust $df$ | $p$ | Partial $R^2$ | $BF_{10}$ | Credible ($BF_{10} \geq 3$, nominal $N$) |
|---|---|---|---|---|---|---|---|---|---|
| *Focal effects* | | | | | | | | | |
| UT-Sustained | −0.02 | 0.04 | [−0.10, 0.05] | −0.59 | 174–209 | .56 | .00 | 0.08–0.09 | Does not meet |
| CT-Phasic | 0.02 | 0.04 | [−0.06, 0.10] | 0.52 | 174–209 | .60 | .00 | 0.08–0.09 | Does not meet |
| UT-Sustained × NLE | −0.07 | 0.04 | [−0.15, 0.01] | −1.76 | 174–209 | .08 | .01–.02 | 0.32–0.35 | Does not meet |
| CT-Phasic × NLE | −0.04 | 0.04 | [−0.11, 0.03] | −1.05 | 174–209 | .30 | .01 | 0.12–0.13 | Does not meet |
| *Control terms* | | | | | | | | | |
| NLE | 0.16 | 0.05 | [0.05, 0.27] | 2.95 | 174–209 | .004 | .04–.05 | 5.29–5.78 | Meets |
| Traumatic Intrusions, baseline | 0.29 | 0.06 | [0.17, 0.41] | 4.86 | 174–209 | < .001 | .10–.12 | >1000 | Meets |
| Intercept | −0.23 | 0.06 | [−0.35, −0.11] | −3.75 | 174–209 | < .001 | .06–.07 | | — |

*Note.* $N$ = 216 prospective-longitudinal sample (listwise deletion). Variables were z-scored over each variable’s non-missing cases in the full sample. Robust $df$, partial $R^2$ and $BF_{10}$ are reported for the nominal sample size (216), the sum of the robustness weights (180.6) and the Kish effective sample size (196.7). Intercept $BF_{10}$ is uninterpretable in fully standardized models. Abbreviations—$\beta$, standardized robust regression coefficient; $BF_{10}$, Bayes factor; BST, bed nucleus of the stria terminalis; CI, confidence interval; CT-Phasic, phasic hemodynamic response to certain-and-imminent threat; $df$, residual degrees of freedom (N minus estimated coefficients) rounded to the nearest integer; NLE, negative life events; partial $R^2$, squared partial correlation, $t^2 / (t^2 + df)$; $SE$, robust standard error; $t$, Student's $t$; UT-Sustained, sustained hemodynamic response to uncertain-and-distal threat.

#### Table S111

*Prospective Associations Between Threat Reactivity in the Periaqueductal Gray (PAG) and Lassitude Symptoms at Follow-Up, Moderated by Negative Life Events (NLE)*

| Predictor | $\beta$ | $SE$ | 95% CI | $t$ | Robust $df$ | $p$ | Partial $R^2$ | $BF_{10}$ | Credible ($BF_{10} \geq 3$, nominal $N$) |
| --- | --- | --- | --- | --- | --- | --- | --- | --- | --- |
| *Focal effects* | | | | | | | | | |
| UT-Sustained | −0.06 | 0.06 | [−0.17, 0.05] | −1.03 | 187–209 | .30 | .01 | 0.12 | Does not meet |
| CT-Phasic | 0.03 | 0.06 | [−0.08, 0.14] | 0.49 | 187–209 | .62 | .00 | 0.08 | Does not meet |
| UT-Sustained × NLE | −0.06 | 0.07 | [−0.19, 0.08] | −0.83 | 187–209 | .41 | .00 | 0.10 | Does not meet |
| CT-Phasic × NLE | 0.05 | 0.06 | [−0.07, 0.18] | 0.87 | 187–209 | .38 | .00 | 0.10–0.11 | Does not meet |
| *Control terms* | | | | | | | | | |
| NLE | 0.18 | 0.08 | [0.03, 0.34] | 2.33 | 187–209 | .02 | .03 | 1.02–1.08 | Does not meet |
| Lassitude, baseline | 0.68 | 0.06 | [0.56, 0.79] | 11.45 | 187–209 | < .001 | .39–.41 | >1000 | Meets |
| Intercept | −0.03 | 0.06 | [−0.15, 0.08] | −0.57 | 187–209 | .57 | .00 | | — |

*Note.* $N = 216$ prospective-longitudinal sample (listwise deletion). Variables were z-scored over each variable’s non-missing cases in the full sample. Robust $df$, partial $R^2$ and $BF_{10}$ are reported for the nominal sample size (216), the sum of the robustness weights (193.7) and the Kish effective sample size (211.0). Intercept $BF_{10}$ is uninterpretable in fully standardized models. Abbreviations—$\beta$, standardized robust regression coefficient; $BF_{10}$, Bayes factor; CI, confidence interval; CT-Phasic, phasic hemodynamic response to certain-and-imminent threat; $df$, residual degrees of freedom (N minus estimated coefficients) rounded to the nearest integer; NLE, negative life events; PAG, periaqueductal gray; partial $R^2$, squared partial correlation, $t^2 / (t^2 + df)$; $SE$, robust standard error; $t$, Student's $t$; UT-Sustained, sustained hemodynamic response to uncertain-and-distal threat.

**Table S112**

*Prospective Associations Between Threat Reactivity in the Periaqueductal Gray (PAG) and Insomnia Symptoms at Follow-Up, Moderated by Negative Life Events (NLE)*

| Predictor | $\beta$ | $SE$ | 95% CI | $t$ | Robust $df$ | $p$ | Partial $R^2$ | $BF_{10}$ | Credible ($BF_{10} \geq 3$, nominal $N$) |
|---|---|---|---|---|---|---|---|---|---|
| *Focal effects* | | | | | | | | | |
| UT-Sustained | 0.04 | 0.05 | [−0.05, 0.13] | 0.82 | 187–209 | .41 | .00 | 0.10 | Does not meet |
| CT-Phasic | −0.02 | 0.06 | [−0.13, 0.09] | −0.36 | 187–209 | .72 | .00 | 0.07–0.08 | Does not meet |
| UT-Sustained × NLE | 0.04 | 0.05 | [−0.06, 0.14] | 0.75 | 187–209 | .46 | .00 | 0.09 | Does not meet |
| CT-Phasic × NLE | 0.03 | 0.06 | [−0.10, 0.15] | 0.42 | 187–209 | .67 | .00 | 0.07–0.08 | Does not meet |
| *Control terms* | | | | | | | | | |
| NLE | 0.12 | 0.07 | [−0.02, 0.26] | 1.64 | 187–209 | .10 | .01 | 0.26–0.27 | Does not meet |
| Insomnia, baseline | 0.48 | 0.05 | [0.38, 0.58] | 9.67 | 187–209 | < .001 | .31–.33 | >1000 | Meets |
| Intercept | −0.09 | 0.06 | [−0.20, 0.02] | −1.61 | 187–209 | .11 | .01 | | — |

*Note.* $N = 216$ prospective-longitudinal sample (listwise deletion). Variables were z-scored over each variable’s non-missing cases in the full sample. Robust $df$, partial $R^2$ and $BF_{10}$ are reported for the nominal sample size (216), the sum of the robustness weights (193.8) and the Kish effective sample size (209.2). Intercept $BF_{10}$ is uninterpretable in fully standardized models. Abbreviations—$\beta$, standardized robust regression coefficient; $BF_{10}$, Bayes factor; CI, confidence interval; CT-Phasic, phasic hemodynamic response to certain-and-imminent threat; $df$, residual degrees of freedom (N minus estimated coefficients) rounded to the nearest integer; NLE, negative life events; PAG, periaqueductal gray; partial $R^2$, squared partial correlation, $t^2 / (t^2 + df)$; $SE$, robust standard error; $t$, Student's $t$; UT-Sustained, sustained hemodynamic response to uncertain-and-distal threat.

**Table S113**

*Prospective Associations Between Threat Reactivity in the Periaqueductal Gray (PAG) and Appetite Loss Symptoms at Follow-Up, Moderated by Negative Life Events (NLE)*

| Predictor | $\beta$ | $SE$ | 95% CI | $t$ | Robust $df$ | $p$ | Partial $R^2$ | $BF_{10}$ | Credible ($BF_{10} \geq 3$, nominal $N$) |
|---|---|---|---|---|---|---|---|---|---|
| *Focal effects* | | | | | | | | | |
| UT-Sustained | 0.06 | 0.06 | [−0.05, 0.17] | 0.99 | 173–209 | .32 | .00–.01 | 0.11–0.12 | Does not meet |
| CT-Phasic | −0.04 | 0.07 | [−0.18, 0.09] | −0.61 | 173–209 | .55 | .00 | 0.08–0.09 | Does not meet |
| UT-Sustained × NLE | 0.08 | 0.06 | [−0.04, 0.20] | 1.29 | 173–209 | .20 | .01 | 0.16–0.17 | Does not meet |
| CT-Phasic × NLE | −0.10 | 0.06 | [−0.21, 0.02] | −1.70 | 173–209 | .09 | .01–.02 | 0.29–0.32 | Does not meet |
| *Control terms* | | | | | | | | | |
| NLE | 0.04 | 0.07 | [−0.09, 0.18] | 0.63 | 173–209 | .53 | .00 | 0.08–0.09 | Does not meet |
| Appetite Loss, baseline | 0.44 | 0.08 | [0.28, 0.60] | 5.27 | 173–209 | < .001 | .12–.14 | >1000 | Meets |
| Intercept | −0.20 | 0.09 | [−0.38, −0.02] | −2.16 | 173–209 | .03 | .02–.03 | | — |

*Note.* $N$ = 216 prospective-longitudinal sample (listwise deletion). Variables were z-scored over each variable’s non-missing cases in the full sample. Robust $df$, partial $R^2$ and $BF_{10}$ are reported for the nominal sample size (216), the sum of the robustness weights (179.8) and the Kish effective sample size (198.6). Intercept $BF_{10}$ is uninterpretable in fully standardized models. Abbreviations—$\beta$, standardized robust regression coefficient; $BF_{10}$, Bayes factor; CI, confidence interval; CT-Phasic, phasic hemodynamic response to certain-and-imminent threat; $df$, residual degrees of freedom (N minus estimated coefficients) rounded to the nearest integer; NLE, negative life events; PAG, periaqueductal gray; partial $R^2$, squared partial correlation, $t^2 / (t^2 + df)$; $SE$, robust standard error; $t$, Student's $t$; UT-Sustained, sustained hemodynamic response to uncertain-and-distal threat.

**Table S114**

*Prospective Associations Between Threat Reactivity in the Periaqueductal Gray (PAG) and Appetite Gain Symptoms at Follow-Up, Moderated by Negative Life Events (NLE)*

| Predictor | $\beta$ | $SE$ | 95% CI | $t$ | Robust $df$ | $p$ | Partial $R^2$ | $BF_{10}$ | Credible ($BF_{10} \geq 3$, nominal $N$) |
|---|---|---|---|---|---|---|---|---|---|
| *Focal effects* | | | | | | | | | |
| UT-Sustained | −0.04 | 0.07 | [−0.18, 0.10] | −0.59 | 186–209 | .56 | .00 | 0.08–0.09 | Does not meet |
| CT-Phasic | −0.01 | 0.06 | [−0.12, 0.10] | −0.24 | 186–209 | .81 | .00 | 0.07 | Does not meet |
| UT-Sustained × NLE | −0.11 | 0.06 | [−0.22, 0.01] | −1.84 | 186–209 | .07 | .02 | 0.37–0.39 | Does not meet |
| CT-Phasic × NLE | −0.10 | 0.07 | [−0.25, 0.04] | −1.40 | 186–209 | .16 | .01 | 0.18–0.19 | Does not meet |
| *Control terms* | | | | | | | | | |
| NLE | 0.06 | 0.05 | [−0.04, 0.16] | 1.16 | 186–209 | .25 | .01 | 0.13–0.14 | Does not meet |
| Appetite Gain, baseline | 0.51 | 0.06 | [0.40, 0.62] | 8.93 | 186–209 | < .001 | .28–.30 | >1000 | Meets |
| Intercept | −0.10 | 0.06 | [−0.22, 0.03] | −1.55 | 186–209 | .12 | .01 | | — |

*Note.* $N$ = 216 prospective-longitudinal sample (listwise deletion). Variables were z-scored over each variable’s non-missing cases in the full sample. Robust $df$, partial $R^2$ and $BF_{10}$ are reported for the nominal sample size (216), the sum of the robustness weights (193.3) and the Kish effective sample size (208.5). Intercept $BF_{10}$ is uninterpretable in fully standardized models. Abbreviations—$\beta$, standardized robust regression coefficient; $BF_{10}$, Bayes factor; CI, confidence interval; CT-Phasic, phasic hemodynamic response to certain-and-imminent threat; $df$, residual degrees of freedom (N minus estimated coefficients) rounded to the nearest integer; NLE, negative life events; PAG, periaqueductal gray; partial $R^2$, squared partial correlation, $t^2 / (t^2 + df)$; $SE$, robust standard error; $t$, Student's $t$; UT-Sustained, sustained hemodynamic response to uncertain-and-distal threat.

**Table S115**

*Prospective Associations Between Threat Reactivity in the Periaqueductal Gray (PAG) and Ill Temper Symptoms at Follow-Up, Moderated by Negative Life Events (NLE)*

| Predictor | $\beta$ | $SE$ | 95% CI | $t$ | Robust $df$ | $p$ | Partial $R^2$ | $BF_{10}$ | Credible ($BF_{10} \geq 3$, nominal $N$) |
|---|---|---|---|---|---|---|---|---|---|
| *Focal effects* | | | | | | | | | |
| UT-Sustained | 0.05 | 0.05 | [−0.06, 0.15] | 0.90 | 174–209 | .37 | .00 | 0.10–0.11 | Does not meet |
| CT-Phasic | −0.04 | 0.04 | [−0.11, 0.03] | −1.03 | 174–209 | .31 | .01 | 0.12–0.13 | Does not meet |
| UT-Sustained × NLE | 0.04 | 0.05 | [−0.06, 0.15] | 0.84 | 174–209 | .40 | .00 | 0.10–0.11 | Does not meet |
| CT-Phasic × NLE | −0.07 | 0.05 | [−0.17, 0.03] | −1.41 | 174–209 | .16 | .01 | 0.19–0.20 | Does not meet |
| *Control terms* | | | | | | | | | |
| NLE | 0.11 | 0.06 | [−0.01, 0.23] | 1.79 | 174–209 | .07 | .02 | 0.34–0.37 | Does not meet |
| Ill Temper, baseline | 0.29 | 0.07 | [0.15, 0.43] | 4.09 | 174–209 | < .001 | .07–.09 | 294.94–322.18 | Meets |
| Intercept | −0.24 | 0.06 | [−0.37, −0.11] | −3.71 | 174–209 | < .001 | .06–.07 | | — |

*Note.* $N = 216$ prospective-longitudinal sample (listwise deletion). Variables were z-scored over each variable’s non-missing cases in the full sample. Robust $df$, partial $R^2$ and $BF_{10}$ are reported for the nominal sample size (216), the sum of the robustness weights (181.0) and the Kish effective sample size (195.9). Intercept $BF_{10}$ is uninterpretable in fully standardized models. Abbreviations—$\beta$, standardized robust regression coefficient; $BF_{10}$, Bayes factor; CI, confidence interval; CT-Phasic, phasic hemodynamic response to certain-and-imminent threat; $df$, residual degrees of freedom (N minus estimated coefficients) rounded to the nearest integer; NLE, negative life events; PAG, periaqueductal gray; partial $R^2$, squared partial correlation, $t^2 / (t^2 + df)$; $SE$, robust standard error; $t$, Student's $t$; UT-Sustained, sustained hemodynamic response to uncertain-and-distal threat.

#### Table S116

*Prospective Associations Between Threat Reactivity in the Periaqueductal Gray (PAG) and Social Anxiety Symptoms at Follow-Up, Moderated by Negative Life Events (NLE)*

| Predictor | $\beta$ | $SE$ | 95% CI | $t$ | Robust $df$ | $p$ | Partial $R^2$ | $BF_{10}$ | Credible ($BF_{10} \geq 3$, nominal $N$) |
| --- | --- | --- | --- | --- | --- | --- | --- | --- | --- |
| *Focal effects* | | | | | | | | | |
| UT-Sustained | 0.12 | 0.06 | [0.01, 0.23] | 2.22 | 183–209 | .03 | .02–.03 | 0.80–0.85 | Does not meet |
| CT-Phasic | −0.06 | 0.04 | [−0.15, 0.02] | −1.52 | 183–209 | .13 | .01 | 0.22–0.23 | Does not meet |
| UT-Sustained × NLE | 0.12 | 0.05 | [0.02, 0.22] | 2.31 | 183–209 | .02 | .02–.03 | 0.97–1.04 | Does not meet |
| CT-Phasic × NLE | −0.15 | 0.05 | [−0.25, −0.06] | −3.12 | 183–209 | .002 | .04–.05 | 8.91–9.50 | Meets |
| *Control terms* | | | | | | | | | |
| NLE | 0.09 | 0.05 | [0.00, 0.19] | 1.89 | 183–209 | .06 | .02 | 0.40–0.43 | Does not meet |
| Social Anxiety, baseline | 0.64 | 0.06 | [0.52, 0.77] | 9.92 | 183–209 | < .001 | .32–.35 | >1000 | Meets |
| Intercept | −0.10 | 0.05 | [−0.20, 0.00] | −2.00 | 183–209 | .05 | .02 | | — |

*Note.* $N = 216$ prospective-longitudinal sample (listwise deletion). Variables were z-scored over each variable’s non-missing cases in the full sample. Robust $df$, partial $R^2$ and $BF_{10}$ are reported for the nominal sample size (216), the sum of the robustness weights (190.0) and the Kish effective sample size (205.8). Intercept $BF_{10}$ is uninterpretable in fully standardized models. Abbreviations—$\beta$, standardized robust regression coefficient; $BF_{10}$, Bayes factor; CI, confidence interval; CT-Phasic, phasic hemodynamic response to certain-and-imminent threat; $df$, residual degrees of freedom (N minus estimated coefficients) rounded to the nearest integer; NLE, negative life events; PAG, periaqueductal gray; partial $R^2$, squared partial correlation, $t^2 / (t^2 + df)$; $SE$, robust standard error; $t$, Student's $t$; UT-Sustained, sustained hemodynamic response to uncertain-and-distal threat.

**Table S117**

*Prospective Associations Between Threat Reactivity in the Periaqueductal Gray (PAG) and Traumatic Intrusions at Follow-Up, Moderated by Negative Life Events (NLE)*

| Predictor | $\beta$ | $SE$ | 95% CI | $t$ | Robust $df$ | $p$ | Partial $R^2$ | $BF_{10}$ | Credible ($BF_{10} \geq 3$, nominal $N$) |
|---|---|---|---|---|---|---|---|---|---|
| *Focal effects* | | | | | | | | | |
| UT-Sustained | 0.05 | 0.05 | [−0.04, 0.14] | 1.06 | 173–209 | .29 | .01 | 0.12–0.13 | Does not meet |
| CT-Phasic | −0.05 | 0.05 | [−0.15, 0.05] | −0.99 | 173–209 | .33 | .00–.01 | 0.11–0.12 | Does not meet |
| UT-Sustained × NLE | 0.01 | 0.06 | [−0.10, 0.12] | 0.19 | 173–209 | .85 | .00 | 0.07–0.08 | Does not meet |
| CT-Phasic × NLE | −0.06 | 0.05 | [−0.17, 0.04] | −1.19 | 173–209 | .24 | .01 | 0.14–0.15 | Does not meet |
| *Control terms* | | | | | | | | | |
| NLE | 0.18 | 0.06 | [0.06, 0.30] | 2.86 | 173–209 | .005 | .04 | 4.04–4.42 | Meets |
| Traumatic Intrusions, baseline | 0.29 | 0.06 | [0.18, 0.41] | 5.05 | 173–209 | < .001 | .11–.13 | >1000 | Meets |
| Intercept | −0.22 | 0.06 | [−0.34, −0.10] | −3.68 | 173–209 | < .001 | .06–.07 | | — |

*Note.* $N = 216$ prospective-longitudinal sample (listwise deletion). Variables were z-scored over each variable’s non-missing cases in the full sample. Robust $df$, partial $R^2$ and $BF_{10}$ are reported for the nominal sample size (216), the sum of the robustness weights (180.5) and the Kish effective sample size (197.2). Intercept $BF_{10}$ is uninterpretable in fully standardized models. Abbreviations—$\beta$, standardized robust regression coefficient; $BF_{10}$, Bayes factor; CI, confidence interval; CT-Phasic, phasic hemodynamic response to certain-and-imminent threat; $df$, residual degrees of freedom (N minus estimated coefficients) rounded to the nearest integer; NLE, negative life events; PAG, periaqueductal gray; partial $R^2$, squared partial correlation, $t^2 / (t^2 + df)$; $SE$, robust standard error; $t$, Student's $t$; UT-Sustained, sustained hemodynamic response to uncertain-and-distal threat.

#### Table S118

*Prospective Associations Between Threat Reactivity in the Frontocortical Composite and Lassitude Symptoms at Follow-Up, Moderated by Negative Life Events (NLE)*

| Predictor | $\beta$ | $SE$ | 95% CI | $t$ | Robust $df$ | $p$ | Partial $R^2$ | $BF_{10}$ | Credible ($BF_{10} \geq 3$, nominal $N$) |
|---|---|---|---|---|---|---|---|---|---|
| *Focal effects* | | | | | | | | | |
| UT-Sustained | 0.12 | 0.06 | [0.00, 0.24] | 1.99 | 186–209 | .05 | .02 | 0.50–0.53 | Does not meet |
| CT-Phasic | −0.07 | 0.06 | [−0.18, 0.05] | −1.13 | 186–209 | .26 | .01 | 0.13–0.14 | Does not meet |
| UT-Sustained × NLE | 0.00 | 0.05 | [−0.11, 0.11] | 0.01 | 186–209 | .99 | .00 | 0.07 | Does not meet |
| CT-Phasic × NLE | −0.01 | 0.05 | [−0.11, 0.10] | −0.13 | 186–209 | .89 | .00 | 0.07 | Does not meet |
| *Control terms* | | | | | | | | | |
| NLE | 0.19 | 0.07 | [0.05, 0.32] | 2.74 | 186–209 | .007 | .03–.04 | 2.91–3.08 | Does not meet |
| Lassitude, baseline | 0.65 | 0.06 | [0.54, 0.77] | 11.28 | 186–209 | < .001 | .38–.41 | >1000 | Meets |
| Intercept | −0.05 | 0.06 | [−0.16, 0.07] | −0.83 | 186–209 | .40 | .00 | | — |

*Note.* $N$ = 216 prospective-longitudinal sample (listwise deletion). Variables were z-scored over each variable’s non-missing cases in the full sample. Robust $df$, partial $R^2$ and $BF_{10}$ are reported for the nominal sample size (216), the sum of the robustness weights (192.5) and the Kish effective sample size (210.2). Intercept $BF_{10}$ is uninterpretable in fully standardized models. Abbreviations—$\beta$, standardized robust regression coefficient; $BF_{10}$, Bayes factor; CI, confidence interval; CT-Phasic, phasic hemodynamic response to certain-and-imminent threat; $df$, residual degrees of freedom (N minus estimated coefficients) rounded to the nearest integer; NLE, negative life events; partial $R^2$, squared partial correlation, $t^2 / (t^2 + df)$; $SE$, robust standard error; $t$, Student's $t$; UT-Sustained, sustained hemodynamic response to uncertain-and-distal threat.

**Table S119**

*Prospective Associations Between Threat Reactivity in the Frontocortical Composite and Insomnia Symptoms at Follow-Up, Moderated by Negative Life Events (NLE)*

| Predictor | $\beta$ | $SE$ | 95% CI | $t$ | Robust $df$ | $p$ | Partial $R^2$ | $BF_{10}$ | Credible ($BF_{10} \geq 3$, nominal $N$) |
|---|---|---|---|---|---|---|---|---|---|
| *Focal effects* | | | | | | | | | |
| UT-Sustained | 0.01 | 0.08 | [−0.14, 0.15] | 0.07 | 185–209 | .95 | .00 | 0.07 | Does not meet |
| CT-Phasic | −0.02 | 0.07 | [−0.16, 0.12] | −0.30 | 185–209 | .76 | .00 | 0.07–0.08 | Does not meet |
| UT-Sustained × NLE | −0.09 | 0.12 | [−0.33, 0.15] | −0.77 | 185–209 | .44 | .00 | 0.09–0.10 | Does not meet |
| CT-Phasic × NLE | 0.06 | 0.07 | [−0.09, 0.20] | 0.79 | 185–209 | .43 | .00 | 0.09–0.10 | Does not meet |
| *Control terms* | | | | | | | | | |
| NLE | 0.11 | 0.09 | [−0.06, 0.28] | 1.25 | 185–209 | .21 | .01 | 0.15–0.16 | Does not meet |
| Insomnia, baseline | 0.47 | 0.05 | [0.37, 0.57] | 9.30 | 185–209 | < .001 | .29–.32 | >1000 | Meets |
| Intercept | −0.11 | 0.06 | [−0.23, 0.02] | −1.67 | 185–209 | .10 | .01 | | — |

*Note.* $N = 216$ prospective-longitudinal sample (listwise deletion). Variables were z-scored over each variable’s non-missing cases in the full sample. Robust $df$, partial $R^2$ and $BF_{10}$ are reported for the nominal sample size (216), the sum of the robustness weights (192.2) and the Kish effective sample size (208.2). Intercept $BF_{10}$ is uninterpretable in fully standardized models. Abbreviations—$\beta$, standardized robust regression coefficient; $BF_{10}$, Bayes factor; CI, confidence interval; CT-Phasic, phasic hemodynamic response to certain-and-imminent threat; $df$, residual degrees of freedom (N minus estimated coefficients) rounded to the nearest integer; NLE, negative life events; partial $R^2$, squared partial correlation, $t^2 / (t^2 + df)$; $SE$, robust standard error; $t$, Student's $t$; UT-Sustained, sustained hemodynamic response to uncertain-and-distal threat.

**Table S120**

*Prospective Associations Between Threat Reactivity in the Frontocortical Composite and Appetite Loss Symptoms at Follow-Up, Moderated by Negative Life Events (NLE)*

| Predictor | $\beta$ | $SE$ | 95% CI | $t$ | Robust $df$ | $p$ | Partial $R^2$ | $BF_{10}$ | Credible ($BF_{10} \geq 3$, nominal $N$) |
|---|---|---|---|---|---|---|---|---|---|
| *Focal effects* | | | | | | | | | |
| UT-Sustained | 0.02 | 0.07 | [−0.12, 0.16] | 0.24 | 172–209 | .81 | .00 | 0.07–0.08 | Does not meet |
| CT-Phasic | −0.05 | 0.08 | [−0.21, 0.10] | −0.68 | 172–209 | .49 | .00 | 0.09 | Does not meet |
| UT-Sustained × NLE | −0.03 | 0.08 | [−0.18, 0.12] | −0.39 | 172–209 | .69 | .00 | 0.07–0.08 | Does not meet |
| CT-Phasic × NLE | −0.03 | 0.07 | [−0.16, 0.10] | −0.42 | 172–209 | .68 | .00 | 0.07–0.08 | Does not meet |
| *Control terms* | | | | | | | | | |
| NLE | 0.06 | 0.06 | [−0.06, 0.17] | 0.97 | 172–209 | .33 | .00–.01 | 0.11–0.12 | Does not meet |
| Appetite Loss, baseline | 0.45 | 0.08 | [0.30, 0.61] | 5.75 | 172–209 | < .001 | .14–.16 | >1000 | Meets |
| Intercept | −0.19 | 0.09 | [−0.36, −0.02] | −2.20 | 172–209 | .03 | .02–.03 | | — |

*Note.* $N = 216$ prospective-longitudinal sample (listwise deletion). Variables were z-scored over each variable’s non-missing cases in the full sample. Robust $df$, partial $R^2$ and $BF_{10}$ are reported for the nominal sample size (216), the sum of the robustness weights (179.2) and the Kish effective sample size (198.4). Intercept $BF_{10}$ is uninterpretable in fully standardized models. Abbreviations—$\beta$, standardized robust regression coefficient; $BF_{10}$, Bayes factor; CI, confidence interval; CT-Phasic, phasic hemodynamic response to certain-and-imminent threat; $df$, residual degrees of freedom (N minus estimated coefficients) rounded to the nearest integer; NLE, negative life events; partial $R^2$, squared partial correlation, $t^2 / (t^2 + df)$; $SE$, robust standard error; $t$, Student's $t$; UT-Sustained, sustained hemodynamic response to uncertain-and-distal threat.

**Table S121**

*Prospective Associations Between Threat Reactivity in the Frontocortical Composite and Appetite Gain Symptoms at Follow-Up, Moderated by Negative Life Events (NLE)*

| Predictor | $\beta$ | $SE$ | 95% CI | $t$ | Robust $df$ | $p$ | Partial $R^2$ | $BF_{10}$ | Credible ($BF_{10} \geq 3$, nominal $N$) |
| --- | --- | --- | --- | --- | --- | --- | --- | --- | --- |
| *Focal effects* | | | | | | | | | |
| UT-Sustained | −0.02 | 0.08 | [−0.17, 0.14] | −0.20 | 187–209 | .84 | .00 | 0.07 | Does not meet |
| CT-Phasic | 0.04 | 0.08 | [−0.11, 0.18] | 0.50 | 187–209 | .62 | .00 | 0.08 | Does not meet |
| UT-Sustained × NLE | −0.02 | 0.07 | [−0.16, 0.12] | −0.27 | 187–209 | .79 | .00 | 0.07 | Does not meet |
| CT-Phasic × NLE | 0.08 | 0.05 | [−0.03, 0.18] | 1.46 | 187–209 | .15 | .01 | 0.20–0.21 | Does not meet |
| *Control terms* | | | | | | | | | |
| NLE | 0.11 | 0.06 | [0.01, 0.22] | 2.06 | 187–209 | .04 | .02 | 0.57–0.60 | Does not meet |
| Appetite Gain, baseline | 0.52 | 0.06 | [0.40, 0.64] | 8.31 | 187–209 | < .001 | .25–.27 | >1000 | Meets |
| Intercept | −0.08 | 0.06 | [−0.20, 0.05] | −1.22 | 187–209 | .22 | .01 | | — |

*Note.* $N = 216$ prospective-longitudinal sample (listwise deletion). Variables were z-scored over each variable’s non-missing cases in the full sample. Robust $df$, partial $R^2$ and $BF_{10}$ are reported for the nominal sample size (216), the sum of the robustness weights (193.6) and the Kish effective sample size (209.4). Intercept $BF_{10}$ is uninterpretable in fully standardized models. Abbreviations—$\beta$, standardized robust regression coefficient; $BF_{10}$, Bayes factor; CI, confidence interval; CT-Phasic, phasic hemodynamic response to certain-and-imminent threat; $df$, residual degrees of freedom (N minus estimated coefficients) rounded to the nearest integer; NLE, negative life events; partial $R^2$, squared partial correlation, $t^2 / (t^2 + df)$; $SE$, robust standard error; $t$, Student's $t$; UT-Sustained, sustained hemodynamic response to uncertain-and-distal threat.

#### Table S122

*Prospective Associations Between Threat Reactivity in the Frontocortical Composite and Ill Temper Symptoms at Follow-Up, Moderated by Negative Life Events (NLE)*

| Predictor | $\beta$ | $SE$ | 95% CI | $t$ | Robust $df$ | $p$ | Partial $R^2$ | $BF_{10}$ | Credible ($BF_{10} \geq 3$, nominal $N$) |
|---|---|---|---|---|---|---|---|---|---|
| *Focal effects* | | | | | | | | | |
| UT-Sustained | 0.07 | 0.06 | [−0.03, 0.18] | 1.34 | 177–209 | .18 | .01 | 0.17–0.18 | Does not meet |
| CT-Phasic | −0.07 | 0.05 | [−0.17, 0.03] | −1.34 | 177–209 | .18 | .01 | 0.17–0.18 | Does not meet |
| UT-Sustained × NLE | 0.11 | 0.07 | [−0.03, 0.25] | 1.49 | 177–209 | .14 | .01 | 0.21–0.22 | Does not meet |
| CT-Phasic × NLE | −0.05 | 0.06 | [−0.17, 0.06] | −0.89 | 177–209 | .37 | .00 | 0.10–0.11 | Does not meet |
| *Control terms* | | | | | | | | | |
| NLE | 0.16 | 0.08 | [0.00, 0.32] | 2.01 | 177–209 | .05 | .02 | 0.51–0.56 | Does not meet |
| Ill Temper, baseline | 0.31 | 0.07 | [0.17, 0.45] | 4.30 | 177–209 | $< .001$ | .08–.09 | 715.66–776.35 | Meets |
| Intercept | −0.20 | 0.07 | [−0.33, −0.07] | −2.91 | 177–209 | .004 | .04–.05 | | — |

*Note.* $N = 216$ prospective-longitudinal sample (listwise deletion). Variables were z-scored over each variable’s non-missing cases in the full sample. Robust $df$, partial $R^2$ and $BF_{10}$ are reported for the nominal sample size (216), the sum of the robustness weights (183.5) and the Kish effective sample size (198.0). Intercept $BF_{10}$ is uninterpretable in fully standardized models. Abbreviations—$\beta$, standardized robust regression coefficient; $BF_{10}$, Bayes factor; CI, confidence interval; CT-Phasic, phasic hemodynamic response to certain-and-imminent threat; $df$, residual degrees of freedom (N minus estimated coefficients) rounded to the nearest integer; NLE, negative life events; partial $R^2$, squared partial correlation, $t^2 / (t^2 + df)$; $SE$, robust standard error; $t$, Student's $t$; UT-Sustained, sustained hemodynamic response to uncertain-and-distal threat.

**Table S123**

*Prospective Associations Between Threat Reactivity in the Frontocortical Composite and Social Anxiety Symptoms at Follow-Up, Moderated by Negative Life Events (NLE)*

| Predictor | $\beta$ | *SE* | 95% CI | $t$ | Robust $df$ | $p$ | Partial $R^2$ | $BF_{10}$ | Credible ($BF_{10} \geq 3$, nominal $N$) |
|---|---|---|---|---|---|---|---|---|---|
| *Focal effects* | | | | | | | | | |
| UT-Sustained | 0.10 | 0.05 | [0.00, 0.20] | 1.88 | 185–209 | .06 | .02 | 0.40–0.43 | Does not meet |
| CT-Phasic | −0.06 | 0.05 | [−0.16, 0.04] | −1.11 | 185–209 | .27 | .01 | 0.13 | Does not meet |
| UT-Sustained × NLE | 0.04 | 0.05 | [−0.06, 0.14] | 0.82 | 185–209 | .41 | .00 | 0.10 | Does not meet |
| CT-Phasic × NLE | −0.05 | 0.04 | [−0.12, 0.03] | −1.24 | 185–209 | .22 | .01 | 0.15–0.16 | Does not meet |
| *Control terms* | | | | | | | | | |
| NLE | 0.14 | 0.05 | [0.04, 0.25] | 2.64 | 185–209 | .009 | .03–.04 | 2.21–2.34 | Does not meet |
| Social Anxiety, baseline | 0.62 | 0.07 | [0.48, 0.76] | 8.82 | 185–209 | < .001 | .27–.30 | >1000 | Meets |
| Intercept | −0.08 | 0.05 | [−0.19, 0.02] | −1.59 | 185–209 | .11 | .01 | | — |

*Note.* $N = 216$ prospective-longitudinal sample (listwise deletion). Variables were z-scored over each variable’s non-missing cases in the full sample. Robust $df$, partial $R^2$ and $BF_{10}$ are reported for the nominal sample size (216), the sum of the robustness weights (191.7) and the Kish effective sample size (206.9). Intercept $BF_{10}$ is uninterpretable in fully standardized models. Abbreviations—$\beta$, standardized robust regression coefficient; $BF_{10}$, Bayes factor; CI, confidence interval; CT-Phasic, phasic hemodynamic response to certain-and-imminent threat; $df$, residual degrees of freedom (N minus estimated coefficients) rounded to the nearest integer; NLE, negative life events; partial $R^2$, squared partial correlation, $t^2 / (t^2 + df)$; *SE*, robust standard error; $t$, Student's $t$; UT-Sustained, sustained hemodynamic response to uncertain-and-distal threat.

**Table S124**

*Prospective Associations Between Threat Reactivity in the Frontocortical Composite and Traumatic Intrusions at Follow-Up, Moderated by Negative Life Events (NLE)*

| Predictor | $\beta$ | $SE$ | 95% CI | $t$ | Robust $df$ | $p$ | Partial $R^2$ | $BF_{10}$ | Credible ($BF_{10} \geq 3$, nominal $N$) |
|---|---|---|---|---|---|---|---|---|---|
| *Focal effects* | | | | | | | | | |
| UT-Sustained | 0.13 | 0.05 | [0.04, 0.22] | 2.91 | 174–209 | .004 | .04–.05 | 4.69–5.12 | Meets |
| CT-Phasic | −0.09 | 0.05 | [−0.18, 0.00] | −1.94 | 174–209 | .05 | .02 | 0.44–0.49 | Does not meet |
| UT-Sustained × NLE | 0.13 | 0.05 | [0.03, 0.23] | 2.44 | 174–209 | .02 | .03 | 1.35–1.47 | Does not meet |
| CT-Phasic × NLE | −0.08 | 0.03 | [−0.13, −0.03] | −2.93 | 174–209 | .004 | .04–.05 | 4.94–5.39 | Meets |
| *Control terms* | | | | | | | | | |
| NLE | 0.23 | 0.06 | [0.12, 0.34] | 4.09 | 174–209 | < .001 | .07–.09 | 295.10–322.11 | Meets |
| Traumatic Intrusions, baseline | 0.31 | 0.06 | [0.20, 0.42] | 5.63 | 174–209 | < .001 | .13–.15 | >1000 | Meets |
| Intercept | −0.19 | 0.06 | [−0.30, −0.08] | −3.33 | 174–209 | .001 | .05–.06 | | — |

*Note.* $N = 216$ prospective-longitudinal sample (listwise deletion). Variables were z-scored over each variable’s non-missing cases in the full sample. Robust $df$, partial $R^2$ and $BF_{10}$ are reported for the nominal sample size (216), the sum of the robustness weights (181.3) and the Kish effective sample size (197.6). Intercept $BF_{10}$ is uninterpretable in fully standardized models. Abbreviations—$\beta$, standardized robust regression coefficient; $BF_{10}$, Bayes factor; CI, confidence interval; CT-Phasic, phasic hemodynamic response to certain-and-imminent threat; $df$, residual degrees of freedom (N minus estimated coefficients) rounded to the nearest integer; NLE, negative life events; partial $R^2$, squared partial correlation, $t^2 / (t^2 + df)$; $SE$, robust standard error; $t$, Student's $t$; UT-Sustained, sustained hemodynamic response to uncertain-and-distal threat.

**Table S125**

*Prospective Associations Between Whole-Brain NA Signature Threat Reactivity and Lassitude Symptoms at Follow-Up, Moderated by Negative Life Events (NLE)*

| Predictor | $\beta$ | $SE$ | 95% CI | $t$ | Robust $df$ | $p$ | Partial $R^2$ | $BF_{10}$ | Credible ($BF_{10} \geq 3$, nominal $N$) |
|---|---|---|---|---|---|---|---|---|---|
| *Focal effects* | | | | | | | | | |
| UT-Sustained | 0.04 | 0.05 | [−0.07, 0.14] | 0.67 | 187–209 | .50 | .00 | 0.09 | Does not meet |
| CT-Phasic | 0.10 | 0.05 | [0.00, 0.20] | 2.03 | 187–209 | .04 | .02 | 0.53–0.56 | Does not meet |
| UT-Sustained × NLE | 0.03 | 0.09 | [−0.14, 0.20] | 0.32 | 187–209 | .75 | .00 | 0.07–0.08 | Does not meet |
| CT-Phasic × NLE | −0.03 | 0.07 | [−0.17, 0.10] | −0.46 | 187–209 | .64 | .00 | 0.08 | Does not meet |
| *Control terms* | | | | | | | | | |
| NLE | 0.18 | 0.06 | [0.05, 0.31] | 2.76 | 187–209 | .006 | .04 | 3.11–3.28 | Meets |
| Lassitude, baseline | 0.65 | 0.06 | [0.53, 0.76] | 11.06 | 187–209 | < .001 | .37–.40 | >1000 | Meets |
| Intercept | −0.04 | 0.06 | [−0.15, 0.08] | −0.63 | 187–209 | .53 | .00 | | — |

*Note.* $N = 216$ prospective-longitudinal sample (listwise deletion). Variables were z-scored over each variable’s non-missing cases in the full sample. Robust $df$, partial $R^2$ and $BF_{10}$ are reported for the nominal sample size (216), the sum of the robustness weights (194.2) and the Kish effective sample size (211.3). Intercept $BF_{10}$ is uninterpretable in fully standardized models. Abbreviations—$\beta$, standardized robust regression coefficient; $BF_{10}$, Bayes factor; CI, confidence interval; CT-Phasic, phasic hemodynamic response to certain-and-imminent threat; $df$, residual degrees of freedom (N minus estimated coefficients) rounded to the nearest integer; NA, negative affect; NLE, negative life events; partial $R^2$, squared partial correlation, $t^2 / (t^2 + df)$; $SE$, robust standard error; $t$, Student's $t$; UT-Sustained, sustained hemodynamic response to uncertain-and-distal threat.

**Table S126**

*Prospective Associations Between Whole-Brain NA Signature Threat Reactivity and Insomnia Symptoms at Follow-Up, Moderated by Negative Life Events (NLE)*

| Predictor | $\beta$ | $SE$ | 95% CI | $t$ | Robust $df$ | $p$ | Partial $R^2$ | $BF_{10}$ | Credible ($BF_{10} \geq 3$, nominal $N$) |
| --- | --- | --- | --- | --- | --- | --- | --- | --- | --- |
| *Focal effects* | | | | | | | | | |
| UT-Sustained | 0.05 | 0.06 | [−0.06, 0.16] | 0.85 | 187–209 | .40 | .00 | 0.10 | Does not meet |
| CT-Phasic | −0.01 | 0.06 | [−0.13, 0.11] | −0.15 | 187–209 | .88 | .00 | 0.07 | Does not meet |
| UT-Sustained × NLE | 0.11 | 0.10 | [−0.09, 0.31] | 1.06 | 187–209 | .29 | .01 | 0.12–0.13 | Does not meet |
| CT-Phasic × NLE | −0.09 | 0.13 | [−0.35, 0.16] | −0.72 | 187–209 | .47 | .00 | 0.09 | Does not meet |
| *Control terms* | | | | | | | | | |
| NLE | 0.15 | 0.08 | [0.00, 0.30] | 1.95 | 187–209 | .05 | .02 | 0.46–0.48 | Does not meet |
| Insomnia, baseline | 0.49 | 0.05 | [0.38, 0.59] | 9.28 | 187–209 | < .001 | .29–.31 | >1000 | Meets |
| Intercept | −0.08 | 0.06 | [−0.19, 0.04] | −1.33 | 187–209 | .19 | .01 | | — |

*Note.* $N$ = 216 prospective-longitudinal sample (listwise deletion). Variables were z-scored over each variable’s non-missing cases in the full sample. Robust $df$, partial $R^2$ and $BF_{10}$ are reported for the nominal sample size (216), the sum of the robustness weights (194.3) and the Kish effective sample size (209.5). Intercept $BF_{10}$ is uninterpretable in fully standardized models. Abbreviations—$\beta$, standardized robust regression coefficient; $BF_{10}$, Bayes factor; CI, confidence interval; CT-Phasic, phasic hemodynamic response to certain-and-imminent threat; $df$, residual degrees of freedom (N minus estimated coefficients) rounded to the nearest integer; NA, negative affect; NLE, negative life events; partial $R^2$, squared partial correlation, $t^2 / (t^2 + df)$; $SE$, robust standard error; $t$, Student's $t$; UT-Sustained, sustained hemodynamic response to uncertain-and-distal threat.

**Table S127**

*Prospective Associations Between Whole-Brain NA Signature Threat Reactivity and Appetite Loss Symptoms at Follow-Up, Moderated by Negative Life Events (NLE)*

| Predictor | $\beta$ | *SE* | 95% CI | $t$ | Robust *df* | $p$ | Partial $R^2$ | $BF_{10}$ | Credible ($BF_{10} \geq 3$, nominal $N$) |
|---|---|---|---|---|---|---|---|---|---|
| *Focal effects* | | | | | | | | | |
| UT-Sustained | 0.10 | 0.06 | [−0.02, 0.22] | 1.59 | 174–209 | .11 | .01 | 0.24–0.26 | Does not meet |
| CT-Phasic | −0.07 | 0.05 | [−0.17, 0.04] | −1.20 | 174–209 | .23 | .01 | 0.14–0.15 | Does not meet |
| UT-Sustained × NLE | 0.00 | 0.07 | [−0.14, 0.14] | −0.04 | 174–209 | .97 | .00 | 0.07 | Does not meet |
| CT-Phasic × NLE | 0.00 | 0.05 | [−0.10, 0.10] | 0.02 | 174–209 | .99 | .00 | 0.07 | Does not meet |
| *Control terms* | | | | | | | | | |
| NLE | 0.08 | 0.07 | [−0.06, 0.21] | 1.13 | 174–209 | .26 | .01 | 0.13–0.14 | Does not meet |
| Appetite Loss, baseline | 0.44 | 0.08 | [0.28, 0.60] | 5.36 | 174–209 | < .001 | .12–.14 | >1000 | Meets |
| Intercept | −0.18 | 0.09 | [−0.35, 0.00] | −1.99 | 174–209 | .05 | .02 | | — |

*Note.* $N = 216$ prospective-longitudinal sample (listwise deletion). Variables were z-scored over each variable’s non-missing cases in the full sample. Robust *df*, partial $R^2$ and $BF_{10}$ are reported for the nominal sample size (216), the sum of the robustness weights (180.6) and the Kish effective sample size (199.4). Intercept $BF_{10}$ is uninterpretable in fully standardized models. Abbreviations—$\beta$, standardized robust regression coefficient; $BF_{10}$, Bayes factor; CI, confidence interval; CT-Phasic, phasic hemodynamic response to certain-and-imminent threat; *df*, residual degrees of freedom (N minus estimated coefficients) rounded to the nearest integer; NA, negative affect; NLE, negative life events; partial $R^2$, squared partial correlation, $t^2 / (t^2 + df)$; *SE*, robust standard error; $t$, Student's $t$; UT-Sustained, sustained hemodynamic response to uncertain-and-distal threat.

**Table S128**

*Prospective Associations Between Whole-Brain NA Signature Threat Reactivity and Appetite Gain Symptoms at Follow-Up, Moderated by Negative Life Events (NLE)*

| Predictor | $\beta$ | $SE$ | 95% CI | $t$ | Robust $df$ | $p$ | Partial $R^2$ | $BF_{10}$ | Credible ($BF_{10} \geq 3$, nominal $N$) |
|---|---|---|---|---|---|---|---|---|---|
| *Focal effects* | | | | | | | | | |
| UT-Sustained | 0.01 | 0.06 | [−0.10, 0.12] | 0.19 | 187–209 | .85 | .00 | 0.07 | Does not meet |
| CT-Phasic | −0.04 | 0.07 | [−0.17, 0.09] | −0.57 | 187–209 | .57 | .00 | 0.08 | Does not meet |
| UT-Sustained × NLE | 0.03 | 0.06 | [−0.09, 0.15] | 0.53 | 187–209 | .59 | .00 | 0.08 | Does not meet |
| CT-Phasic × NLE | 0.02 | 0.09 | [−0.15, 0.18] | 0.21 | 187–209 | .84 | .00 | 0.07 | Does not meet |
| *Control terms* | | | | | | | | | |
| NLE | 0.11 | 0.06 | [−0.01, 0.22] | 1.78 | 187–209 | .08 | .01–.02 | 0.33–0.35 | Does not meet |
| Appetite Gain, baseline | 0.52 | 0.06 | [0.40, 0.64] | 8.18 | 187–209 | < .001 | .24–.26 | >1000 | Meets |
| Intercept | −0.07 | 0.06 | [−0.20, 0.05] | −1.14 | 187–209 | .26 | .01 | | — |

*Note.* $N = 216$ prospective-longitudinal sample (listwise deletion). Variables were z-scored over each variable’s non-missing cases in the full sample. Robust $df$, partial $R^2$ and $BF_{10}$ are reported for the nominal sample size (216), the sum of the robustness weights (194.3) and the Kish effective sample size (209.7). Intercept $BF_{10}$ is uninterpretable in fully standardized models. Abbreviations—$\beta$, standardized robust regression coefficient; $BF_{10}$, Bayes factor; CI, confidence interval; CT-Phasic, phasic hemodynamic response to certain-and-imminent threat; $df$, residual degrees of freedom (N minus estimated coefficients) rounded to the nearest integer; NA, negative affect; NLE, negative life events; partial $R^2$, squared partial correlation, $t^2 / (t^2 + df)$; $SE$, robust standard error; $t$, Student's $t$; UT-Sustained, sustained hemodynamic response to uncertain-and-distal threat.

**Table S129**

*Prospective Associations Between Whole-Brain NA Signature Threat Reactivity and Ill Temper Symptoms at Follow-Up, Moderated by Negative Life Events (NLE)*

| Predictor | $\beta$ | $SE$ | 95% CI | $t$ | Robust $df$ | $p$ | Partial $R^2$ | $BF_{10}$ | Credible ($BF_{10} \geq 3$, nominal $N$) |
|---|---|---|---|---|---|---|---|---|---|
| *Focal effects* | | | | | | | | | |
| UT-Sustained | 0.05 | 0.05 | [−0.04, 0.15] | 1.07 | 176–209 | .28 | .01 | 0.12–0.13 | Does not meet |
| CT-Phasic | −0.02 | 0.05 | [−0.11, 0.07] | −0.42 | 176–209 | .68 | .00 | 0.07–0.08 | Does not meet |
| UT-Sustained × NLE | 0.06 | 0.06 | [−0.06, 0.17] | 0.92 | 176–209 | .36 | .00 | 0.10–0.11 | Does not meet |
| CT-Phasic × NLE | −0.02 | 0.04 | [−0.11, 0.06] | −0.50 | 176–209 | .62 | .00 | 0.08 | Does not meet |
| *Control terms* | | | | | | | | | |
| NLE | 0.13 | 0.06 | [0.01, 0.25] | 2.10 | 176–209 | .04 | .02 | 0.62–0.67 | Does not meet |
| Ill Temper, baseline | 0.29 | 0.07 | [0.15, 0.44] | 3.99 | 176–209 | < .001 | .07–.08 | 193.76–210.76 | Meets |
| Intercept | −0.22 | 0.06 | [−0.35, −0.09] | −3.40 | 176–209 | < .001 | .05–.06 | | — |

*Note.* $N$ = 216 prospective-longitudinal sample (listwise deletion). Variables were z-scored over each variable’s non-missing cases in the full sample. Robust $df$, partial $R^2$ and $BF_{10}$ are reported for the nominal sample size (216), the sum of the robustness weights (182.6) and the Kish effective sample size (197.3). Intercept $BF_{10}$ is uninterpretable in fully standardized models. Abbreviations—$\beta$, standardized robust regression coefficient; $BF_{10}$, Bayes factor; CI, confidence interval; CT-Phasic, phasic hemodynamic response to certain-and-imminent threat; $df$, residual degrees of freedom (N minus estimated coefficients) rounded to the nearest integer; NA, negative affect; NLE, negative life events; partial $R^2$, squared partial correlation, $t^2 / (t^2 + df)$; $SE$, robust standard error; $t$, Student's $t$; UT-Sustained, sustained hemodynamic response to uncertain-and-distal threat.

**Table S130**

*Prospective Associations Between Whole-Brain NA Signature Threat Reactivity and Social Anxiety Symptoms at Follow-Up, Moderated by Negative Life Events (NLE)*

| Predictor | $\beta$ | $SE$ | 95% CI | $t$ | Robust $df$ | $p$ | Partial $R^2$ | $BF_{10}$ | Credible ($BF_{10} \geq 3$, nominal $N$) |
| --- | --- | --- | --- | --- | --- | --- | --- | --- | --- |
| *Focal effects* | | | | | | | | | |
| UT-Sustained | 0.05 | 0.05 | [−0.04, 0.14] | 1.08 | 183–209 | .28 | .01 | 0.12–0.13 | Does not meet |
| CT-Phasic | 0.06 | 0.05 | [−0.03, 0.15] | 1.25 | 183–209 | .21 | .01 | 0.15–0.16 | Does not meet |
| UT-Sustained × NLE | 0.04 | 0.05 | [−0.06, 0.15] | 0.79 | 183–209 | .43 | .00 | 0.09–0.10 | Does not meet |
| CT-Phasic × NLE | −0.02 | 0.05 | [−0.12, 0.08] | −0.35 | 183–209 | .72 | .00 | 0.07–0.08 | Does not meet |
| *Control terms* | | | | | | | | | |
| NLE | 0.13 | 0.05 | [0.03, 0.23] | 2.61 | 183–209 | .010 | .03–.04 | 2.07–2.20 | Does not meet |
| Social Anxiety, baseline | 0.62 | 0.08 | [0.48, 0.77] | 8.22 | 183–209 | < .001 | .24–.27 | >1000 | Meets |
| Intercept | −0.09 | 0.06 | [−0.20, 0.02] | −1.64 | 183–209 | .10 | .01 | | — |

*Note.* $N = 216$ prospective-longitudinal sample (listwise deletion). Variables were z-scored over each variable’s non-missing cases in the full sample. Robust $df$, partial $R^2$ and $BF_{10}$ are reported for the nominal sample size (216), the sum of the robustness weights (190.2) and the Kish effective sample size (205.9). Intercept $BF_{10}$ is uninterpretable in fully standardized models. Abbreviations—$\beta$, standardized robust regression coefficient; $BF_{10}$, Bayes factor; CI, confidence interval; CT-Phasic, phasic hemodynamic response to certain-and-imminent threat; $df$, residual degrees of freedom (N minus estimated coefficients) rounded to the nearest integer; NA, negative affect; NLE, negative life events; partial $R^2$, squared partial correlation, $t^2 / (t^2 + df)$; $SE$, robust standard error; $t$, Student's $t$; UT-Sustained, sustained hemodynamic response to uncertain-and-distal threat.

#### Table S131

*Prospective Associations Between Whole-Brain NA Signature Threat Reactivity and Traumatic Intrusions at Follow-Up, Moderated by Negative Life Events (NLE)*

| Predictor | $\beta$ | *SE* | 95% CI | $t$ | Robust *df* | $p$ | Partial $R^2$ | $BF_{10}$ | Credible ($BF_{10} \geq 3$, nominal $N$) |
|---|---|---|---|---|---|---|---|---|---|
| *Focal effects* | | | | | | | | | |
| UT-Sustained | 0.01 | 0.04 | [−0.07, 0.09] | 0.24 | 174–209 | .81 | .00 | 0.07–0.08 | Does not meet |
| CT-Phasic | 0.02 | 0.04 | [−0.05, 0.10] | 0.54 | 174–209 | .59 | .00 | 0.08–0.09 | Does not meet |
| UT-Sustained × NLE | 0.03 | 0.06 | [−0.09, 0.14] | 0.46 | 174–209 | .64 | .00 | 0.08 | Does not meet |
| CT-Phasic × NLE | −0.11 | 0.05 | [−0.21, −0.01] | −2.14 | 174–209 | .03 | .02–.03 | 0.67–0.73 | Does not meet |
| *Control terms* | | | | | | | | | |
| NLE | 0.18 | 0.06 | [0.07, 0.30] | 3.18 | 174–209 | .002 | .05 | 10.59–11.58 | Meets |
| Traumatic Intrusions, baseline | 0.30 | 0.06 | [0.18, 0.42] | 4.83 | 174–209 | < .001 | .10–.12 | >1000 | Meets |
| Intercept | −0.21 | 0.06 | [−0.34, −0.09] | −3.40 | 174–209 | < .001 | .05–.06 | | — |

*Note.* $N = 216$ prospective-longitudinal sample (listwise deletion). Variables were z-scored over each variable’s non-missing cases in the full sample. Robust *df*, partial $R^2$ and $BF_{10}$ are reported for the nominal sample size (216), the sum of the robustness weights (180.6) and the Kish effective sample size (197.6). Intercept $BF_{10}$ is uninterpretable in fully standardized models. Abbreviations—$\beta$, standardized robust regression coefficient; $BF_{10}$, Bayes factor; CI, confidence interval; CT-Phasic, phasic hemodynamic response to certain-and-imminent threat; *df*, residual degrees of freedom (N minus estimated coefficients) rounded to the nearest integer; NA, negative affect; NLE, negative life events; partial $R^2$, squared partial correlation, $t^2 / (t^2 + df)$; *SE*, robust standard error; $t$, Student's $t$; UT-Sustained, sustained hemodynamic response to uncertain-and-distal threat.

### Exploratory Models, Frontocortical Decomposition and Simple Slopes

#### Table S132

*Prospective Associations Between Threat Reactivity in the Dorsolateral Prefrontal Cortex/Frontal Pole (dlPFC/FP) and Traumatic Intrusions at Follow-Up, Moderated by Negative Life Events (NLE)*

| Predictor | $\beta$ | *SE* | 95% CI | $t$ | Robust *df* | $p$ | Partial $R^2$ | $BF_{10}$ | Credible ($BF_{10} \geq 3$, nominal $N$) |
|---|---|---|---|---|---|---|---|---|---|
| *Focal effects* | | | | | | | | | |
| UT-Sustained | 0.10 | 0.05 | [0.00, 0.20] | 1.89 | 174–209 | .06 | .02 | 0.41–0.45 | Does not meet |
| CT-Phasic | −0.10 | 0.04 | [−0.18, −0.01] | −2.28 | 174–209 | .02 | .02–.03 | 0.91–0.99 | Does not meet |
| UT-Sustained × NLE | 0.11 | 0.05 | [0.01, 0.21] | 2.15 | 174–209 | .03 | .02–.03 | 0.68–0.74 | Does not meet |
| CT-Phasic × NLE | −0.12 | 0.04 | [−0.21, −0.04] | −2.85 | 174–209 | .005 | .04 | 4.00–4.37 | Meets |
| *Control terms* | | | | | | | | | |
| NLE | 0.20 | 0.06 | [0.09, 0.31] | 3.56 | 174–209 | < .001 | .06–.07 | 38.65–42.17 | Meets |
| Traumatic Intrusions, baseline | 0.30 | 0.06 | [0.18, 0.41] | 4.97 | 174–209 | < .001 | .11–.12 | >1000 | Meets |
| Intercept | −0.20 | 0.06 | [−0.32, −0.08] | −3.36 | 174–209 | < .001 | .05–.06 | | — |

*Note.* $N = 216$ prospective-longitudinal sample (listwise deletion). Variables were z-scored over each variable’s non-missing cases in the full sample. Robust *df*, partial $R^2$ and $BF_{10}$ are reported for the nominal sample size (216), the sum of the robustness weights (181.5) and the Kish effective sample size (197.9). Intercept $BF_{10}$ is uninterpretable in fully standardized models. Abbreviations—$\beta$, standardized robust regression coefficient; $BF_{10}$, Bayes factor; CI, confidence interval; CT-Phasic, phasic hemodynamic response to certain-and-imminent threat; *df*, residual degrees of freedom (N minus estimated coefficients) rounded to the nearest integer; dlPFC/FP, dorsolateral prefrontal cortex/frontal pole; NLE, negative life events; partial $R^2$, squared partial correlation, $t^2 / (t^2 + df)$; *SE*, robust standard error; $t$, Student's $t$; UT-Sustained, sustained hemodynamic response to uncertain-and-distal threat.

#### Table S133

*Prospective Associations Between Threat Reactivity in the Rostral Anterior Insula/Frontal Operculum (AI/FrO) and Traumatic Intrusions at Follow-Up, Moderated by Negative Life Events (NLE)*

| Predictor | $\beta$ | $SE$ | 95% CI | $t$ | Robust $df$ | $p$ | Partial $R^2$ | $BF_{10}$ | Credible ($BF_{10} \geq 3$, nominal $N$) |
|---|---|---|---|---|---|---|---|---|---|
| *Focal effects* | | | | | | | | | |
| UT-Sustained | 0.03 | 0.05 | [−0.07, 0.14] | 0.63 | 173–209 | .53 | .00 | 0.08–0.09 | Does not meet |
| CT-Phasic | −0.02 | 0.04 | [−0.10, 0.07] | −0.45 | 173–209 | .65 | .00 | 0.08 | Does not meet |
| UT-Sustained × NLE | 0.04 | 0.07 | [−0.09, 0.17] | 0.64 | 173–209 | .53 | .00 | 0.08–0.09 | Does not meet |
| CT-Phasic × NLE | −0.05 | 0.03 | [−0.11, 0.02] | −1.48 | 173–209 | .14 | .01 | 0.20–0.22 | Does not meet |
| *Control terms* | | | | | | | | | |
| NLE | 0.17 | 0.06 | [0.05, 0.29] | 2.86 | 173–209 | .005 | .04–.05 | 4.10–4.49 | Meets |
| Traumatic Intrusions, baseline | 0.31 | 0.06 | [0.19, 0.43] | 4.99 | 173–209 | < .001 | .11–.13 | >1000 | Meets |
| Intercept | −0.22 | 0.06 | [−0.34, −0.10] | −3.52 | 173–209 | < .001 | .06–.07 | | — |

*Note.* $N = 216$ prospective-longitudinal sample (listwise deletion). Variables were z-scored over each variable’s non-missing cases in the full sample. Robust $df$, partial $R^2$ and $BF_{10}$ are reported for the nominal sample size (216), the sum of the robustness weights (180.0) and the Kish effective sample size (196.6). Intercept $BF_{10}$ is uninterpretable in fully standardized models. Abbreviations— AY, anterior insula; $\beta$, standardized robust regression coefficient; $BF_{10}$, Bayes factor; CI, confidence interval; CT-Phasic, phasic hemodynamic response to certain-and-imminent threat; $df$, residual degrees of freedom (N minus estimated coefficients) rounded to the nearest integer; FrO, frontal operculum; NLE, negative life events; partial $R^2$, squared partial correlation, $t^2 / (t^2 + df)$; $SE$, robust standard error; $t$, Student's $t$; UT-Sustained, sustained hemodynamic response to uncertain-and-distal threat.

**Table S134**

*Prospective Associations Between Threat Reactivity in the Caudal Anterior Insula/Frontal Operculum (AI/FrO) and Traumatic Intrusions at Follow-Up, Moderated by Negative Life Events (NLE)*

| Predictor | $\beta$ | $SE$ | 95% CI | $t$ | Robust $df$ | $p$ | Partial $R^2$ | $BF_{10}$ | Credible ($BF_{10} \geq 3$, nominal $N$) |
|---|---|---|---|---|---|---|---|---|---|
| *Focal effects* | | | | | | | | | |
| UT-Sustained | 0.11 | 0.05 | [0.02, 0.20] | 2.30 | 174–209 | .02 | .02–.03 | 0.96–1.04 | Does not meet |
| CT-Phasic | −0.08 | 0.04 | [−0.16, 0.01] | −1.73 | 174–209 | .08 | .01–.02 | 0.31–0.33 | Does not meet |
| UT-Sustained × NLE | 0.10 | 0.07 | [−0.04, 0.25] | 1.39 | 174–209 | .17 | .01 | 0.18–0.19 | Does not meet |
| CT-Phasic × NLE | −0.08 | 0.04 | [−0.15, 0.00] | −1.91 | 174–209 | .06 | .02 | 0.42–0.46 | Does not meet |
| *Control terms* | | | | | | | | | |
| NLE | 0.22 | 0.07 | [0.09, 0.35] | 3.27 | 174–209 | .001 | .05–.06 | 14.18–15.47 | Meets |
| Traumatic Intrusions, baseline | 0.31 | 0.05 | [0.20, 0.41] | 5.60 | 174–209 | < .001 | .13–.15 | >1000 | Meets |
| Intercept | −0.20 | 0.06 | [−0.31, −0.09] | −3.44 | 174–209 | < .001 | .05–.06 | | — |

*Note.* $N = 216$ prospective-longitudinal sample (listwise deletion). Variables were z-scored over each variable’s non-missing cases in the full sample. Robust $df$, partial $R^2$ and $BF_{10}$ are reported for the nominal sample size (216), the sum of the robustness weights (181.4) and the Kish effective sample size (197.8). Intercept $BF_{10}$ is uninterpretable in fully standardized models. Abbreviations—AI, anterior insula; $\beta$, standardized robust regression coefficient; $BF_{10}$, Bayes factor; CI, confidence interval; CT-Phasic, phasic hemodynamic response to certain-and-imminent threat; $df$, residual degrees of freedom (N minus estimated coefficients) rounded to the nearest integer; FrO, frontal operculum; NLE, negative life events; partial $R^2$, squared partial correlation, $t^2 / (t^2 + df)$; $SE$, robust standard error; $t$, Student's $t$; UT-Sustained, sustained hemodynamic response to uncertain-and-distal threat.

#### Table S135

*Prospective Associations Between Threat Reactivity in the Midcingulate Cortex (MCC) and Traumatic Intrusions at Follow-Up, Moderated by Negative Life Events (NLE)*

| Predictor | $\beta$ | $SE$ | 95% CI | $t$ | Robust $df$ | $p$ | Partial $R^2$ | $BF_{10}$ | Credible ($BF_{10} \geq 3$, nominal $N$) |
|---|---|---|---|---|---|---|---|---|---|
| *Focal effects* | | | | | | | | | |
| UT-Sustained | 0.14 | 0.04 | [0.05, 0.23] | 3.19 | 174–209 | .002 | .05–.06 | 11.15–12.19 | Meets |
| CT-Phasic | −0.07 | 0.04 | [−0.16, 0.02] | −1.57 | 174–209 | .12 | .01 | 0.23–0.26 | Does not meet |
| UT-Sustained × NLE | 0.12 | 0.05 | [0.02, 0.22] | 2.28 | 174–209 | .02 | .02–.03 | 0.91–1.00 | Does not meet |
| CT-Phasic × NLE | −0.06 | 0.03 | [−0.11, −0.01] | −2.16 | 174–209 | .03 | .02–.03 | 0.69–0.76 | Does not meet |
| *Control terms* | | | | | | | | | |
| NLE | 0.25 | 0.06 | [0.12, 0.37] | 3.82 | 174–209 | < .001 | .07–.08 | 99.56–108.82 | Meets |
| Traumatic Intrusions, baseline | 0.29 | 0.06 | [0.18, 0.41] | 4.92 | 174–209 | < .001 | .10–.12 | >1000 | Meets |
| Intercept | −0.19 | 0.06 | [−0.31, −0.07] | −3.08 | 174–209 | .002 | .04–.05 | | — |

*Note.* $N = 216$ prospective-longitudinal sample (listwise deletion). Variables were z-scored over each variable’s non-missing cases in the full sample. Robust $df$, partial $R^2$ and $BF_{10}$ are reported for the nominal sample size (216), the sum of the robustness weights (180.8) and the Kish effective sample size (197.8). Intercept $BF_{10}$ is uninterpretable in fully standardized models. Abbreviations—$\beta$, standardized robust regression coefficient; $BF_{10}$, Bayes factor; CI, confidence interval; CT-Phasic, phasic hemodynamic response to certain-and-imminent threat; $df$, residual degrees of freedom (N minus estimated coefficients) rounded to the nearest integer; MCC, midcingulate cortex; NLE, negative life events; partial $R^2$, squared partial correlation, $t^2 / (t^2 + df)$; $SE$, robust standard error; $t$, Student's $t$; UT-Sustained, sustained hemodynamic response to uncertain-and-distal threat.

**Table S136**

*Simple Slopes of CT-Phasic Reactivity at Low, Average and High Negative Life Events, for the Three* Credible *Exploratory Tests*

| Interaction and NLE level ($z$) | $\beta$ | $SE$ | 95% CI | $t$ | Robust $df$ | $p$ | Partial $R^2$ | $BF_{10}$ | Credible ($BF_{10} \geq 3$, nominal $N$) |
|---|---|---|---|---|---|---|---|---|---|
| *PAG CT-Phasic × NLE → Social Anxiety at follow-up* | | | | | | | | | |
| Low (−1 *SD*), NLE = −0.99 | 0.09 | 0.06 | [−0.02, 0.20] | 1.58 | 209 | .12 | .01 | 0.24–0.25 | Does not meet |
| Average (mean), NLE = 0.01 | −0.07 | 0.04 | [−0.15, 0.02] | −1.55 | 209 | .12 | .01 | 0.23–0.24 | Does not meet |
| High (+1 *SD*), NLE = 1.01 | −0.22 | 0.07 | [−0.36, −0.08] | −3.04 | 209 | .003 | .04–.05 | 6.98–7.44 | Meets |
| *Frontocortical CT-Phasic × NLE → Traumatic Intrusions at follow-up* | | | | | | | | | |
| Low (−1 *SD*), NLE = −0.99 | −0.01 | 0.05 | [−0.10, 0.08] | −0.20 | 209 | .84 | .00 | 0.07–0.08 | Does not meet |
| Average (mean), NLE = 0.01 | −0.09 | 0.05 | [−0.18, 0.00] | −1.95 | 209 | .05 | .02 | 0.46–0.50 | Does not meet |
| High (+1 *SD*), NLE = 1.01 | −0.17 | 0.06 | [−0.28, −0.05] | −2.86 | 209 | .005 | .04 | 4.10–4.48 | Meets |
| *dlPFC/FP CT-Phasic × NLE → Traumatic Intrusions at follow-up* | | | | | | | | | |
| Low (−1 *SD*), NLE = −0.99 | 0.03 | 0.04 | [−0.05, 0.10] | 0.67 | 209 | .50 | .00 | 0.09 | Does not meet |
| Average (mean), NLE = 0.01 | −0.10 | 0.04 | [−0.18, −0.01] | −2.29 | 209 | .02 | .02–.03 | 0.93–1.02 | Does not meet |
| High (+1 *SD*), NLE = 1.01 | −0.22 | 0.08 | [−0.37, −0.07] | −2.87 | 209 | .004 | .04–.05 | 4.23–4.61 | Meets |

*Note.* $N$ = 216 prospective-longitudinal sample (listwise deletion). Variables were z-scored over each variable’s non-missing cases in the full sample. Robust $df$ and $p$ are reported for the nominal sample size (216). Robust partial $R^2$ and $BF_{10}$ are reported for the nominal sample size, the sum of the robustness weights and the Kish effective sample size. Abbreviations—$\beta$, standardized robust regression coefficient; $BF_{10}$, Bayes factor; CI, confidence interval; CT-Phasic, phasic hemodynamic response to certain-and-imminent threat; $df$, residual degrees of freedom (N minus estimated coefficients) rounded to the nearest integer; dlPFC/FP, dorsolateral prefrontal cortex/frontal pole; NLE, negative life events; PAG, periaqueductal gray; partial $R^2$, squared partial correlation, $t^2 / (t^2 + df)$; *SD*, standard deviation; *SE*, robust standard error; $t$, Student's $t$.

### Exploratory Models, Robustness Tests

#### Table S137

*Robustness of* Credible *Hypothesis-Generating Associations, Main Effects and Interactions*

**A. Influential observations**

| | Full Sample | | | Bad-Leverage Cases Dropped | | | | Bad-Leverage and Vertical Outliers Dropped | | | | |
|---|---|---|---|---|---|---|---|---|---|---|---|---|
| Effect | $\beta$ | $p$ | $BF_{10}$ | $n$ | $\beta$ | $p$ | $BF_{10}$ | $n$ | $\beta$ | $p$ | $BF_{10}$ | Robustness Verdict |
| *Main effects* | | | | | | | | | | | | |
| Frontocortical UT-Sustained → Traumatic Intrusions at follow-up | 0.13 | .004 | 4.69 | 207 | 0.14 | .002 | 8.24 | 194 | 0.14 | .003 | 7.51 | Robust |
| MCC UT-Sustained → Traumatic Intrusions at follow-up | 0.14 | .002 | 11.15 | 205 | 0.12 | .003 | 5.88 | 192 | 0.11 | .005 | 4.31 | Robust |
| *Interactions* | | | | | | | | | | | | |
| PAG CT-Phasic × NLE → Social Anxiety at follow-up | −0.15 | .002 | 8.91 | 208 | −0.16 | < .001 | 19.75 | 204 | −0.16 | .001 | 16.40 | Robust |
| Frontocortical CT-Phasic × NLE → Traumatic Intrusions at follow-up | −0.08 | .004 | 4.94 | 207 | −0.08 | .005 | 3.80 | 194 | −0.08 | .01 | 1.85 | Marginal |
| dlPFC/FP CT-Phasic × NLE → Traumatic Intrusions at follow-up | −0.12 | .005 | 4.00 | 206 | −0.12 | .007 | 2.69 | 193 | −0.11 | .03 | 0.71 | Fragile |

**B. Interactions: Scale invariance and curvature**

| | Original Scale | | Square-Root Transform | | Natural-Log Transform | | Rank-Based Inverse Normal Transform | | | Squared Terms Added | | |
|---|---|---|---|---|---|---|---|---|---|---|---|---|
| Interaction | $p$ | $BF_{10}$ | $p$ | $BF_{10}$ | $p$ | $BF_{10}$ | $p$ | $BF_{10}$ | Scale Verdict | $p$ | $BF_{10}$ | Curvature Verdict |
| PAG CT-Phasic × NLE → Social Anxiety at follow-up | .002 | 8.91 | .003 | 6.92 | .002 | 7.42 | .004 | 4.65 | Scale-invariant | < .001 | 25.36 | Curvature-independent |
| Frontocortical CT-Phasic × NLE → Traumatic Intrusions at follow-up | .004 | 4.94 | .002 | 10.36 | .002 | 8.27 | .007 | 2.62 | Scale-sensitive | .05 | 0.46 | Curvature-confounded |
| dlPFC/FP CT-Phasic × NLE → Traumatic Intrusions at follow-up | .005 | 4.00 | .003 | 5.84 | .002 | 9.68 | .005 | 4.16 | Scale-invariant | .01 | 1.65 | Curvature-confounded |

*Note.* **A. Influential observations.** MM-robust regression is more resistant to predictor ($x$) and outcome ($y$) outliers than either ordinary least squares (OLS) regression or Tukey biweight robust regression (M estimator), but it is an imperfect safeguard (Yohai, 1987). A case that is extreme on the predictors can still exert an undue influence on model fit. Therefore, a two-stage refit was used to test whether credible effects survive the exclusion of a limited number of influential observations. In Stage 1, bad-leverage cases were excluded (<6%) and the robust regression was refit. Bad-leverage cases are extreme on the predictors ($x$) and poorly fitted by the model. In Stage 2, both bad-leverage cases and vertical outliers were excluded (<12%) and the model was again refit. Vertical outliers ($y$) are poorly fitted but not extreme on the predictors. At each stage, credibility was re-evaluated at the nominal sample size. Effects were classified as "robust" if they remained credible after both refits, "marginal" if they remained credible after the first refit but not the second, and "fragile" if they were not credible after the first refit. **B. Interactions: Scale invariance and curvature.** *Brain × NLE* interactions can be misleading. A credible interaction means that the product of the two standardized predictors explains credible variance in symptoms, but in isolation it does not license moderation claims. First, ordinal interactions depend on the scale of measurement. Monotonic transformations of the outcome can create, remove or reverse them (Loftus, 1978; Wagenmakers et al., 2012). To assess this, we tested whether credible interactions are robust across three monotonic transforms, consistent with methodological recommendations (Wagenmakers et al., 2012). The transforms were chosen to span different degrees and kinds of rescaling, including mild and moderate power transforms (square-root and natural-logarithm; Box & Cox, 1964) and a rank transform that discards all interval and spacing information (rank-based inverse normal; Beasley et al., 2009). Interactions were classified as "scale-invariant" if the interaction was credible at the nominal sample size across all three transforms, "scale-sensitive" if it was credible under a subset, and "scale-dependent" if it was credible under none. Second, curvilinear associations (e.g., $NLE^2 \rightarrow Symptoms$) can produce, inflate or reverse the sign of interaction terms when predictors are correlated. Therefore, we tested whether credible interactions are robust to the inclusion of three additional squared predictor terms ($\textit{CT-Phasic}^2$, $\textit{UT-Sustained}^2$, and $NLE^2$), consistent with best practices (Cortina, 1993; Ganzach, 1997; Lubinski & Humphreys, 1990). Interactions were classified as "curvature-independent" if the linear $Brain \times NLE$ interaction term remained credible at the nominal sample size with the three squared terms in the model, and "curvature-confounded" if it did not. No squared term was credible. $N = 216$ prospective-longitudinal sample (listwise deletion). Variables were z-scored over each variable’s non-missing cases in the full sample. Statistics are reported at the nominal sample size. Abbreviations—$\beta$, standardized robust regression coefficient; $BF_{10}$, Bayes factor; CT-Phasic, phasic hemodynamic response to certain-and-imminent threat; dlPFC/FP, dorsolateral prefrontal cortex/frontal pole; MCC, midcingulate cortex; $n$, number of cases retained; NLE, negative life events; PAG, periaqueductal gray; UT-Sustained, sustained hemodynamic response to uncertain-and-distal threat.

### Exploratory Models, Partial-Regression and Simple-Slope Figures

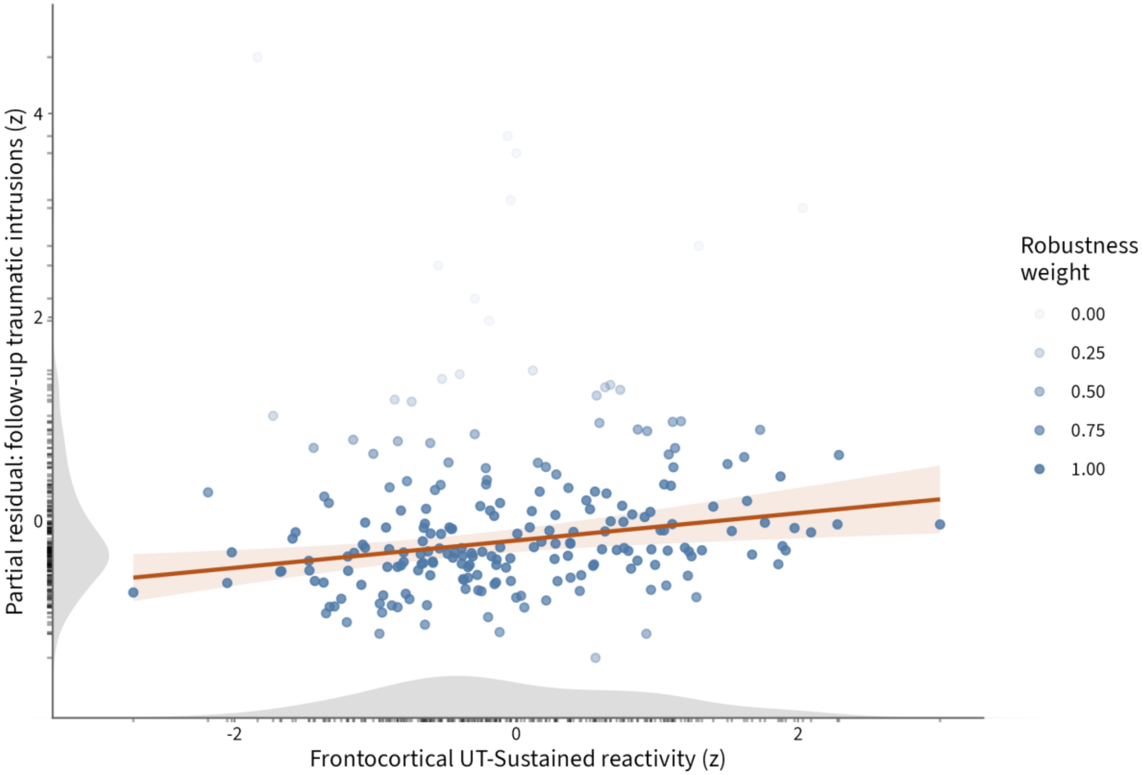


**Supplementary Figure S6. Partial-regression for the frontocortical UT-Sustained association with traumatic intrusions.** Greater sustained frontocortical reactivity to uncertain-and-distal threat was associated with a less favorable longitudinal course of traumatic-intrusion symptoms, adjusting for baseline traumatic intrusions, CT-Phasic reactivity, NLE exposure, and the NLE interactions ($N = 216$; $\beta = 0.13$, $t(174–209) = 2.91$, $p = .004$, $BF_{10} = 4.69–5.12$). $BF_{10}$ and *df* are reported as ranges across three sample-size estimates: nominal, sum of robustness weights, and Kish effective sample size. The regression slope depicts the partial association at average NLE (±95% CI). Opacity depicts the degree to which each case contributed to the fit (near-transparent: zero-weighted; opaque: full-weighted). Data are plotted for the full range of each variable (“autoscaled”). Abbreviations—$BF_{10}$, Bayes factor; CI, confidence interval; CT-Phasic, phasic hemodynamic response to certain-and-imminent threat; *df*, degrees of freedom; NLE, negative life events; UT-Sustained, sustained hemodynamic response to uncertain-and-distal threat.

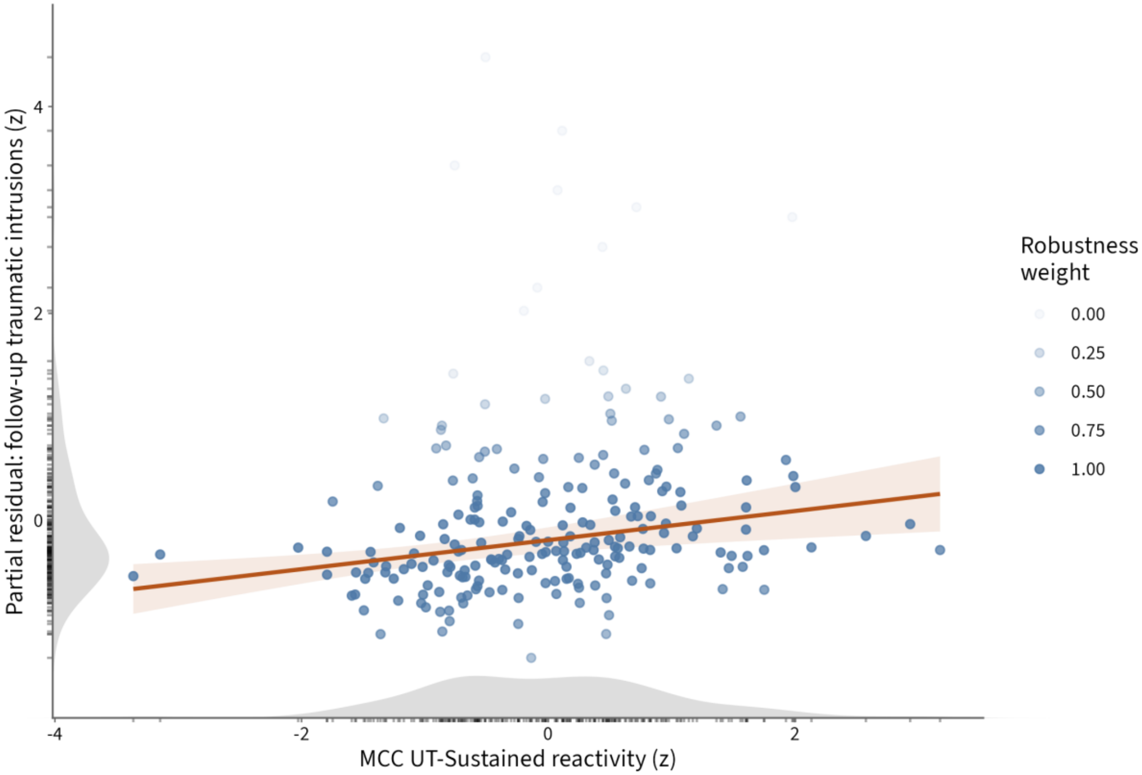


**Supplementary Figure S7. Partial-regression for the MCC UT-Sustained association with traumatic intrusions.** Greater sustained MCC reactivity to uncertain-and-distal threat was associated with a less favorable longitudinal course of traumatic-intrusion symptoms, adjusting for baseline traumatic intrusions, CT-Phasic reactivity, NLE exposure, and the NLE interactions ($N = 216$; $\beta = 0.14$, $t(174–209) = 3.19$, $p = .002$, $BF_{10} = 11.15–12.19$). $BF_{10}$ and *df* are reported as ranges across three sample-size estimates: nominal, sum of robustness weights, and Kish effective sample size. The regression slope depicts the partial association at average NLE (±95% CI). Opacity depicts the degree to which each case contributed to the fit (near-transparent: zero-weighted; opaque: full-weighted). Data are plotted for the full range of each variable (“autoscaled”). Abbreviations—$BF_{10}$, Bayes factor; CI, confidence interval; CT-Phasic, phasic hemodynamic response to certain-and-imminent threat; *df*, degrees of freedom; MCC, midcingulate cortex; NLE, negative life events; UT-Sustained, sustained hemodynamic response to uncertain-and-distal threat.

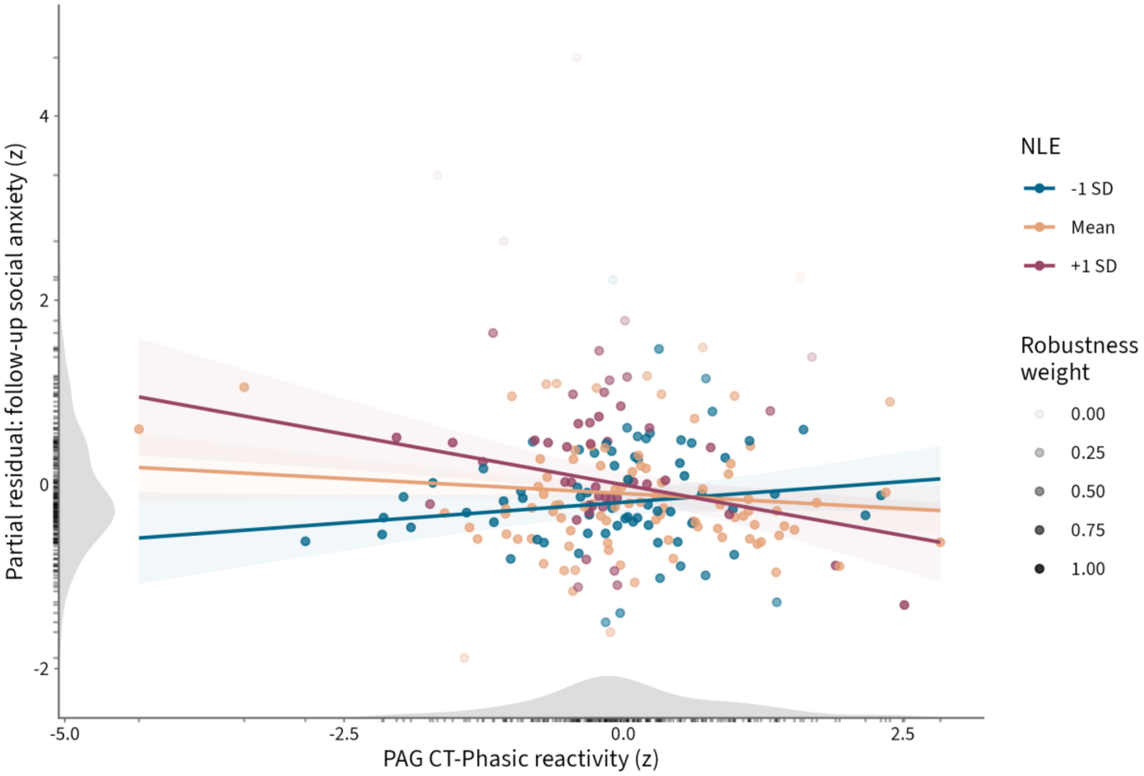


**Supplementary Figure S8. Simple-slopes analysis for the PAG CT-Phasic × NLE interaction.** Greater phasic reactivity to certain-and-imminent threat in the PAG was associated with a more favorable longitudinal course of social-anxiety symptoms among individuals with high (+1 *SD*; *burgundy*) NLE exposure, but not among those with average (*orange*) or low (−1 *SD*; *blue*) exposure, adjusting for baseline social anxiety, PAG UT-Sustained reactivity, and its NLE interaction ($N = 216$; interaction: $\beta = -0.15$, $t(183–209) = -3.12$, $p = .002$, $BF_{10} = 8.91–9.50$; high NLE: $p = .003$, $BF_{10} = 6.98–7.44$; average NLE: $p = .12$, $BF_{10} = 0.23–0.24$; low NLE: $p = .12$, $BF_{10} = 0.24–0.25$). $BF_{10}$ and *df* are reported as ranges across three sample-size estimates: nominal, sum of robustness weights, and Kish effective sample size. Lines depict the simple slopes at low (−1 *SD*), average, and high (+1 *SD*) NLE (±95% CI). Case color indicates the nearest NLE reference level (−1 *SD*, mean, +1 *SD*). Opacity depicts the degree to which each case contributed to the fit (near-transparent: zero-weighted; opaque: full-weighted). Figure is for illustrative purposes only; hypothesis tests leveraged continuous measures and the entire sample. Abbreviations—$BF_{10}$, Bayes factor; CI, confidence interval; CT-Phasic, phasic hemodynamic response to certain-and-imminent threat; *df*, degrees of freedom; NLE, negative life events; PAG, periaqueductal gray; *SD*, standard deviation; UT-Sustained, sustained hemodynamic response to uncertain-and-distal threat.

### Supplementary Discussion Figure

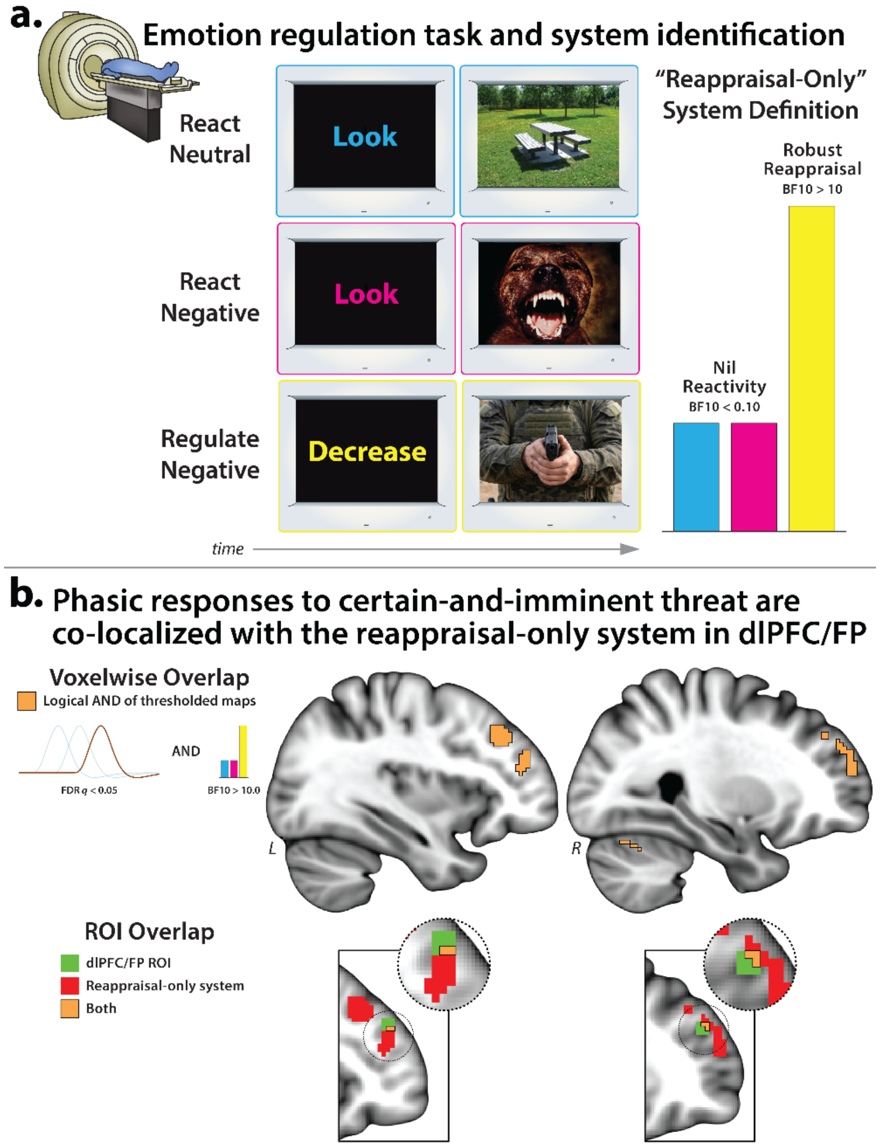



**Supplementary Figure S9. Threat-sensitive regions of the dlPFC/FP are anatomically colocalized with Bo, Wager, and colleagues’ reappraisal-specific emotion-regulation system.** To understand the functional significance of the dlPFC/FP region highlighted by our prospective-longitudinal results, we characterized neuroanatomical overlap with neural systems linked to emotional reactivity and regulation in a comprehensive mega-analysis ($N=358$) by Bo, Wager, and colleagues (Bo et al., 2024). **a. Emotion regulation task and system identification.** Participants completed a three-condition fMRI paradigm assessing emotional reactivity (React Negative vs. React Neutral) and regulation (Regulate Negative vs. React Negative). A compound Bayesian criterion was used to rigorously identify regions selectively involved in down-regulating task-elicited negative affect. This “reappraisal-only” system was defined to include regions showing robust activation in the Regulate Negative condition ($BF_{10}>10$) *and* negligible responses to unpleasant photographs in the absence of explicit regulation instructions ($BF_{10}<0.10$). **b. Phasic responses to certain-and-imminent threat are co-localized with the “reappraisal-only” system in dlPFC/FP.** Upper row shows the minimum conjunction (logical “AND”) of phasic response to certain-and-imminent threat in the Maryland iRisk sample and Bo’s reappraisal-only system. Lower row shows voxelwise overlap (*orange*) between the dlPFC/FP ROIs used in our analyses (*green*) and Bo’s reappraisal-only system (*red*). Abbreviations—$BF_{10}$, Bayes factor; dlPFC, dorsolateral prefrontal cortex; FDR, false discovery rate; FP, frontal pole; ROI, region of interest. *Note.* The image of the gunman was generated using artificial intelligence and does not depict any specific person, living or deceased.
